# The juxtaposition index J maps where spatial expression domains meet, with a spectral test for every gene pair

**DOI:** 10.64898/2026.12.07.772129

**Authors:** Junho Song, Jihyun Kim, Jaesung Yoo, Dongjoo Lee, Kwangsoo Kim, Jungmin Choi

**Affiliations:** Penn State College of Medicine, Hershey, Pennsylvania, USA; Department of Statistics, University of Georgia, Athens, Georgia, USA; Neuroscience Center, University of North Carolina at Chapel Hill, Chapel Hill, North Carolina, USA; Portrai Inc., Seoul, Republic of Korea; Department of Transdisciplinary Medicine, Seoul National University Hospital, Seoul, Republic of Korea; Department of Medicine, Seoul National University College of Medicine, Seoul, Republic of Korea; Department of Biomedical Sciences, Korea University College of Medicine, Seoul, Republic of Korea

**Keywords:** spatial transcriptomics, gene-pair association, tissue boundaries, Lee’s L, spatial autocorrelation, Moran spectral randomization, codispersion, Jaccard index, benchmark

## Abstract

Two spatially structured genes can have weak correlation whether their expression domains meet or lie far apart. Boundary J measures whether one gene rises where the other falls across the same tissue edges. Its signed edge contributions locate those transitions. Regional J measures shared neighborhood expression. In 15,000 rotated cross-donor pairs, the spectral test for boundary J rejected 5.3% at α = 0.05, compared with 45–88% for conventional tests, which also rejected up to 90% of pairs of independent simulated fields. J rejected 10.6% at aligned array positions, where shared array-position structure raised Pearson’s r and Lee’s L to the same level, and 4.7–7.8% on independent simulated fields. Among 44,850 colorectal-tumor pairs, one-step J called 86.8% at q < 0.05 using either a normal approximation or Monte Carlo sign flips, and the two p-values gave the same decision at p < 0.05 for 99.8% of pairs. Lee’s L called 0.4% and 64.2%, respectively, because about 2 spectral modes carry its null, against about 51 for J. Pair labels were unavailable in this tissue, where the J map traced an epithelial–stromal interface. For strong exclusive markers simulated on 12 cortical layer maps, four-step J ranked adjacent above distant layers with AUROC 0.995, compared with 0.802 for the best co-localization statistic. In cortex, even ranked in the same direction, the top 1% of J pairs overlapped those of co-localization statistics by Jaccard 0.09–0.18, against 0.62–0.95 among the co-localization statistics. Adding J to a quadratic Hotspot model improved held-out ranking in all three donors (AUROC gain 0.009–0.025) when same-layer and distant pairs formed the comparison group. On measured adjacent versus distant layers, regional J and scale-matched Pearson both reached AUROC 0.805. One CPU thread scored all 7,998,000 pairs of 4,000 genes in 1.5 s, or about 15 s including spectral inference with the normal approximation.

## Introduction

Where does an epithelial expression program give way to a stromal one? A tissue section can contain both programs even if a third region separates them. Spatial transcriptomics lets us trace the two markers across neighboring spots [1,2]. If one falls at the same step where the other rises, that step marks a candidate interface to compare with histology.

In October 2021 we adapted a statistic from geography, Lee’s L [3], to compare Visium expression maps [5]. We examined pairs with large self-associations, L_xx_ and L_yy_, whose cross-association L_xy_ was close to zero. Each marker retained a clear pattern after neighborhood averaging, yet the two maps showed little overall alignment. The maps could meet along an edge or lie far apart (Fig 1A).

**Fig 1.**
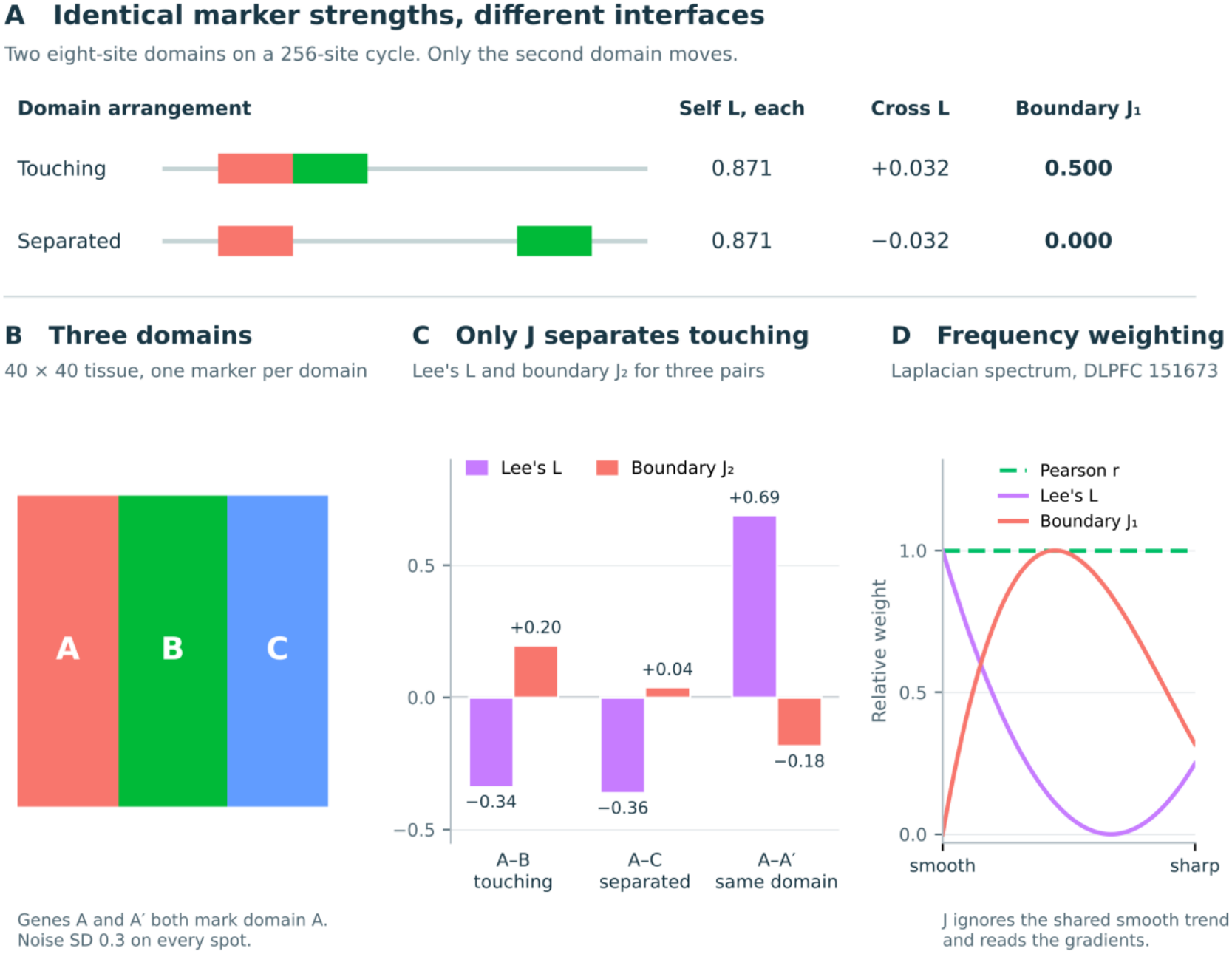
J reads where two structured maps meet. (A) Two equal-width markers on a cycle either share an edge or have 24 unoccupied sites between them. Both arrangements have the same self L (0.871) and the same magnitude of cross L (+0.032 and −0.032); boundary J is 0.500 for the shared edge and zero for the separated domains. (B) A synthetic 40 × 40 tissue with three domains. Genes A, B and C mark one domain each, and a second gene, A′, also marks domain A (noise SD 0.3). (C) Lee’s L is negative and nearly equal for the touching (A–B) and separated (A–C) pairs. Boundary J at two diffusion steps is clearly positive only for the touching pair (+0.20, against +0.04 for the separated pair) and negative for two markers of the same domain. (D) Relative weight that each statistic places on graph frequency, computed on the Laplacian spectrum of DLPFC section 151673. Pearson’s r weights all frequencies equally, Lee’s L the smooth end and boundary J the sharp end.

Pearson and Spearman correlations compare levels or ranks at each spot in Scanpy or Seurat workflows [23,25]. Squidpy and Seurat also assess single-gene spatial structure [24,25]. Bivariate Moran statistics relate one gene to another at neighboring spots. SpatialDM, LIANA+, MERINGUE, Hotspot and Giotto use varied graphs and weights [6–8,26,27]. For our question, the relevant observations are the changes between adjacent spots. Codispersion and the cross-variogram describe such spatial increments [15].

We developed the juxtaposition index J to rank gene pairs by how consistently their markers change in opposite directions at the same locations. For each pair, boundary J combines changes across all neighboring spots into one signed score. Sorting these scores from highest to lowest prioritizes candidate marker pairs for an interface. Mapping each edge’s contribution shows where this occurs. This ranking requires no cutoff on Lee’s L. Like Lee’s L, J uses a symmetric matrix product. Its weights emphasize sharp changes. Regional J sums the two ends of each edge to measure shared neighborhood expression.

Even independent maps can align by chance over broad regions [9–14]. We therefore test boundary J against spectral sign flips that preserve each gene’s spatial autocorrelation. We report regional J as an effect score without a test. Table 3 compares the statistics and tests used in common workflows.

A measured gene pair has no universal binary label for spatial association, so each task has an explicit reference. Independent simulated fields supply known negatives for testing. Annotated anatomy defines positive and negative classes for ranking. Simulations on the observed geometry supply known interfaces for localization. The regional extension and additional accuracy comparisons were developed after reviewing the original observed-tissue results. We evaluated that fixed extension on additional MERFISH sections. Two later additions are reported alongside the original benchmark: comparisons with gradient scores derived from StarTrail [34], a Gaussian-process method, and Jetwork, a gene network built from boundary J.

## Results

Table 1 summarizes the benchmark. Rows compare methods on the same task. The colorectal row reports discovery fractions because the true associations are unknown.

**Table 1.** The benchmark at a glance. Bold marks the best measured performance in each row. For calibration it marks the rejection rate closest to 5%. The colorectal discovery fractions are descriptive. J_s_ is boundary J after s diffusion steps (one step unless stated). Comparators are those of the original benchmark, which the Supplementary Tables detail. StarTrail and Jetwork comparisons added later appear in Figs 4, 5 and 7–9 and Table S19 and are not included here.

| Task (reference) | J | Comparator |
|---|---|---|
| *No biological association expected: % called significant at α = 0.05 (target 5%)* |  |  |
| 15,000 cross-donor gene pairs (rotated control), default tests | **5.3** | 44.7 (Hotspot Z, one-sided) |
| Same pairs, every statistic under the spectral null | **5.3** | 3.6 (LIANA+ R; normal approximation); 5.9 (Pearson’s r, Lee’s L; Monte Carlo p) |
| Same pairs at matching array positions (aligned control), Monte Carlo spectral tests | 10.6 | **10.4** (Lee’s L), 10.7 (Pearson’s r), Monte Carlo |
| Smoothest independent random fields | **7.8** | 44.3 (Lee’s L permutation, one-sided) |
| *Pairs called under the spectral null (colorectal tumor; descriptive, truth unknown)* |  |  |
| Gene pairs called at q < 0.05 (%) | 86.8 with either method | Monte Carlo: 67.0 (Pearson), 64.2 (Lee). Normal approximation: 32.7 and 0.4, respectively. |
| *Simulated exclusive markers on 12 measured cortical layer maps (AUROC)* |  |  |
| Adjacent vs distant layers, strong markers (β = 2) | **0.995** (J<sub>4</sub>) | 0.949 (signed gradient Q); 0.802 (Hotspot Z) |
| Adjacent vs distant layers, moderate markers (β = 1) | **0.853** (J<sub>4</sub>) | 0.736 (Hotspot Z) |
| Adjacent vs distant layers, weak markers (β = 0.5) | 0.606 (J<sub>4</sub>) | **0.657** (Hotspot Z) |
| *Locating interface edges* |  |  |
| Simulated exclusive markers, IoU at true interface size (β = 2) | **0.295** | 0.209 (LIANA+) |
| Known MERFISH interfaces, average precision | 0.345 | **0.383** (gradient-difference magnitude); 0.202 (LIANA+) |
| *Measured markers (AUROC)* |  |  |
| Touching-but-distinct vs other cortical layer pairs | **0.743** (J + quadratic Hotspot) | 0.727 (quadratic Hotspot); 0.684 (Hotspot Z) |
| Touching vs same-domain markers, cortex | 0.786 (J<sub>4</sub>) | **0.787** (Pearson, 16 steps, lower first) |
| Touching vs same-domain markers, embryo | 0.775 (J<sub>4</sub>) | **0.785** (Pearson, lower first) |
| Adjacent vs distant cortical layers | **0.8054** (regional J) | 0.8048 (matched-scale Pearson); 0.799 (Hotspot Z) |
| Contact-enriched vs depleted embryonic cell types | 0.777 (regional J) | **0.779** (Giotto) |
| *Ranking without labels (Jaccard index of top-1% pairs)* |  |  |
| Largest overlap with a co-localization method (lower = more distinct) | **0.00** | 0.62–0.95 |
| Reproducibility between serial sections | 0.12 | **0.62** (SpatialDM R) |
| *Compute, 4,000 genes on 3,611 spots* |  |  |
| All pairs, one CPU thread (s) | 1.51; 0.81 in float32 | **0.98** (Pearson r); 1.17 (Lee’s L) |
| All pairs, Apple M4 Max GPU (ms) | 60.6 | **48.6** (Lee’s L) |

### J reads where two structured maps meet

In the 2021 all-pairs implementation [5], 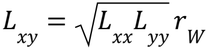, where *r*_*W*_ correlates the two centered neighborhood-average maps. Each self term is the centered sum of squares of a marker’s neighborhood averages divided by its original centered sum of squares. When both self terms are large, a near-zero *L*_*xy*_ implies weak alignment of two individually structured maps. The average can be equally small when the maps meet along an edge and when they lie far apart.

Boundary J uses a different observation from each graph edge. After *s* diffusion steps, let Δ*x*_*e*_ and Δ*y*_*e*_ be the changes in the two standardized expression profiles across the same edge, oriented identically. The boundary score is

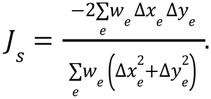

J is undefined if both maps are flat. It reaches +1 when standardized changes after smoothing match in size and oppose each other on every weighted edge, and −1 when they match in size and direction. Near zero, the genes may change on different edges, one may change much less, or opposing and concordant changes may cancel. The signed edge map helps distinguish these cases. Under graph heat diffusion, J measures the initial rate of covariance change relative to the loss of spatial variation (Methods).

In a controlled example, both markers occupied eight sites on a 256-site cycle. Moving the second marker from a touching position to a distant one kept both self terms at 0.871 and the magnitude of cross L at 0.032 (+0.032 touching, −0.032 separated), while one-step boundary J changed from 0.500 to zero (Fig 1A). The same holds on a two-dimensional tissue. On a synthetic section with three domains, Lee’s L was −0.34 for markers of touching domains and −0.36 for markers of separated domains. Two-step boundary J was +0.20 for the touching pair, +0.04 for the separated pair and −0.18 for two markers of the same domain (Fig 1B,C). The reason is spectral. Lee’s L weights the smooth part of the two maps, where touching and separated domains look alike. J vanishes at zero frequency and weights the sharp part, where a shared edge leaves its signature (Fig 1D). On a regular graph, unsmoothed J also equals the excess of neighbor cross-association over same-spot association, 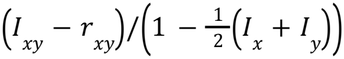 so it can be read directly against Pearson’s r and bivariate Moran’s I (Supplementary Results).

### Cross-donor controls and simulated fields test calibration

A test is calibrated when, at α = 0.05, it calls about 5% of truly unrelated pairs significant. To measure rejection in the absence of direct registration across donors, we paired the 50 most spatially autocorrelated genes in one DLPFC section with the 50 in a section from a different donor [2]. Each of six section pairs contributed 2,500 gene-pair observations. In the aligned control, we compared expression at matching Visium array positions. For the rotated control we turned the second coordinate grid by 180° and retained spots present in both sections (3,093– 3,631 matched positions). Rotation disrupts registration at identical array addresses while preserving the spatial pattern within each original section. Shared anatomy or technical trends can still produce associations in the overlap. These are empirical controls. The independently generated fields below provide the known-null comparison.

At the nominal 5% rate, about 750 of the 15,000 pairs would be called significant under independence. Fig 2A shows how many pairs each procedure called. Pearson’s two-sided t-test called 11,492 (76.6%), the two-sided LIANA+ permutation test 13,175 (87.8%) and the one-sided Lee permutation test 6,740 (44.9%). Spearman and MERINGUE called 76% and 85%. SpatialDM and Hotspot called 45–47% with their one-sided tests. These percentages count test decisions; the 15,000 observations reuse genes and sections and are not independent.

**Fig 2.**
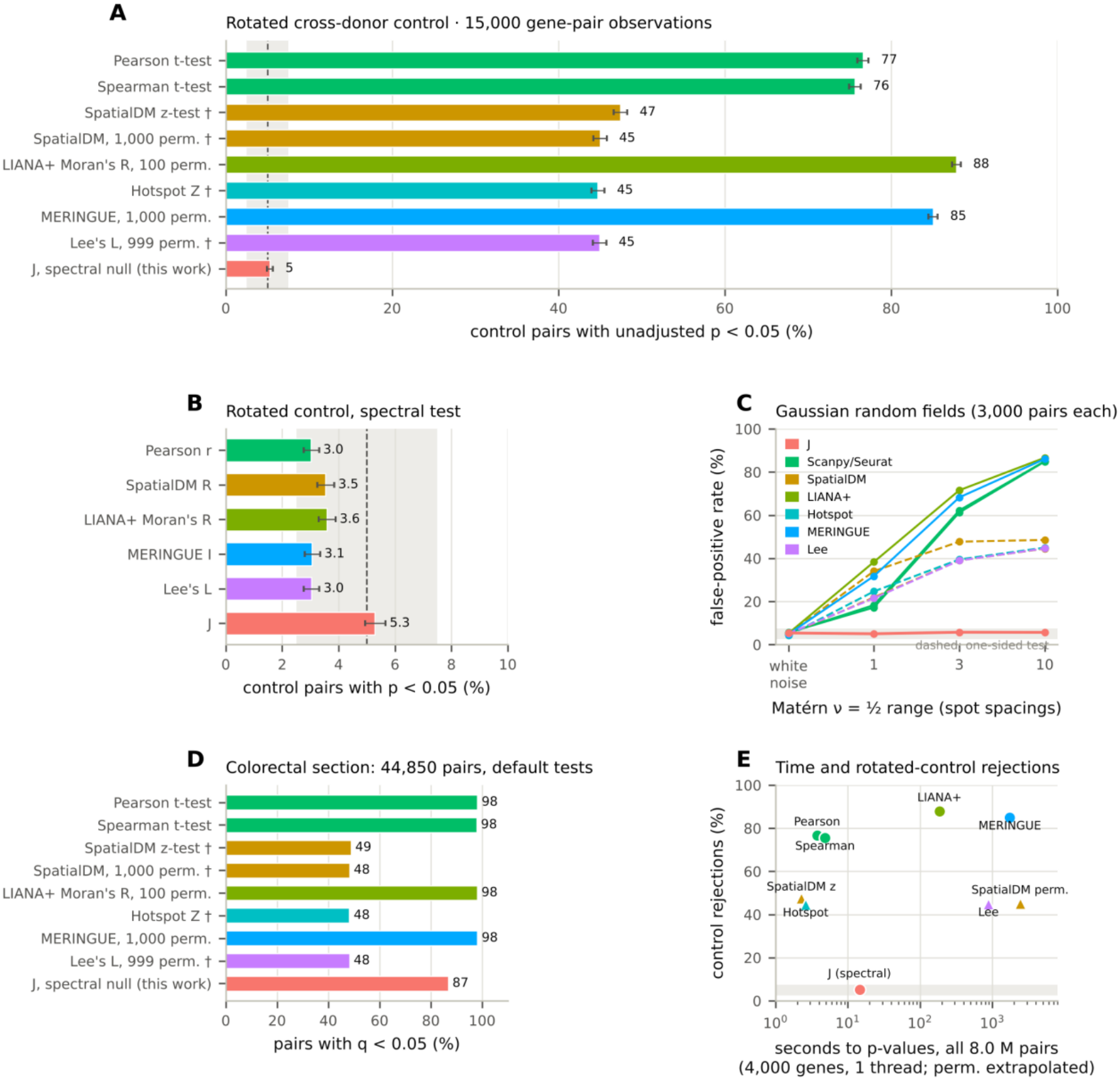
Cross-donor controls and simulated fields test calibration. (A) Percentage of 15,000 cross-donor pairs called significant at unadjusted p < 0.05 after rotating the second section by 180°. Shared anatomy or technical trends can remain after rotation. The dashed line marks the nominal 5% and the band marks 2.5–7.5%. Wilson intervals treat pairs as independent and are descriptive because genes and sections recur; cluster-bootstrap intervals are given in the text. Daggers mark one-sided tests. (B) The same pairs tested under the spectral null using normal-approximation p-values. (C) False-positive rates on independently generated fields. Greater range gives smoother maps. Matérn ν = ½ is shown; the ν = 5/2 settings, including the smoothest field where J rejected 7.8%, are in Table S1. (D) Percentage of 44,850 colorectal pairs called at Benjamini–Hochberg q < 0.05. Biological truth is unknown here. (E) Rotated-control rejection rate against one-thread time to obtain p-values for 4,000 genes. Permutation times are extrapolated. Table 3 specifies the comparator procedures.

The two-sided spectral test for one-step boundary J called 794 rotated-control pairs (5.3%) and 1,594 aligned-control pairs (10.6%). Because the 15,000 pairs share genes and section pairs, we resampled both; the 95% intervals were 4.4–6.2% and 8.8–12.5%. When the comparator statistics used the spectral null with normal-approximation p-values, 3.0–3.6% of rotated pairs and 4.3–5.2% of aligned pairs were called significant (Fig 2B and Table S1). For Pearson’s r the null variance was concentrated in about two effective spectral modes. With Monte Carlo sign flips (4,000 per pair for J and Pearson’s r, 1,000 for Lee’s L), Pearson’s r and Lee’s L each rejected 5.9% of rotated pairs and 10.7% and 10.4% of aligned pairs, while J rejected 5.3% and 10.6%, as with its normal approximation. The aligned excess is therefore shared by all three statistics and follows the shared array-position structure (Supplementary Results). Their conventional tests rejected 71–85% of aligned pairs for two-sided tests and 39–42% for one-sided tests. The conditioning model and the alignment both affected the result.

The paired slides showed concordant spot-level library-size patterns at matching array positions. That signal largely disappeared after rotation. On independently generated smooth fields, one-step spectral J rejected 4.7–7.8% across six settings, within the 2.5–7.5% tolerance interval [18] in five; the exception was the smoothest setting (7.8%). Rejection rose with the range of the field (4.7%, 6.3% and 7.8% at ranges 1, 3 and 10 for ν = 5/2; binomial standard error about 0.4 percentage points), so the test is mildly anti-conservative for smooth fields. On longer-range fields (ranges 20–40 spot spacings) and on piecewise-constant maps of random domains it rejected 6.1–7.2% (Table S17). When two simulated genes of one section shared its real per-spot library sizes but were otherwise independent, J rejected 8.2–8.8%, and 5.5–5.9% after each gene’s library-size component was removed (Fig S5). At α = 0.01 and 0.001, J rejected 1.0% and 0.10% of rotated pairs, and 0.7–1.7% and 0.0–0.4% across the six simulated settings. For those smoothest fields (Matérn ν = 5/2, range 10; Table S1), conventional two-sided tests rejected 88.5–90.0%. Supplementary Results give the full calibration analysis.

### Normal and Monte Carlo tests give similar discovery rates for J in the colorectal section

Spatially smooth maps can align by chance, and a calibrated test must allow for it. In the colorectal section, the spectral test called 0.4% of pairs for Lee’s L, 18% for Moran’s I, 14% for LIANA+ R and 21% for SpatialDM R at q < 0.05. For J the fraction was 86.8%. These fractions use normal-approximation p-values. With Monte Carlo sign flips under the same null, J again called 86.8%, whereas Lee’s L called 64.2% and Pearson’s r 67.0% (32.7% with the normal approximation; Fig 3B). The other statistics were not recomputed. Because the section has no known true associations, these fractions describe how many pairs each statistic calls and are not estimates of power. Called pairs were split almost evenly between opposing (49%) and concordant (51%) scores. Small scores were also called: the smallest called |J| was 0.037 and the median 0.235, and 51% of all pairs were called with |J| of at least 0.2. The test should therefore be read together with the size of J. The scores weight different parts of the spatial spectrum. A median of 94% of each gene’s variance lay in the lower half of the graph spectrum. The null variance of Pearson’s r was carried by a median of 2.1 effective spectral modes (participation ratio), and that of a Lee-type smoothing filter by 2.0. For J it was 51 at scale 1. With about two effective modes, the sign-flip null distribution of a smooth statistic is far from normal, and the normal approximation makes the p-values of Pearson’s r and Lee’s L too conservative. For one-step J, the normal and Monte Carlo calculations both called 86.8% of pairs at q < 0.05. Their decisions at unadjusted p < 0.05 agreed for 99.8% of pairs (99.7% in each cross-donor control), against 83.8% for Lee’s L and 86.5% for Pearson’s r. Correlating increments instead of levels is the spatial analogue of differencing time series to avoid spurious regression [19].

**Fig 3.**
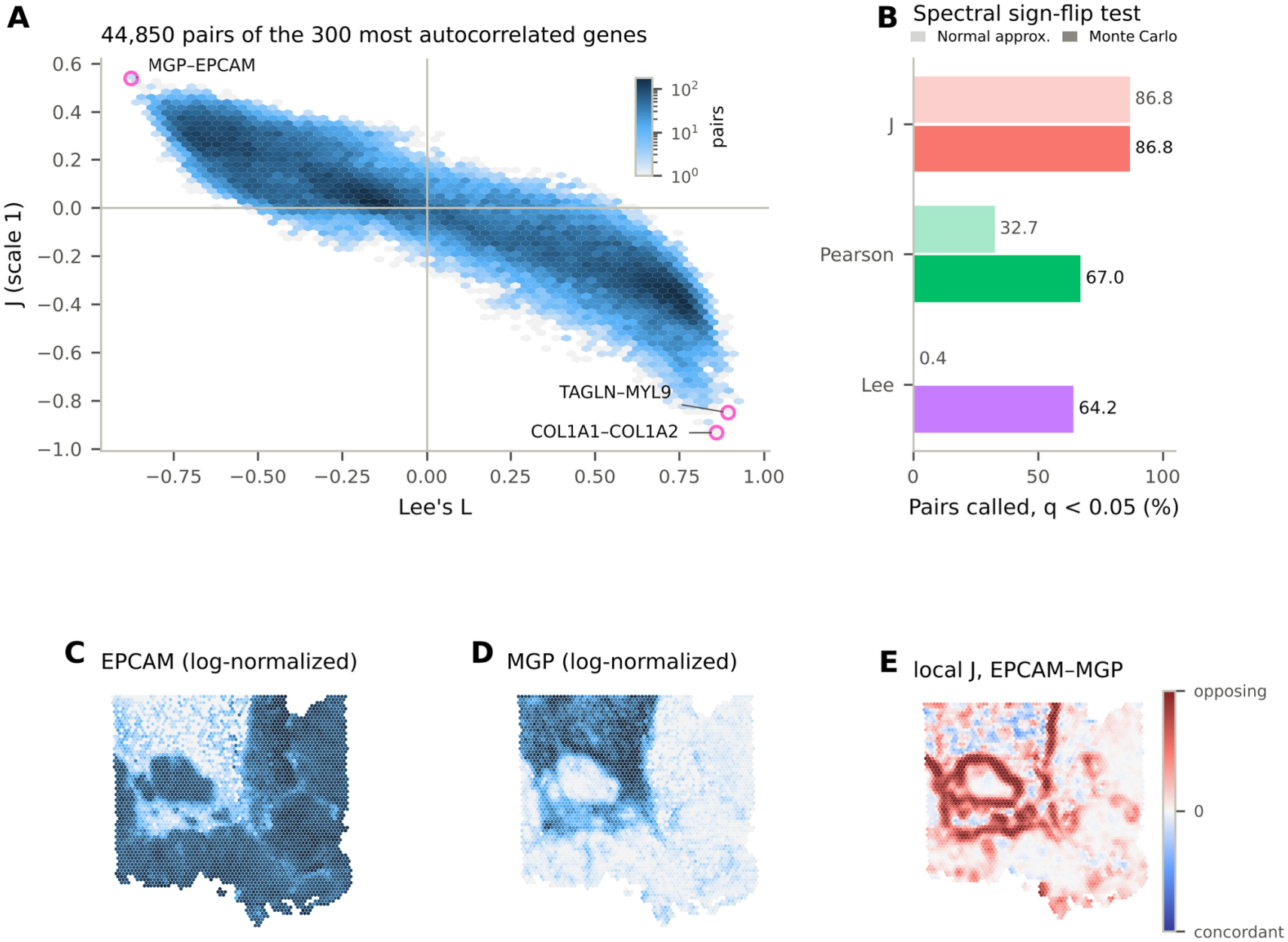
Normal and Monte Carlo tests give similar discovery rates for J in the colorectal section. Colorectal cancer section GSM8594561. (A) Lee’s L against J for all pairs of the 300 most autocorrelated genes; circles mark examples. (B) Pairs called at q < 0.05 under the spectral null with normal-approximation p-values (light) and Monte Carlo sign-flip p-values (dark; 4,000 flips per pair for J and Pearson’s r, 1,000 for Lee’s L). (C,D) Log-normalized expression of EPCAM and MGP (color capped at the 98th percentile). (E) Local J (scale 1, ridge 1) averaged over the edges of each spot; red, opposing; blue, concordant.

The most strongly opposed pairs joined epithelial genes (EPCAM, ELF3, CEACAM5, KLF5, CLDN7, LGALS4) with stromal genes (MGP, C1S, C1R, COL1A1, COL3A1, VIM, MMP2; Table S4). For MGP–EPCAM, boundary J was +0.539, indicating opposite changes across neighboring spots. The conditional spectral test gave z = 13.25, and none of 4,000 sign-flip randomizations reached the observed score (Monte Carlo p = 0.00025, the smallest attainable). After adjustment across 44,850 pairs, the pair met the 0.05 discovery threshold. Lee’s L was −0.877 for the same measured maps, with z = −2.37 under the normal approximation (p = 0.018, q = 0.066) and Monte Carlo p = 0.001, the smallest attainable with 1,000 randomizations. The edge-level map of boundary J outlined the epithelial–stromal interface (Fig 3C–E). Removing each gene’s library-size component in the gradient domain left the proportion of significant J pairs essentially unchanged (87% before, 87% after). This analysis is descriptive, because the section has no independent boundary annotation.

### Boundary J recovers adjacent exclusive domains

We generated counts for layer-restricted markers on the 12 measured DLPFC layer maps, using the observed spot library sizes. The log-mean effect β multiplies a layer indicator softened over neighboring spots. From indicator 0 to 1, β = 2 gives a factor of *e*^2^ (about 7.4) in expected intensity at equal depth and background. Graded boundary spots have intermediate effects. The simulated genes retain background expression. By contrast, the subscript in *J*_4_ denotes four diffusion steps applied to the resulting expression before scoring. β controls signal generation and *s* controls analysis. The observed gene panels have no assigned β.

For adjacent versus distant layers, four-step J had mean AUROC 0.606, 0.853 and 0.995 at β = 0.5, 1 and 2 (Fig 4D). Hotspot led at β = 0.5 (0.657) and remained the strongest co-localization score at β = 1 (0.736) and β = 2 (0.802). At β = 2, four-step J exceeded the best non-J score of the original benchmark in each of the 12 sections (Fig 4B); two-step J reached 0.990 and one-step J reached 0.94881, close to negative codispersion (0.94892) and signed gradient Q (0.94851). Gradient scores derived from StarTrail [34], a Gaussian-process method added after the benchmark protocol was fixed, reached 0.635, 0.797 and 0.808 with its pre-smoothing and 0.565, 0.765 and 0.982 without it at β = 0.5, 1 and 2. For adjacent versus same-layer pairs at β = 2, four-step J and several co-localization scores ranked with lower values first reached 1.000 (Fig 4C). At weaker effects the pre-smoothed StarTrail score was highest (0.916 at β = 0.5 and 0.9996 at β = 1, against 0.797 and 0.993 for four-step J). Fig 4A–C shows results at β = 2. The scale comparison and the emphasis on β = 2 were exploratory. Table S13 gives the original method-by-effect comparisons.

**Fig 4.**
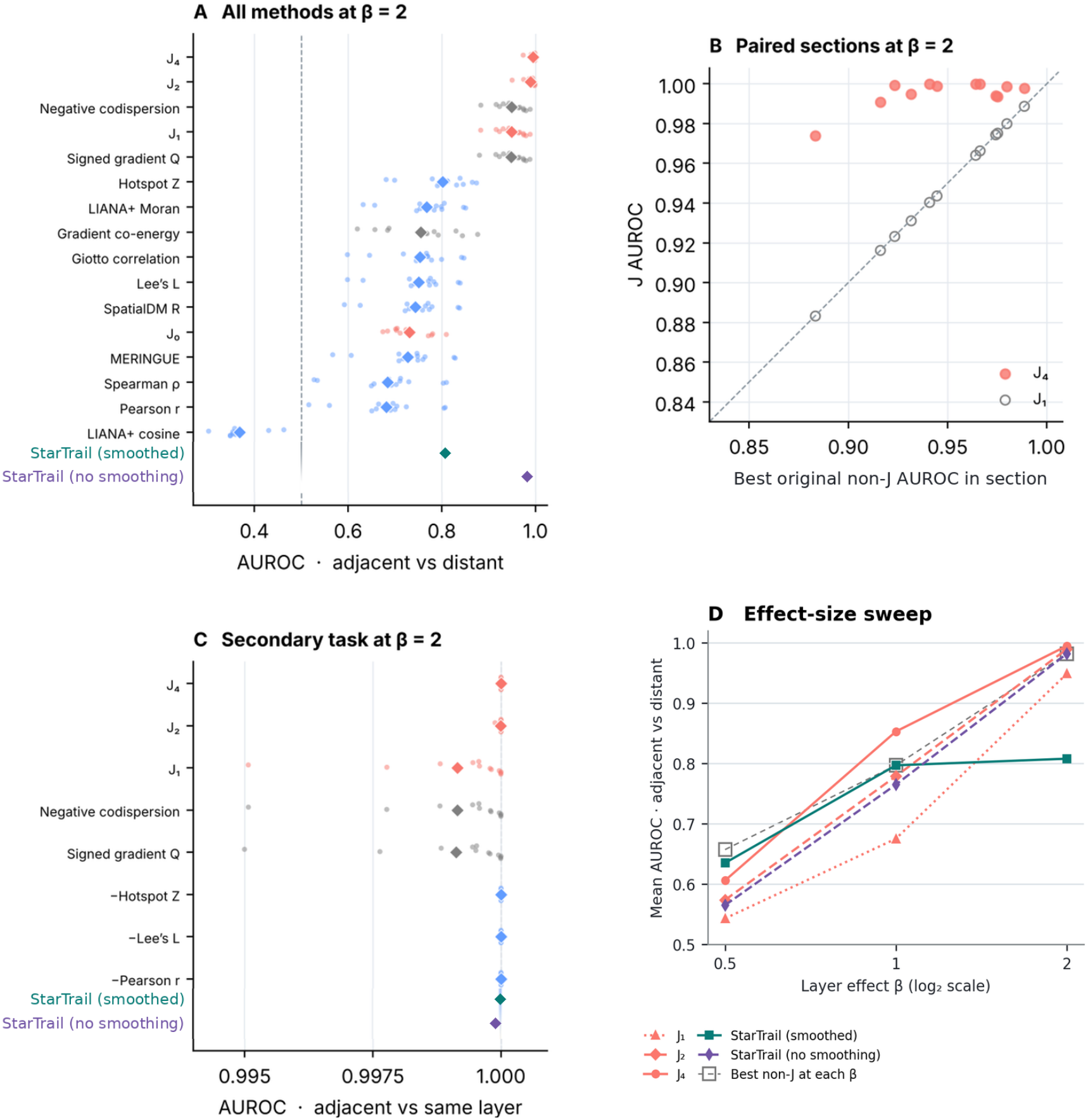
Boundary J recovers adjacent exclusive domains. Pair-level accuracy with simulated exclusive markers on 12 measured DLPFC layer maps. β is the log-fold effect of a marker in its own layer (β = 2, about 7.4-fold); J_s_ is boundary J after s diffusion steps. (A) Adjacent versus distant pairs at β = 2. Points show sections and diamonds show means. In A and C, only means are shown for StarTrail. (B) Paired section-level comparisons of J at scales 1 and 4 against the best non-J method from the original benchmark in the same section (dashed line, equal AUROC). (C) Adjacent versus same-layer pairs at β = 2 for selected scores. A minus sign denotes lower co-localization ranked first. (D) Adjacent versus distant AUROC across β = 0.5, 1 and 2 on a base-2 axis. Each section contributes five simulations per effect. The best non-J mean in D includes both StarTrail versions.

### Signed edge maps locate the interface

For each edge, local boundary J pools changes on neighboring edges and adds a ridge to stabilize windows with little expression change. In 64 known-interface simulations on observed MERFISH coordinates, regularized J reached median average precision 0.345 and exceeded LIANA+ weighted Pearson (0.202) in every paired replicate. The unnormalized gradient baselines were as strong or stronger (0.37 and 0.38; Fig 5A). For simulated exclusive cortical markers, intersection over union (IoU) at the true interface size reached 0.19 and 0.29 at β = 1 and 2, against 0.21 for LIANA+ local Pearson at β = 2 (Fig 5B). The signed StarTrail score reached average precision 0.175 with pre-smoothing and 0.068 without it on the MERFISH simulations, and IoU 0.051 and 0.247 at β = 2 on the cortical maps. Jetwork fitted in-sample to the focal pair alone reached average precision 0.177; its cortical IoU was 0.011, 0.161 and 0.467 at β = 1, 2 and 3, the highest per-pair value shown only at β = 3. These comparisons quantify localization when the target is known.

**Fig 5.**
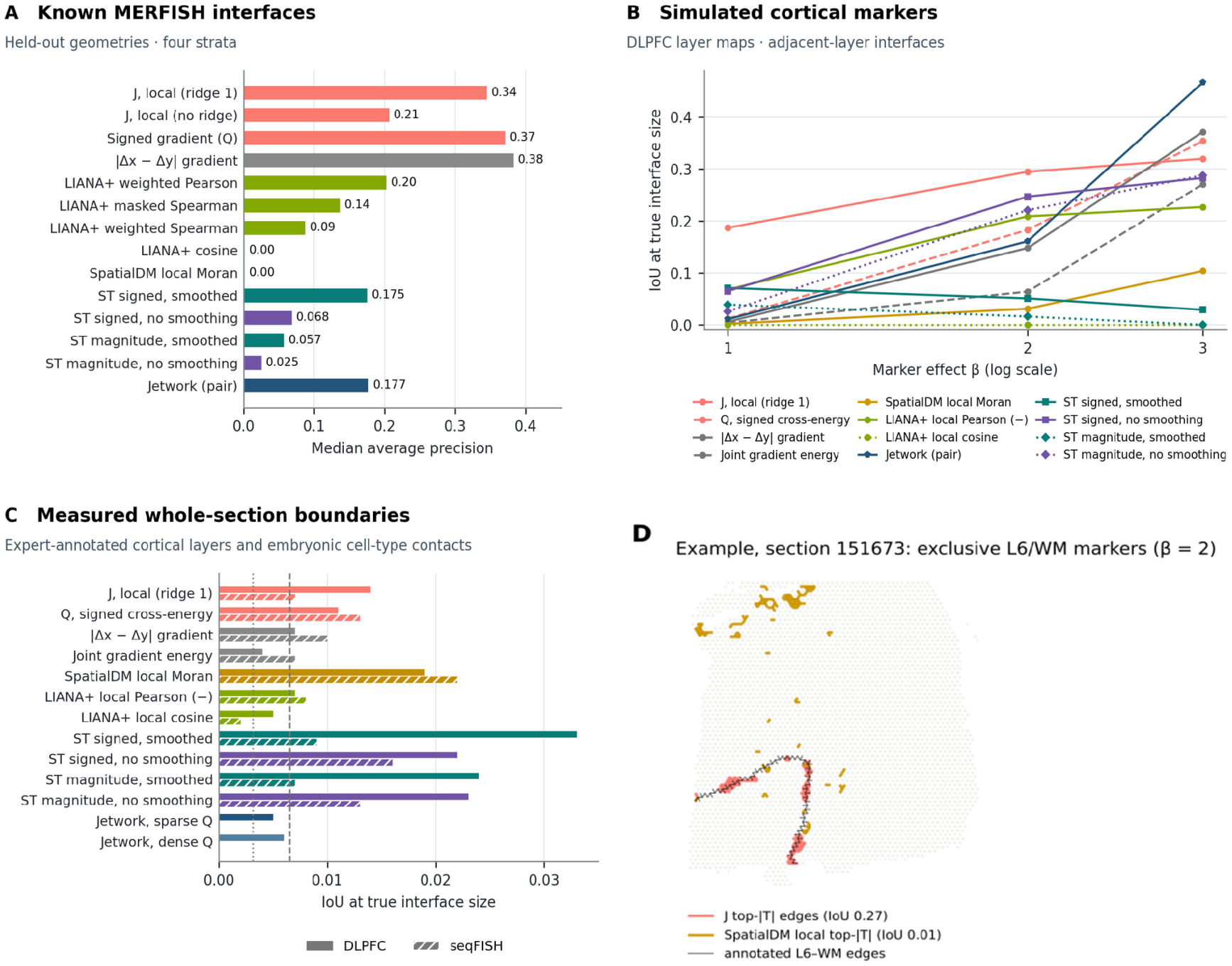
Signed edge maps locate the interface. (A) Known truth on two held-out MERFISH geometries: median average precision over four strata (16 replicates each) for edges crossing a focal opposing interface; LIANA+ and SpatialDM scores from the official packages. (B) Jaccard index (IoU) at the true interface size for exclusive markers simulated on the real DLPFC layer maps (12 sections, 2 replicates, adjacent-layer boundaries). (C) The same metric for real marker pairs against expert-annotated DLPFC layer boundaries and seqFISH cell-type contacts; dashed and dotted lines, chance. (D) Example: the annotated L6–white-matter edges and the top-|T| edges of regularized J and of SpatialDM’s local score. In A–C, ST denotes scores derived from StarTrail gradients. Signed and magnitude scores were evaluated with and without pre-smoothing. With pre-smoothing in seqFISH, a finite-difference step of 0.8 times the median nearest-neighbor distance gave IoU 0.011 (signed) and 0.007 (magnitude). Jetwork in A and B was fitted to the focal pair in each scored scene (in-sample); in C it supplies one full-panel map per section from a network trained on the other biological units. Table S3 reports a separate six-marker comparison with its metagene control.

Detecting measured whole-section boundaries was harder. For measured cortical and embryonic marker pairs, mean IoU at the true interface size was at most 0.033 for every score (Fig 5C), so even the best maps recovered only a small fraction of the annotated interface edges. The pre-smoothed signed StarTrail score was highest in cortex (0.033) and SpatialDM in embryos (0.022); regularized J reached 0.014 and 0.007. A held-out Jetwork, which supplies one edge map for all marker pairs of a section, reached 0.005 with the sparse network and 0.006 with the dense network in cortex, and 0.000 in embryos. A signed boundary map is most informative when interpreted with the measured expression and tissue anatomy, as in Fig 10. Supplementary Tables S3, S5–S6 and S9–S12 report local controls, alternate metrics and the measured MERFISH pilot.

### J ranks different pairs from co-localization statistics

To compare rankings without labels we used Jaccard indices [28] on the same 300-gene panel per donor. The co-localization statistics largely measure one property. Within a section, the top 1% of pairs of SpatialDM, LIANA+, MERINGUE and Lee’s L overlapped 0.87–0.95 with one another and 0.62–0.67 with Pearson’s r. The top pairs of J overlapped none of them (Jaccard index 0.00; 0.03 with the laboratory’s Jaccard similarity), and concordant J (most negative) overlapped them weakly (0.09–0.18; Fig 6B).

**Fig 6.**
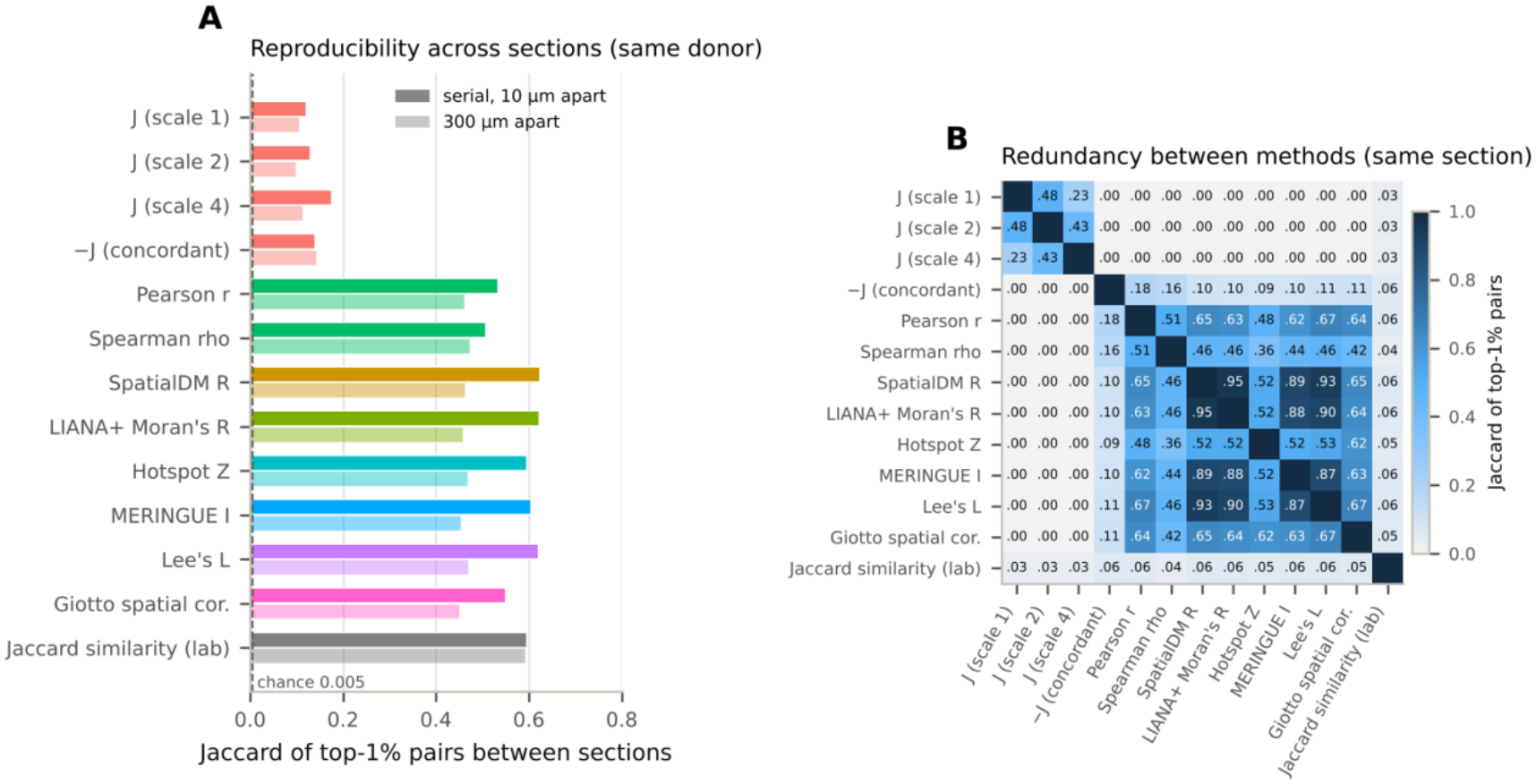
J ranks different pairs from co-localization statistics. Jaccard overlaps of top-ranked pairs. (A) Reproducibility: Jaccard index of each method’s top 1% of the 44,850 pairs of a donor’s 300-gene panel between serial sections 10 µm apart (solid) and 300 µm apart (light); six section pairs each; dashed line, chance. (B) Redundancy: mean Jaccard index between methods’ top-1% pairs within a section (12 sections).

The two rankings are complementary. Touching but distinct domains should co-localize at the scale of a neighborhood and change in opposite directions across their shared edges. We fitted a logistic model on within-section percentile ranks of a co-localization statistic, J and their product, on two donors, and evaluated it on the third. With distant-layer and same-layer pairs pooled as negatives, the combined model reached AUROC 0.727 with Hotspot (0.684 alone) and 0.722 with Lee’s L (0.677 alone). Part of that gain does not come from J. The pooled negatives lie on both sides of the positives in co-localization, so a model with the co-localization rank and its square, without J, reached 0.727 with Hotspot and 0.714 with Lee’s L. Adding J and the product term to that quadratic model gave 0.743 and 0.733, higher in all 12 held-out sections for both. Because sections from one donor are correlated, we also averaged within donor: the gain from J was 0.009, 0.025 and 0.012 with Hotspot and 0.013, 0.032 and 0.014 with Lee’s L in the three donors. With distant-layer pairs alone as negatives the gain was 0.002 (donor means −0.003 to 0.005). In the seqFISH embryos, where markers of touching types overlap more, the gain was negligible: with same-type pairs pooled with separated pairs as negatives, as in cortex, the combination with Lee’s L reached 0.744 against 0.743 for Lee’s L alone; with separated pairs only it reached 0.771 against 0.774 (Table S16).

Reading sharp transitions has a cost in reproducibility. Between serial sections of the same donor, 10 µm or 300 µm apart, co-localization statistics shared 0.51–0.62 and 0.45–0.47 of their top 1% of pairs (chance 0.005). J shared 0.12–0.18, far above chance but much less, and its overlap rose with the smoothing scale, consistent with spot-level noise in its high-frequency components (Fig 6A). StarTrail gradient scores, which smooth each gene with a Gaussian process, shared 0.35 and 0.32 of their top pairs with pre-smoothing and 0.28 and 0.27 without it. Their top pairs overlapped those of every co-localization statistic by at most 0.004 and those of four-step J by 0.12, so an opposition score computed by an independent method also ranked pairs differently from co-localization statistics (Table S19).

### All pairs at the cost of Lee’s L

J needs one Gram matrix 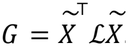. A general matrix product costs twice as much as the symmetric product 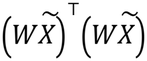 behind Lee’s L. Because *ℒ* is positive semidefinite and sparse, the package factors *ℒ* + ε*I* = *R* ^*⊤*^*R* once per section with a symmetric sparse LU (ε = 10^−13^ d_max_). It then forms 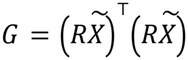 as a symmetric rank-k update, the same BLAS operation as Lee’s L. The relative error in G is about 10^−13^. The spectral test uses the same device: the filter h is non-negative, so both the J Gram and its null variance are symmetric rank-k updates.

On 3,611 spots and one CPU thread, all 7,998,000 pairs of 4,000 genes took 1.51 s for J, 0.81 s in float32, 1.17 s for Lee’s L, 2.02 s for bivariate Moran’s I and 0.98 s for Pearson’s r, against 2.37 s for an earlier implementation of J that formed the full matrix product. J with approximate spectral p-values and Benjamini–Hochberg q-values for every pair took 6.7 s (4.7 s in float32) after a one-time eigendecomposition of 7.8 s, whereas the permutation tests of the ecosystem packages take an extrapolated 3–40 minutes (Fig 7). On an Apple M4 Max with custom Metal kernels through MLX, all pairs of 4,000 genes took 60.6 ms for J and 48.6 ms for an equally optimized Lee’s L, against 486.9 ms for our original 2021 implementation on the CPU. The largest float32 deviation from the float64 J was 1.25 × 10^−6^. Regional J, which averages five scales, took 2.19 s on the CPU of the same machine and 351 ms on its GPU. StarTrail fits a Gaussian process to each gene. Single-thread fits of 20 genes in section 151673 averaged about 154 s per gene with pre-smoothing and about 300 s without it, which extrapolates to approximately 171 and 332 CPU-hours for 4,000 genes before any pair is scored (Fig 7A). On the same section and 4,000 genes, a full Jetwork run took 6.47 s on one core: smoothing (0.28 s), all-pairs J (1.16 s), network construction (3.31 s) and scoring of 10,519 edges (1.72 s). With the 351 seqFISH genes it took 0.37–0.48 s per embryo.

**Fig 7.**
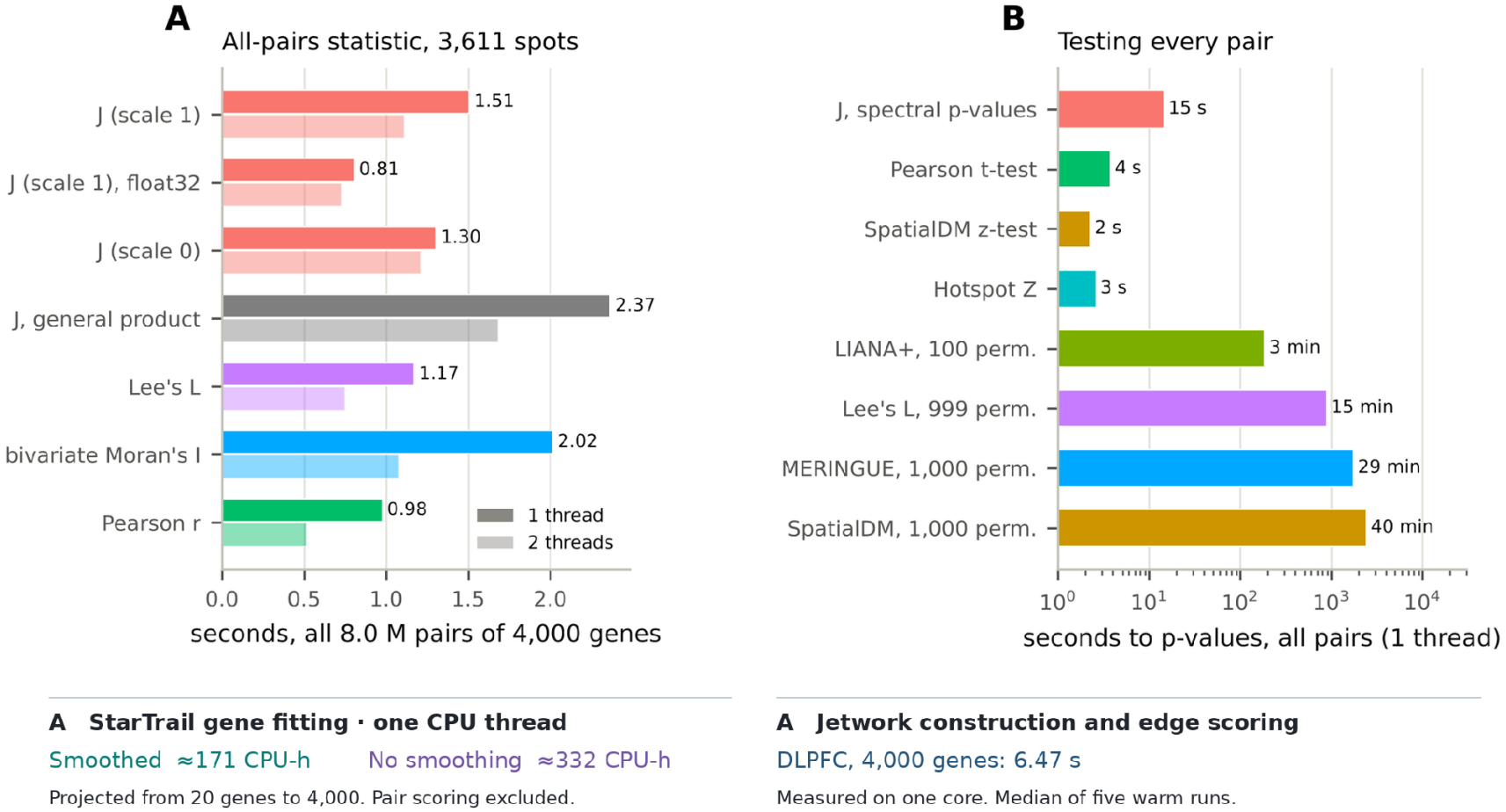
All pairs at the cost of Lee’s L. (A) All-pairs statistics for 4,000 genes on 3,611 spots from raw values (one and two CPU threads; median of three warm runs); ‘J, general product’ is an earlier implementation of J that formed the full matrix product. (B) Time to p-values for all pairs on one thread: J with the spectral null (including the one-time eigendecomposition) and each ecosystem default test; permutation tests are extrapolated from one all-pairs evaluation. Calibration is shown in Fig 2. The two notes beneath the panels add timings to A. The StarTrail values extrapolate one-thread gene-fitting time from 20 genes to 4,000 and exclude pair scoring; StarTrail has no gene-pair test for B. The Jetwork total is the median of five measured runs after warm-up; its all-pairs J step (1.16 s) uses the opposition-layer settings on smoothed expression and therefore differs from the 1.51 s shown for J.

The Python and R packages implement both scores. For a two-column matrix of normalized expression aligned to the rows of a spatial graph, the Python calls below return the pair’s regional concordance, its signed boundary score and a local edge map. The package also accepts precomputed increments through `juxtaposed_value`.

~~~
import juxtaposed as jx
regional = jx.regional_juxtaposition_matrix(pair, graph)[0, 1]
boundary = jx.juxtaposition_score(pair[:, 0], pair[:, 1], graph)
edges = jx.score_edges(pair, graph, scale=1, ridge=1)
~~~

The rows of `edges.endpoints` identify the neighboring sites and `edges.j` gives their local scores. Boundary and regional all-pairs calculations also accept accelerator backends. The CPU backend is available on all platforms. The tests and hardware used for the timing comparisons are given in Methods and Table S8.

### Choosing between the two scores

The two juxtaposition scores answer different questions (Table 2). Regional J asks whether two genes share neighborhoods. Boundary J asks whether they change in opposite directions across the same edges, and where.

**Table 2.** Choosing a juxtaposition score from the biological question.

| Question about a pair of genes | Score and readout | Observed example |
|---|---|---|
| Do the markers occupy the same neighborhoods? | Regional J averages concordance across five spatial scales. Positive values indicate shared regional expression or depletion. | Eng and Aplnr in the mouse embryo, +0.416 (Fig 11). |
| Does one marker rise where the other falls? | Boundary J measures signed changes across the same graph edges. Positive values indicate net opposition. Inspect the edge map to locate the contributions. | CST3 and PPP3CA in human cortex, +0.405 on the annotated layer 1–2 interface (Fig 10). |
| Both genes are spatially patterned, but cross L is near zero. Do their domains meet? | Inspect both self terms, then evaluate signed boundary J and the expression maps at a stated scale. | Touching and separated domains with identical self L and cross L of equal magnitude but opposite sign (Fig 1A). |

### Use regional J for shared neighborhoods and anatomical proximity

Markers assigned to adjacent layers or contacting cell types can share a broad expression domain. In 6,400 cortical and 450 embryo positive pair observations, the annotated interface accounted for only 1.66% and 1.20% of total gradient energy, respectively (means of within-specimen medians). For those pairs, ordinary same-site Pearson correlation was positive in 83% of cortical and 78% of embryonic observations. Anatomical proximity of measured markers is therefore a co-localization question, and regional J is the score for it (Table 2).

Regional J uses the sum of expression at the two ends of each edge and averages concordance over 1, 2, 4, 8 and 16 diffusion steps. In human cortex, it ranked adjacent above distant layers with mean AUROC 0.8054. Matched-scale Pearson reached 0.8048 and Hotspot 0.7988. The two smoothed scores captured much the same signal: regional J exceeded matched-scale Pearson by 0.0007 (donor means 0.0005, 0.0007 and 0.0008) and Hotspot by 0.0067 (donor means 0.0035, 0.0072 and 0.0093). Regional J was added after one-step boundary J ranked adjacent below distant layers in this task (mean AUROC 0.451; Table S16). In embryos, regional J reached 0.7773 for contact enrichment and 0.7451 for high versus low contact rates. Giotto reached 0.7786 for enrichment (difference −0.0013; −0.0021 to −0.0005 across the three embryos) and Hotspot reached 0.7606 for contact rate (Fig 8). The cortical and embryo enrichment tasks use markers chosen in other specimens. Scores that rank opposition first were far less accurate on these tasks, as one-step boundary J had been on cortical adjacency and contact enrichment (0.451 and 0.389; Table S16). StarTrail gave mean AUROC 0.392 and 0.445 for cortical adjacency, 0.335 and 0.365 for embryonic contact enrichment, and 0.568 and 0.622 for high versus low embryonic contact rate (with and without pre-smoothing, respectively; Table S19 gives average precision, Jaccard and the MERFISH sections). Held-out Jetwork pair scores gave 0.404, 0.429 and 0.621 on the same three tasks with the sparse network and 0.386, 0.402 and 0.571 with the dense network. On four additional MERFISH sections from two mice, anatomical transfer was weak for every score, including regional J (0.543) and Hotspot (0.547; Table S14 and Supplementary Results).

**Fig 8.**
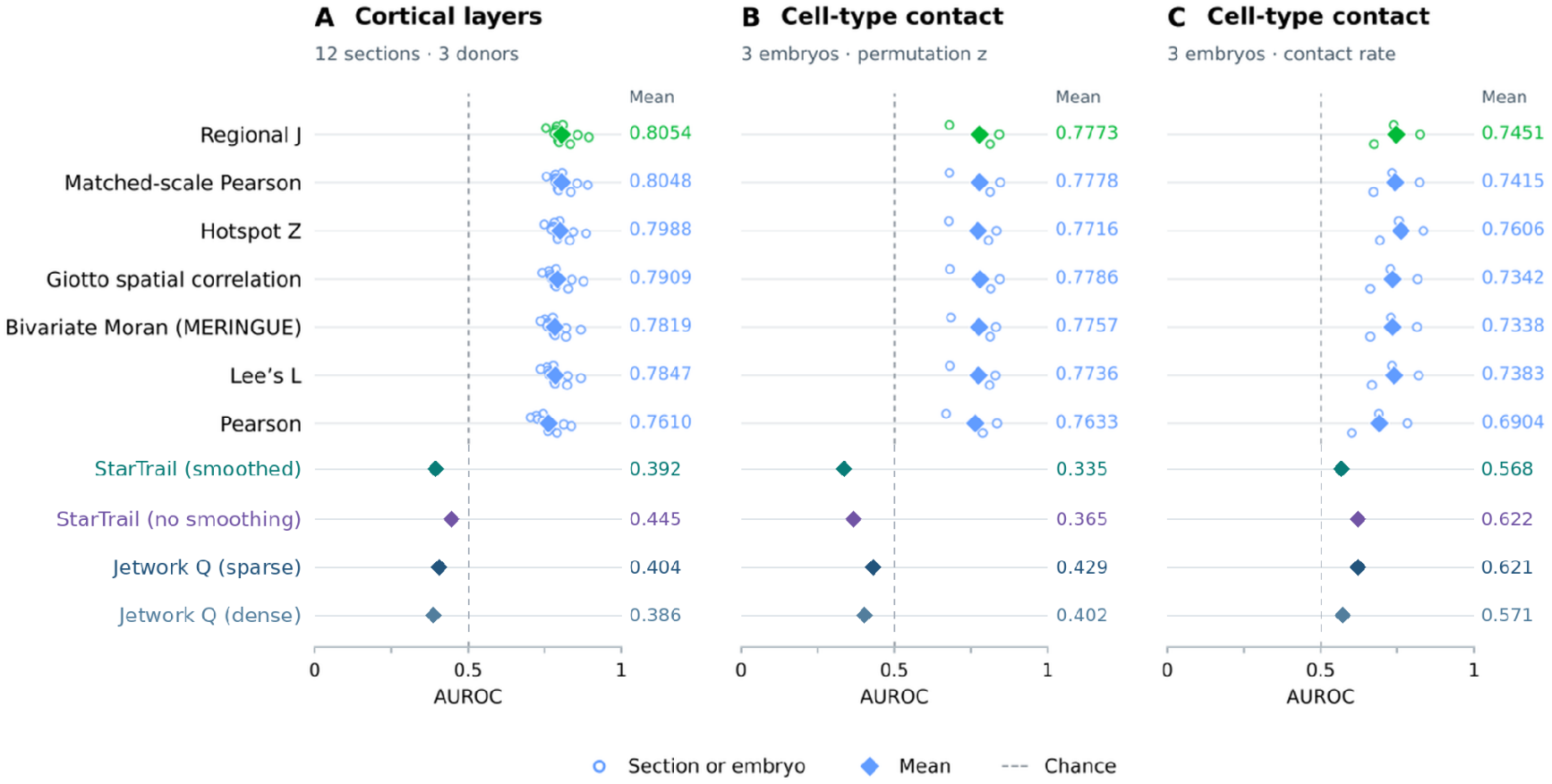
Use regional J for anatomical proximity. Regional J and comparator scores for anatomical proximity in measured expression. (A) Adjacent versus distant cortical layers. (B) Embryonic cell types with enriched versus depleted contact. (C) High versus low cell-type contact rate, with markers selected within each embryo. Open points represent specimens and diamonds are equal-weight means. AUROC is computed with higher scores ranked first for every method. StarTrail and Jetwork are shown as means only, and for both a higher score means stronger opposition; Jetwork uses held-out network weights. For pre-smoothed StarTrail, a finite-difference step of 0.8 times the median nearest-neighbor distance gave mean AUROC 0.321 in B and 0.561 in C. The matched Pearson control uses the same graph and five diffusion scales as regional J. Fig S1 and Tables S2 and S14 give results for the original comparators.

### Use boundary J for opposing transitions and for touching versus same-domain markers

Changing the comparison group changes the biological question. In Fig 9, positives are pairs of markers assigned to distinct adjacent cortical layers or to distinct embryonic cell types with enriched contact. Negatives are two different genes marking the same layer or the same type. Each specimen contributed its own rankings. The 12 cortical sections yielded 6,400 adjacent and 3,420 same-layer pair observations. The three embryos yielded 450 enriched-contact and 149 same-type observations. One-step boundary J gave mean AUROC 0.727 in cortex (section range 0.687–0.770) and 0.770 in embryos (range 0.736–0.815). An AUROC of 0.727 means that, averaged over sections, an adjacent-layer pair ranked above a same-layer pair in about 73% of such comparisons, giving ties half credit.

**Fig 9.**
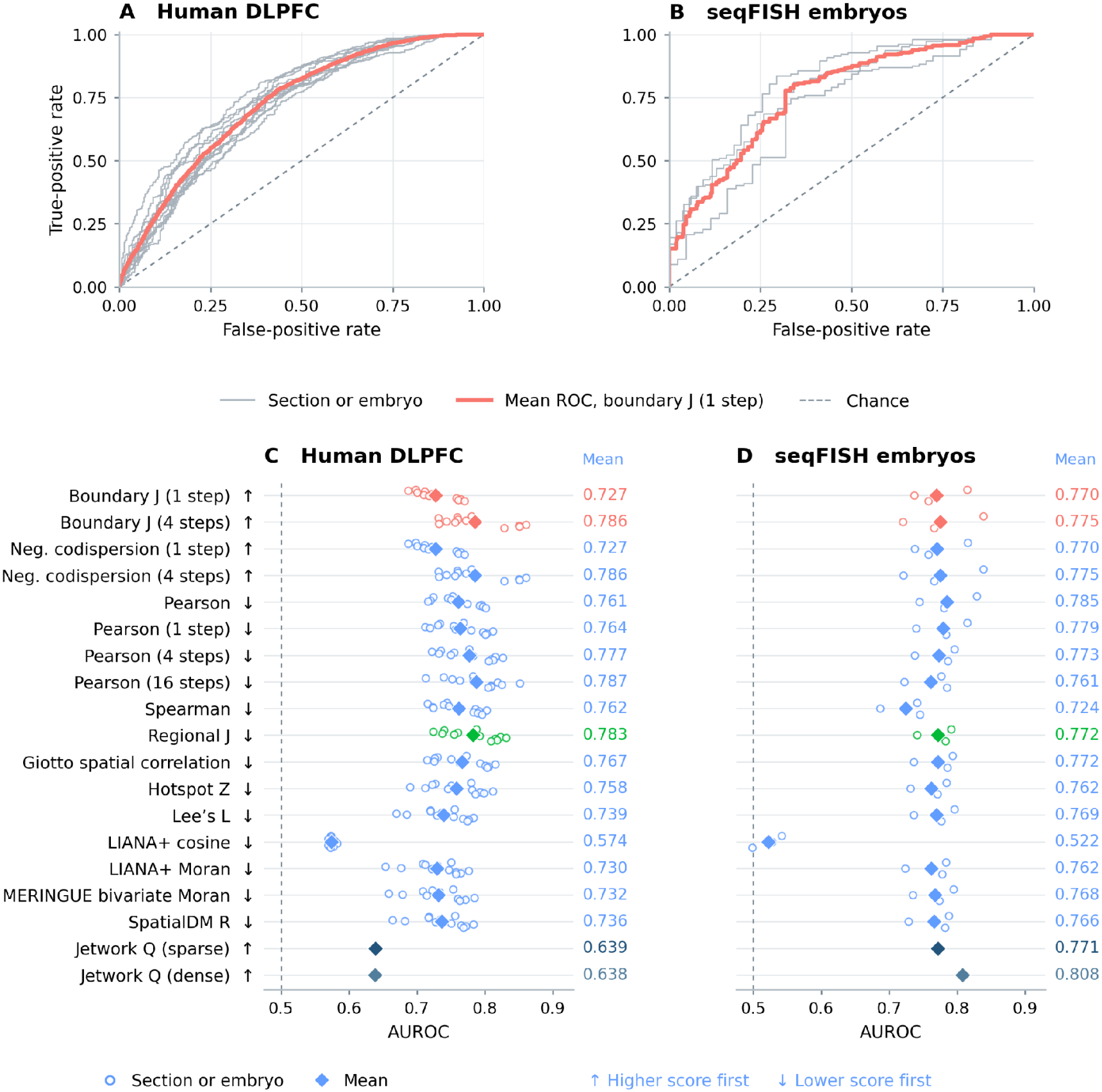
Identifying markers of touching versus shared anatomical domains. (A, B) ROC curves for one-step boundary J in 12 human cortical sections from three donors and three mouse embryos. Gray lines show individual specimens. The red line averages their true-positive rates at each false-positive rate. (C, D) AUROC for each method on the same pairs. Open circles show specimens and diamonds show their equally weighted means. Arrows indicate which scores rank first. Higher boundary J or negative codispersion predicts touching, as does lower co-expression. Cortical positives mark adjacent layers. Embryonic positives mark distinct cell types with a contact enrichment z-score of at least 3. Negatives mark the same layer or cell type. Markers were selected in other donors or embryos. Held-out Jetwork (sparse and dense networks) is shown as means only; both rank larger opposition first. Table S15 lists these values and the network sensitivity analysis.

The median one-step boundary J was negative in both classes in all 15 specimens. Touching pairs tended to have weaker concordance across edges, so this ranking did not require a positive J. In the exploratory four-step comparison, boundary J reached mean AUROC 0.786 in cortex and 0.775 in embryos (Fig 9C,D). Negative codispersion at the same scale differed from J by less than 0.001 in each cohort. Co-localization scores reach the same task in reverse, because markers of the same domain co-express strongly: ranked with lower co-expression first, four-step Pearson reached 0.777 in cortex and 0.773 in embryos, 16-step Pearson 0.787 in cortex and unsmoothed Pearson 0.785 in embryos. At one step, boundary J (0.727 in cortex, 0.770 in embryos) ranked below unsmoothed Pearson read in reverse (0.761 and 0.785; cortical difference −0.033, donor means −0.044, −0.023 and −0.033; Table S15). Four-step boundary J came within 0.002 of the best of them in cortex (donor-level differences +0.012, −0.053 and +0.036) and 0.010 in embryos (J minus unsmoothed Pearson ranged from −0.025 to 0.010 across the three embryos) without reversing its sign, and it adds the edge map. Table S15 shows the effect of score direction and diffusion scale. On the same pairs, held-out Jetwork pair scores gave mean AUROC 0.639 with the sparse network and 0.638 with the dense network in cortex, below boundary J, and 0.771 and 0.808 in embryos (Fig 9C,D; Table S15).

### How to read both scores on the same tissue section

A transition can be clear at one boundary yet weak across a section. We selected CST3 and PPP3CA in the other two donors. In the held-out cortex, one-step boundary J was +0.052 across the section and +0.405 on the 204 edges crossing layers 1 and 2 (Fig 10). These edges, identified by published layer labels, accounted for just 2.26% of total gradient energy. Whole-section regional J was −0.358. A second pair chosen in the training donors, NEFL and TUBB2A, occupied similar regions (regional J +0.763, boundary J −0.108, Fig S3). The top markers of the two most frequently contacting neighboring layers, MALAT1 and HPCAL1, were chosen by anatomy alone. Both whole-section scores were weak (Fig S4).

**Fig 10.**
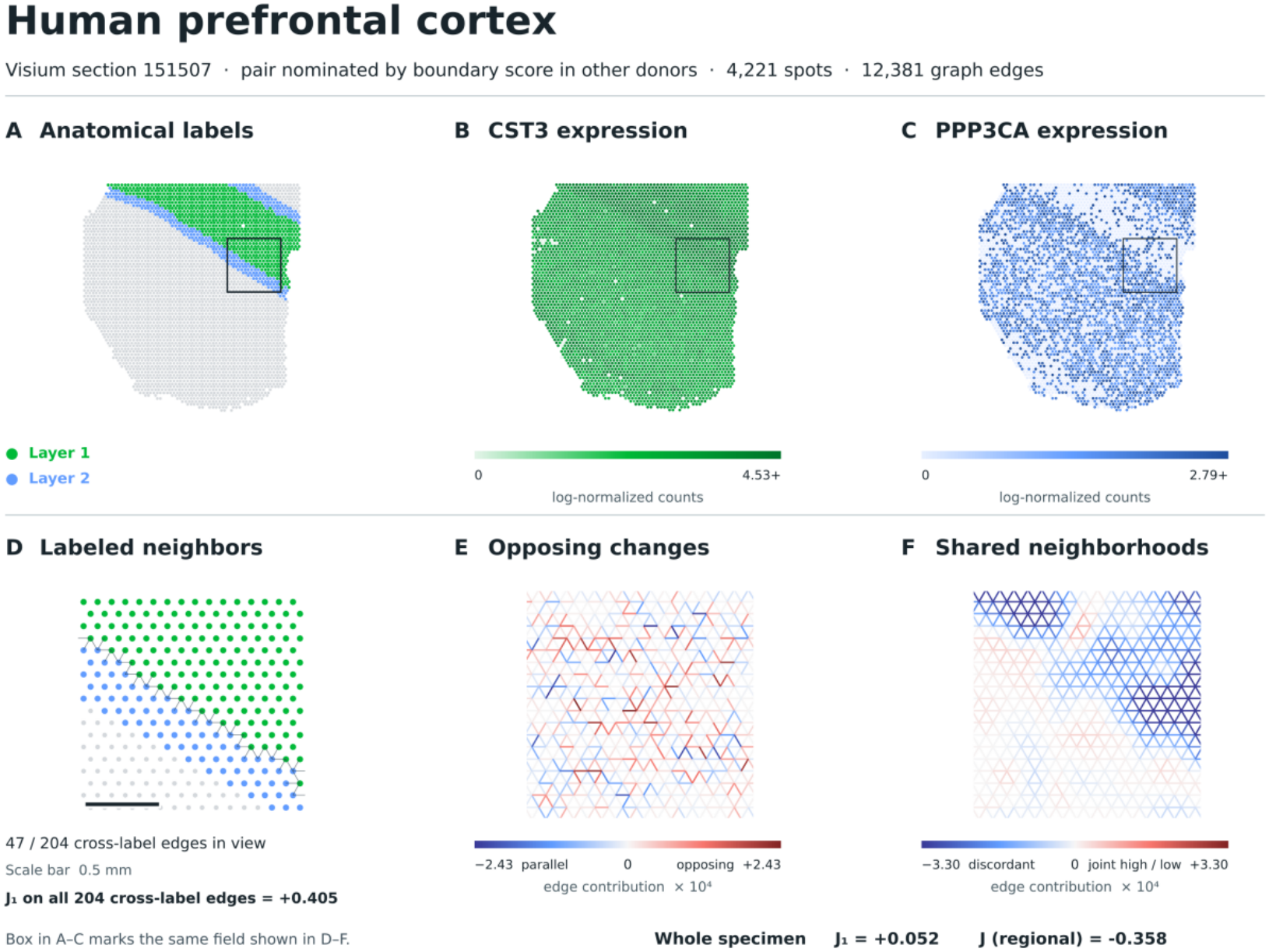
Opposing cortical expression changes for CST3 and PPP3CA in human DLPFC section 151507. A shows the layer annotation. B and C show the two measured expression profiles on the same spots. D enlarges the boxed region and marks the reference edges crossing layers 1 and 2. E and F show signed edge contributions to whole-tissue boundary J and regional J. Each edge color uses its own panel’s scale. Expression colors are capped for display only. Pair selection used the two other donors.

Eng and Aplnr illustrate regional concordance in single cells. We chose the most frequently contacting annotated cell types among eligible positive type pairs in embryo 1, then chose one marker per type from the other embryos. The 724 edges connecting endothelium and haematoendothelial progenitors had a contact-enrichment z-score of 40.38. Eng and Aplnr occupied similar areas of the embryo. Regional J was +0.416, while boundary J was −0.216 and remained negative on the reference edges themselves (Fig 11). These maps locate shared expression and opposing transitions. Static tissue sections do not determine signaling direction or a causal interaction.

**Fig 11.**
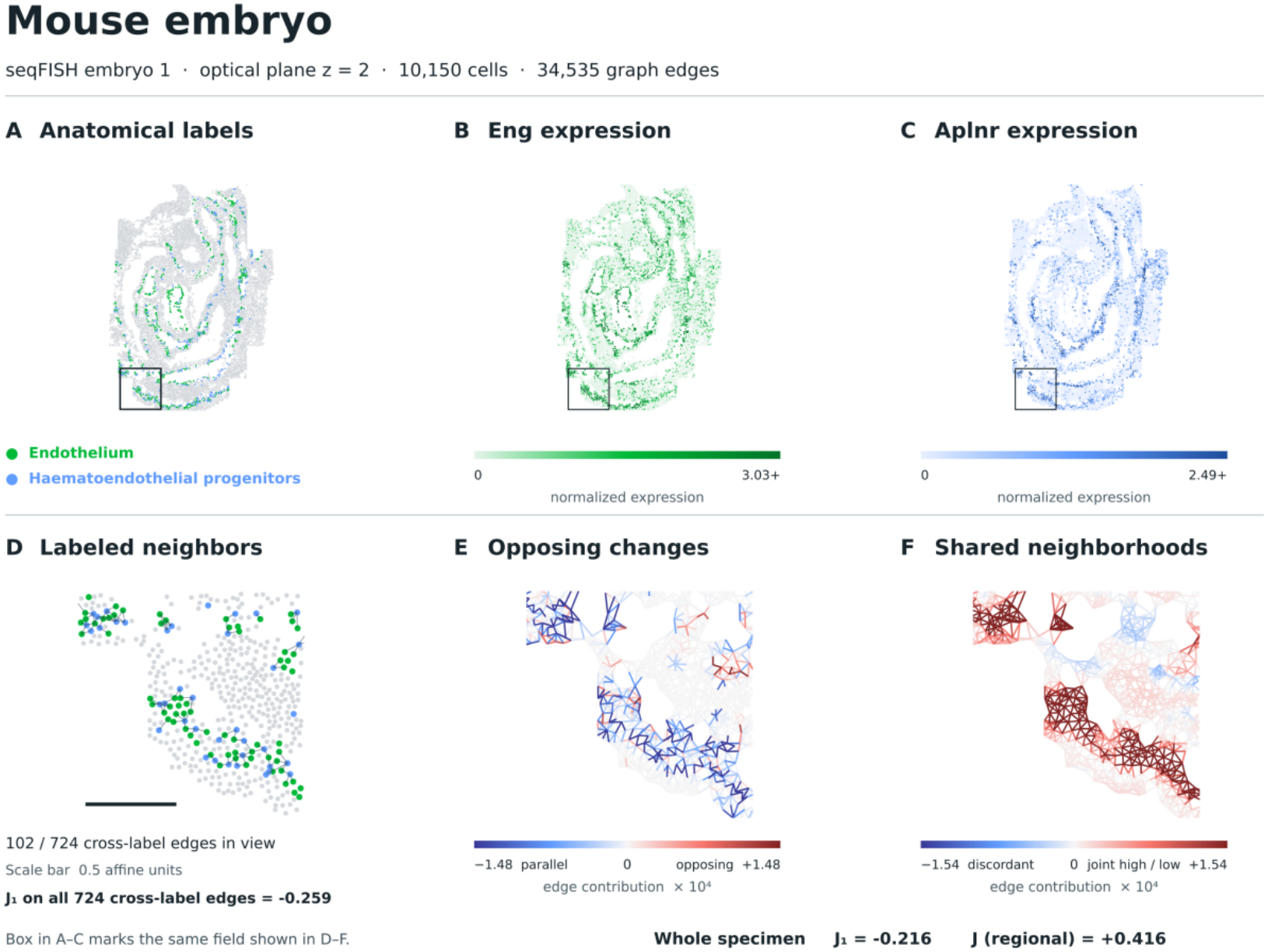
Shared regional expression of Eng and Aplnr in the seqFISH mouse embryo. A shows the annotated cell populations in embryo 1. B and C show measured expression at cell coordinates. D shows graph edges connecting the annotated types in the boxed region. E and F show the contribution of each edge to the two global scores. In F a positive contribution can arise from shared elevation or depletion. Anatomical contacts are defined by the spatial graph.

### Jetwork ranks transitions between annotated cell types

Boundary J also supports a downstream analysis. From training specimens we built a gene network, Jetwork, that links genes changing in opposite directions across tissue edges (positive boundary J) and extends each link to genes co-expressed with its endpoints. In a held-out specimen, Jetwork scores each tissue edge by how strongly the expression change across it follows these learned oppositions (Methods). We asked whether this score helps an expression-gradient model find edges that join two differently annotated cell types or layers. In three held-out seqFISH embryos it did: mean average precision rose from 0.446 to 0.704, AUROC from 0.613 to 0.729 and the Jaccard index of the top 10% of edges from 0.122 to 0.274. Networks built the same way from Pearson’s r, Lee’s L or a Hotspot-derived local correlation also helped, but less (average precision 0.643–0.666), and Jetwork exceeded those three network comparators in average precision in every embryo. A network whose opposition layer came from the StarTrail pair score performed similarly (average precision 0.692 with pre-smoothing and 0.707 without it; AUROC 0.726 and 0.733; Jaccard index 0.265 and 0.274), so the gain reflects the two-layer construction more than the choice of opposition score. In DLPFC and MERFISH sections the gain was negligible (average precision 0.089 with and without the network in cortex, 0.101 and 0.102 in MERFISH). Table S18 lists all comparisons, and Fig S6 maps the top-ranked edges in one cortical section and one embryo.

## Discussion

J turns a 2021 observation into a statistic. Where Lee’s L reads the smooth part of two maps, J reads their changes across shared edges, at the same computational cost and with an exact decomposition into edge contributions. Three properties follow from that change of view. First, a test that conditions on spatial autocorrelation: the default tests called 45–88% of rotated cross-donor pairs significant, whereas the spectral test of J stayed near 5% on the rotated control and in five of six smooth simulated settings, but reached 7.8% on the smoothest fields and 10.6% on the aligned control; with Monte Carlo p-values under the same null, Pearson’s r and Lee’s L rejected 5.9% of rotated and 10.4–10.7% of aligned control pairs. The spectral null therefore corrects any of these statistics, but statistics that weight low frequencies need Monte Carlo p-values, whereas J did not in these data. Second, a different ranking: even ranked in the same direction, the top pairs of J overlapped those of co-localization statistics only weakly (Jaccard 0.09–0.18, against 0.62–0.95 among them), its edge maps located simulated interfaces better than the local scores of LIANA+ and SpatialDM, and adding J to a quadratic co-localization model improved held-out ranking of touching-but-distinct layers in every cortical section. Third, a closed-form test that needs no randomization: for J the normal approximation and Monte Carlo sign flips gave the same decision for 99.8% of colorectal pairs and 99.7% of control pairs; with Monte Carlo sign flips under the same spectral null J called 86.8% of colorectal pairs and Lee’s L 64.2%. The normal approximation reproduced J but reduced Lee’s L to 0.4%, consistent with the 51 effective spectral modes behind the null of J, against about 2 for Pearson’s r and Lee-type smoothing. Because the true associations in that section are unknown, this difference is descriptive and does not measure power. On the smoothest simulated fields, where a median of two to four spectral modes carried the null of J, its Monte Carlo p-values rejected 9.8–13.1%, so the agreement depends on the number of modes, which the Python package reports for every pair.

The biological question determines which score to use. For measured markers of adjacent layers, the interface typically carried under 2% of their gradient energy. Broad overlap favored regional J, which matched the best established statistics. For touching versus same-domain markers, boundary J came within 0.01 of the best reversed co-localization scores while retaining its natural sign.

In the colorectal section, MGP and EPCAM had a strongly negative Lee’s L (−0.877) yet a positive boundary J (+0.539). Requiring L to be near zero would have excluded this pair. The edge map traced a candidate epithelial–stromal interface (Fig 3). Histology or independent labels can test that interpretation. The score alone cannot establish direct cell contact, gene regulation or signaling.

Boundary J also lends itself to downstream use. A network of gene pairs that oppose each other across tissue edges, learned on training specimens, ranked the edges of new embryos by whether they crossed an annotated cell-type transition far better than expression gradients alone, and better than networks built from co-localization statistics. A network whose opposition layer came from StarTrail gradients was similarly accurate, so the gain reflects the network construction more than the opposition score that feeds it. In cortex and in the MERFISH brain sections it added little. Jetwork is therefore best used to prioritize candidate interfaces for inspection, not to segment tissue. A domain-structure term can also be added to the pair score itself (Jκ, Supplementary Results). It helped only when many genes in the panel lacked spatial structure, and it did not improve rankings within panels of known markers.

### Limitations of the study

The spectral null assumes that each gene’s graph-Fourier coefficients are exchangeable in sign. It therefore does not model spatially heteroscedastic noise or separate biological from technical association. Spectral p-values use a normal approximation, which is unreliable when few spectral modes carry the null variance, as for Pearson’s r and Lee’s L in the colorectal section. Rejection by J rose with field smoothness in simulation. For the smoothest fields only a few spectral modes carried its null, the signs of their graph-Fourier coefficients were not independent, and Monte Carlo p-values rejected up to 13.1%. Genes of one section that share library size are associated through it: in simulation J rejected 8.2–8.8% of such pairs unless each gene’s library-size component was removed first (5.5–5.9%). The modified t-test was compared on simulated nulls only, and spatial permutation methods were not compared [9–12]. One-step boundary J is a sign-reversed codispersion with an arithmetic-mean denominator and shares its test; the two differed by less than 0.001 AUROC in measured tissue. The power of the spectral test was not evaluated on data with known true associations. The aligned-array control exceeded the protocol’s calibration limit for J, and shared library-size structure at matching array positions accompanied that excess. Computing the full spectral variance requires a dense eigendecomposition, which is practical up to about 20,000 spots; larger sections need binning or polynomial approximations. Because J reads sharp transitions, its top pairs were less reproducible across serial sections than those of co-localization statistics. The comparator statistics and tests were re-implemented from their published definitions and documented defaults. The local benchmark used the official packages, and a runner that repeats the calibration with the official packages is provided. The observed cortical and embryo benchmarks each included only three independent biological units. Cortex and embryo reference labels measure anatomical relations among marker assignments. Their recovery does not establish molecular binding, regulation or signaling. The additional MERFISH transfer tested two mice, with substantial variation in region coverage. The array-position signal was observed in slides from a single study. Expert labels in both atlases were informed by expression. Interface statistics describe association and do not establish cell–cell communication. Post hoc extensions, including the combination with regional J, seed-weighted variants and scores from optimal transport, quantum fidelity, polymer contact energy and information theory, are reported in Supplementary Results; none was part of the benchmark protocol. The StarTrail comparison was also added after the protocol was fixed; Table S19 lists the remaining StarTrail results and the analyses that were not run.

The Jetwork analysis was exploratory and used three cortical donors, three embryos and two MERFISH mice. The seqFISH cell types were assigned from expression and refined with anatomical information and clustering [20], so the embryo result measures recovery of the published annotations, which themselves depend partly on expression. Independent anatomical validation and broader replication are needed. The spectral test applies to individual gene pairs and gives no p-values for Jetwork edge scores or Jκ rankings.

## Supporting information

Supplementary Data S1: StarTrail and Jetwork code, settings and summary tables

## Resource availability

### Lead contact

Requests for further information and resources should be directed to and will be fulfilled by the lead contact.

### Materials availability

This study did not generate new unique materials. Data and code availability

- DLPFC: https://github.com/LieberInstitute/HumanPilot. Colorectal cancer: GEO GSM8594561. seqFISH mouse embryo: https://marionilab.cruk.cam.ac.uk/SpatialMouseAtlas/. MERFISH coordinates: Allen Brain Cell Atlas [22]. All result tables are archived with the code.
- The Python (`juxtaposed` 0.5.0) and R (juxtaposed 0.4.0) packages implement both scores. The Python package also returns Monte Carlo spectral p-values and the effective number of spectral modes behind each test. The analysis deposit contains the per-pair results, tissue-map contributions and benchmark scripts, including the Monte Carlo, resampling, quadratic-baseline and additional calibration analyses. Code, benchmark scripts and result tables: https://github.com/son9john/Spatial_singlecell_DL (branch juxtaposition-index); interactive apps and vignettes: https://son9john.github.io/Spatial_singlecell_DL/. Jetwork and StarTrail comparison scripts, fitted gene networks and specimen-level results, and the Jκ comparison scripts and tables, are available from the lead contact.

## Supplementary information

Supplementary Tables S1–S19, Figures S1–S6 and Supplementary Results are provided at the end of this document.

## Methods

### Key resources table

| **REAGENT or RESOURCE** | **SOURCE** | **IDENTIFIER** |
|---|---|---|
| **Deposited data** |  |  |
| Human DLPFC Visium, 12 HumanPilot sections | Maynard et al. [2] | https://github.com/LieberInstitute/HumanPilot |
| Colorectal cancer Visium CytAssist section | Oliveira et al. [21] | GEO: GSM8594561 |
| seqFISH mouse embryo | Lohoff et al. [20] | https://marionilab.cruk.cam.ac.uk/SpatialMouseAtlas/ |
| MERFISH coordinates (Zhuang-ABCA-3.012, Zhuang-ABCA-4.002) | Allen Brain Cell Atlas [22] | https://portal.brain-map.org/atlases-and-data/bkp/abc-atlas |
| Per-pair results, tissue-map contributions and benchmark scripts | This paper | https://github.com/son9john/Spatial_singlecell_DL (branch juxtaposition-index) |
| **Software and algorithms** |  |  |
| juxtaposed (Python) 0.5.0 | This paper | https://github.com/son9john/Spatial_singlecell_DL |
| juxtaposed (R) 0.4.0 | This paper | https://github.com/son9john/Spatial_singlecell_DL |
| Python 3.13 and 3.12 | Python Software Foundation | https://www.python.org |
| SpatialDM 0.3.1 | Li et al. [7] | https://github.com/StatBiomed/SpatialDM |
| LIANA+ 2.1.1 | Dimitrov et al. [8] | https://github.com/saezlab/liana-py |
| MERINGUE 1.0 | Miller et al. [6] | https://github.com/JEFworks-Lab/MERINGUE |
| Hotspot (statistic re-implemented; official runner uses hotspotsc) | DeTomaso and Yosef [26] | https://github.com/YosefLab/Hotspot |
| Giotto (statistic re-implemented from the published definition) | Dries et al. [27] | https://github.com/drieslab/Giotto |
| CrossExpression 1.0.0 | Sarwar et al. [16] | https://cran.r-project.org/package=CrossExpression |
| StarTrail 1.0.0 (R) | Chen et al. [34] | https://jiawenchenn.github.io/StarTrail/ |
| spdep (lee.mc, official runner) | CRAN | https://cran.r-project.org/package=spdep |
| Scanpy / Squidpy / Seurat (Scanpy 1.12.6; Squidpy and Seurat cited and used in the vignettes) | [23–25] | https://scanpy.readthedocs.io; https://squidpy.readthedocs.io; https://satijalab.org/seurat |

Experimental model and study participant details

This study analyzed only publicly available datasets and used no new experimental models or study participants.

Method details

### Data

DLPFC: raw filtered Visium count matrices, spot positions and manual layer labels for the 12 HumanPilot sections of three donors [2]. Spots in tissue with a layer label (L1–L6, WM) and a positive library size were retained. Colorectal cancer: Visium CytAssist section GSM8594561, all in-tissue barcodes [21]. seqFISH: the 28,980 cells of z-slice 2 in three embryos with normalized expression of 351 genes and refined cell-type labels [20]. MERFISH geometries: 5,000 cells nearest the coordinate median of one section from each of two animals (Zhuang-ABCA-3.012 and Zhuang-ABCA-4.002) [22]; only coordinates were used. Download URLs and checksums are recorded in the repository.

### Preprocessing and graphs

Counts were transformed as log(1 + 10^4^ × count / library size) and each gene was standardized within a section to mean 0 and population SD 1. Visium graphs connect first-ring hexagonal neighbors (binary weights). seqFISH graphs are the symmetric union of six nearest neighbors per cell. MERFISH graphs are the symmetric union of up to 12 nearest neighbors within 60 µm. Heat smoothing uses *S* = *I* − ℒ/ (2*d*_*max*_), which is symmetric, doubly stochastic, positive semidefinite and a polynomial in ℒ. Local maps can instead use the lazy random walk (*I* + *D*^−1^ *A*)/2.

### Statistics

For standardized *x, y* after *s* smoothing steps, with 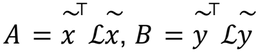 and 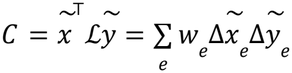, the power-mean family is *J*_*s,p*_ =− *C*/*M*_*p*_ (*A, B*). Here *M*_1_ = (*A* + *B*)/2 gives 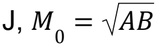 gives negative codispersion, and |*J*_*s,p*_| ≤ 1 for *p* ≥ 0 by Cauchy–Schwarz and the power-mean inequality. Because 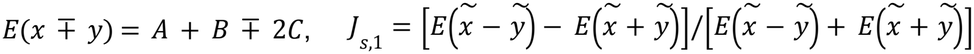 On a *d*-regular graph *x* ^*⊤*^ℒ*y* = *dn*(*r*_*xy*_ − *I*_*xy*_) and *x*^*⊤*^*ℒx* = *dn* (1 − *I*_*x*_), which gives the identity in Results. For the normalized Laplacian 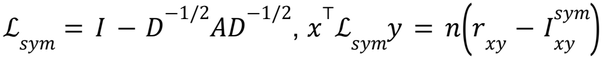 on any graph, with 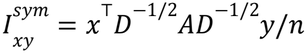 Lee’s L uses row-standardized weights 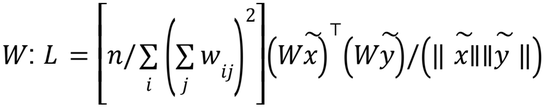 Bivariate Moran’s I is (*x*^*⊤*^*Wy* + *y*^*⊤*^*Wx*)/(2*S*_0_) [4]. Q, the signed cross-gradient energy, is the numerator − 2*C* divided by the edge weight in the window.

Local J for edge *e* pools the edges incident to either endpoint, so the focal edge counts twice. It is *J*_*e*_ =− *C*_*e*_ / (*M*_*p*_(*A*_*e*_, *B*_*e*_) + λ*w*_*e*_ *m*/2), where *w*_*e*_ is the pooled edge weight, *m* the section-wide mean joint gradient energy and λ the ridge. Unless stated otherwise, local J used four lazy-walk steps and λ = 1.

### Regional concordance, interface attribution and external transfer

Let *A* be the symmetric weighted adjacency matrix and *D* its degree matrix. The signless Laplacian *H* = *D* + *A* [32] gives an edge-sum inner product. For centered, unit-variance signals *x, y* and the same heat operator *S* used for boundary J, write *u*_*t*_ = *S* ^*t*^ *x* and *v* _*t*_ = *S*^*t*^ *y*. The regional score is

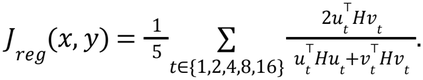

For an undirected edge (*i, j*), the cross term is *a*_*ij*_ ( *u*_*ti*_ + *u*_*tj*_) (*v*_*ti*_ + *v*_*tj*_). Each scale is normalized by its own pair of self energies before averaging. Cauchy–Schwarz bounds the result between −1 and 1. Constant features and zero pair denominators yield an undefined score. Edge contributions use the global denominator for that pair and scale, so they sum to the reported whole-tissue score. The interface-restricted boundary score instead recomputes both numerator and denominator on annotation-crossing edges. The spectral p-values in this manuscript apply to the original boundary score. No calibration experiment was performed for regional J. Signless graph energy and multiscale spatial co-occurrence both have established precedents [32,33].

The DLPFC and seqFISH marker lists, positive labels, negative labels and score orientations were inherited from the original observational analyses. The contact-rate extension used its original eight-neighbor weighted graph for regional J. Comparator-specific graphs are documented above. Scale-matched Pearson is the arithmetic mean of within-specimen correlations of *u*_*t*_, *v*_*t*_ on the same graph and at the same five steps. A site-only control replaced *H* by *D*. Single-scale results are available for all five steps. These analyses were designed after examining the original results, although the new scores use no labels to fit weights. The reported unit is a section or embryo and the four sections per cortical donor are repeated measurements. We give observed differences at that level. The pair counts do not imply independent biological replicates.

For the Allen transfer, we selected the first two entries for each mouse among previously unselected sections of the archived inventory, which orders sections by anatomical edge count. The rule, eligibility thresholds, score family and evaluation criteria were written before scoring the transfer task. Gene counts were normalized per 1,000 counts and log-transformed with an offset of one. Using two sections of the other mouse, we assigned each gene to its highest-mean CCF structure and selected up to three markers per structure by the excess of that mean above the runner-up. We required a positive excess, mean expression of at least 0.1 and at least 100 cells per eligible structure in training and test. Test truth counted undirected edges in the union of six-nearest-neighbor graphs within each section. Structure pairs with 1–9 connecting edges were omitted. We evaluated different-structure pairs only. For all four tasks, retrieved gene pairs were the top 20% rounded up. Jaccard was the intersection divided by the union of retrieved and positive pairs.

For the illustrated DLPFC section we ranked 600 eligible adjacent-layer pairs in eight training sections, aggregating within each donor and then equally across donors. We display the highest training pair under each score in the first held-out accession. A separate anatomy-only illustration in each dataset took the highest cross-label edge count among eligible positive classes, followed by the highest-ranked external marker per class. The field of view maximized the number of target crossing-edge midpoints in a square spanning one quarter of the shorter tissue axis. Measured expression was displayed with a gene-specific cap at the 95th percentile of positive values. Edge colors were capped at each panel’s 98th percentile of absolute contributions. All computations used uncapped values.

Native CrossExpression 1.0.0 [16] used its first-nearest-neighbor graph on measured seqFISH cell coordinates. We evaluated its signed correlation, unadjusted cross-expression p-value and adjusted p-value on the frozen gene pairs. Smaller p-values ranked first. Rankings by p-value and by effect size are listed separately in the source tables.

### Interpreting a score, a test and an anatomical label

For a specified pair, the sign of boundary J describes the predominant direction of change across graph edges and its magnitude describes the normalized cross-gradient. To test the pair, we ask how often the conditional null would produce a statistic at least as extreme as the observed one in the specified tail. For boundary J we use two tails and unadjusted p < 0.05 for the calibration experiment. Values above the threshold give insufficient evidence to reject that null. For the colorectal screen, we apply Benjamini–Hochberg across the 44,850 tested pairs and call discoveries at adjusted p (q) < 0.05. Without known biological labels, the fraction called in that screen estimates neither the false-positive rate nor the power of the test. Regional J is reported as an effect score.

The anatomical benchmark assigns positives before ranking pairs in each test specimen. The cortical labels come from histology and expression-informed layer annotation [2]. The embryo atlas provides annotated single-cell positions [20]. Permuting type labels across the fixed cell graph supplies the expected number and variability of contacts for each type pair. A contact z-score of at least 3 defines enriched contact and a z-score of at most −3 defines depleted contact. These z-scores label the types. They are distinct from the spectral z-score for the two expression maps. AUROC compares the ranks of the reference classes without a significance cutoff. Edge Jaccard compares predicted and reference edge sets as the number in both divided by the number in either, at the specified prediction budget.

### Historical lag components and the graph-diffusion interpretation

For the archived all-pairs implementation [5], let *P* remove the column mean and let *W* be the row-standardized neighbor matrix. For each nonconstant expression map *x* define *a*_*x*_ = *PWx*/*∥Px* ‖. Then 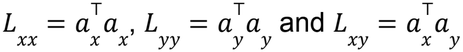. The factorization in Results follows from the cosine of these two centered lag vectors. Centering the lag around its own mean reproduces the 25 October 2021 vectorized function and the later archived notebook. The dated code establishes computation of all three quantities in this project.

For the heat interpretation, take *u* = *S*^*s*^*x* and *v* = *S*^*s*^*y* on the symmetric graph with Laplacian *ℒ*. Add continuous diffusion of duration *h*, so *u*_*h*_ = *exp*(− *h ℒ*)*u* and likewise for *v*_*h*_. Write 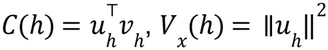, and *V*_*y*_ (*h*) = *∥v*_*h*_ ‖^2^. Differentiating at zero gives *C*′(0) =− 2*u* ^*⊤*^ℒ*v* and *V*′_*x*_ (0) =− 2*u*^*⊤*^ *ℒu*. For nonzero total gradient energy,

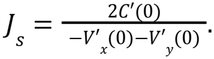

Thus, positive J means that an additional infinitesimal smoothing step increases the pair’s cross-product. Normalization expresses that increase relative to the variation lost from the two maps. The variable *h* indexes spatial smoothing on the tissue graph. A centered finite-difference check using matrix exponentials agreed with the implemented J within 2. 7 × 10^−10^ for 66 marker pairs at scales 1 and 4 in each of one cortical section and one embryo. The relationship to codispersion, Moran’s I and the graph-frequency response is developed in Supplementary Results and Fig 1D.

### Spectral sign-flip null for boundary J

Let *ℒ* = *U diag*(µ) *U*^*⊤*^ and 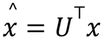. The null replaces 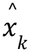 by 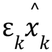 and 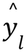 by 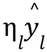 with independent random signs. This preserves 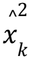 and any quadratic form *x*^*⊤*^*h*(*ℒ*)*x*, including the Dirichlet energy of the fixed graph. It removes alignment between the signs of the two maps [13]. The randomization test is exact under the null hypothesis that the two maps are independent and that, for at least one of them, the signs of the graph-Fourier coefficients are independent and symmetric given their magnitudes. A Gaussian field whose covariance is a function of the graph Laplacian satisfies this. A field whose covariance does not commute with the Laplacian, such as a Matérn field on an irregular tissue outline, satisfies it only approximately. For any statistic *x*^*⊤*^*My* the null mean is zero and the variance is 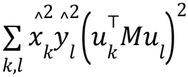. For J, *M* = *h*(*ℒ*) is diagonal and 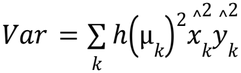. The energies *A* and *B* are invariant under the randomization, so every member of the power-mean family and Q share one z-score, 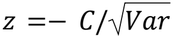. Repeated eigenvalues make the eigenbasis arbitrary. Within each repeated eigenspace the null therefore randomizes by a uniform rotation, which replaces 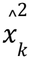 by its eigenspace average and makes the variance basis-invariant. Two-sided normal tail areas approximate p-values. For the colorectal section and the cross-donor controls we also computed Monte Carlo p-values, (1 + b)/(B + 1), where b counts randomizations with an absolute statistic at least as large as observed; B = 4,000 for J and Pearson’s r and 1,000 for Lee’s L, whose null flips both genes independently. For the Monte Carlo checks, signs were sampled in the computed eigenbasis without rotating repeated eigenspaces. The package’s analytical calculation averages within repeated eigenspaces. The cross-donor graphs had zero to five repeated eigenvalues. Package tests separately checked the analytical variance by simulation.

### Ecosystem comparators

Each comparator follows the package’s documented definition and the default or tutorial setting of its test (Table 3). Distances were converted to the units of the tutorials. For Visium, SpatialDM’s RBF length scale was 1.2 spot spacings, with weights below 0.2 set to zero, self-weight 1 and weights rescaled to sum N. LIANA+ used a Gaussian kernel with bandwidth 200 px at the DLPFC median spacing of 137 px (1.46 spacings), cutoff 0.1, at most 100 neighbors and self-weight 1. For seqFISH the same multiples of the median nearest-neighbor distance were used, without self-weights. Hotspot used a binary 30-nearest-neighbor graph on z-scored values (model ‘none’) and the conditional symmetric Z (the smaller |Z| of the two conditionings). Giotto’s spatial correlation is the Pearson correlation of neighbor-averaged expression. LIANA+ cosine is the spot-wise weighted cosine averaged over spots. The MERINGUE statistic matched MERINGUE 1.0 `spatialCrossCor` to 6.4 × 10^−14^ on 45 DLPFC pairs. Local comparisons on the MERFISH geometries and the five seqFISH interfaces used the official LIANA+ 2.1.1 and SpatialDM 0.3.1 packages on a common row-standardized graph. Signed outputs were evaluated both negated and as reported, and the better orientation is shown.

**Table 3.** Comparators and their default tests.

| Package | Statistic | Default test |
|---|---|---|
| Scanpy / Seurat workflows | Pearson r; Spearman ρ | t test, two-sided |
| SpatialDM 0.3 | global Moran’s R (RBF weights) | analytical z, one-sided; 1,000 permutations, one-sided |
| LIANA+ 2.x | global Moran’s R (Gaussian weights) | 100 permutations, two-sided |
| Hotspot | H = x<sup>T</sup>(A + A<sup>T</sup>)y on a 30-NN graph | conditional Z, one-sided |
| MERINGUE 1.0 | spatial cross-correlation | 1,000 permutations, two-sided |
| spdep | Lee’s L | lee.mc, 999 permutations, ‘greater’ |
| Giotto | correlation of neighbor-averaged expression | none (score only) |
| This work | J (scale 1) | spectral sign-flip null, two-sided |

We added a gradient comparison using StarTrail [34] after the original benchmark protocol had been fixed. The pre-smoothed version follows the package tutorial. We analyzed each gene with and without radius pre-smoothing (500 pixels on Visium or 3.65 times the median nearest-neighbor distance for cell-level data). Measured expression was normalized with SCTransform. For the simulations in Figs 4 and 5A,B, StarTrail and J started from the same log-normalized expression, log(1 + 10^4^ × count / observed spot library size) in DLPFC and log(1 + count / exposure) in MERFISH. We fitted a 10-neighbor Gaussian process per gene on min–max scaled coordinates and estimated gradients by finite differences. The default step was 0.8 times the minimum spacing. In seqFISH, we also used 0.8 times the median nearest-neighbor distance for the smoothed sensitivity analysis and for the run without pre-smoothing; the measured MERFISH sections used this step for both versions. We divided each gene’s gradient by the standard deviation of its Gaussian process input. For gradient vectors g and h, the pair score was −2Σ(g·h) / Σ(∥g∥^2^ + ∥h∥^2^), summed over positions and ranked in its natural direction. For each edge, we averaged −g·h over its endpoints for the signed score and (∥g∥ + ∥h∥)/2 for magnitude. These comparisons cover simulated pair ranking, local interface recovery, computation, measured anatomical proximity, touching versus same-domain markers, the network analysis, reproducibility between serial sections and the measured MERFISH pilot (Figs 4, 5A–C, 7A and 8; Tables S18 and S19).

### Benchmark protocol

Exploratory work on MERFISH boundary localization and a seven-gene cortical interface preceded the pair-level benchmark. The embryo analysis was exploratory. We added package comparators after reviewing the initial J results. Jaccard overlap, combined-score models and additional timing comparisons were later exploratory analyses. Calibration (axis A) used one known-null simulation and one empirical control. Calibration checks added after review (longer-range fields, random domain maps, a within-section library-size null and the modified t-test) are reported in Supplementary Results.

- A1, independent Gaussian random fields (Matérn ν = ½ and 5/2; ranges 1, 3 and 10 spot spacings; white noise) on sections 151507, 151669 and 151673, with 1,000 pairs per setting and section;
- A2, cross-donor real genes on six section pairs (151507×151673, 151508×151674, 151509×151669, 151510×151670, 151671×151675, 151672×151676), using the 50 highest-Moran’s-I genes per section and all 2,500 cross pairs, aligned or rotated (row r → 77 − r, column c → 127 − c).

We compared the rejection rate at α = 0.05 with Bradley’s tolerance interval [0.025, 0.075] [18]. Rejection-rate intervals resampled section pairs and then x and y genes within each pair (4,000 replicates), because pairs that share a gene are not independent. For differences in AUROC we report donor-level or embryo-level means, because with three independent units a bootstrap interval would only restate their range. The rejection-rate intervals are approximate, because the six section pairs come from three donors. Only A1 specifies independence by construction. Axis B (DLPFC) used leave-one-donor-out markers. A gene’s specificity margin is its mean log-expression in a layer minus its highest mean in any other layer, averaged over training sections. Genes with a positive margin and mean ≥ 0.1 were assigned to their best layer, and the top K = 10 per layer were kept (sensitivity analyses used K = 5 and 20). Pairs were classed by layer-index difference as same (0), adjacent (1) or distant (≥ 2). Each statistic is used with its natural sign. The results of the original benchmark are listed in Table S16. One-step boundary J ranked adjacent below distant layers (mean AUROC 0.451). Because anatomical proximity of measured markers is a co-localization question, we report regional J, which was developed after this result, for this task. B2 simulated ten genes per present layer with log-mean β·(S·layer indicator) + 0.3 × Matérn(ν = 3/2, range 3), scaled to two counts per spot with the real library sizes, with Poisson counts, β = 0.5, 1 or 2 and five replicates. Axis C (seqFISH) used contact z-scores from 1,000 label permutations and leave-one-embryo-out markers (K = 3; types with ≥ 50 cells). The contact-rate design followed the parallel analysis: a Gaussian-weighted 8-NN graph, contact rate = contacts/√(n_a n_b), touching ≥ 0.15, separated ≤ 0.01, and top-3 within-embryo markers with mean z difference > 1.

### Jaccard analyses

Interface localization was scored with three measures:

- IoU at the true interface size: the Jaccard index between the top-|T| edges of a local map and the set T of annotated interface edges, where |T| is the number of interface edges;
- the threshold-swept Jaccard AUC of the lab’s earlier evaluation: scores min–max rescaled, binarized at 19 thresholds from 0.05 to 0.95, and Jaccard averaged;
- average precision.

Interfaces were the Visium edges joining adjacent annotated layers (DLPFC) and the 6-NN edges joining two cell types with contact z ≥ 3 (seqFISH), scored for all marker pairs of the two domains. The semi-synthetic version simulated three exclusive markers per layer (β = 1, 2 or 3, two replicates, no background) on the real maps. Reproducibility was the Jaccard index of the top 1% of the 44,850 pairs of a donor’s panel between serial sections. The panel was the 300 genes with the highest mean Moran’s I among genes detected in ≥ 10% of spots in all four of the donor’s sections. Redundancy was the Jaccard index between methods’ top-1% sets within a section. The lab’s Jaccard similarity of two expression maps (threshold-swept, as above) was included as a co-localization comparator.

### Controlled contrasts and measured MERFISH pilot

The controlled contrast experiment used 42 × 46 grids, six expression scenarios and 40 matched draws per scenario at Gaussian noise SDs of 0.15, 0.35 and 0.60. Pair AUROC pooled the 40 draws at each noise level. Interface scores used the supplied reference edges. Whole-graph scores used all edges. In the amplitude analysis the second contrast was 1, 0.5, 0.25 or 0.1 times the first. Let *A* and *B* be the energies of the two edge-increment maps and *C* their cross-product sum. We used *J*_*p*_ =− *C*/*M*_*p*_ (*A, B*) with *M*_*p*_ (*A, B*) = [(*A*^*p*^ + *B*^*p*^) /2]^1/*p*^ and the limit 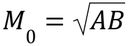. Pair AUROC was averaged over matched draws. Local AP ranked the true focal transitions against nearby within-domain edges.

For the measured MERFISH pilot we used the symmetric union of 12-nearest-neighbor edges within 60 µm. Reference edges crossed the cortical layer 6a/b–corpus callosum annotation. Controls were within-compartment edges within 75 µm of a reference-edge midpoint. The two assayed cross-compartment marker contrasts were Slc17a7–Mog and Syt6–Mog. Scores used four graph-diffusion steps and a ridge of 1 for regularized J. We report animal-level medians across three sections and two contrasts per animal. The anatomical annotations define the benchmark labels.

### Matched-input package comparisons

The local comparison uses 64 matched simulations on two Allen MERFISH sections (Zhuang-ABCA-3.012 and Zhuang-ABCA-4.002, 5,000 positions per section) and a separate real-expression test on five organ interfaces per seqFISH embryo. At each coordinate graph, all local methods receive the same standardized expression after four diffusion steps. The simulation uses the archived lazy random walk and a radius-limited 12-neighbor graph. The embryo data use the uniform heat smoother defined above and a binary six-neighbor union. Local J sums the incident-edge moments at both endpoints, so the candidate edge enters both sums. A ridge of one adds half the pooled edge-weight sum times the section-wide mean joint gradient energy for that pair to the denominator. Raw J uses a ridge of zero. The two gradient baselines average the signed cross-increment and the absolute difference of increments over the same edges.

LIANA+ 2.1.1 scores were obtained with its native weighted Pearson, Spearman, masked Spearman, cosine and local Moran functions. SpatialDM 0.3.1 supplied both directional local Moran terms, which were summed. The packages received the shared row-standardized graph and supplied pairs. Signed cell scores were negated and averaged at the two edge endpoints for opposition ranking. Both unnegated local Moran outputs were also evaluated because cross-neighbor co-expression can increase at interfaces. Average precision evaluated the descending scores across all six pair scenarios on simulated counts and across all graph edges for each supplied seqFISH interface. Expression selected markers in training embryos only. Test labels and positions determined edge targets. The comparison concerns ranking under common preprocessing, with no significance threshold.

We verified that the full DLPFC baseline formula matches MERINGUE 1.0 spatial cross-correlation on 45 pairs from three DLPFC sections (one per donor), using the same expression and weights. The maximum absolute difference was 6.4 × 10^−14^.

### Evaluation by intersection over union

The laboratory’s spatial-pattern studies proposed applying image-segmentation Jaccard to expression maps [29,30]. We used fixed reference sets and selected the top 0.10%, 0.25%, 0.50% or 1.00% of candidate edge scores, with 0.50% as the main descriptive operating point (Table S6 and Fig S2). Both directions of all native package scores were evaluated in this extension. A common label-blind permutation broke score ties. Exact IoU is the intersection size divided by the union size of the predicted and reference edge sets. In simulations each candidate is an edge–pair combination, and annotated seqFISH is evaluated within each supplied pair.

Inspired by boundary-sensitive segmentation evaluation [31], the one-hop extension allows predicted and reference edges from the same pair to match if they share an endpoint. A maximum bipartite matching assigns each edge at most once. One-hop IoU is the number of matches divided by the sum of both set sizes minus that number. The graph determines the physical tolerance. The native LIANA+ weighted Jaccard score uses positive expression supports. A complementary scoring baseline uses weighted Jaccard of the two opposing-gradient channels, pairing positive increments in one gene with negative increments in the other and summing minima and maxima over the two endpoint neighborhoods. The seqFISH comparison repeats the signed gradient at two diffusion steps as a sensitivity check. For global rankings, we computed exact IoU at top 10% and 20% of eligible marker pairs and retained both directions of each co-occupancy statistic (Table S7). The 2021 BSC was computed as a Gram matrix of column-centered spatial lags divided by the original expression norms, using the same input and graph as the other global scores. All overlap analyses are post hoc.

### Colorectal analysis, effective modes and speed

Genes detected in ≥ 10% of spots (excluding MT- genes) were ranked by Moran’s I and the top 300 were kept. The effective number of modes behind a null variance 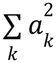 is the participation ratio 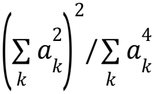 with 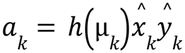, computed over 5,000 random pairs. Timings used section 151673, the 4,000 most highly expressed genes, one BLAS thread and the median of three warm runs. The cost of a permutation test is the cost of one all-pairs evaluation times the number of permutations.

### Apple silicon scoring benchmark

Dense all-pairs scoring was benchmarked with 64–4,000 genes from DLPFC Visium section 151673 and seqFISH embryo 1, using seven warm repeats per workload. Input expression and the graph were in memory. Timing includes expression standardization and dense score output. The MLX call synchronizes device work before returning. Graph construction, file I/O and inferential tests are outside the scoring interval. The historical comparator is our lab’s all-pairs `calculate_bsc_all` function from the October 2021 repository [5]. It runs on the CPU with a dense row-standardized weight matrix and computes its original auxiliary Pearson matrices. We verified its BSC matrix against the corresponding normalized Gram of centered lagged expression. The same benchmark includes optimized lag/Gram Lee scoring on both CPU and MLX.

The Apple benchmark used tiled float64 CPU J alongside the Metal path. The MLX path performs float32 standardization, sparse graph propagation and multiplication on the GPU, then normalizes symmetric blocks with a Metal kernel. Across the complete output matrices, the largest absolute MLX-versus-float64 J difference was 1.25 × 10^−6^. The float64 tiled J matched the untiled reference. Spectral inference uses the float64 CPU implementation.

### Jetwork: a gene network from boundary J

We used 12 DLPFC sections from three donors [2], one slice from each of three seqFISH embryos [20] and four registered MERFISH sections from two mice [22]. Each biological unit (donor, embryo or mouse) was held out in turn, and everything below was estimated on the remaining units. We kept up to 512 genes ranked by variance in the training specimens (all 351 measured genes in seqFISH). Within each section we standardized each gene and applied one heat-diffusion step on the Visium hexagonal graph or the symmetric 6-nearest-neighbor cell graph. Gene-pair scores were averaged over the training sections of each unit and then equally over units, and each score matrix was scaled to unit Frobenius norm with its diagonal set to zero. In each network layer every gene kept its 12 strongest positive links; we took the undirected union of these links and normalized each row to sum to one.

Jetwork has two layers. The opposition layer P_−_ links genes with positive one-step boundary J, that is, genes that change in opposite directions across tissue edges. The co-expression layer P_+_ links genes with positive Pearson correlation after diffusion. Co-expression spreads each opposition link to genes that behave like its endpoints: Q = TP_−_T with T = 0.75I + 0.25P_+_, so a gene without co-expression links keeps all of its own weight. For a tissue edge with smoothed expression difference Δx over m genes, the Jetwork score is −Δx^⊤^QΔx / m, which is large when genes linked in Q change in opposite directions across that edge. The baseline was the mean squared expression difference over the same genes (the expression gradient). We fitted logistic models with the gradient alone and with the gradient plus one network score. Three comparison networks were built in the same way, with opposition links taken from negative smoothed Pearson correlation, negative Lee’s L [3] or a negative centered local correlation derived from Hotspot [26] on the same graph. Gene selection, network weights and logistic models used training specimens only.

Positive edges were all edges whose two endpoints carried different annotations, which differs from the marker-pair interfaces in Fig 5. We report the specimen means of AUROC, average precision and the Jaccard index for the top 10% of edges. In DLPFC and seqFISH we also tested three further uses: cell-type classification from 24 principal components with and without the network contrast; nomination of marker genes from four training anchor genes per label, scored against the 12 top one-versus-rest genes of the target label in the held-out specimen (anchors excluded), with differential expression as the control; and estimation of the fraction of transition edges per section, with the gradient model and pseudobulk ridge regression as controls. The combined gradient-plus-network models and the MERFISH analysis were added after the first network evaluation.

For Fig 5A,B we fitted the network to the two focal genes on the scored scene. A pair with nonpositive boundary J gives an all-zero map. When J is positive and the pair has no co-expression link, the score simplifies to the negative product of the two edge increments. In the six-marker analysis (Table S3), one map per scene scored all nine cross-layer pairs. The metagene control averaged the three standardized markers of each layer, applied one smoothing step and scored the negative product of the two metagene increments. For Fig 5C we used the training-specimen network on up to 512 genes to make one map per held-out section.

For Figs 8 and 9 we ranked pairs by (Q[x,y] + Q[y,x])/2, larger values first, using network weights learned with the target biological unit held out. The sparse network kept 12 positive links per gene. The dense network retained all positive links in both layers. A sensitivity analysis used a dense opposition layer and sparse co-expression mixing. Only 2,088 of 24,220 cortical benchmark pairs (8.6%) had both genes among the 512 variable genes, so we added the genes in the benchmark pairs to each fold’s panel. Cortical markers were selected using training-donor labels. The 351-gene seqFISH panel covered all pairs. For the StarTrail network in Table S18, the StarTrail pair score replaced boundary J in the opposition layer and every other step was unchanged; this comparison was run in the seqFISH embryos only.

### Reproducibility

Analyses used Python 3.12 and 3.13. Scripts write per-replicate, per-section and per-pair results, and every figure was drawn from the archived result tables in the default R (ggplot2) palette. Recomputed boundary J at scales 1 and 4 matched the stored per-pair results to within 7.1 × 10^−12^, and the spatial-lag cross term matched the public 2021 all-pairs function (commit 9415612) to within 1.3 × 10^−13^. The spatial-lag statistic recomputed from the 2024 analysis notebook reproduced 55 archived values to within 8.9 × 10^−14^. Regional J from the released package reproduced the benchmark to within 2.11 × 10^−15^, and the Python and R packages agreed to within 8.26 × 10^−14^ on a full matrix. The Fig 9 AUROCs and the tissue-map summaries were reproduced from the gene-pair scores to within 9 × 10^−15^, and four-step negative codispersion was checked against four-step boundary J on the same matrices. The subset of the published colorectal counts, the Monte Carlo checks and the cluster-bootstrap summaries are documented in the analysis deposit.

#### Quantification and statistical analysis

Statistical tests, null models and benchmark metrics are described in Method details (Statistics; Spectral sign-flip null for boundary J; Benchmark protocol; Evaluation by intersection over union) and in Supplementary Results.

## Supplementary information

**Supplementary Table S1.** Percent rejected at α = 0.05 for known-null fields and cross-donor controls.

| Setting | Pearson t | Spear. t | Sp. DM z † | Sp. DM perm. † | LIA+ perm. | Hotspot Z † | MER. perm. | Lee perm. † | J spectral |
|---|---|---|---|---|---|---|---|---|---|
| A1 white noise | 5.5 | 5.6 | 4.9 | 4.7 | 5.2 | 4.3 | 4.9 | 5.2 | 5.4 |
| A1 ν=½, range 1 | 18.3 | 17.2 | 34.1 | 21.9 | 38.3 | 24.7 | 31.8 | 21.5 | **5.0** |
| A1 ν=½, range 3 | 62.2 | 61.3 | 47.7 | 39.1 | 71.6 | 39.5 | 68.3 | 39.0 | **5.8** |
| A1 ν=½, range 10 | 85.0 | 84.9 | 48.5 | 44.5 | 86.6 | 45.0 | 86.1 | 44.6 | **5.7** |
| A1 ν=5/2, range 1 | 26.1 | 25.4 | 37.2 | 24.2 | 40.9 | 24.4 | 36.3 | 23.4 | **4.7** |
| A1 ν=5/2, range 3 | 69.0 | 68.4 | 46.1 | 37.2 | 71.2 | 38.1 | 70.4 | 37.1 | **6.3** |
| A1 ν=5/2, range 10 | 90.0 | 88.5 | 47.5 | 44.4 | 89.6 | 44.5 | 89.9 | 44.3 | **7.8** |
| A2 aligned | 73.0 | 71.0 | 42.3 | 39.5 | 85.3 | 39.0 | 82.3 | 39.5 | **10.6** |
| A2 rotated | 76.6 | 75.6 | 47.5 | 45.0 | 87.8 | 44.7 | 85.0 | 44.9 | **5.3** |

† one-sided test. Sp. DM denotes SpatialDM, LIA+ denotes LIANA+, and MER. denotes MERINGUE. Bold marks J when it is closest to the nominal 5% in its row. A1 rows pool three sections (3,000 pairs); A2 rows pool six section pairs (15,000 pairs).

**Supplementary Table S2.** Co-localization statistics on observed anatomical proximity. Bold marks the highest value in each row. Package abbreviations follow Table S1. Rows report mean within-specimen AUROC using the scores as defined, except for the contact-rate correlation (Spearman ρ). Additional gradient methods, scale sensitivities and task-oriented comparisons appear in the source tables and Table S15. Regional J on the same tasks is in Table S14; touching versus same-domain markers are in Table S15 and Fig 9.

| task | Pear. r | Spear. ρ | Sp. DM R | LIA+ R | LIA+ cos. | Hotsp. Z | MER. I | Lee’s L | Giotto |
|---|---|---|---|---|---|---|---|---|---|
| DLPFC adjacent vs distant | 0.761 | 0.779 | 0.785 | 0.788 | 0.454 | **0.799** | 0.782 | 0.785 | 0.791 |
| DLPFC adjacent vs distant or same | 0.653 | 0.666 | 0.678 | 0.681 | 0.448 | **0.684** | 0.676 | 0.677 | 0.676 |
| seqFISH contact z design | 0.763 | 0.749 | 0.767 | 0.766 | 0.591 | 0.772 | 0.776 | 0.774 | **0.779** |
| seqFISH contact-rate design | 0.690 | 0.688 | 0.729 | 0.736 | 0.544 | **0.761** | 0.734 | 0.738 | 0.734 |
| seqFISH contact rate, ρ | 0.443 | 0.451 | 0.518 | 0.532 | 0.207 | **0.581** | 0.529 | 0.536 | 0.529 |

**Supplementary Table S3.**
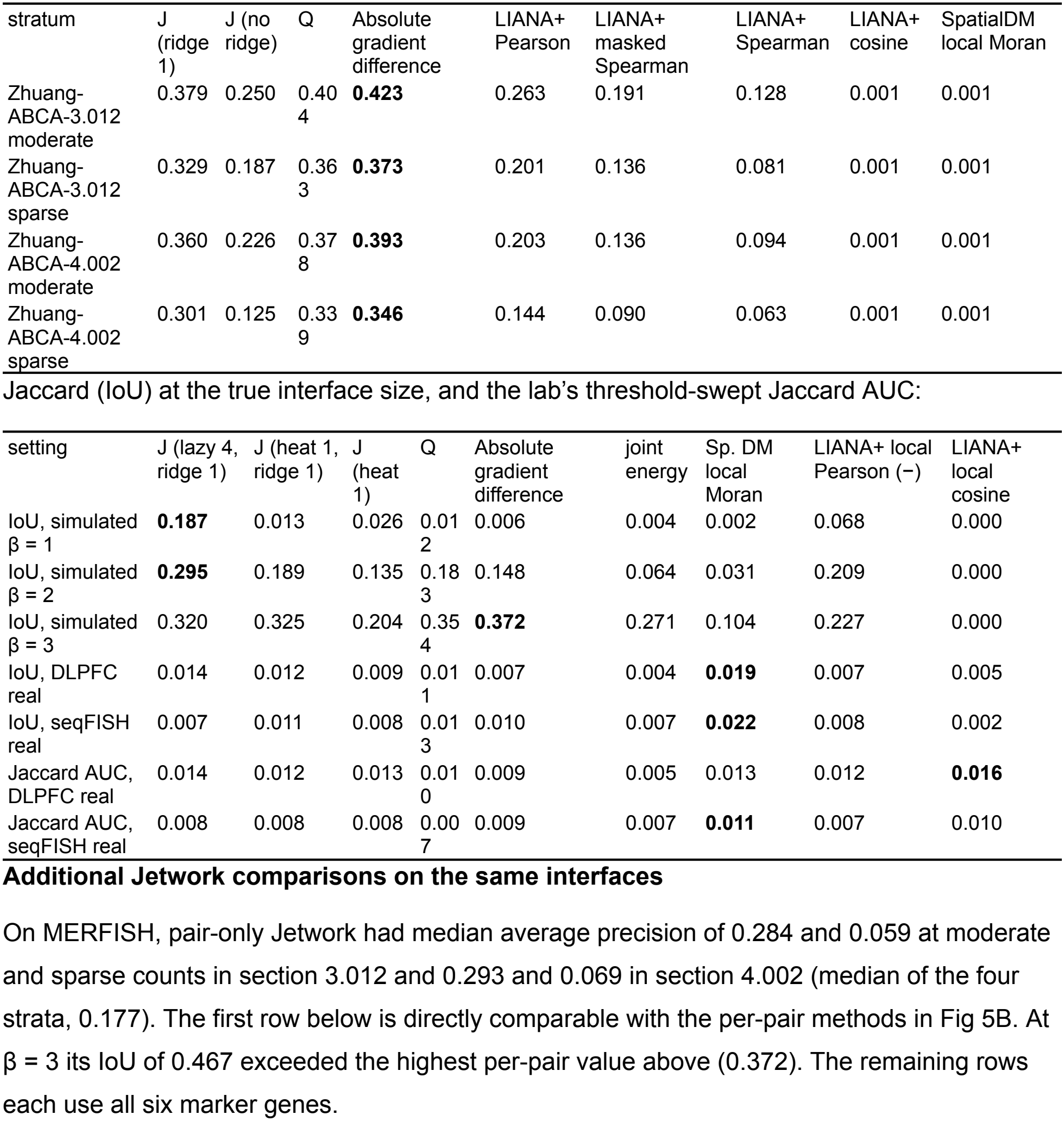
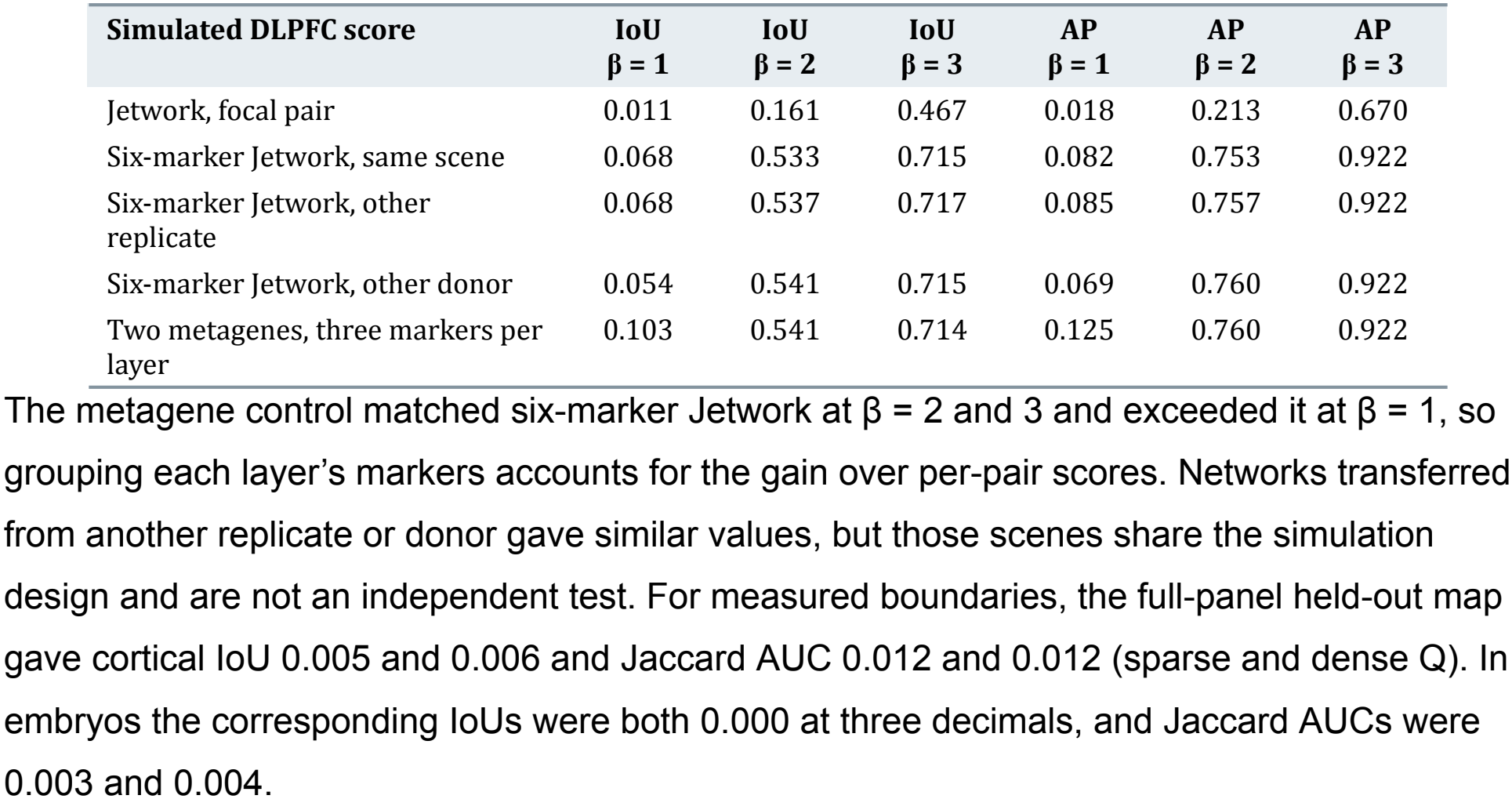
Local maps. Average precision with known truth on the MERFISH geometries (median of 16 replicates per stratum; LIANA+ and SpatialDM from the official packages): Bold marks the highest value in each row among the methods listed. StarTrail values are shown in Fig 5, and Jetwork comparisons follow the tables.

| stratum | J (ridge 1) | J (no ridge) | Q | Absolute gradient difference | LIANA+ Pearson | LIANA+ masked Spearman | LIANA+ Spearman | LIANA+ cosine | SpatialDM local Moran |
|---|---|---|---|---|---|---|---|---|---|
| Zhuang-ABCA-3.012 moderate | 0.379 | 0.250 | 0.404 | **0.423** | 0.263 | 0.191 | 0.128 | 0.001 | 0.001 |
| Zhuang-ABCA-3.012 sparse | 0.329 | 0.187 | 0.363 | **0.373** | 0.201 | 0.136 | 0.081 | 0.001 | 0.001 |
| Zhuang-ABCA-4.002 moderate | 0.360 | 0.226 | 0.378 | **0.393** | 0.203 | 0.136 | 0.094 | 0.001 | 0.001 |
| Zhuang-ABCA-4.002 sparse | 0.301 | 0.125 | 0.339 | **0.346** | 0.144 | 0.090 | 0.063 | 0.001 | 0.001 |
| Jaccard (IoU) at the true interface size, and the lab’s threshold-swept Jaccard AUC: |  |  |  |  |  |  |  |  |  |
| setting | J (lazy 4, ridge 1) | J (heat 1, ridge 1) | J (heat 1) | Q | Absolute gradient difference | joint energy | Sp. DM local Moran | LIANA+ local Pearson (−) | LIANA+ local cosine |
| IoU, simulated β = 1 | **0.187** | 0.013 | 0.026 | 0.012 | 0.006 | 0.004 | 0.002 | 0.068 | 0.000 |
| IoU, simulated β = 2 | **0.295** | 0.189 | 0.135 | 0.183 | 0.148 | 0.064 | 0.031 | 0.209 | 0.000 |
| IoU, simulated β = 3 | 0.320 | 0.325 | 0.204 | 0.354 | **0.372** | 0.271 | 0.104 | 0.227 | 0.000 |
| IoU, DLPFC real | 0.014 | 0.012 | 0.009 | 0.011 | 0.007 | 0.004 | **0.019** | 0.007 | 0.005 |
| IoU, seqFISH real | 0.007 | 0.011 | 0.008 | 0.013 | 0.010 | 0.007 | **0.022** | 0.008 | 0.002 |
| Jaccard AUC, DLPFC real | 0.014 | 0.012 | 0.013 | 0.010 | 0.009 | 0.005 | 0.013 | 0.012 | **0.016** |
| Jaccard AUC, seqFISH real | 0.008 | 0.008 | 0.008 | 0.007 | 0.009 | 0.007 | **0.011** | 0.007 | 0.010 |
| **Additional Jetwork comparisons on the same interfaces** |  |  |  |  |  |  |  |  |  |
| On MERFISH, pair-only Jetwork had median average precision of 0.284 and 0.059 at moderate and sparse counts in section 3.012 and 0.293 and 0.069 in section 4.002 (median of the four strata, 0.177). The first row below is directly comparable with the per-pair methods in Fig 5B. At β = 3 its IoU of 0.467 exceeded the highest per-pair value above (0.372). The remaining rows each use all six marker genes. |  |  |  |  |  |  |  |  |  |
| **Simulated DLPFC score** | **IoU β = 1** | **IoU β = 2** | **IoU β = 3** | **AP β = 1** | **AP β = 2** | **AP β = 3** |  |  |  |
| Jetwork, focal pair | 0.011 | 0.161 | 0.467 | 0.018 | 0.213 | 0.670 |  |  |  |
| Six-marker Jetwork, same scene | 0.068 | 0.533 | 0.715 | 0.082 | 0.753 | 0.922 |  |  |  |
| Six-marker Jetwork, other replicate | 0.068 | 0.537 | 0.717 | 0.085 | 0.757 | 0.922 |  |  |  |
| Six-marker Jetwork, other donor | 0.054 | 0.541 | 0.715 | 0.069 | 0.760 | 0.922 |  |  |  |
| Two metagenes, three markers per layer | 0.103 | 0.541 | 0.714 | 0.125 | 0.760 | 0.922 |  |  |  |

The metagene control matched six-marker Jetwork at β = 2 and 3 and exceeded it at β = 1, so grouping each layer’s markers accounts for the gain over per-pair scores. Networks transferred from another replicate or donor gave similar values, but those scenes share the simulation design and are not an independent test. For measured boundaries, the full-panel held-out map gave cortical IoU 0.005 and 0.006 and Jaccard AUC 0.012 and 0.012 (sparse and dense Q). In embryos the corresponding IoUs were both 0.000 at three decimals, and Jaccard AUCs were 0.003 and 0.004.

**Supplementary Table S4.** Top 25 opposing pairs in the colorectal section.

| gene x | gene y | J (scale 1) | z (J) | Lee’s L | q (L, spectral) | Pearson r |
|---|---|---|---|---|---|---|
| MGP | ELF3 | 0.548 | 13.7 | −0.875 | 0.086 | −0.910 |
| MGP | EPCAM | 0.539 | 13.2 | −0.877 | 0.066 | −0.914 |
| MGP | CEACAM5 | 0.532 | 13.2 | −0.866 | 0.068 | −0.899 |
| MGP | MUC12 | 0.531 | 12.1 | −0.868 | 0.065 | −0.905 |
| MGP | LGALS4 | 0.526 | 12.0 | −0.794 | 0.055 | −0.832 |
| MGP | KLF5 | 0.512 | 13.5 | −0.853 | 0.062 | −0.893 |
| C1S | KLF5 | 0.511 | 15.4 | −0.794 | 0.061 | −0.850 |
| MGP | CLDN7 | 0.501 | 12.8 | −0.815 | 0.070 | −0.852 |
| LGALS4 | C1R | 0.499 | 14.0 | −0.754 | 0.053 | −0.807 |
| LGALS4 | COL3A1 | 0.498 | 13.5 | −0.683 | 0.052 | −0.735 |
| MGP | ST14 | 0.495 | 13.4 | −0.819 | 0.062 | −0.854 |
| VIM | PRR15L | 0.495 | 16.9 | −0.702 | 0.059 | −0.780 |
| LGALS4 | COL1A1 | 0.491 | 12.9 | −0.654 | 0.052 | −0.704 |
| PYGB | VIM | 0.491 | 15.4 | −0.666 | 0.052 | −0.737 |
| LGALS4 | C1S | 0.490 | 13.9 | −0.746 | 0.053 | −0.796 |
| LGALS4 | MMP2 | 0.488 | 12.6 | −0.647 | 0.052 | −0.697 |
| MGP | PHGR1 | 0.486 | 11.2 | −0.823 | 0.057 | −0.856 |
| COL3A1 | PRR15L | 0.484 | 15.3 | −0.734 | 0.064 | −0.796 |
| KLF5 | C1R | 0.484 | 14.7 | −0.784 | 0.061 | −0.836 |
| KLF5 | VIM | 0.483 | 15.9 | −0.715 | 0.055 | −0.782 |
| DCN | KLF5 | 0.481 | 14.0 | −0.732 | 0.062 | −0.782 |
| LGALS4 | COL1A2 | 0.480 | 12.9 | −0.657 | 0.052 | −0.706 |
| EPCAM | GREM1 | 0.480 | 12.8 | −0.758 | 0.053 | −0.800 |
| LGALS4 | COL6A3 | 0.478 | 13.2 | −0.739 | 0.053 | −0.788 |
| MMP2 | KLF5 | 0.477 | 13.6 | −0.681 | 0.057 | −0.731 |

**Fig S1.**
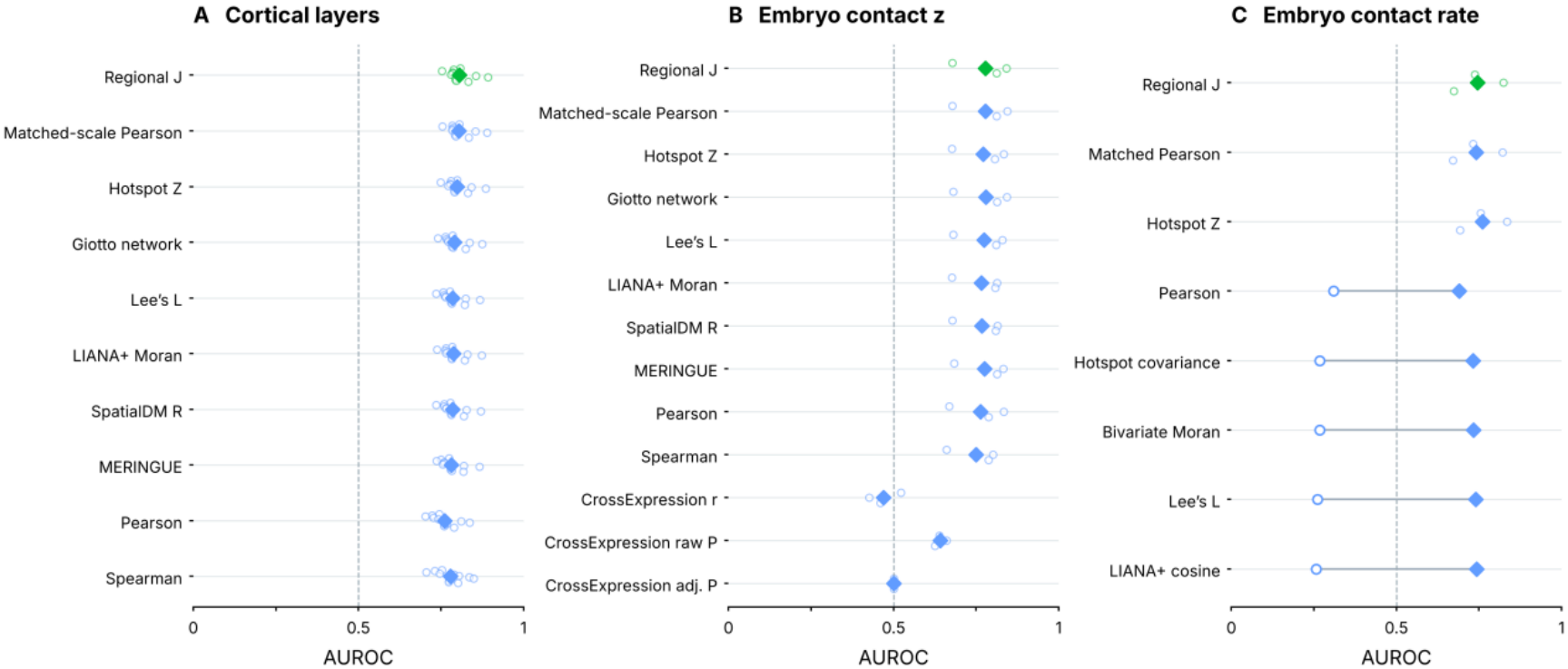
Regional J and the full comparator panel for anatomical proximity. A shows cortical layer adjacency. B shows embryonic cell-type contact enrichment with markers selected in the other embryos. CrossExpression used its native single-neighbor graph. C shows the within-embryo contact-rate design; open points connected to filled diamonds mark the sign-reversed orientation used in an earlier analysis. Diamonds show mean natural-orientation AUROC. Small points show specimens for methods without reversed scores. The raw and adjusted CrossExpression p-values rank smaller values first.

**Supplementary Table S5.** Average precision of local edge rankings. Bold marks the highest value in each column.

| Method | 3.012 mod. | 3.012 sparse | 4.002 mod. | 4.002 sparse | seqFISH |
|---|---|---|---|---|---|
| Raw J | 0.2497 | 0.1865 | 0.2259 | 0.1249 | 0.0262 |
| Regularized J | 0.3792 | 0.3291 | 0.3604 | 0.3010 | 0.0761 |
| Negative codispersion | 0.2411 | 0.1819 | 0.1951 | 0.1269 | — |
| Signed gradient | 0.4036 | 0.3633 | 0.3784 | 0.3387 | 0.0852 |
| Gradient-difference magnitude | **0.4231** | **0.3725** | **0.3926** | **0.3461** | **0.1409** |
| LIANA+ weighted Pearson | 0.2629 | 0.2012 | 0.2032 | 0.1441 | 0.0319 |
| LIANA+ weighted Spearman | 0.1280 | 0.0810 | 0.0936 | 0.0630 | 0.0092 |
| LIANA+ masked Spearman | 0.1913 | 0.1362 | 0.1362 | 0.0899 | 0.0102 |
| LIANA+ weighted cosine | 0.0012 | 0.0013 | 0.0012 | 0.0013 | 0.0040 |
| LIANA+ local Moran (negative) | 0.0010 | 0.0010 | 0.0011 | 0.0011 | 0.0033 |
| LIANA+ local Moran (positive) | 0.0010 | 0.0010 | 0.0011 | 0.0011 | 0.0395 |
| SpatialDM local Moran (negative) | 0.0010 | 0.0010 | 0.0011 | 0.0011 | 0.0033 |
| SpatialDM local Moran (positive) | 0.0010 | 0.0010 | 0.0011 | 0.0011 | 0.0395 |

Each MERFISH column is the median over 16 simulated count replicates. Columns 3.012 and 4.002 use Allen sections Zhuang-ABCA-3.012 and Zhuang-ABCA-4.002, respectively. Mod. indicates moderate counts. The seqFISH column is the median over five supplied marker pairs in each of three embryos. Negative and positive indicate whether edge scores rank the negated or original local Moran values.

**Supplementary Table S6.**
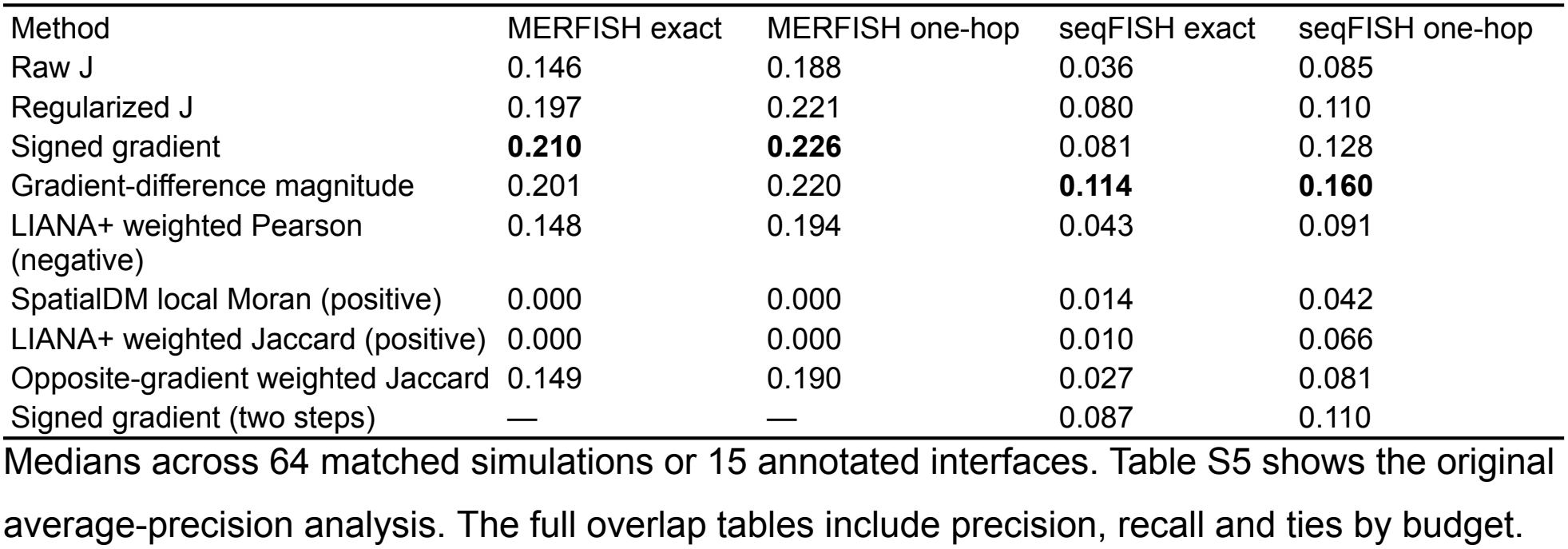
Exact and one-hop overlap at the top 0.5% of edges. Bold marks the highest value in each column.

| Method | MERFISH exact | MERFISH one-hop | seqFISH exact | seqFISH one-hop |
|---|---|---|---|---|
| Raw J | 0.146 | 0.188 | 0.036 | 0.085 |
| Regularized J | 0.197 | 0.221 | 0.080 | 0.110 |
| Signed gradient | **0.210** | **0.226** | 0.081 | 0.128 |
| Gradient-difference magnitude | 0.201 | 0.220 | **0.114** | **0.160** |
| LIANA+ weighted Pearson (negative) | 0.148 | 0.194 | 0.043 | 0.091 |
| SpatialDM local Moran (positive) | 0.000 | 0.000 | 0.014 | 0.042 |
| LIANA+ weighted Jaccard (positive) | 0.000 | 0.000 | 0.010 | 0.066 |
| Opposite-gradient weighted Jaccard | 0.149 | 0.190 | 0.027 | 0.081 |
| Signed gradient (two steps) | — | — | 0.087 | 0.110 |

Medians across 64 matched simulations or 15 annotated interfaces. Table S5 shows the original average-precision analysis. The full overlap tables include precision, recall and ties by budget.

**Supplementary Table S7.** Global pair ranking with both score directions. Bold marks the highest value in each column.

| Method | DLPFC AUROC | DLPFC IoU | seqFISH AUROC | seqFISH IoU |
|---|---|---|---|---|
| 2021 BSC (positive) | **0.785** | **0.316** | 0.774 | 0.268 |
| 2021 BSC (negative) | 0.215 | 0.029 | 0.226 | 0.011 |
| Lee’s L (positive) | **0.785** | **0.316** | 0.774 | 0.268 |
| Lee’s L (negative) | 0.215 | 0.029 | 0.226 | 0.011 |
| Bivariate Moran (positive) | 0.782 | **0.316** | **0.776** | **0.274** |
| Bivariate Moran (negative) | 0.218 | 0.030 | 0.224 | 0.012 |
| Pearson (positive) | 0.761 | 0.297 | 0.763 | 0.262 |
| Pearson (negative) | 0.239 | 0.034 | 0.237 | 0.013 |

Means across 12 DLPFC sections and three embryos for touching versus separated marker pairs. IoU is measured at the top 20% of eligible pairs. The supplementary data include the 10% budget and the comparison with same-type pairs included among negatives.

**Fig S2.**
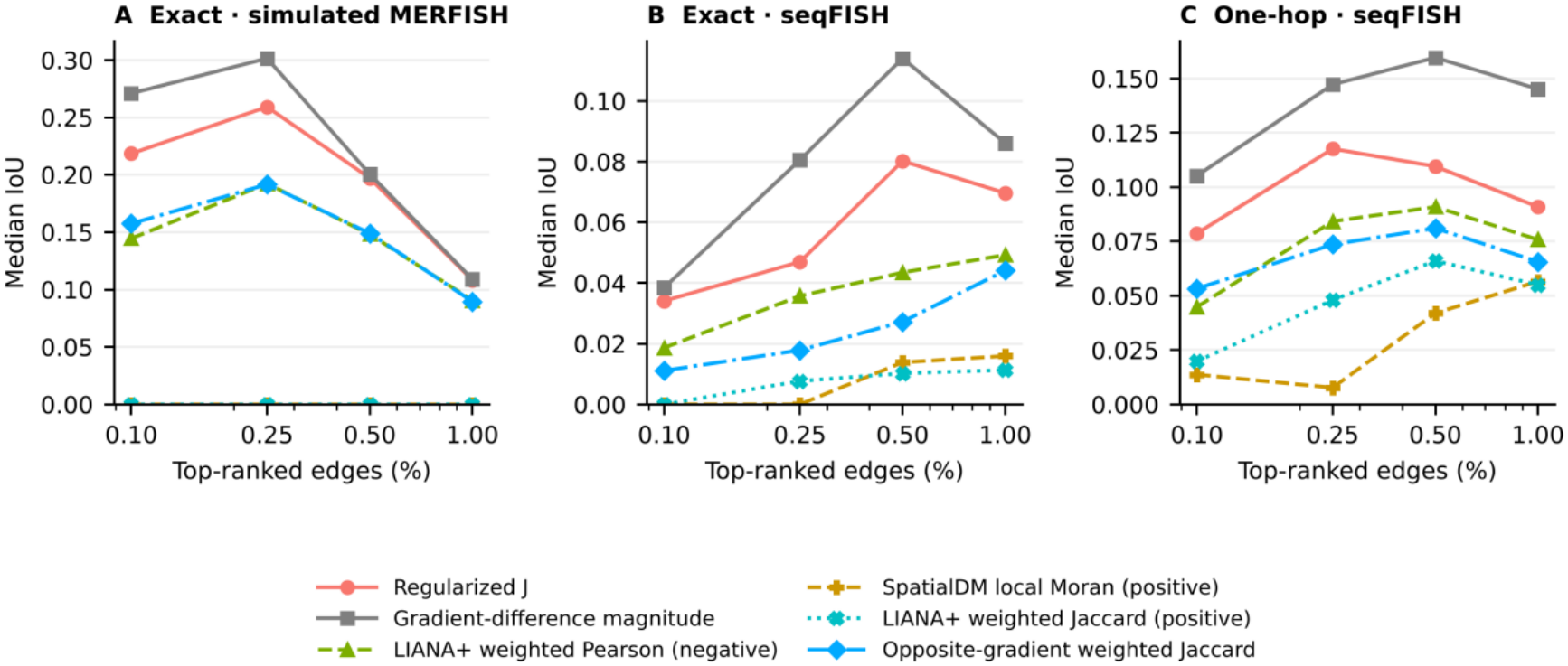
Jaccard overlap under equal prediction budgets. (A–C) Local exact and one-hop IoU curves on simulated MERFISH counts and annotated seqFISH cell-type contacts.

**Supplementary Table S8.** End-to-end scoring time on Apple M4 Max.

| Dataset | Cells | Genes | Untiled J CPU | Tiled J CPU | J MLX | Lee CPU | Lee MLX | 2021 BSC |
|---|---|---|---|---|---|---|---|---|
| DLPFC 151673 | 3611 | 64 | 2.04 | 2.39 | 1.41 | 1.33 | 1.91 | 3.98 |
| DLPFC 151673 | 3611 | 500 | 14.12 | 13.83 | **4.31** | 8.38 | 4.51 | 27.92 |
| DLPFC 151673 | 3611 | 1000 | 37.33 | 36.16 | 10.43 | 20.04 | 8.63 | 62.72 |
| DLPFC 151673 | 3611 | 2000 | 102.06 | 103.01 | **14.60** | 55.26 | 19.68 | 161.46 |
| DLPFC 151673 | 3611 | 4000 | 421.67 | 301.24 | 60.63 | 161.54 | 48.62 | 486.87 |
| seqFISH embryo 1 | 10150 | 64 | 6.61 | 6.14 | 5.83 | 4.23 | 3.53 | 27.02 |
| seqFISH embryo 1 | 10150 | 351 | 23.64 | 24.60 | 8.33 | 15.86 | 7.88 | 121.18 |

All times are milliseconds, with medians over seven warm runs. Bold marks J when it has the shortest unrounded median in its row. The 2021 BSC column gives the time for the lab’s original CPU all-pairs calculation [5]. Lee CPU and Lee MLX denote the matched lag/Gram implementation.

**Supplementary Table S9.** Local edge-ranking AUROC in the expanded panel. Bold marks the highest value in each column.

| Method | 3.012 mod. | 3.012 sparse | 4.002 mod. | 4.002 sparse | seqFISH |
|---|---|---|---|---|---|
| Raw J | 0.9967 | 0.9857 | 0.9956 | 0.9782 | 0.6544 |
| Regularized J | 0.9986 | 0.9972 | 0.9984 | 0.9901 | 0.6569 |
| Negative codispersion | 0.9965 | 0.9866 | 0.9957 | 0.9789 | — |
| Signed gradient | **0.9988** | **0.9982** | **0.9986** | 0.9948 | 0.6513 |
| Gradient-difference magnitude | **0.9988** | 0.9977 | 0.9984 | **0.9966** | **0.8792** |
| LIANA+ weighted Pearson (negative) | 0.9964 | 0.9873 | 0.9955 | 0.9805 | 0.6606 |
| LIANA+ weighted Spearman (negative) | 0.9925 | 0.9817 | 0.9897 | 0.9736 | 0.6389 |
| LIANA+ masked Spearman (negative) | 0.9920 | 0.9801 | 0.9878 | 0.9700 | 0.6561 |
| LIANA+ weighted cosine (negative) | 0.5830 | 0.6204 | 0.5581 | 0.5911 | 0.5865 |
| LIANA+ local Moran (negative) | 0.5155 | 0.5110 | 0.5120 | 0.5141 | 0.3752 |
| LIANA+ local Moran (positive) | 0.4845 | 0.4890 | 0.4880 | 0.4859 | 0.6248 |
| SpatialDM local Moran (negative) | 0.5155 | 0.5110 | 0.5120 | 0.5141 | 0.3752 |
| SpatialDM local Moran (positive) | 0.4845 | 0.4890 | 0.4880 | 0.4859 | 0.6248 |
| LIANA+ weighted Pearson (positive) | 0.0036 | 0.0127 | 0.0045 | 0.0195 | 0.3394 |
| LIANA+ weighted Spearman (positive) | 0.0075 | 0.0183 | 0.0103 | 0.0264 | 0.3611 |
| LIANA+ masked Spearman (positive) | 0.0080 | 0.0199 | 0.0122 | 0.0300 | 0.3439 |
| LIANA+ weighted cosine (positive) | 0.4170 | 0.3796 | 0.4419 | 0.4089 | 0.4135 |
| LIANA+ weighted Jaccard (positive) | 0.6634 | 0.7240 | 0.6911 | 0.7179 | 0.8363 |
| Opposite-gradient weighted Jaccard | 0.9967 | 0.9844 | 0.9953 | 0.9757 | 0.6610 |
| Signed gradient (two steps) | — | — | — | — | 0.6210 |
| LIANA+ weighted Jaccard (negative) | 0.3366 | 0.2760 | 0.3089 | 0.2821 | 0.1637 |

Median full-ranking AUROC across 16 simulated count replicates per MERFISH stratum and 15 annotated seqFISH interfaces. MERFISH section labels and count regimes are as in Table S5. Each score is evaluated on the same candidate edges and labels as the overlap analysis. AUROC here is independent of the overlap budget.

**Supplementary Table S10.** Pair AUROC in the controlled contrast simulation.

| Method | Reference interface | SD 0.15 | SD 0.35 | SD 0.60 |
|---|---|---|---|---|
| J on supplied interface | Supplied | **1.000** | **1.000** | **1.000** |
| Negative codispersion on interface | Supplied | 1.000 | 1.000 | 1.000 |
| Whole-graph J | None | **1.000** | **0.998** | **0.933** |
| J interface minus interior | Supplied | 0.979 | 0.999 | 0.999 |
| Negative Pearson | None | 0.916 | 0.903 | 0.883 |
| Negative Lee | None | 0.865 | 0.863 | 0.860 |
| Negative bivariate Moran | None | 0.886 | 0.875 | 0.866 |
| Negative legacy BSC | None | 0.865 | 0.863 | 0.860 |
| Legacy Sobel total | None | 0.261 | 0.220 | 0.346 |
| Legacy unsigned contrast | Supplied | 0.535 | 0.529 | 0.551 |

Supplied-interface scores use the simulated reference geometry. Whole-graph J, Pearson, Lee and Moran use all vertices or edges. The two groups represent different information settings. The legacy BSC calculation reproduces the archived spatial lag statistic in this experiment.

**Supplementary Table S11.**
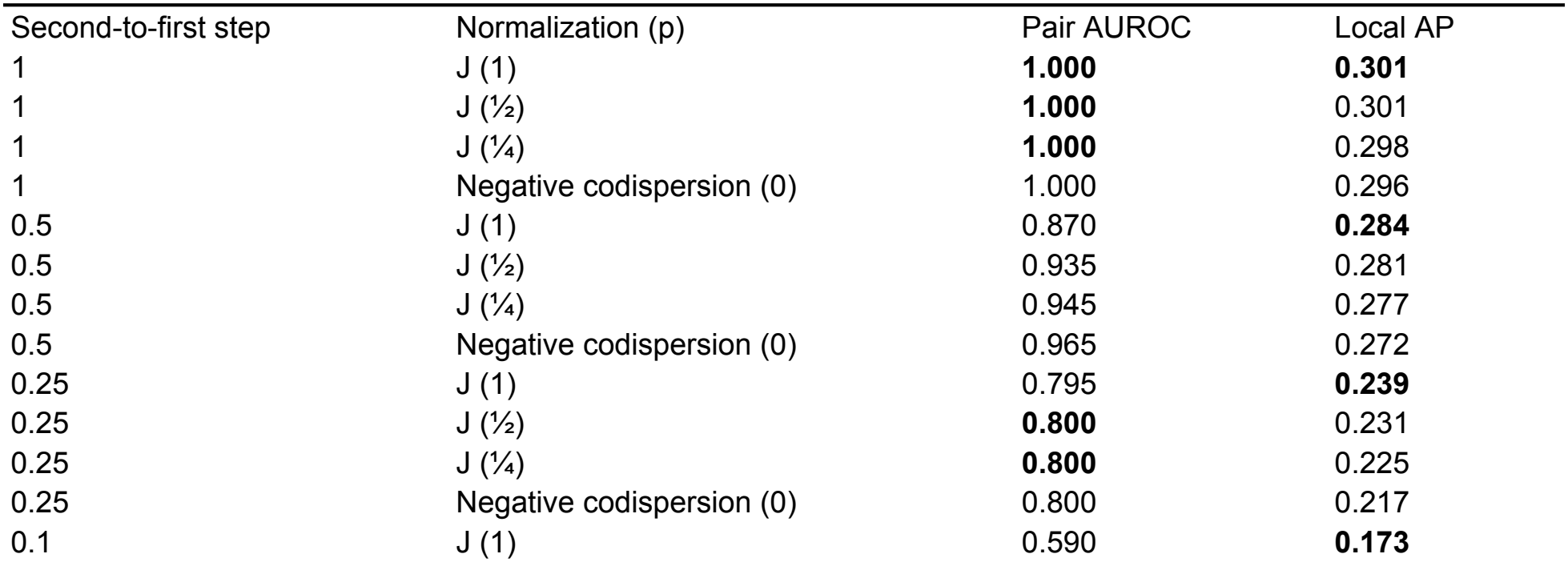
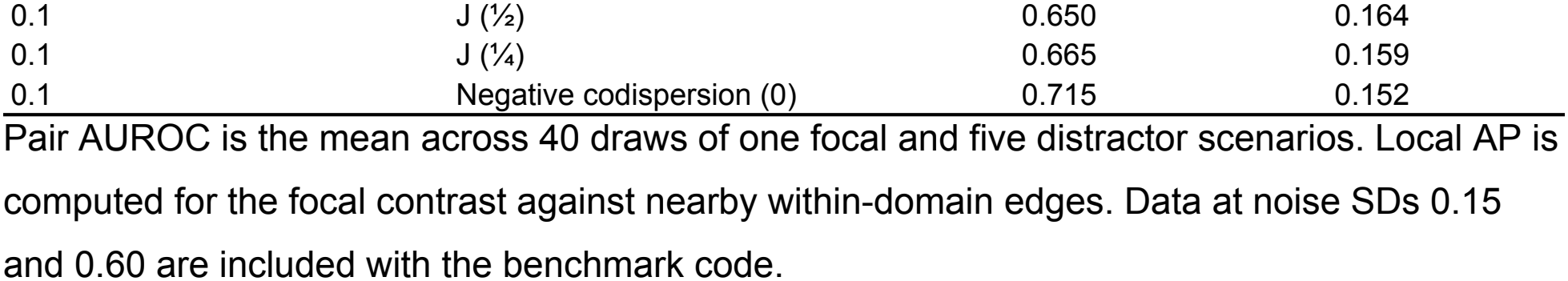
Contrast-imbalance sensitivity at noise SD 0.35.

**Supplementary Table S12.**
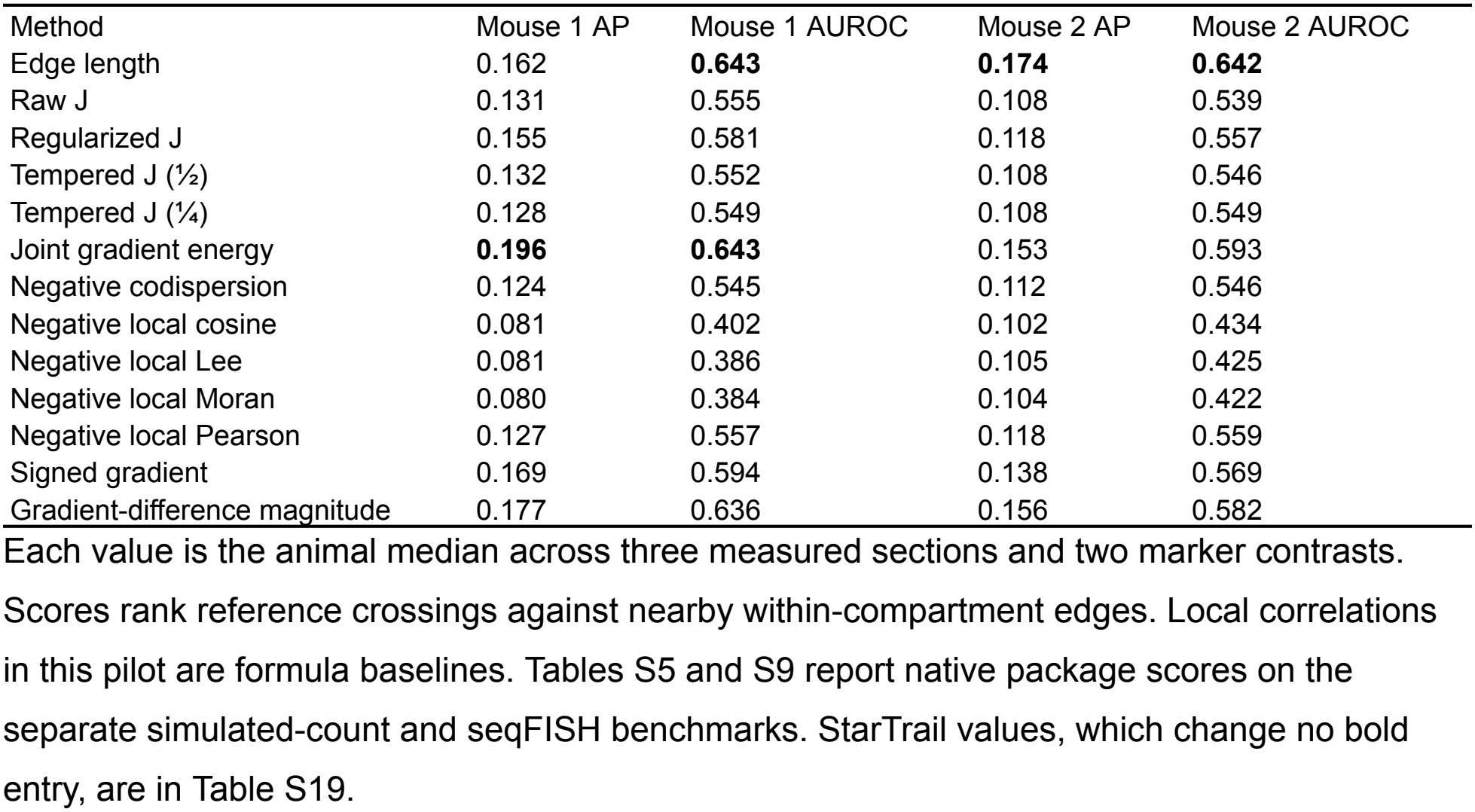
Measured MERFISH near-interface ranking. Bold marks the highest value in each column.

| Method | Mouse 1 AP | Mouse 1 AUROC | Mouse 2 AP | Mouse 2 AUROC |
|---|---|---|---|---|
| Edge length | 0.162 | **0.643** | **0.174** | **0.642** |
| Raw J | 0.131 | 0.555 | 0.108 | 0.539 |
| Regularized J | 0.155 | 0.581 | 0.118 | 0.557 |
| Tempered J (½) | 0.132 | 0.552 | 0.108 | 0.546 |
| Tempered J (¼) | 0.128 | 0.549 | 0.108 | 0.549 |
| Joint gradient energy | **0.196** | **0.643** | 0.153 | 0.593 |
| Negative codispersion | 0.124 | 0.545 | 0.112 | 0.546 |
| Negative local cosine | 0.081 | 0.402 | 0.102 | 0.434 |
| Negative local Lee | 0.081 | 0.386 | 0.105 | 0.425 |
| Negative local Moran | 0.080 | 0.384 | 0.104 | 0.422 |
| Negative local Pearson | 0.127 | 0.557 | 0.118 | 0.559 |
| Signed gradient | 0.169 | 0.594 | 0.138 | 0.569 |
| Gradient-difference magnitude | 0.177 | 0.636 | 0.156 | 0.582 |

Each value is the animal median across three measured sections and two marker contrasts. Scores rank reference crossings against nearby within-compartment edges. Local correlations in this pilot are formula baselines. Tables S5 and S9 report native package scores on the separate simulated-count and seqFISH benchmarks. StarTrail values, which change no bold entry, are in Table S19.

**Supplementary Table S13.** Matched semi-synthetic pair benchmarking β = 0.5.

| Method | Adjacent vs distant | Adjacent vs same (natural) | Adjacent vs same (oriented) |
|---|---|---|---|
| Hotspot Z | 0.65718 | 0.21657 | 0.78343 |
| LIANA+ Moran | 0.64653 | 0.23506 | 0.76494 |
| Lee’s L | 0.63997 | 0.22602 | 0.77398 |
| Giotto correlation | 0.63843 | 0.20591 | 0.79409 |
| SpatialDM R | 0.63771 | 0.22509 | 0.77491 |
| MERINGUE | 0.63041 | 0.22204 | 0.77796 |
| J<sub>4</sub> | 0.60594 | **0.79716** | 0.79716 |
| Pearson r | 0.60073 | 0.23639 | 0.76361 |
| Spearman ρ | 0.57489 | 0.14045 | 0.85955 |
| J<sub>2</sub> | 0.57357 | 0.70558 | 0.70558 |
| Signed gradient Q | 0.54373 | 0.61755 | 0.61755 |
| Negative codispersion | 0.54294 | 0.61721 | 0.61721 |
| Method | Adjacent vs distant | Adjacent vs same (natural) | Adjacent vs same (oriented) |
| J<sub>1</sub> | 0.54293 | 0.61725 | 0.61725 |
| Gradient co-energy | 0.52874 | 0.45906 | 0.45906 |
| J<sub>0</sub> | 0.51505 | 0.53657 | 0.53657 |
| LIANA+ cosine | 0.39720 | 0.39013 | 0.60987 |
| β = 1 |  |  |  |
| Method | Adjacent vs distant | Adjacent vs same (natural) | Adjacent vs same (oriented) |
| J<sub>4</sub> | **0.85314** | **0.99262** | **0.99262** |
| J<sub>2</sub> | 0.77897 | 0.96811 | 0.96811 |
| Hotspot Z | 0.73560 | 0.03446 | 0.96554 |
| LIANA+ Moran | 0.71823 | 0.05247 | 0.94753 |
| Lee’s L | 0.70583 | 0.04296 | 0.95704 |
| SpatialDM R | 0.70184 | 0.04429 | 0.95571 |
| Giotto correlation | 0.70086 | 0.02813 | 0.97187 |
| MERINGUE | 0.69073 | 0.03937 | 0.96063 |
| J<sub>1</sub> | 0.67523 | 0.88162 | 0.88162 |
| Negative codispersion | 0.67522 | 0.88147 | 0.88147 |
| Signed gradient Q | 0.67490 | 0.88069 | 0.88069 |
| Pearson r | 0.65630 | 0.03682 | 0.96318 |
| Spearman ρ | 0.63354 | 0.01259 | 0.98741 |
| Gradient co-energy | 0.59649 | 0.33035 | 0.33035 |
| J<sub>0</sub> | 0.55868 | 0.65984 | 0.65984 |
| LIANA+ cosine | 0.37072 | 0.32945 | 0.67055 |
| β = 2 |  |  |  |
| Method | Adjacent vs distant | Adjacent vs same (natural) | Adjacent vs same (oriented) |
| J<sub>4</sub> | **0.99508** | **1.00000** | **1.00000** |
| J<sub>2</sub> | 0.98972 | 0.99999 | 0.99999 |
| Negative codispersion | 0.94892 | 0.99915 | 0.99915 |
| J<sub>1</sub> | 0.94881 | 0.99915 | 0.99915 |
| Signed gradient Q | 0.94851 | 0.99912 | 0.99912 |
| Hotspot Z | 0.80224 | 0.00000 | 1.00000 |
| LIANA+ Moran | 0.76809 | 0.00000 | 1.00000 |
| Gradient co-energy | 0.75557 | 0.13245 | 0.13245 |
| Giotto correlation | 0.75302 | 0.00000 | 1.00000 |
| Lee’s L | 0.75044 | 0.00000 | 1.00000 |
| SpatialDM R | 0.74310 | 0.00000 | 1.00000 |
| J<sub>0</sub> | 0.73092 | 0.93401 | 0.93401 |
| MERINGUE | 0.72773 | 0.00000 | 1.00000 |
| Spearman ρ | 0.68463 | 0.00000 | 1.00000 |
| Pearson r | 0.68170 | 0.00000 | 1.00000 |
| LIANA+ cosine | 0.36825 | 0.28309 | 0.71691 |

Each value averages 12 sections and five replicates per section. In the oriented same-layer comparison, lower co-localization scores rank adjacent ahead of same-layer pairs. The natural sign is retained for J and all gradient-derived statistics. Bold denotes J only when it reaches the best unrounded score within its column and β, including exact ties. StarTrail, added later, is not listed; its values are given in Results and exceed the bold entries for adjacent versus same-layer pairs at β = 0.5 and 1.

**Supplementary Table S14.** Observed anatomical contacts with a fixed regional score. Bold marks the highest value in each row.

| Dataset and task | Regional J | Matched Pearson | Hotspot Z | Giotto |
|---|---|---|---|---|
| DLPFC, AUROC | **0.8054** | 0.8048 | 0.7988 | 0.7909 |
| DLPFC, AP | **0.6146** | 0.6092 | 0.5973 | 0.5821 |
| DLPFC, Jaccard | **0.3366** | 0.3361 | 0.3264 | 0.3217 |
| seqFISH z, AUROC | 0.7773 | 0.7778 | 0.7716 | **0.7786** |
| seqFISH z, AP | 0.4124 | **0.4137** | 0.3890 | 0.4120 |
| seqFISH z, Jaccard | 0.2783 | **0.2844** | 0.2616 | 0.2831 |
| seqFISH rate, AUROC | 0.7451 | 0.7415 | **0.7606** | 0.7342 |
| seqFISH rate, AP | 0.8357 | 0.8345 | **0.8403** | 0.8306 |
| seqFISH rate, Jaccard | **0.2480** | 0.2470 | **0.2480** | 0.2470 |
| MERFISH, AUROC | 0.5426 | 0.5422 | **0.5465** | 0.5388 |
| MERFISH, AP | 0.1694 | 0.1695 | **0.1697** | 0.1680 |
| MERFISH, Jaccard | **0.1095** | 0.1035 | 0.1083 | 0.1029 |
| **Held-out Jetwork pair ranking (mean within-specimen AUROC)** |  |  |  |  |
| **Anatomical task** | **Sparse Q** | **Dense Q** | **Dense P−, sparse T<sup>1</sup>** |  |
| Cortical layer adjacency | 0.404 | 0.386 | 0.400 |  |
| Embryonic contact enrichment | 0.429 | 0.402 | 0.370 |  |
| Embryonic contact rate | 0.621 | 0.571 | 0.575 |  |

Values are equal-weight means over specimens. AP denotes average precision. Jaccard uses a 20% prediction budget. Columns show regional J, its matched-scale Pearson control and the two leading ecosystem comparators from Fig 8. The regional score at 16 steps reached cortical AUROC 0.8163 and contact-rate AUROC 0.7643, beside 0.8161 and 0.7631 for Pearson at exactly 16 steps. On embryo contact enrichment the corresponding AUROCs were 0.7742 and 0.7756. The results do not establish a single optimal diffusion scale. The archived supplementary CSV includes each specimen, scale and comparator. StarTrail values are in Fig 8 and Table S19.
<sup>1</sup> Sensitivity analysis.

**Supplementary Table S15.** Which score directions identify touching versus same-domain markers? The positive class is a marker pair from distinct touching domains. Boundary J and negative codispersion rank a larger score first. Pearson and regional J are shown in both directions. Ranking lower co-expression first tests the expectation that markers of the same domain co-express more strongly. Each value is a mean within-specimen AUROC. The arrows indicate the direction used for the entire column in both datasets. Bold in each original panel marks its highest value in each row. The additional comparison below gives AUROCs on the same pairs.

| Tissue | Boundary J<sub>1</sub> | Negative codispersion | Pearson ↑ | Pearson ↓ | Regional J ↑ | Regional J ↓ |
|---|---|---|---|---|---|---|
| Human cortex | 0.7272 | 0.7271 | 0.2394 | 0.7606 | 0.2173 | **0.7827** |
| Mouse embryo | 0.7696 | 0.7702 | 0.2153 | **0.7847** | 0.2284 | 0.7716 |
| **Diffusion sensitivity on the same measured pairs.** The upper panel uses the protocol’s one-step boundary score and the fixed multiscale regional score. The panel below compares alternative boundary scales with Pearson on identically diffused expression at two and four steps. The last column gives a longer-range smoothing control. All entries report within-specimen AUROC averaged over specimens. |  |  |  |  |  |  |
| Tissue | Boundary J<sub>2</sub> ↑ | Pearson, 2 steps ↓ | Boundary J<sub>4</sub> ↑ | Pearson, 4 steps ↓ | Pearson, 16 steps ↓ |  |
| Human cortex | 0.7543 | 0.7690 | 0.7855 | 0.7768 | **0.7875** |  |
| Mouse embryo | 0.7755 | **0.7759** | 0.7748 | 0.7731 | 0.7613 |  |
| **Held-out Jetwork on the Fig 9 marker pairs** |  |  |  |  |  |  |
| **Tissue** | **Sparse Q** | **Dense Q** | **Dense P−, sparse T<sup>1</sup>** |  |  |  |
| Cortex | 0.639 | 0.638 | **0.688** |  |  |  |
| Embryo | 0.771 | **0.808** | 0.801 |  |  |  |

Larger scores rank first throughout this panel. Bold marks the row maximum. StarTrail values for these pairs are in Table S19. ^1^ The hybrid network is a sensitivity analysis. Zero entries of sparse Q tied 22.2% of cortical pairs in Fig 9 and 14.4% in Fig 8; dense Q had no ties.

**Fig S3.**
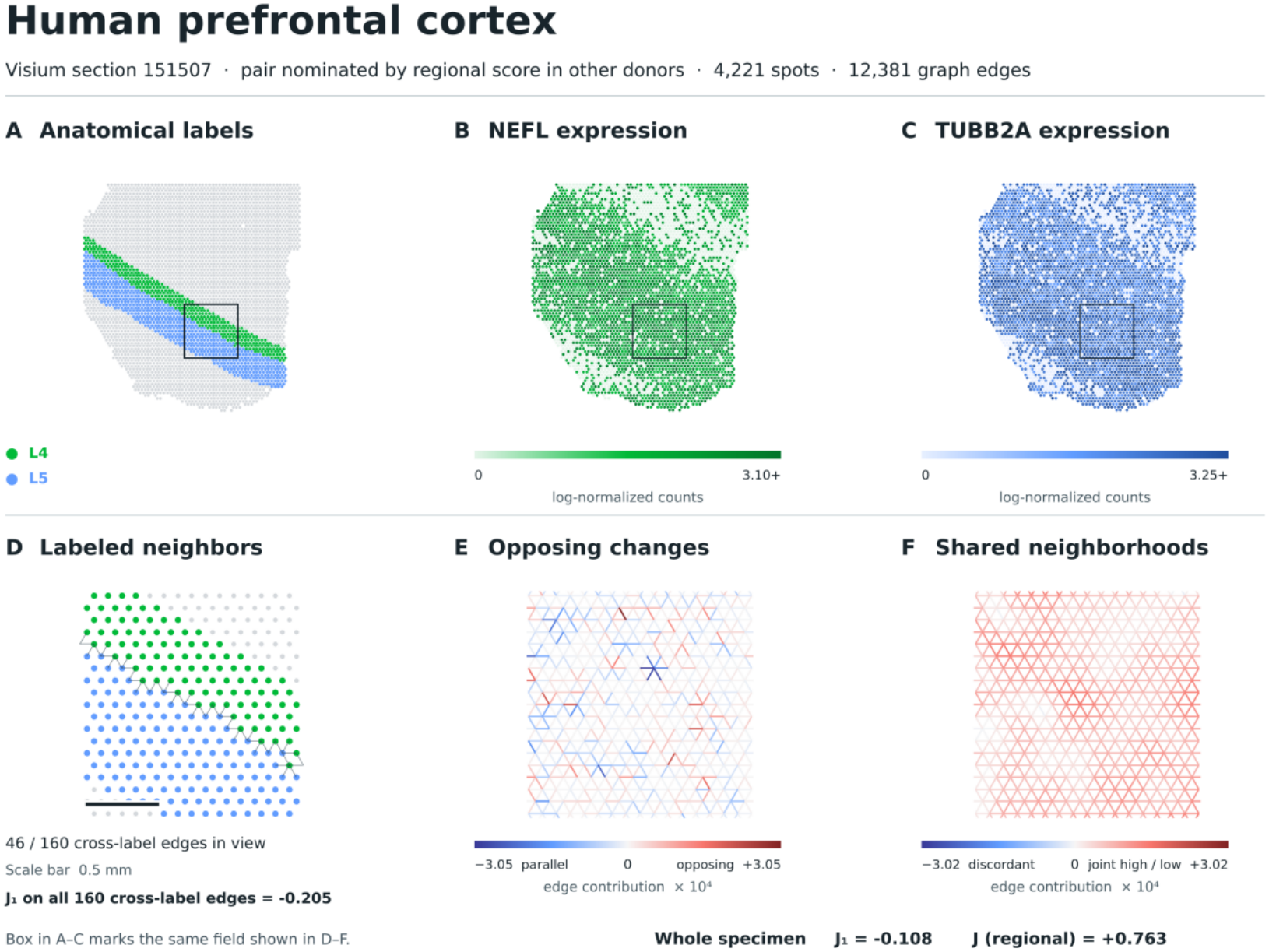
Regional expression in held-out cortex. NEFL and TUBB2A ranked highest for regional J across the training donors. Their measured profiles in section 151507 share a broad territory across layers 4 and 5. Panels follow Fig 10.

**Fig S4.**
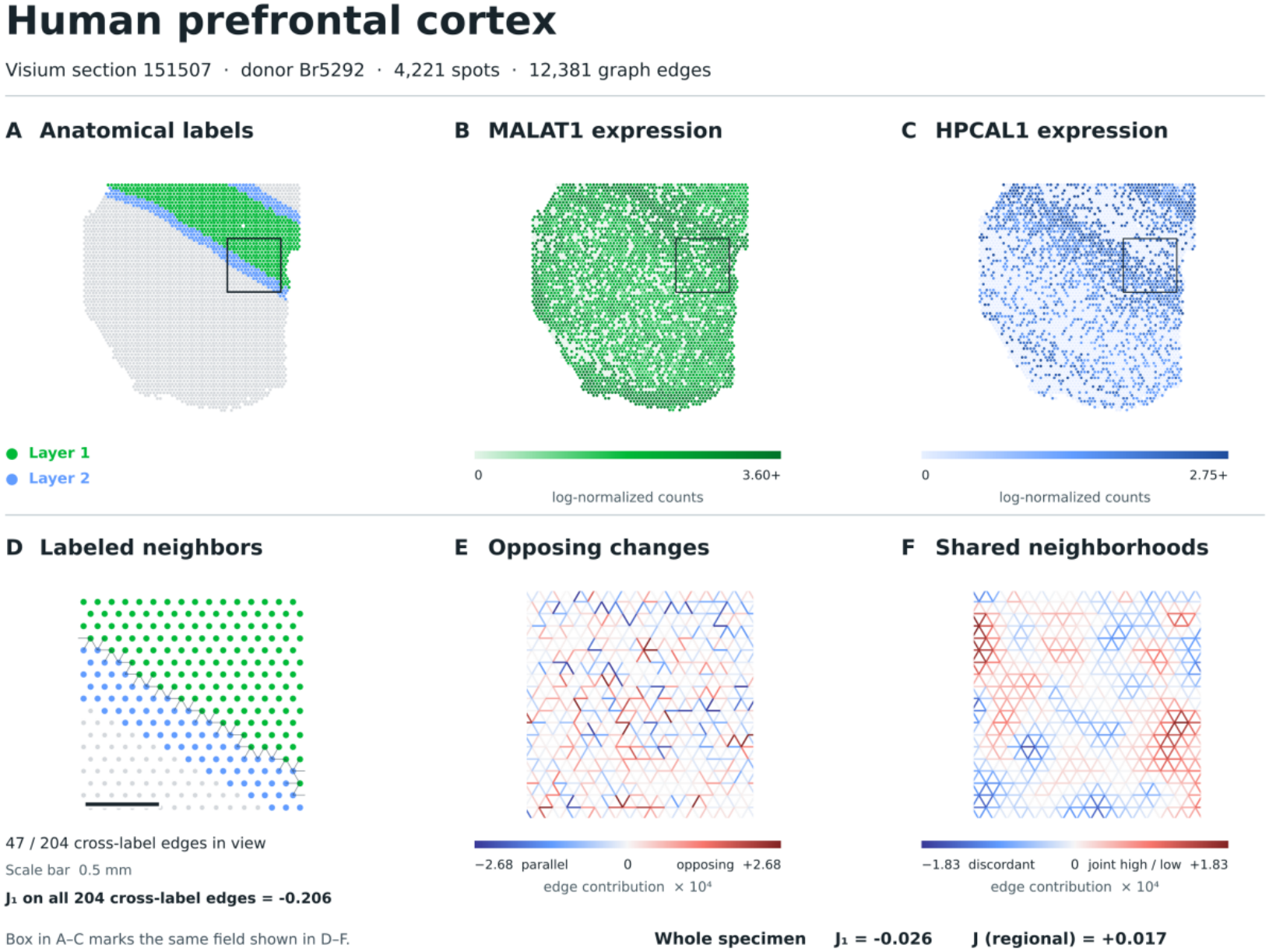
Anatomy-selected cortical pair with weak whole-tissue scores. MALAT1 and HPCAL1 were the top external markers of layers 1 and 2. The layer pair was selected by the number of reference crossing edges. It therefore provides a score-independent comparison with Fig 10 in the same section. Panels follow Fig 10.

**Fig S5.**
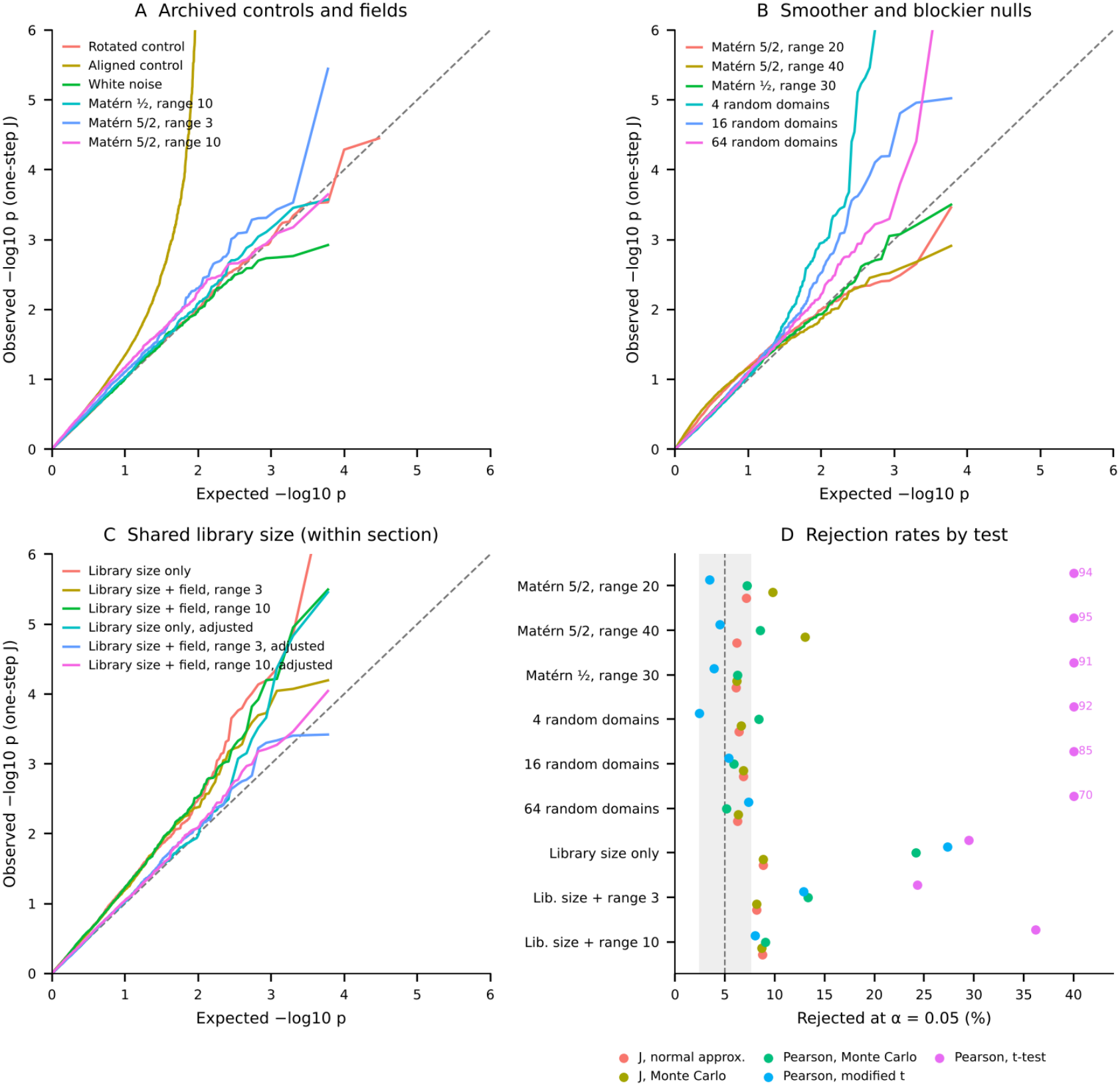
Calibration under additional nulls. (A–C) QQ plots of one-step spectral J p-values (normal approximation) against the uniform distribution for the archived controls and simulated fields (A), longer-range Gaussian fields and piecewise-constant random domain maps (B), and simulated genes of one section that share its real per-spot library sizes, before and after removing each gene’s library-size component (C). The dashed line is the identity. (D) Percentage of pairs rejected at α = 0.05 by test; the band marks 2.5–7.5% and values above 40% are printed. Table S17 lists all rates.

### Supplementary Results. Graph identities and calibration

For standardized expression vectors *x* and *y* on a symmetric tissue graph with edge weights *w*_*e*_, J at smoothing scale *s* is

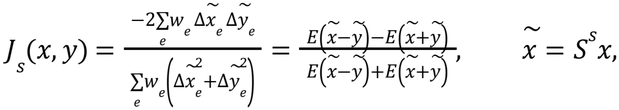

Here 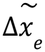 is the difference across edge *e*, and 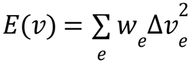 is the Dirichlet (gradient) energy. *S* = *I* − *ℒ* / (2*d*_*max*_) is one step of uniform heat diffusion, with *ℒ* the graph Laplacian and *d*_*max*_ the maximum degree. J lies in [−1, 1]. Positive values mean that the genes change in opposite directions across the same edges, as for complementary domains that touch. Negative values mean concordant change. Scores near zero can reflect weak overlap or cancellation of opposing and concordant changes in different parts of the tissue. Replacing the arithmetic mean of the two energies by their geometric mean gives negative codispersion [15]. Intermediate power means interpolate between the two and keep pairs with unequal gradient amplitudes on a comparable scale. In a simulation with one marker’s amplitude halved (noise SD 0.35), pair-level AUROC rose from 0.870 (p = 1) to 0.965 (p = 0). With the two orientations of every edge included, J is also the negative of Lin’s concordance correlation of the increments [17]. These variants share one numerator, so they share one test (Methods).

Two identities connect J with quantities analysts already compute. On a regular graph with row-standardized weights

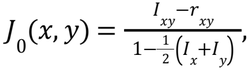

where *r*_*xy*_ is Pearson’s correlation, *I*_*xy*_ the bivariate Moran’s I and *I*_*x*_, *I*_*y*_ the univariate Moran’s I. With the symmetric normalized Laplacian the same identity holds exactly on any graph, with Moran-type coefficients defined on *D*^−1/2^ *AD*^−1/2^ (Methods). J is therefore positive when a gene is more associated with its partner in neighboring spots than in the same spot. For filters diagonal in the eigenbasis of ℒ, the cross term is a weighted sum 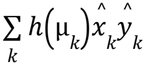 over graph frequencies µ_*k*_. Pearson’s r weights all frequencies equally. Lee’s L, Moran’s I and the kernel-weighted R of SpatialDM and LIANA+ emphasize low frequencies. J uses *h*(µ) = µ(1 − µ/2*d*_*max*_) ^2*s*^, which vanishes at zero frequency (Fig 1D). In a synthetic tissue, markers of touching and of separated domains had similar Lee’s L, whereas J separated them (Fig 1B,C).

The excess rejections for J on the aligned control were associated with shared array positions. Two thirds of the significant J values were concordant, which pointed to a shared signal rather than a variance error. The log library sizes of the paired slides were strongly concordant at the scale of single spots in all six pairs (J −0.35 to −0.28, z −17.1 to −14.8). They were not concordant at the smooth scale (Lee’s L z ≤ 2.2), and the signal vanished after rotation (z −1.7 to 1.3). This is consistent with reproducible spot-to-spot differences in capture efficiency between slides. Regressing each gene on its log library size did not remove it (J 12.7%). With Monte Carlo p-values, Pearson’s r and Lee’s L also showed excess rejections on aligned sections (10.7% and 10.4%). The alignment effect extended to all three statistics.

Independent Gaussian random fields on real spot layouts provide 3,000 known-null pairs per setting. With white noise, rejection rates ranged from 4.3% to 5.6%. As the fields became smoother, conventional tests increasingly rejected independence (Fig 2C). For the smoothest fields (Matérn ν = 5/2, range 10 spots), the conventional two-sided tests rejected 88.5–90.0% and the one-sided tests 44–48%. The boundary J spectral test rejected 4.7–7.8% across the six autocorrelated settings, within the protocol’s 2.5–7.5% tolerance interval [18] in five of six. Free spot permutations of J also rejected too often. Conditioning on spatial structure accounted for much of the improvement.

#### Further calibration checks

After review we extended the known-null simulations on the same three spot layouts (3,000 independent pairs per setting; Table S17 and Fig S5). On Gaussian fields of longer range (Matérn ν = 5/2 with ranges 20 and 40 spot spacings, ν = ½ with range 30) the one-step spectral test of J rejected 7.2%, 6.2% and 6.1% at α = 0.05, and on piecewise-constant maps of 4, 16 or 64 random domains with independent levels and white noise (SD 0.3) it rejected 6.4%, 6.8% and 6.3%. The QQ plots show where the departures lie at smaller α: the domain maps had heavier tails (2.6%, 1.9% and 1.5% at α = 0.01; 0.83%, 0.57% and 0.27% at α = 0.001), whereas the long-range Gaussian fields fell below the diagonal (0.7–1.0% and 0.0– 0.1%).

#### Few spectral modes

For smooth fields the null of J rests on few spectral modes. In section 151673 the participation ratio had a median of 303 for white noise, 34 for Matérn ν = 5/2 at range 3, 7.5 at range 10, 3.8 at range 20 and 2.4 at range 40, against 51 for the colorectal genes. With so few modes the normal approximation is conservative, and Monte Carlo p-values showed that the sign-flip null itself was too narrow for these fields: J rejected 9.8% and 13.1% at ranges 20 and 40, and Pearson’s r 7.2% and 8.6%. A Matérn field defined by Euclidean distance does not have a covariance that is a function of the graph Laplacian, so its graph-Fourier coefficients need not be independent in sign (Methods). On the Matérn ν = ½ fields and the domain maps, the two J p-values agreed (6.2–6.9% with Monte Carlo against 6.1–6.8% with the normal approximation).

#### Shared library size within a section

All other controls pair genes from different slides or independent fields. To mimic two genes of one section, we drew Poisson counts with the real per-spot library sizes of each section and a gene-specific mean of 0.1–3 counts per spot at the median library size, either with no other spatial structure or multiplied by an independent Matérn field (ν = 5/2, range 3 or 10; log-scale SD 0.5), and normalized them as in the main analyses. The genes were therefore independent given library size but shared its spatial pattern. J rejected 8.8%, 8.2% and 8.8% of these pairs, Pearson’s t-test 29%, 24% and 36%, Pearson’s r with Monte Carlo spectral p-values 24%, 13% and 9.1%, the modified t-test 27%, 13% and 8.0%, and Lee’s L with the spectral normal approximation 43%, 12% and 6.1%. Removing each gene’s library-size component in the gradient domain before the test, as in the colorectal analysis, reduced J to 5.9%, 5.8% and 5.5%; regressing each gene on log library size did the same for Pearson’s r with Monte Carlo p-values (5.3%, 5.5% and 6.5%). Shared library size is therefore a source of association between genes of one section that the test detects as such, and the adjustment should precede testing when technical association is not of interest.

#### Modified t-test

The modified t-test of Clifford, Richardson and Hémon and of Dutilleul [9,10], with the effective sample size estimated from 13 equal distance classes (the first 300 pairs per section and setting), rejected 2.4–7.3% on the longer-range fields and domain maps, close to nominal or conservative, but did not protect against shared library size. Spatial permutation tests [11,12] were not compared.

In a real section the consequence is direct. Among the 44,850 pairs of the 300 most autocorrelated genes of a colorectal tumor [21], the two-sided default tests declared 98% of pairs significant at q < 0.05. The one-sided tests declared 48%–49%, which is nearly every positively associated pair (Fig 2D). Computing those p-values for all 8 million pairs of 4,000 genes took 2–5 s for analytical tests. Permutation tests took an extrapolated 3–40 min, even when each permutation is shared across all pairs. The spectral null took 15 s and yielded near-nominal rejection on the rotated control (Fig 2E).

### Supplementary Results. Additional comparators and anatomical transfer CrossExpression

A published single-cell comparator, CrossExpression [16], provided an independent comparison on the contact-enrichment task. The native R implementation yielded mean AUROC 0.469 for its correlation effect and 0.641 for ranking by unadjusted cross-expression p-value. Every eligible pair tied on the adjusted p-value in each embryo, giving AUROC 0.500. The method evaluates exclusive expression across first-nearest neighbors. The benchmark labels describe contact enrichment among cell types. The two definitions address different biological questions.

#### MERFISH transfer

On four additional MERFISH sections from two mice [22], we tested the fixed scores on pairs of registered brain structures with at least ten connecting edges versus structures with none. Markers came from the other animal. Regional J achieved mean AUROC 0.543, matched-scale Pearson 0.542 and Hotspot 0.547. Regional J reached mean top-20% Jaccard 0.110, compared with 0.108 for Hotspot. One section supplied only seven eligible structures and 33 positive marker pairs. Anatomical transfer was weak for the entire panel (Table S14).

#### Post hoc extensions

After the analyses above were fixed, we tested several extensions on the same gene pairs and labels. None was part of the benchmark protocol, and choices made after seeing results are stated.

#### Boundary J combined with regional J

In cortex, the cross-validated combination of four-step boundary J and regional J ranked touching-but-distinct layer pairs above distant and same-layer pairs with mean AUROC 0.755 (regional J alone 0.683) and improved every held-out section. Because the pooled negatives lie on both sides of the positives in co-localization, we also fitted regional J with its square, as for Hotspot in Results: that model reached 0.729, and adding four-step J and the product term to it reached 0.760, higher in 11 of 12 held-out sections (donor gains 0.040, 0.018 and 0.033), against 0.743 for one-step J with quadratic Hotspot. With distant pairs alone as negatives the squared term did not change the baseline (0.805), and adding four-step J gave 0.818. Four steps were chosen after comparing one and four steps. In the seqFISH embryos the combination did not improve on regional J (0.741 against 0.746). On the four MERFISH transfer sections, where every score was weak, the same four-step combination trained on the other mouse reached mean AUROC 0.576 against 0.543 for regional J and improved all four sections (by 0.001 to 0.053); with same-structure pairs added as negatives it reached 0.563 against 0.524, again in all four sections, without a quadratic baseline. Applied unchanged from cortex, the combination reached 0.554 and 0.529; it improved all four sections against distant pairs but only one of four with same-structure negatives, and its average precision was unchanged (0.168 against 0.169).

#### Seed-weighted J

Weighting edges by their distance to each pair’s strongest opposing spots (seeds above the first knee of the local J curve) did not improve the observed-anatomy tasks: 0.442 against 0.451 for one-step J on cortical adjacent versus distant layers, and 0.435 against 0.389 on embryo touching versus separated types, both below 0.5. Keeping only spatially clustered seeds, or fixing one seed set per section from the panel-mean local J map, changed these values by at most 0.03. Seeds chosen from the pair being scored biased the null: held fixed during randomization, they rejected 11–13% of independent simulated pairs at α = 0.05. Seeds fixed in advance from an independent gene panel restored calibration in simulation (4.7–5.3%). On 2,500 rotated cross-donor pairs, with the quadratic-form variance computed in the eigenbasis of the unweighted graph, map-fixed J rejected 4.8% at four steps against 4.3% for unweighted J (4.4% and 4.0% after removing the genes used to place the seeds; 5.8% and 5.2% at one step). In section 151507, seeds placed from six L6 and white-matter reference genes, chosen on the other two donors and measured in this section, raised the number of 144 held-out L6–white-matter pairs called at q < 0.05 from 6 (4.2%) to 28 (19.4%) at four steps, with AUROC against control pairs of 0.868 against 0.855. Because the true association of each held-out pair is unknown, these are detection rates for anatomically expected pairs, not estimates of power. The gain required a strong reference panel and disappeared when the panel was as weak as the target genes. In the colorectal section, seeds fixed from two epithelial (EPCAM, ELF3) and two stromal (MGP, VIM) anchor genes (41 spots) raised the median z of 72 held-out epithelial–stromal marker pairs from 13.0 to 16.7, and their AUROC against all other pairs without anchor genes from 0.962 to 0.980, while the fraction of all pairs called fell from 86.8% to 84.5%. On 2,500 pairs from the same section with one gene rotated by 180°, however, map-fixed J rejected 7.8% at α = 0.05 (unweighted J 6.3%), outside the 2.5–7.5% tolerance interval, so this result is descriptive. In one serial-section pair (151507 and 151508; 80 genes), soft-clustered seeds at four steps raised the top-1% Jaccard reproducibility from 0.16 to 0.28, against 0.49 for Lee’s L.

#### Scores from transport, quantum fidelity, polymer contact energy and information theory

We also tested four pair scores, fixed before scoring, that target proximity rather than opposition: the sliced Wasserstein distance between the genes’ spatial mass distributions, the quantum fidelity (Bhattacharyya coefficient) of the two distributions after heat diffusion, a Flory–Huggins contact energy that counts edges between spots expressing only one gene of the pair, and spatial mutual information between one gene and the neighborhood average of the other. For cortical adjacent versus distant layers they reached mean AUROC 0.679, 0.519, 0.756 and 0.530, against 0.785 for Lee’s L and 0.805 for regional J; in embryos 0.711, 0.758, 0.760 and 0.446, against 0.774 and 0.777. Statistics of very different construction (Lee’s L, Hotspot, Giotto, Pearson’s r, regional J and the contact energy) all reached 0.75–0.81, which suggests that marker overlap at these resolutions, rather than the choice of formula, limits proximity ranking. Graph wavelets, Laplacian regularization, anisotropic diffusion and a continuous-time quantum-walk phase filter did not exceed four-step J, Lee’s L or regional J for weak semi-synthetic markers (β = 0.5); anisotropic diffusion and the phase filter raised local average precision slightly in all three donors and all three embryos (0.0201 to 0.0224 and 0.0336 to 0.0398). Scripts and result tables are in the analysis deposit. The seed-weighting functions are not part of the released packages.

#### The kappa score (Jκ)

Jκ adds a domain-structure term to the boundary term. For a gene with standardized expression z on a graph with edge weights w_e, σ = 1 − Σ_e w_e(Δz_e)^2^ / (2Σ_e w_e); σ is near 0 for spatial noise and near 1 for a clean domain, and ½(σx + σy) is one minus a two-variable Geary’s c. The boundary term κ is minus the correlation of the two genes’ changes across edges after four smoothing steps, a sign-reversed codispersion coefficient; in these benchmarks it matched four-step boundary J to three decimals. Then Jκ = ½(σx + σy) + κ, which ranges from about −1 to 2. In panels of known markers the structure term carried no information, because every marker forms a domain: σx + σy alone gave a mean AUROC of 0.49 over 21 tasks, and Jκ (0.71) trailed its own boundary term κ (0.76); for cortical touching versus same-layer markers Jκ reached 0.687 against 0.786. We then added 70 genes without layer signal to the semi-synthetic cortical panels, so that most pairs involved a background gene. Ranking touching-layer marker pairs among all pairs, Jκ reached AUROC 0.727, 0.936 and 0.980 at weak, moderate and strong signal, against 0.635, 0.888 and 0.998 for four-step J (12 sections each). The structure term therefore helps only when many genes lack spatial structure, as in transcriptome-wide searches. Both analyses were exploratory.

#### Other uses of Jetwork

In held-out DLPFC and seqFISH specimens, cell-type classification from the network representation was no better than from smoothed principal components (macro F1 0.659 against 0.661 in cortex and 0.915 against 0.913 in embryos). For marker nomination from four anchor genes, the two-layer network raised average precision over a one-step J network from 0.056 to 0.076 in cortex and from 0.150 to 0.185 in embryos, but differential expression with the target label known reached 0.408 and 0.823, and adding Jetwork to differential-expression ranks lowered average precision in both. For the fraction of transition edges per section, mean absolute errors were 2.50 and 5.70 percentage points with Jetwork added to the gradient, 2.50 and 5.37 for the gradient alone and 3.44 and 6.27 for pseudobulk ridge regression (cortex and embryos, respectively).

**Supplementary Table S16.** Results of the original benchmark protocol. Results of the original benchmark protocol, kept as its record. Rows on anatomical proximity (DLPFC adjacent versus distant layers, seqFISH touching versus separated types) apply boundary J outside its indicated use; regional J is the score for those tasks (Fig 8). Bold marks J when it reaches the best unrounded value in its row. For calibration rows, best means closest to the nominal 5%. Sp. DM denotes SpatialDM, and MER. denotes MERINGUE. Pearson is the Scanpy and Seurat reference. Gradient denotes the unnormalized gradient baseline (|Δx − Δy| or Q); J + co-loc., J combined with a co-localization statistic. The SpatialDM and Hotspot tests and the Lee permutation test are one-sided. CPU timings for bivariate Moran’s I and Lee’s L use the in-house implementations, measured alongside J with 4,000 genes. Known-truth IoU uses the top 0.5% of edges; DLPFC IoU uses the true interface size, with β = 2 for the simulated markers. The GPU row uses matched MLX implementations. Table S13 gives the complete β-specific rankings. J + co-localization is the cross-validated combination with Hotspot (DLPFC) or Lee’s L (seqFISH). In the row DLPFC adjacent versus distant or same, 0.727 is the original model (co-localization rank, J and their product); a model with the Hotspot rank and its square, without J, also reached 0.727, and adding J to it reached 0.743 (Results).

| Task | J | Pearson | Sp. DM | LIANA+ | Hotspot | MER. | Lee | Giotto | Gradient | J + co-loc. |
|---|---|---|---|---|---|---|---|---|---|---|
| Rotated control rejections (%) | **5.3** | 76.6 | 47.5 | 87.8 | 44.7 | 85.0 | 44.9 | — | — | — |
| FPR, smoothest random fields (%) | **7.8** | 90.0 | 47.5 | 89.6 | 44.5 | 89.9 | 44.3 | — | — | — |
| Rotated control, spectral test (%) | **5.3** | 3.0 | 3.5 | 3.6 | — | 3.1 | 3.0 | — | — | — |
| Time to default p-values, 4,000 genes (s) | 15 | 4 | 2 | 186 | 3 | 1,745 | 883 | — | — | — |
| DLPFC adjacent vs distant (AUROC) | 0.451 | 0.761 | 0.785 | 0.788 | 0.799 | 0.782 | 0.785 | 0.791 | — | — |
| DLPFC adjacent vs distant or same (AUROC) | 0.509 | 0.653 | 0.678 | 0.681 | 0.684 | 0.676 | 0.677 | 0.676 | — | **0.727** |
| seqFISH touching vs separated (AUROC) | 0.389 | 0.763 | 0.767 | 0.766 | 0.772 | 0.776 | 0.774 | 0.779 | — | 0.771 |
| Exclusive markers, β = 1 (AUROC) | 0.675 | 0.656 | 0.702 | 0.718 | 0.736 | 0.691 | 0.706 | 0.701 | — | — |
| Exclusive markers, β = 2, J<sub>1</sub> (AUROC) | 0.949 | 0.682 | 0.743 | 0.768 | 0.802 | 0.728 | 0.750 | 0.753 | 0.949 | — |
| Exclusive markers, β = 2, J<sub>4</sub> (AUROC) | **0.995** | 0.682 | 0.743 | 0.768 | 0.802 | 0.728 | 0.750 | 0.753 | 0.949 | — |
| Known-truth local maps, MERFISH (AP) | 0.345 | — | 0.001 | 0.202 | — | — | — | — | 0.383 | — |
| Known-truth local maps, MERFISH (IoU) | 0.197 | — | 0.000 | 0.148 | — | — | — | — | 0.210 | — |
| Exclusive markers on DLPFC maps (IoU) | **0.295** | — | 0.031 | 0.209 | — | — | — | — | 0.148 | — |
| Real DLPFC layer boundaries (IoU) | 0.014 | — | 0.019 | 0.007 | — | — | — | — | 0.007 | — |
| Reproducibility, serial sections (Jaccard) | 0.121 | 0.534 | 0.624 | 0.622 | 0.596 | 0.604 | 0.621 | 0.550 | — | — |
| Largest overlap with another method (Jaccard) | 0.00 | 0.67 | 0.95 | 0.95 | 0.62 | 0.89 | 0.93 | 0.67 | — | — |
| All-pairs statistic, 1 CPU thread (s) | 1.51 | 0.98 | — | — | — | 2.02 | 1.17 | — | — | — |
| All pairs, Apple M4 Max GPU (ms) | 60.6 | — | — | — | — | — | 48.6 | — | — | — |

**Supplementary Table S17.** Calibration under additional null settings. Percent of pairs rejected under additional null settings (α = 0.05 unless stated). 3,000 independent pairs per setting on the spot layouts of sections 151507, 151669 and 151673 (modified t-test: 900 pairs). J is one-step boundary J with the spectral sign-flip test, normal approximation; J MC uses 1,000 Monte Carlo sign flips. Pearson t is the ordinary two-sided t-test; Pearson MC uses the spectral sign-flip null with 1,000 Monte Carlo draws; modified t is the test of Clifford et al. and Dutilleul [9,10] with 13 distance classes; Lee is Lee’s L under the spectral null with the normal approximation. J adj. removes each gene’s library-size component in the gradient domain before the test (library-size settings only). Bold marks J within 2.5–7.5%.

| Null setting | J | J, α 0.01 | J, α 0.001 | J MC | Pearson t | Pearson MC | Modified t | Lee | J adj. |
|---|---|---|---|---|---|---|---|---|---|
| Matérn ν = 5/2, range 20 | **7.2** | 1.0 | 0.03 | 9.8 | 93.9 | 7.2 | 3.4 | 2.2 | — |
| Matérn ν = 5/2, range 40 | **6.2** | 0.7 | 0.00 | 13.1 | 95.4 | 8.6 | 4.4 | 1.2 | — |
| Matérn ν = ½, range 30 | **6.1** | 0.8 | 0.13 | **6.2** | 91.0 | 6.3 | 3.9 | 2.5 | — |
| 4 random domains | **6.4** | 2.6 | 0.83 | **6.6** | 92.3 | 8.4 | 2.4 | 2.0 | — |
| 16 random domains | **6.8** | 1.9 | 0.57 | **6.9** | 85.2 | 5.9 | 5.3 | 3.8 | — |
| 64 random domains | **6.3** | 1.5 | 0.27 | **6.3** | 69.7 | 5.2 | 7.3 | 4.7 | — |
| Shared library size only | 8.8 | 2.2 | 0.57 | 8.8 | 29.5 | 24.2 | 27.3 | 43.5 | **5.9** |
| Library size + field, range 3 | 8.2 | 2.5 | 0.47 | 8.2 | 24.3 | 13.3 | 12.9 | 12.3 | **5.8** |
| Library size + field, range 10 | 8.8 | 2.7 | 0.47 | 8.7 | 36.2 | 9.1 | 8.0 | 6.1 | **5.5** |

**Supplementary Table S18.**
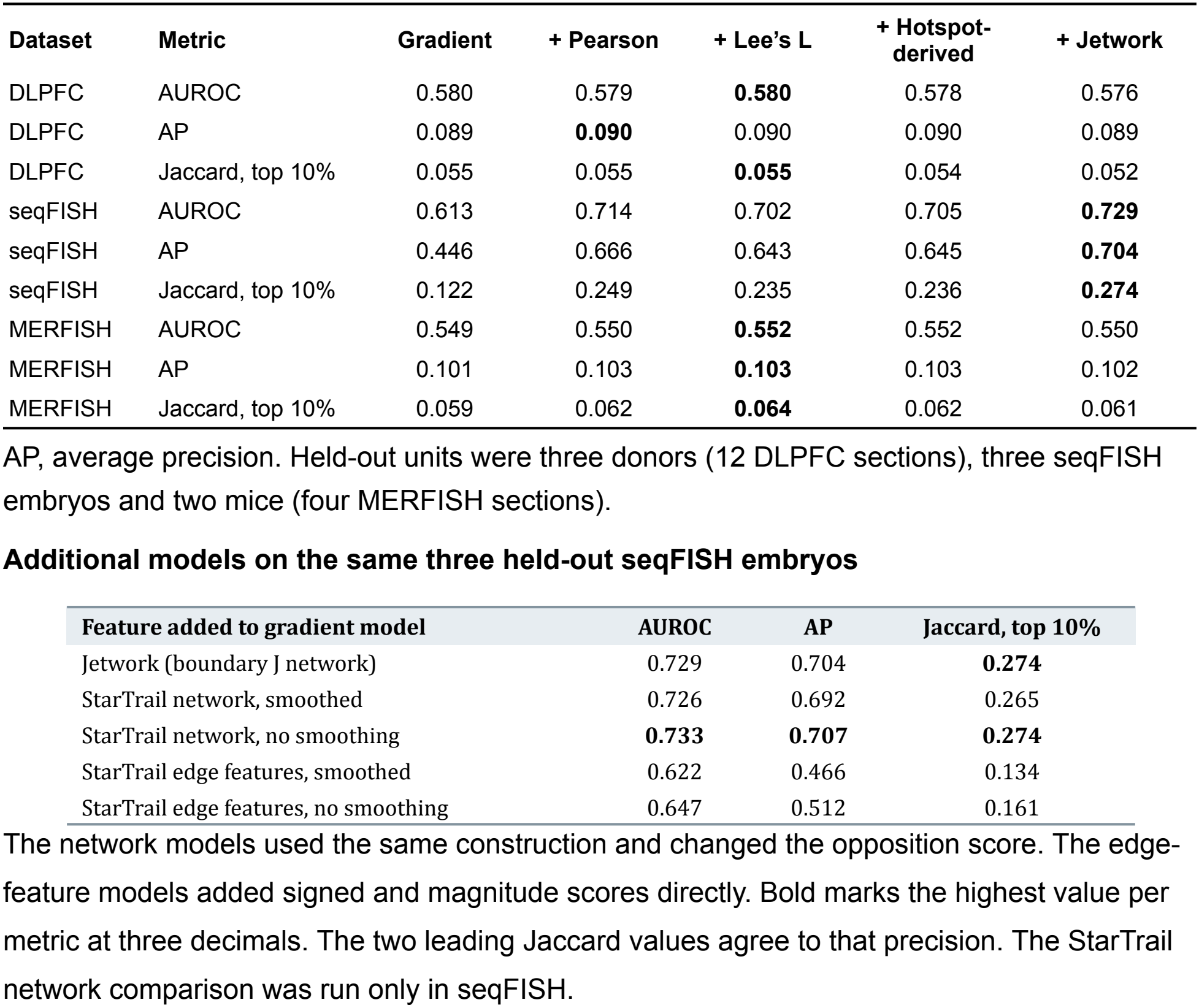
Held-out tissue-edge ranking with Jetwork. Specimen means for the expression-gradient model alone and with one added network score. Bold in the original panel marks its highest value per row, including ties at three decimals. The seqFISH comparison below reports additional models. AP, average precision. Held-out units were three donors (12 DLPFC sections), three seqFISH embryos and two mice (four MERFISH sections).

| **Dataset** | **Metric** | **Gradient** | **+ Pearson** | **+ Lee’s L** | **+ Hotspot-derived** | **+ Jetwork** |
|---|---|---|---|---|---|---|
| DLPFC | AUROC | 0.580 | 0.579 | **0.580** | 0.578 | 0.576 |
| DLPFC | AP | 0.089 | **0.090** | 0.090 | 0.090 | 0.089 |
| DLPFC | Jaccard, top 10% | 0.055 | 0.055 | **0.055** | 0.054 | 0.052 |
| seqFISH | AUROC | 0.613 | 0.714 | 0.702 | 0.705 | **0.729** |
| seqFISH | AP | 0.446 | 0.666 | 0.643 | 0.645 | **0.704** |
| seqFISH | Jaccard, top 10% | 0.122 | 0.249 | 0.235 | 0.236 | **0.274** |
| MERFISH | AUROC | 0.549 | 0.550 | **0.552** | 0.552 | 0.550 |
| MERFISH | AP | 0.101 | 0.103 | **0.103** | 0.103 | 0.102 |
| MERFISH | Jaccard, top 10% | 0.059 | 0.062 | **0.064** | 0.062 | 0.061 |
| **Additional models on the same three held-out seqFISH embryos** |  |  |  |  |  |  |
| **Feature added to gradient model** | **AUROC** | **AP** | **Jaccard, top 10%** |  |  |  |
| Jetwork (boundary J network) | 0.729 | 0.704 | **0.274** |  |  |  |
| StarTrail network, smoothed | 0.726 | 0.692 | 0.265 |  |  |  |
| StarTrail network, no smoothing | **0.733** | **0.707** | **0.274** |  |  |  |
| StarTrail edge features, smoothed | 0.622 | 0.466 | 0.134 |  |  |  |
| StarTrail edge features, no smoothing | 0.647 | 0.512 | 0.161 |  |  |  |

The network models used the same construction and changed the opposition score. The edge-feature models added signed and magnitude scores directly. Bold marks the highest value per metric at three decimals. The two leading Jaccard values agree to that precision. The StarTrail network comparison was run only in seqFISH.

**Fig S6.**
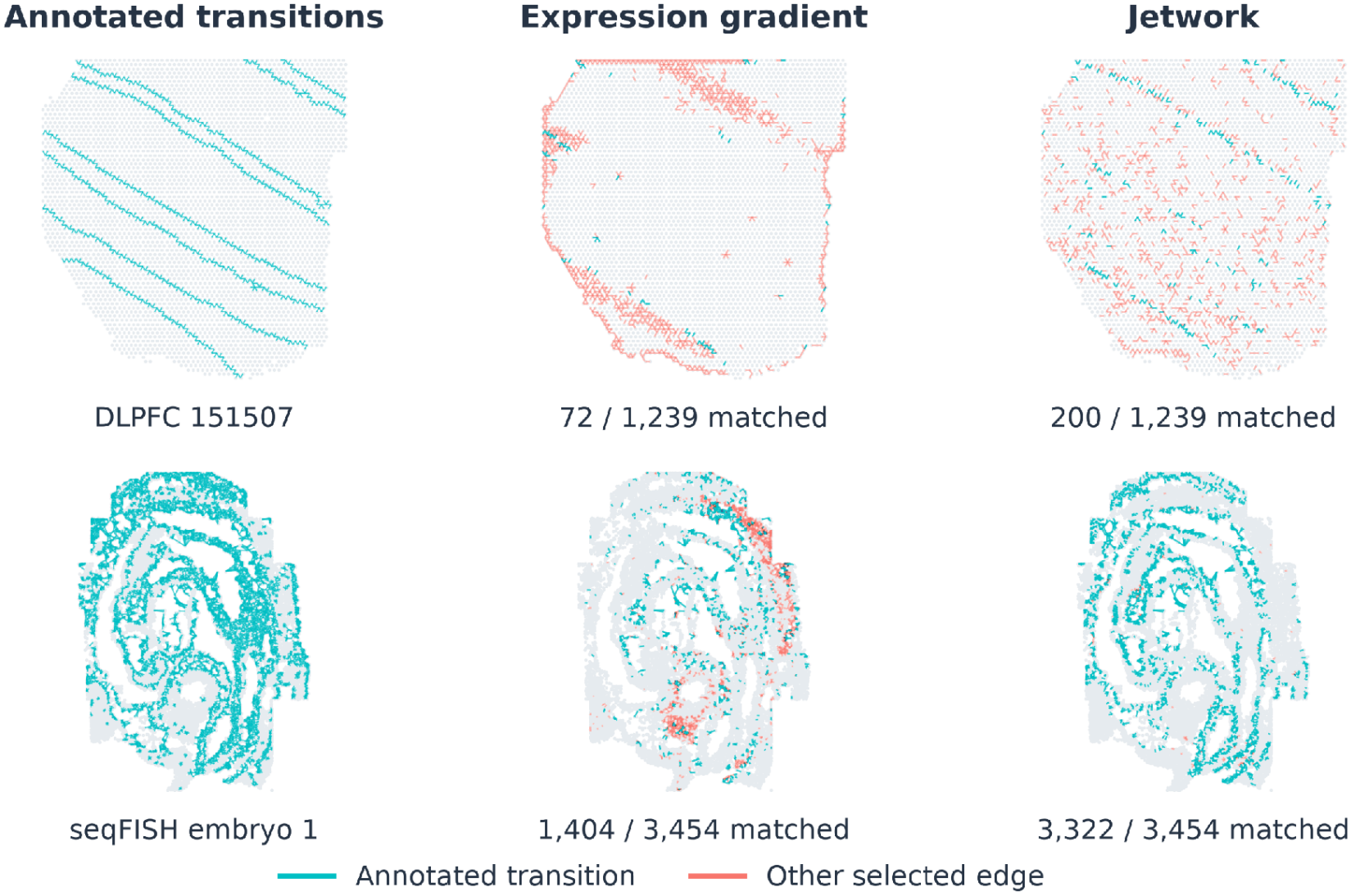
Held-out tissue-edge maps. Prediction panels show the top 10% of edges ranked by gradient or Jetwork alone. Teal marks annotated transitions and red any other selected edge. Counts give matches among selected edges. Table S18 compares the combined models.

**Supplementary Table S19.** Additional StarTrail comparisons. StarTrail was added after the benchmark protocol was fixed (Methods). J and comparator values repeat Figs 6 and 9 and Tables S12, S14 and S15 for reference. StarTrail entries give the pre-smoothed and unsmoothed versions; in panel B each entry gives the signed score and the gradient magnitude. No bold is used. “Highest” is the largest value among the methods in Table S12, S14 or S15 when it differs from the J entry. In panel A, pre-smoothed StarTrail top pairs overlapped those of J_4_, J_2_ and J_1_ by 0.121, 0.087 and 0.071, and those of every co-localization statistic by at most 0.004. In panel C, a finite-difference step of 0.8 times the median nearest-neighbor distance gave pre-smoothed seqFISH values of 0.115 and 0.053 (z; AP and Jaccard) and 0.765 and 0.244 (rate), and in panel D an embryo AUROC of 0.801. Not run: the StarTrail network in DLPFC and MERFISH (Table S18), panel A overlaps without pre-smoothing, and a model combining StarTrail with quadratic Hotspot for touching-but-distinct layers.

| **Task and metric** | **Reference** | **StarTrail, pre-smoothed** | **StarTrail, no pre-smoothing** |
|---|---|---|---|
| *A. Ranking without labels, DLPFC (Jaccard index of top-1% pairs; Fig 6)* |  |  |  |
| Reproducibility, sections 10 µm apart | J<sub>1</sub> 0.121; J<sub>4</sub> 0.175; SpatialDM R 0.624 | 0.351 | 0.275 |
| Reproducibility, sections 300 µm apart | J<sub>1</sub> 0.107; J<sub>4</sub> 0.113; co-localization 0.45–0.47 | 0.324 | 0.270 |
| Largest overlap with a co-localization statistic | J 0.00 | ≤ 0.004 | not run |
| Overlap with four-step J | — | 0.121 | not run |
| *B. Measured MERFISH near-interface ranking (signed / gradient magnitude; Table S12)* |  |  |  |
| Mouse 1, AP | Regularized J 0.155; highest 0.196 | 0.143 / 0.125 | 0.116 / 0.120 |
| Mouse 1, AUROC | Regularized J 0.581; highest 0.643 | 0.595 / 0.552 | 0.515 / 0.522 |
| Mouse 2, AP | Regularized J 0.118; highest 0.174 | 0.121 / 0.118 | 0.118 / 0.109 |
| Mouse 2, AUROC | Regularized J 0.557; highest 0.642 | 0.564 / 0.568 | 0.524 / 0.484 |
| *C. Observed anatomical contacts (mean over specimens; Fig 8 and Table S14)* |  |  |  |
| DLPFC, AP | Regional J 0.6146 | 0.279 | 0.296 |
| DLPFC, Jaccard | Regional J 0.3366 | 0.109 | 0.122 |
| seqFISH z, AP | Regional J 0.4124; highest 0.4137 | 0.116 | 0.122 |
| seqFISH z, Jaccard | Regional J 0.2783; highest 0.2844 | 0.052 | 0.065 |
| seqFISH rate, AP | Regional J 0.8357; highest 0.8403 | 0.767 | 0.805 |
| seqFISH rate, Jaccard | Regional J 0.2480 | 0.249 | 0.268 |
| MERFISH, AUROC | Regional J 0.5426; highest 0.5465 | 0.513 | 0.509 |
| MERFISH, AP | Regional J 0.1694; highest 0.1697 | 0.161 | 0.152 |
| MERFISH, Jaccard | Regional J 0.1095 | 0.117 | 0.095 |
| *D. Touching versus same-domain markers (mean within-specimen AUROC; Fig 9 and Table S15)* |  |  |  |
| Cortex | Boundary J<sub>4</sub> 0.786; highest 0.787 | 0.902 | 0.792 |
| Embryo | Boundary J<sub>4</sub> 0.775; highest 0.785 | 0.789 | 0.810 |

## References

1. Ståhl PL, Salmén F, Vickovic S, et al. Visualization and analysis of gene expression in tissue sections by spatial transcriptomics. Science. 2016;353:78–82. DOI 10.1126/science.aaf2403

2. Maynard KR, Collado-Torres L, Weber LM, et al. Transcriptome-scale spatial gene expression in the human dorsolateral prefrontal cortex. Nat Neurosci. 2021;24:425–436. 10.1038/s41593-020-00787-0

3. Lee SI. Developing a bivariate spatial association measure: an integration of Pearson’s r and Moran’s I. J Geogr Syst. 2001;3:369–385. 10.1007/s101090100064

4. Wartenberg D. Multivariate spatial correlation: a method for exploratory geographical analysis. Geogr Anal. 1985;17:263–283. 10.1111/j.1538-4632.1985.tb00849.x

5. Song JJ, Yoo J. Spatial_singlecell_DL. GitHub. 2021. 24 October notebook and 25 Octoberall-pairs implementation.

6. Miller BF, Bambah-Mukku D, Dulac C, Zhuang X, Fan J. Characterizing spatial gene expression heterogeneity in spatially resolved single-cell transcriptomic data with nonuniform cellular densities. Genome Res. 2021;31:1843–1855. 10.1101/gr.271288.120

7. Li Z, Wang T, Liu P, Huang Y. SpatialDM for rapid identification of spatially co-expressed ligand–receptor and revealing cell–cell communication patterns. Nat Commun. 2023;14:3995. 10.1038/s41467-023-39608-w

8. Dimitrov D, Schäfer PSL, Farr E, et al. LIANA+ provides an all-in-one framework for cell–cell communication inference. Nat Cell Biol. 2024;26:1613–1622. 10.1038/s41556-024-01469-w

9. Clifford P, Richardson S, Hémon D. Assessing the significance of the correlation between two spatial processes. Biometrics. 1989;45:123–134. 10.2307/2532039

10. Dutilleul P. Modifying the t test for assessing the correlation between two spatial processes. Biometrics. 1993;49:305–314. 10.2307/2532625

11. Alexander-Bloch AF, Shou H, Liu S, et al. On testing for spatial correspondence between maps of human brain structure and function. NeuroImage. 2018;178:540–551. 10.1016/j.neuroimage.2018.05.070

12. Burt JB, Helmer M, Shinn M, Anticevic A, Murray JD. Generative modeling of brain maps with spatial autocorrelation. NeuroImage. 2020;220:117038. 10.1016/j.neuroimage.2020.117038

13. Wagner HH, Dray S. Generating spatially constrained null models for irregularly spaced data using Moran spectral randomization methods. Methods Ecol Evol. 2015;6:1169–1178. 10.1111/2041-210X.12407

14. Zhao J, Shan X, Wang G, et al. Spatial co-expression and cell-cell communication inference from spatially resolved transcriptomics with CONCISE. bioRxiv. 2026. 10.64898/2026.06.22.733860

15. Rukhin AL, Vallejos R. Codispersion coefficients for spatial and temporal series. Stat Probab Lett. 2008;78:1290–1300. 10.1016/j.spl.2007.11.017

16. Sarwar A, Rue M, French L, Cross H, Choi S, Chen X, Gillis J. Cross-expression meta-analysis of mouse brain slices reveals coordinated gene expression across spatially adjacent cells. Genome Biol. 2025;26:373. 10.1186/s13059-025-03747-8

17. Lin LI. A concordance correlation coefficient to evaluate reproducibility. Biometrics. 1989;45:255–268. 10.2307/2532051

18. Bradley JV. Robustness? Br J Math Stat Psychol. 1978;31:144–152. 10.1111/j.2044-8317.1978.tb00581.x

19. Granger CWJ, Newbold P. Spurious regressions in econometrics. J Econom. 1974;2:111–120. 10.1016/0304-4076(74)90034-7

20. Lohoff T, Ghazanfar S, Missarova A, et al. Integration of spatial and single-cell transcriptomic data elucidates mouse organogenesis. Nat Biotechnol. 2022;40:74–85. 10.1038/s41587-021-01006-2

21. Oliveira MF, Romero JP, Chung M, et al. High-definition spatial transcriptomic profiling of immune cell populations in colorectal cancer. Nat Genet. 2025;57:1512–1523. 10.1038/s41588-025-02193-3

22. Zhang M, Pan X, Jung W, et al. Molecularly defined and spatially resolved cell atlas of the whole mouse brain. Nature. 2023;624:343–354. 10.1038/s41586-023-06808-9

23. Wolf FA, Angerer P, Theis FJ. SCANPY: large-scale single-cell gene expression data analysis. Genome Biol. 2018;19:15. 10.1186/s13059-017-1382-0

24. Palla G, Spitzer H, Klein M, et al. Squidpy: a scalable framework for spatial omics analysis. Nat Methods. 2022;19:171–178. 10.1038/s41592-021-01358-2

25. Hao Y, Stuart T, Kowalski MH, et al. Dictionary learning for integrative, multimodal and scalable single-cell analysis. Nat Biotechnol. 2024;42:293–304. 10.1038/s41587-023-01767-y

26. DeTomaso D, Yosef N. Hotspot identifies informative gene modules across modalities of single-cell genomics. Cell Syst. 2021;12:446–456. 10.1016/j.cels.2021.04.005

27. Dries R, Zhu Q, Dong R, et al. Giotto: a toolbox for integrative analysis and visualization of spatial expression data. Genome Biol. 2021;22:78. 10.1186/s13059-021-02286-2

28. Jaccard P. The distribution of the flora in the alpine zone. New Phytol. 1912;11:37–50. 10.1111/j.1469-8137.1912.tb05611.x

29. Kim K. Applying Deep Learning in Finding Spatial Gene Patterns. Laboratory presentation. Slides 9–11.

30. Song J. Spatial Bivariate Correlation. Laboratory presentation. Page 20.

31. Cheng B, Girshick R, Dollár P, Berg AC, Kirillov A. Boundary IoU. Proc CVPR. 2021:15334–15342. Proceedings

32. Cvetković D, Rowlinson P, Simić SK. Signless Laplacians of finite graphs. Linear Algebra Appl. 2007;423:155–171. Article

33. Zhang S, Saeki K, Haeno H. geneSCOPE: gene spatial co-occurrence of pairwise expression. Brief Bioinform. 2026;27:bbag302. 10.1093/bib/bbag302

34. Chen J, Xiong C, Sun Q, et al. Investigating spatial dynamics in spatial omics data with StarTrail. J Am Stat Assoc. Published online 2026. doi:10.1080/01621459.2026.2654225.

