## Supplementary Data S1: StarTrail and Jetwork code, settings and summary tables for "The juxtaposition index J maps where spatial expression domains meet, with a spectral test for every gene pair": amendment_1_zero_library_fallback.md

# Amendment 1
Timestamp (UTC): 2026-11-26T00:56:55+00:00
Made: during the 20-gene pilot, before any full run.

Reason: bug fix found in the 20-gene pilot, before any full run: fallback divided by library = 0 giving NaN (observation with no counts after smoothing); now value 0 = log1p(0). Added a finite-value assertion after normalisation. No method parameter changed.

Previous freeze: {"frozen_at_utc": "2026-11-26T00:21:49+00:00", "settings_sha256": "66b5762ef951ff465d8570342dd5e484d8681c52c2d34a27d9b02ce59168cd31", "run_startrail.R": "bcf3383a57805a4fb63690a774dc7166d1833d22004a57717e33e487a0e3cdf7"}
