## Supplementary Data S1: StarTrail and Jetwork code, settings and summary tables for "The juxtaposition index J maps where spatial expression domains meet, with a spectral test for every gene pair": amendment_2_simulated_scenes_fallback.md

# Amendment 2
Timestamp (UTC): 2026-11-26T01:03:03+00:00
Before the full run (step 5); pilot result files contain no performance scores.

Decided by the user before any StarTrail performance result was seen. sctransform::vst is unstable with 12-70 genes per scene and failed in some scenes of identical size, which would mix normalisations within a figure. Therefore ALL simulated scenes (DLPFC simulated: Fig 4, 5B; MERFISH simulated: Fig 5A) use the fallback normalisation (log1p(1e4*count/library) on the pre-smoothed counts, then per-gene z-score). SCTransform (vst v2 as installed) is kept for all measured data (DLPFC measured: Fig 5C, 6, 8, 9; seqFISH); any measured scene that falls back in the full run will be reported. No other parameter changed.
