## Supplementary Data S1: StarTrail and Jetwork code, settings and summary tables for "The juxtaposition index J maps where spatial expression domains meet, with a spectral test for every gene pair": amendment_3_posthoc_single_cell_step_variant.md

# Amendment 3 (POST HOC VARIANT, not a change to the frozen settings)
Timestamp (UTC): 2026-11-26T16:32:09+00:00
Made: after the frozen-rule scoring of all figures had been seen, but BEFORE any variant fit or variant score exists.

Reason (user request; diagnostic on frozen-rule outputs): the frozen finite-difference step 0.8 x min_sep (smallest positive nearest-neighbour distance of the scaled coordinates) is degenerate on irregular single-cell coordinates. MERFISH min_sep = 1.2e-5 of the scaled range (set by a near-duplicate pair), median |g|/SD(y) = 1,810 (DLPFC 8-10, seqFISH 18); gradients are heavy-tailed and the averaged cross-product is dominated by outliers.

Variant (labelled "StarTrail, step = 0.8 x median NN distance"): for MERFISH (simulated, Fig 5A) and seqFISH (measured) ONLY, finite_difference step = 0.8 x median nearest-neighbour distance of the min-max scaled coordinates of the scene. Everything else is identical: pre-smoothing, normalisation, fit_NNGP(coords, y, 10, 1), seeds, score definitions. DLPFC is not refitted (min_sep is regular there).
Implementation: startrail_run/run_startrail_variant.R (copy of run_startrail.R, only the step line differs); outputs in startrail_out_variant/; frozen outputs in startrail_out/ and startrail_settings.json are untouched.
Scope: refit and rescore Fig 5A (MERFISH simulated), Fig 5C seqFISH, Fig 8 seqFISH (C1, C2), Fig 9 seqFISH embryos, and the measured-MERFISH tables (S12/S14) when they are run. Both frozen-rule and variant results are reported; the variant is never substituted for the frozen result and is not a tuned choice (single value fixed here, no sweep).
