## Supplementary Data S1: StarTrail and Jetwork code, settings and summary tables for "The juxtaposition index J maps where spatial expression domains meet, with a spectral test for every gene pair": amendment_4_posthoc_no_presmoothing_variant.md

# Amendment 4 (POST HOC VARIANT, not a change to the frozen settings)
Timestamp (UTC): 2026-11-26T16:40:40+00:00
Made: after the frozen-rule results of all figures and the Fig 5B diagnostic had been seen, but BEFORE any output of this variant exists (no prep_nosmooth/ or startrail_out_nosmooth/ directory yet).

Reason (user request): pre-smoothing helps pair ranking but destroys edge localisation (3 pilot scenes, beta 2: edge IoU 0.234 unsmoothed vs 0.047 pre-smoothed, see diagnostics/fig5b_pilot_vs_full.csv). Reporting only the smoothed version would be selective in both directions, so the same pipeline is also run without pre-smoothing and reported next to the frozen version, whether it helps J or not.

Variant (labelled "StarTrail, no pre-smoothing"): identical to the frozen pipeline except that NO radius pre-smoothing is applied (the raw counts go straight to normalisation).
 - Normalisation as in the frozen pipeline: SCTransform v2 (Seurat 5.5.0 defaults, return.only.var.genes = FALSE, scale.data) for measured data (DLPFC measured, seqFISH), with the same whole-scene fallback if it errors or a requested gene is missing (reported); the log1p(1e4 * count / library) then per-gene z-score fallback for all simulated scenes (DLPFC simulated, MERFISH), as in Amendment 2.
 - Finite-difference step: 0.8 x min_sep for Visium DLPFC (measured and simulated); 0.8 x median nearest-neighbour distance of the scaled coordinates for MERFISH and seqFISH (the step rule of Amendment 3).
 - fit_NNGP(coords, y, 10, 1), seeds, gradient scaling and the pre-declared score definitions (pair: StarTrail; edge: StarTrail signed and StarTrail gradient magnitude) are unchanged.
Scope: all 18,677 genes of the full run (and the measured-MERFISH genes when that part runs). Implementation: startrail_run/run_startrail_nosmooth.R (copy of run_startrail.R; only the smoothing block and the step rule differ); prep in prep_nosmooth/, fits in startrail_out_nosmooth/. Frozen outputs, startrail_settings.json and the Amendment 3 variant are untouched. Single configuration, no sweep; reported as a separate column, never substituted for the frozen result.
