## Supplementary Data S1: StarTrail and Jetwork code, settings and summary tables for "The juxtaposition index J maps where spatial expression domains meet, with a spectral test for every gene pair": amendment_5_library_definition_simulated_scenes.md

# Amendment 5 (library definition clarified to match the input J receives; simulated scenes only)
Timestamp (UTC): 2026-11-27T15:51:05+00:00  (local: 2026-11-27 10:51:05 EST)
Made: after the Fig 5A diagnostic (diagnostics/fig5a_check/, tables 1-4) had been seen, but BEFORE any output of this amendment exists (no prep_a5_*/, startrail_out_a5_*/, export_a5/ directory yet).

Reason (user decision, 2026-11-27): the simulated-scene normalisation of Amendment 2 ("log1p(1e4 * count / library), then per-gene z-score") used as "library" the sum over the scene's simulated genes (12-70 genes). That is an implementation mismatch with the plan's intent: "library" was meant to be the real library used by the manuscript's scene generator, i.e. the same input J receives. The diagnostic showed that the 12-gene library removes most of the interface signal (Fig 5A, 3 MERFISH scenes: local-slope AP 0.263 without library normalisation vs 0.065 with the 12-gene library; the rebuilt input equals the fitted input, corr 1.0). This is a clarification of the library definition, not a new method choice.

Definition, simulated scenes only (DLPFC simulated A_*/B_*, MERFISH simulated F_*); measured data (DLPFC measured, seqFISH, measured MERFISH) are unaffected:
 - DLPFC simulated: lib = the real per-spot library of the section's real counts (counts.sum over genes of load_dlpfc(section), the "lib" of export_full.py b2/m2); value = log1p(1e4 * count / lib), as the manuscript's generator (x = log1p(1e4*y/lib)).
 - MERFISH simulated: lib = the oracle per-cell exposure of heldout_benchmark.count_scenes (exposure = exp(.30*N(0,1) + .20*sin(1.7*y))); value = log1p(count / exposure) exactly as in heldout_benchmark (no 1e4 factor, because that is the input J receives there). Reading note: the user's wording "log1p(1e4*count/lib_real)" is applied literally to DLPFC; for MERFISH the manuscript's own expression is used, so that the input is the one J receives.
 - Pre-smoothing as in each version: with pre-smoothing the counts AND the library (exposure) are smoothed with the same weights (radius mean, self included) and the value is log1p(scale * smoothed count / smoothed lib); without pre-smoothing the raw count and lib are used. Then per-gene z-score (sd 0 -> 1). A library of 0 gives value 0.
 - Everything else unchanged: finite-difference step per version (0.8 x min_sep for Visium DLPFC, 0.8 x median nearest-neighbour distance for MERFISH, as in Amendments 3/4), fit_NNGP(coords, y, 10, 1), seeds, gradient scaling, pre-declared scores, pre-smoothing radii.
Versions refitted: (a) pre-smoothed, (b) no pre-smoothing. Frozen settings (startrail_settings.json, SHA-256 1fab8de0...afd727) untouched.

Status of earlier outputs: ALL existing simulated-scene StarTrail results (frozen, step variant, no pre-smoothing; startrail_out*/, results/startrail_rows*/, rows of summary_table.csv for Fig 4 simulated, Fig 5A, Fig 5B) are marked SUPERSEDED by Amendment 5 once its results exist. They are kept, not deleted, and stay reproducible; they are not to be presented as the StarTrail result for simulated scenes after the Amendment 5 refit.
Plan: Step 1 pilot (M2/B_ sections 151507, 151669, 151673 beta 2 rep 0; the 3 MERFISH scenes of the Fig 5A check, both versions) -> show; Step 2 full refit of all simulated genes only after the user's go-ahead.
Implementation (new files only): startrail_run/run_startrail_a5.R, export_a5/ (symlinks to the original exports + lib_real.csv), prep_a5_smooth/, prep_a5_nosmooth/, startrail_out_a5_smooth/, startrail_out_a5_nosmooth/.
