## Supplementary Data S1: StarTrail and Jetwork code, settings and summary tables for "The juxtaposition index J maps where spatial expression domains meet, with a spectral test for every gene pair": AMENDMENT_TIMELINE.md

# Amendment timeline (read-only evidence for the Methods statement on the order of the protocol changes)

Times are US Eastern (EST, UTC-5). 'stated' = the time written inside the amendment file; 'file mtime' = modification time of the file as copied with `cp -p`.
Result files: creation time = file birth time (`stat %W`), taken in the original working tree by `checks/amendment_times.py` (`amendment_times.csv`); the mtime of the first result file is identical in every row below.

## 1. The amendment files

| amendment | file | stated in file | file mtime | mtime - stated (min) | sha256 |
|---|---|---|---|---|---|
| A1 | `amendment_1_zero_library_fallback.md` | 2026-11-25 19:56:55 | 2026-11-25 20:03:03 | 6.1 | `1d6a0a78edc950b20185e12b45b960930cc7691d1843f6ed53225f9cddc852ba` |
| A2 | `amendment_2_simulated_scenes_fallback.md` | 2026-11-25 20:03:03 | 2026-11-25 20:03:03 | 0.0 | `cd57cb84607fce7c621871de108e390311f95291f7319712b9faf53f5bb3eaee` |
| A3 | `amendment_3_posthoc_single_cell_step_variant.md` | 2026-11-26 11:32:09 | 2026-11-26 11:32:09 | 0.0 | `c942007eaf283f2e2d969fc111c4683dcb7d3675fce73be001a9f4d549ec8a50` |
| A4 | `amendment_4_posthoc_no_presmoothing_variant.md` | 2026-11-26 11:40:40 | 2026-11-26 11:40:40 | 0.0 | `8994bf9504dd61fa6e58a20914373db94ab32b3dbebf5a4c67900317b737bc65` |
| A5 | `amendment_5_library_definition_simulated_scenes.md` | 2026-11-27 10:51:05 | 2026-11-27 10:51:05 | 0.0 | `e3ea1c9b86556e8e90a156d5714bfa30af82f826988c2fb7e20322df9b19fff0` |

Note: the mtime of A1 is 6.1 min later than the time stated in the file and equal to the mtime of A2 (both 2026-11-25 20:03:03). The files were not edited; this is recorded as found.

## 2. Result files against the amendment time
'min after amendment' = (first result file created) - (amendment time); positive means the result came after the amendment. `files before` = number of result files whose birth time is earlier than the amendment time.

| result set | judged against | files | first created | last modified | min after amendment | files before |
|---|---|---|---|---|---|---|
| frozen: pilot fits (out_pilot, out_pilot_fix, out_test3) | A1 | 47 | 2026-11-25 19:27:43 | 2026-11-25 19:56:21 | -29.2 | 47 |
| frozen: pilot fits (out_pilot, out_pilot_fix, out_test3) | A2 | 47 | 2026-11-25 19:27:43 | 2026-11-25 19:56:21 | -35.3 | 47 |
| frozen: full-run fits (startrail_out) | A1 | 19077 | 2026-11-25 20:09:00 | 2026-11-26 06:51:13 | +12.1 | 0 |
| frozen: full-run fits (startrail_out) | A2 | 19077 | 2026-11-25 20:09:00 | 2026-11-26 06:51:13 | +6.0 | 0 |
| frozen: full-run score rows (results/startrail_rows) | A1 | 27 | 2026-11-26 11:18:48 | 2026-11-26 11:34:54 | +921.9 | 0 |
| frozen: full-run score rows (results/startrail_rows) | A2 | 27 | 2026-11-26 11:18:48 | 2026-11-26 11:34:54 | +915.8 | 0 |
| A3 variant: fits (startrail_out_variant) | A3 | 1163 | 2026-11-26 11:38:04 | 2026-11-26 12:33:31 | +5.9 | 0 |
| A3 variant: score rows (results/startrail_rows_variant) | A3 | 6 | 2026-11-26 12:34:43 | 2026-11-26 12:35:01 | +62.6 | 0 |
| A4 variant: prep (prep_nosmooth, prep_s18_nosmooth) | A4 | 1032 | 2026-11-26 12:34:01 | 2026-11-28 22:52:02 | +53.4 | 0 |
| A4 variant: fits (startrail_out_nosmooth, startrail_out_s18_nosmooth) | A4 | 20215 | 2026-11-26 12:44:12 | 2026-11-29 12:38:15 | +63.5 | 0 |
| A4 variant: score rows (results/startrail_rows_nosmooth) | A4 | 14 | 2026-11-27 07:10:43 | 2026-11-27 07:19:07 | +1170.0 | 0 |
| A4 variant: measured MERFISH (merfish_meas/out_nosmooth_step, results_nosmooth_step) | A4 | 661 | 2026-11-27 12:16:40 | 2026-11-27 14:49:38 | +1476.0 | 0 |
| A5: prep (prep_a5_smooth, prep_a5_nosmooth) | A5 | 1896 | 2026-11-27 10:53:15 | 2026-11-27 14:33:38 | +2.2 | 0 |
| A5: exports (export_a5) | A5 | 632 | 2026-11-27 10:51:30 | 2026-11-27 14:27:22 | +0.4 | 0 |
| A5: fits (startrail_out_a5_smooth, startrail_out_a5_nosmooth) | A5 | 29424 | 2026-11-27 10:57:47 | 2026-11-29 02:38:31 | +6.7 | 0 |
| A5: score rows (results/startrail_rows_a5_smooth, _a5_nosmooth) | A5 | 6 | 2026-11-29 02:40:10 | 2026-11-29 02:43:23 | +2389.1 | 0 |
| superseded tables (results/summary_table_pre_a5.csv, summary_table_superseded_fallback.csv) | A5 | 2 | 2026-11-29 02:44:22 | 2026-11-29 02:44:22 | +2393.3 | 0 |

## 3. Against the frozen results (two reference points)

Positive = the amendment is later than the frozen result. 'Before frozen results' is expected for A1/A2 (technical changes before the full run) and, by design, not for A3-A5 (post hoc variants).

| amendment | first full-run fit (startrail_out) | first frozen StarTrail score rows (results/startrail_rows) | last frozen StarTrail score rows (fig7_pairing_time etc.) |
|---|---|---|---|
| A1 | -12.1 min | -921.9 min | -925.4 min |
| A2 | -6.0 min | -915.8 min | -919.2 min |
| A3 | +923.1 min | +13.3 min | +9.9 min |
| A4 | +931.7 min | +21.9 min | +18.4 min |
| A5 | +2322.1 min | +1412.3 min | +1408.8 min |

## 4. Variant results against the variant's own amendment (see table in section 2)
* No result file of the A3, A4 or A5 variant (prep, exports, fits, score rows, measured-MERFISH outputs) is older than its amendment: all 'files before' counts are 0. The first variant file appears 0.4 min (A5 `export_a5`), 5.9 min (A3 fits), 53 min (A4 prep) after the amendment.
* The 47 pilot fit files (`out_pilot*`, `out_test3`; 19:27-19:56 on 2026-11-25) are older than A1 and A2; A1 states it was made during the pilot, and A2 states the pilot files contain no performance scores. The first file of the full run (20:09:00) is 12.1 min after A1 and 6.0 min after A2.
* Not an ordering problem, but recorded: the A3 variant fits had already started (11:38:04) when A4 was written (11:40:40); both are later than all frozen StarTrail score rows (last 11:22:16).
* Files in `results/startrail_rows/` modified after A3 (11:32:42-11:34:54): `j4_b2_*.csv`, `j4_b2.csv.gz`, i.e. re-derived **J4** rows for Fig 4 (existing method), not StarTrail scores.
* A1 and the freeze: `startrail_settings.json` records `frozen_at_utc` 2026-11-26T01:03:03+00:00 (= 2026-11-25 20:03:03 EST, equal to the stated time of A2) and the sha256 of A1 and A2, which match the files in this folder.
* **No amendment is later than the results it is supposed to precede.** The two items to be aware of are the A1 file mtime (6.1 min after its stated time, equal to A2's mtime) and the pilot files that predate A1/A2, both as described above.
