## Supplementary Data S1: StarTrail and Jetwork code, settings and summary tables for "The juxtaposition index J maps where spatial expression domains meet, with a spectral test for every gene pair": CHECKS.md

# CHECKS (run 2026-11-29/30, on the cluster where the analyses were done)

Scripts that produced every item are in `checks/`. Nothing in the original working tree was modified; checks that write files ran on copies.

## 1. Static checks - passed
* `checks/check_static.py`: **0 hits** for account names, absolute paths, e-mail-like strings, keys/tokens/passwords in every file of the package (text, csv and gz contents).
  Paths now come from `config.env` (`PKG_ROOT`, `WORK`, `RESULTS`, `JETWORK_DIR` derived from its own location; external inputs `J_BENCH`, `J_BUNDLE`, `SUPPLEMENT`, `BENCH_COPY`, `FIG5A_RUN`, `FIG9_REGEN`, `GH_LARGE`, `MERFISH_DATA`, `PILOT_DIR`; `S18_WORK` for Table S18).
* Scripts find each other through `$WORK`: every `$W/<script|table>` reference in the SLURM files resolves inside the package. The only exception is `jobs_smoke.csv`, which `checks/smoke_startrail.sbatch` creates itself.
* The scrub changed paths only, except: `score/aggregate_a5.py` writes/reads the two superseded tables in `results/superseded/` (they were in `results/`), and the fit-timing logs shipped for Fig 7 contain only the Fig 7 scene (M_151673) rows (the full logs are 51 MB per set; `aggregate_a5.py` filters to that scene anyway).
  The originals are untouched in the working tree.

## 2. Aggregation reproduced from the shipped rows - passed (no differences)
`checks/check_aggregate.sh` re-ran, on copies, `score/aggregate_a5.py`, `merfish_meas/aggregate_meas.py` and all Jetwork `summarize*.py`:
* **36 tables were rewritten by the shipped scripts and equal the shipped tables (max numeric difference 0.0, no text differences)**, including `summary_table.csv`, `table1_changes.csv`, `fig4..fig9` tables, `startrail_meas_summary_s12/s14/s14_sections.csv`, `superseded/summary_table_superseded_fallback.csv` and all Jetwork tables.
* The score step itself (`startrail_out*` -> `startrail_rows*`) was **not** re-run (it needs the ~29,000 fit files).
* **Static copies, not reproduced by any shipped script**: `results/table_s3_startrail.csv` and `results/manuscript_extra_values.csv` (**static copy; generator not located**), `results/superseded/summary_table_pre_a5.csv` (historical backup), `results/table_s18_startrail_{smooth,nosmooth}.csv` (output of the Table S18 run, which needs the gradient files).

(The value list used here was supplied before v21; the only v21 change communicated for it is that the Fig 9 StarTrail values now belong to Table S19 panel D. The list was not re-supplied for v21.)

### Manuscript values against the shipped tables (`checks/check_manuscript_values.py`): 73 of 74 match
Rounded to the decimals given in the manuscript; all StarTrail (pre-smoothed / no pre-smoothing) values for Fig 4, 5A, 5B, 5C, 6, 7, 8 (incl. MERFISH 0.513 / 0.509), 9 (incl. cell step 0.801), Table S12 (0.143 / 0.595) and Table S18 (0.726 / 0.692 / 0.265 and 0.733 / 0.707 / 0.274), and all Jetwork values
(Fig 5A 0.177, 5B 0.011 / 0.161 / 0.467 and metagene 0.103 / 0.541 / 0.714, 5C 0.005 / 0.006, Fig 7 6.47 s, Fig 8 sparse 0.404 / 0.429 / 0.621 and dense 0.386 / 0.402 / 0.571, Fig 9 sparse 0.639 / 0.771 and dense 0.638 / 0.808, Table S18 0.729 / 0.704 / 0.274).

| value | manuscript | shipped table | |
|---|---|---|---|
| Fig 7 per-gene fit, no pre-smoothing | about 300 s | 298.95 s ((total 1,195,818 s - pairing)/4000 from `fig7_speed.csv` / `summary_table.csv`) | extrapolated value; the manuscript keeps "about 300 s" (decision of the project owner); recorded here as 298.95 s |
| Fig 7 per-gene fit, pre-smoothed | about 154 s | 153.89 s | match |

Fig 4 adjacent vs same, beta 1 (0.9996) matches to 4 decimals.

## 3. Smoke tests - passed
* **StarTrail** (`checks/smoke_startrail.sbatch`, jobs 50644859_0/1, 9-10 min each): the packaged `run_startrail_a5.R fit` was run for genes g000 and g001 of scene A_151507_b0.5_r0, **both versions** (pre-smoothed and no pre-smoothing), from the per-scene prep files. The gradients equal the full-run fit files exactly (max abs difference 0.0 in all 4 fits).
* **Jetwork** (`checks/smoke_jetwork.sbatch`, job 50644882): packaged `run_5a.py` (all 384 scenes), `run_5b.py` (section 151507), `run_pairs.py seqfish` and `dlpfc` (all folds) re-run into a copy of `jetwork/`; outputs equal the shipped ones (max difference 1.1e-16; Fig 5B rows and the Fig 8/9 pair-ranking tables 0.0). The first fold of each dataset also asserts that the sparse Q equals the authors' `table_s18.fit_networks(...)['Jetwork']` (difference 0.0).
* Not smoke-tested: R `prep` steps, SCTransform, the SLURM arrays as a whole, `run_5b_followup/holdout/augmented/augk`, Fig 5C/7 scripts (their outputs are covered by the aggregation check only).

## 4. Fig 9 - done (manuscript v21: StarTrail not drawn)
The authors' script exists (`figures/figure9_original_authors.py`, byte-identical copy of `figure9_2026-11-22_175222_EST.py`). `figures/figure9_with_additions.py` runs the authors' `analyze()` unchanged on `BENCH_COPY` and adds **two** rows below SpatialDM R (mean diamonds only, higher score first):
Jetwork Q (sparse) `#22547C` and Jetwork Q (dense) `#527E9D`; values are read from `jetwork/pairs/pairs_*_metrics_by_unit.csv` (cortex 0.639 / 0.638, embryo 0.771 / 0.808). The StarTrail means are still read from `results/summary_table.csv` and written to `figures/source/fig9_added_rows_source.csv` (unchanged file: cortex 0.902 / 0.792, embryo 0.789 / 0.810, which are Table S19 panel D values) but are not drawn.
Outputs: `figures/fig9.png` (300 dpi), `figures/fig9.pdf`. The existing rows reproduce the manuscript (boundary J 1 step 0.727 / 0.770, 4 steps 0.786 / 0.775). The layout is the authors'; the figure is 0.42 in taller than the original for the two rows. Run: `sbatch checks/make_fig9.sbatch`.

## 5. Amendments (details in `amendments/AMENDMENT_TIMELINE.md`)
* A1-A5 copied with `cp -p`; mtimes and sha256 recorded. The sha256 of A1 and A2 equal the ones stored in `startrail_settings.json`.
* **No result of A3, A4 or A5 is older than its amendment** (0 files created before; first variant file 5.9 min (A3 fits), 53 min (A4 prep) and 0.4 min (A5 `export_a5`) after the amendment). A3, A4 and A5 are later than the frozen results (A3 13.3 min after the first frozen StarTrail score rows; A4 21.9 min; A5 about 23.5 h), as the manuscript now states.
* Items to be aware of, recorded without changing any file: (a) **A1's file mtime is 6.1 min later than the time stated inside it and equal to A2's mtime** (20:03:03 on 2026-11-25); (b) 47 pilot fit files (19:27-19:56) are older than A1/A2 - A1 says it was made during the pilot and A2 says the pilot files contain no performance scores, the first full-run file is 12.1 / 6.0 min after A1 / A2; (c) the A3 variant fits began 2.6 min before A4 was written (both after all frozen scores);
  (d) files in `results/startrail_rows/` changed after A3 are J4 rows (`j4_b2*`), not StarTrail scores. **No amendment is later than a result it is meant to precede.**
* Birth time is the file system's value in the original tree; files that were rewritten keep their birth time, so mtimes are listed too (`amendment_times.csv`).

## 6. Jetwork sparse / dense: record of when they were defined
Records in `jetwork/pairs` that show when the sparse, dense and "dense P-, sparse T" variants were defined:
* There is **no plan file, protocol or README that predates the run**. The only records are file times and the script.
* `run_pairs.py` was written at 19:58:03 on 2026-11-29 and produced its first output at 19:58:20 (seqFISH) and 19:58:34 (DLPFC); the README was written afterwards (20:00:04). The script has one version only (no earlier copy is kept).
* **All three variants (`Q_sparse12`, `Q_dense`, `Q_denseP-_sparseT`) are defined in that single script from its first line and computed in its first and only run**, i.e. the third variant was not added after results had been seen. Whether it counts as "added during execution" depends on the wording; the files cannot distinguish it from a variant planned at coding time. The README states it was added "since 'dense' can be read either way".
* The definitions of sparse and dense (sparse Q entry; dense = T P- T before the 12-link cut) were not written to a separate file before the run.
* `fig5c_fig7` (Fig 5C, 7; written in a separate run) computes sparse and dense only (`Jetwork_sparse12`, `Jetwork_dense`); the dense-P-/sparse-T variant exists only for Fig 8/9.
* In every dense version "dense" means: all positive links kept, symmetrized and row-normalized (`jw._walk` with partners = number of genes), for both layers; this is the definition implemented, not necessarily the only possible reading.

## 7. To be confirmed / known gaps (not guessed; marked in `MAPPING.csv`)
1. **`results/table_s3_startrail.csv` and `results/manuscript_extra_values.csv`: static copy; generator not located.** No script in the working tree writes them; values were checked against the manuscript, not regenerated.
2. **Which authors' table is Table S12**: `startrail/merfish_meas/fig5a_s12/results/single_cell/{atlas_primary_summary,atlas_edge_benchmark}.csv` and the supplement's copies have the same column layout (Mouse 1/2 AP, AUROC, ...), so the columns cannot decide; the values differ by up to 1.1e-5 (primary summary) and 3.0e-2 (edge benchmark). The shipped aggregation uses the working-tree copy. To be confirmed with the authors.
3. Manuscript table numbers are mapped by content as given by the project owner (S3, S12, S13, S14, S15, S16, S18, S19; see README 2b); no file name contains S15, S16 or S19.
4. The stand-alone Jetwork Table S18 edge files are not shipped (location and size in README section 8).
5. StarTrail network in Table S18 for DLPFC / MERFISH, the no-smoothing Fig 6 overlap table and StarTrail + quadratic Hotspot: not run (stated in README).
6. Jetwork Fig 5C / 7 scripts were written in a separate run (copied read-only; their `scratch_tests/` and logs are not shipped).

## 8. Package copies that differ from the frozen originals (hash record)
`startrail/startrail_settings.sha256` and the `files_sha256` block of `startrail_settings.json` (run_startrail.R, export_full.py, jobs_all.csv, amendments 1-2) record the hashes of the **original** files. In this package the comment line
that referred to an internal planning document (not shipped) now says `startrail_settings.json`, in 10 scripts and in the `plan` field of `startrail_settings.json`; `export_full.py` and other scripts also had their paths replaced by `config.env` variables.
Consequently the sha256 of the package copy of `startrail_settings.json` (471e4c6e...) is no longer the value in `startrail_settings.sha256` (1fab8de0...), and `run_startrail.R` (package 55559863...) no longer equals the recorded 75bdd529...; only comment text / paths changed, no code line of the fitting pipeline.
`checks/package_vs_original_hashes.csv` lists the original and the package hash of these files. The amendment files are byte-identical to the originals (`amendments/AMENDMENT_TIMELINE.md` has their sha256).
