## Supplementary Data S1: StarTrail and Jetwork code, settings and summary tables for "The juxtaposition index J maps where spatial expression domains meet, with a spectral test for every gene pair": amendment_times.py

```
"""Amendment time stamps vs creation times of result files (read-only; run in the ORIGINAL working tree, not in the package).
usage: ORIG_WORK=/path/to/original/WORK python3 amendment_times.py <amendments_dir> > amendment_times.csv
Creation time = file birth time (stat %W) ; mtime is shown as well because a rewritten file keeps its birth time."""
import os, sys, subprocess, hashlib, re, datetime as dt
import pandas as pd
W = os.environ["ORIG_WORK"]; AM = sys.argv[1]
U = dt.timezone.utc
def ts(s): return dt.datetime.fromisoformat(s).timestamp()
AMEND = {  # id: (file, time stated in the file, UTC)
 "A1": ("amendment_1_zero_library_fallback.md", "2026-11-26T00:56:55+00:00"),
 "A2": ("amendment_2_simulated_scenes_fallback.md", "2026-11-26T01:03:03+00:00"),
 "A3": ("amendment_3_posthoc_single_cell_step_variant.md", "2026-11-26T16:32:09+00:00"),
 "A4": ("amendment_4_posthoc_no_presmoothing_variant.md", "2026-11-26T16:40:40+00:00"),
 "A5": ("amendment_5_library_definition_simulated_scenes.md", "2026-11-27T15:51:05+00:00")}
# result sets: directories (relative to ORIG_WORK) whose files exist because of / after each amendment
SETS = {
 "frozen: pilot fits (out_pilot, out_pilot_fix, out_test3)": ["out_pilot", "out_pilot_fix", "out_test3"],
 "frozen: full-run fits (startrail_out)": ["startrail_out"],
 "frozen: full-run score rows (results/startrail_rows)": ["results/startrail_rows"],
 "A3 variant: fits (startrail_out_variant)": ["startrail_out_variant"],
 "A3 variant: score rows (results/startrail_rows_variant)": ["results/startrail_rows_variant"],
 "A4 variant: prep (prep_nosmooth, prep_s18_nosmooth)": ["prep_nosmooth", "prep_s18_nosmooth"],
 "A4 variant: fits (startrail_out_nosmooth, startrail_out_s18_nosmooth)": ["startrail_out_nosmooth", "startrail_out_s18_nosmooth"],
 "A4 variant: score rows (results/startrail_rows_nosmooth)": ["results/startrail_rows_nosmooth"],
 "A4 variant: measured MERFISH (merfish_meas/out_nosmooth_step, results_nosmooth_step)": ["merfish_meas/out_nosmooth_step", "merfish_meas/results_nosmooth_step"],
 "A5: prep (prep_a5_smooth, prep_a5_nosmooth)": ["prep_a5_smooth", "prep_a5_nosmooth"],
 "A5: exports (export_a5)": ["export_a5"],
 "A5: fits (startrail_out_a5_smooth, startrail_out_a5_nosmooth)": ["startrail_out_a5_smooth", "startrail_out_a5_nosmooth"],
 "A5: score rows (results/startrail_rows_a5_smooth, _a5_nosmooth)": ["results/startrail_rows_a5_smooth", "results/startrail_rows_a5_nosmooth"],
 "superseded tables (results/summary_table_pre_a5.csv, summary_table_superseded_fallback.csv)": ["results/summary_table_pre_a5.csv", "results/summary_table_superseded_fallback.csv"],
}
APPLIES = {  # which amendment each set is judged against, and the 'frozen' reference
 "frozen: pilot fits (out_pilot, out_pilot_fix, out_test3)": ["A1", "A2"], "frozen: full-run fits (startrail_out)": ["A1", "A2"],
 "frozen: full-run score rows (results/startrail_rows)": ["A1", "A2"],
 "A3 variant: fits (startrail_out_variant)": ["A3"], "A3 variant: score rows (results/startrail_rows_variant)": ["A3"],
 "A4 variant: prep (prep_nosmooth, prep_s18_nosmooth)": ["A4"], "A4 variant: fits (startrail_out_nosmooth, startrail_out_s18_nosmooth)": ["A4"],
 "A4 variant: score rows (results/startrail_rows_nosmooth)": ["A4"],
 "A4 variant: measured MERFISH (merfish_meas/out_nosmooth_step, results_nosmooth_step)": ["A4"],
 "A5: prep (prep_a5_smooth, prep_a5_nosmooth)": ["A5"], "A5: exports (export_a5)": ["A5"],
 "A5: fits (startrail_out_a5_smooth, startrail_out_a5_nosmooth)": ["A5"], "A5: score rows (results/startrail_rows_a5_smooth, _a5_nosmooth)": ["A5"],
 "superseded tables (results/summary_table_pre_a5.csv, summary_table_superseded_fallback.csv)": ["A5"]}
def scan(paths):
    b, m = [], []
    for p in paths:
        full = os.path.join(W, p)
        if not os.path.exists(full): continue
        out = subprocess.run(f"find '{full}' -type f -print0 | xargs -0 -r stat -c '%W %Y'", shell=True, capture_output=True, text=True).stdout.split("\n")
        for l in out:
            if l.strip():
                x, y = l.split(); b.append(float(x)); m.append(float(y))
    return b, m
f = lambda t: dt.datetime.fromtimestamp(t, tz=dt.timezone(dt.timedelta(hours=-5))).strftime("%Y-%m-%d %H:%M:%S EST") if t == t else ""
rows = []
for k, (fn, stated) in AMEND.items():
    p = os.path.join(AM, fn); st = os.stat(p)
    rows.append(dict(kind="amendment", item=k, file=fn, stated_in_file_EST=f(ts(stated)), file_mtime_EST=f(st.st_mtime),
                     mtime_minus_stated_min=round((st.st_mtime - ts(stated)) / 60, 1), sha256=hashlib.sha256(open(p, "rb").read()).hexdigest()))
for name, paths in SETS.items():
    b, m = scan(paths)
    if not b: rows.append(dict(kind="results", item=name, n_files=0)); continue
    for a in APPLIES[name]:
        t = ts(AMEND[a][1]); first = [min(x, y) for x, y in zip(b, m)]
        rows.append(dict(kind="results", item=name, vs_amendment=a, n_files=len(b), earliest_birth_EST=f(min(b)), earliest_mtime_EST=f(min(m)), latest_mtime_EST=f(max(m)),
                         files_created_before_amendment_birth=int(sum(x < t for x in b)), files_older_than_amendment_by_mtime=int(sum(x < t for x in m)),
                         first_result_minus_amendment_min=round((min(b) - t) / 60, 1)))
pd.DataFrame(rows).to_csv(sys.stdout, index=False)
```
