## Supplementary Data S1: StarTrail and Jetwork code, settings and summary tables for "The juxtaposition index J maps where spatial expression domains meet, with a spectral test for every gene pair": check_aggregate.sh

```
#!/bin/bash
#SBATCH --job-name=pkg_aggchk
#SBATCH --partition=batch
#SBATCH --ntasks=1
#SBATCH --cpus-per-task=1
#SBATCH --mem=16G
#SBATCH --time=00:30:00
#SBATCH --output=logs/pkg_aggchk_%j.out
# Re-runs the score -> summary step (StarTrail: aggregate_a5.py, aggregate_meas.py; Jetwork: all summarize*.py) on COPIES of
# results/, startrail/ and jetwork/ (so the package itself is not touched) and compares with the shipped tables.
# usage: source config.env; export CHK_DIR=/path/to/tmp_dir; sbatch checks/check_aggregate.sh   (J_BENCH and GH_LARGE must be set)
set -e
: "${PKG_ROOT:?source config.env first}"; : "${CHK_DIR:?set CHK_DIR}"
rm -rf "$CHK_DIR"; mkdir -p "$CHK_DIR"
cp -rp "$PKG_ROOT/results" "$CHK_DIR/results"; cp -rp "$PKG_ROOT/startrail" "$CHK_DIR/startrail"; cp -rp "$PKG_ROOT/jetwork" "$CHK_DIR/jetwork"
sleep 2; touch "$CHK_DIR/.stamp"; sleep 2
export RESULTS="$CHK_DIR/results" WORK="$CHK_DIR/startrail" JETWORK_DIR="$CHK_DIR/jetwork"
source "$WORK/env_py.sh"
export PYTHONDONTWRITEBYTECODE=1 OMP_NUM_THREADS=1
echo "== StarTrail aggregate_a5.py"; (cd "$WORK" && python3.11 score/aggregate_a5.py > "$CHK_DIR/aggregate_a5.log" 2>&1) && echo ok || { tail -20 "$CHK_DIR/aggregate_a5.log"; exit 1; }
echo "== merfish aggregate_meas.py"; (cd "$WORK/merfish_meas" && python3.11 aggregate_meas.py > "$CHK_DIR/aggregate_meas.log" 2>&1) && echo ok || { tail -20 "$CHK_DIR/aggregate_meas.log"; exit 1; }
for d in pairwise; do for s in summarize.py summarize_followup.py summarize_holdout.py summarize_augmented.py summarize_augk.py; do echo "== jetwork/$d/$s"; (cd "$JETWORK_DIR/$d" && python3.11 $s > "$CHK_DIR/jw_$s.log" 2>&1) && echo ok || { tail -20 "$CHK_DIR/jw_$s.log"; exit 1; }; done; done
echo "== jetwork/pairs/summarize_pairs.py"; (cd "$JETWORK_DIR/pairs" && python3.11 summarize_pairs.py > "$CHK_DIR/jw_pairs.log" 2>&1) && echo ok || { tail -20 "$CHK_DIR/jw_pairs.log"; exit 1; }
echo "== jetwork/fig5c_fig7/summarize.py"; (cd "$JETWORK_DIR/fig5c_fig7" && python3.11 summarize.py > "$CHK_DIR/jw_fig5c.log" 2>&1) && echo ok || { tail -20 "$CHK_DIR/jw_fig5c.log"; exit 1; }
python3.11 "$PKG_ROOT/checks/compare_tables.py" "$PKG_ROOT" "$CHK_DIR"
```
