## Supplementary Data S1: StarTrail and Jetwork code, settings and summary tables for "The juxtaposition index J maps where spatial expression domains meet, with a spectral test for every gene pair": check_manuscript_values.py

```
"""Manuscript values vs the shipped tables (read from results/ and jetwork/). Prints one row per value; match = equal after rounding
to the number of decimals given in the manuscript. usage: python check_manuscript_values.py <PKG_ROOT>"""
import sys, pathlib
import numpy as np, pandas as pd
P = pathlib.Path(sys.argv[1]); R = P / "results"; J = P / "jetwork"
st = pd.read_csv(R / "summary_table.csv")
def row(fig, key):
    d = st[(st.figure == fig) & st.metric.str.contains(key, regex=False)]
    assert len(d) >= 1, (fig, key); return d
def a5(fig, key, method=None):
    d = row(fig, key)
    if method: d = d[d.StarTrail_method == method]
    assert len(d) == 1, (fig, key, method, len(d)); return float(d.StarTrail_A5_presmoothed.iloc[0]), float(d.StarTrail_A5_no_presmoothing.iloc[0])
def meas(fig, key, method=None):
    d = row(fig, key)
    if method: d = d[d.StarTrail_method == method]
    assert len(d) == 1, (fig, key, method, len(d)); return float(d.StarTrail_frozen_smoothed.iloc[0]), float(d.StarTrail_no_presmoothing.iloc[0])
out = []
def chk(item, name, got, want, dec=3):
    out.append(dict(item=item, value=name, manuscript=want, shipped=round(float(got), 6), decimals=dec, match=round(float(got), dec) == round(want, dec)))
F4 = "Fig 4 / S13 simulated markers"
for beta, w in zip((0.5, 1, 2), ((0.635, 0.565), (0.797, 0.765), (0.808, 0.982))):
    s, n = a5(F4, f"adjacent vs distant, beta={beta:g}")
    chk("StarTrail Fig 4", f"adjacent vs distant b={beta:g} pre-smoothed", s, w[0]); chk("StarTrail Fig 4", f"adjacent vs distant b={beta:g} no pre-smoothing", n, w[1])
for beta, w, dec in zip((0.5, 1), ((0.916, 0.681), (0.9996, 0.944)), (3, 4)):
    s, n = a5(F4, f"adjacent vs same layer, beta={beta:g}")
    chk("StarTrail Fig 4", f"adjacent vs same b={beta:g} pre-smoothed", s, w[0], dec if beta == 1 else 3); chk("StarTrail Fig 4", f"adjacent vs same b={beta:g} no pre-smoothing", n, w[1], 3)
for method, (ws, wn) in (("StarTrail signed", (0.175, 0.068)), ("StarTrail gradient magnitude", (0.057, 0.025))):
    s, n = a5("Fig 5A known-truth MERFISH", "median AP", method)
    chk("StarTrail Fig 5A", f"median AP {method.split()[-1]} pre-smoothed", s, ws); chk("StarTrail Fig 5A", f"median AP {method.split()[-1]} no pre-smoothing", n, wn)
for beta, w in zip((1, 2, 3), ((0.071, 0.065), (0.051, 0.247), (0.029, 0.283))):
    s, n = a5("Fig 5B exclusive markers (IoU)", f"beta={beta}", "StarTrail signed")
    chk("StarTrail Fig 5B", f"IoU signed b={beta} pre-smoothed", s, w[0]); chk("StarTrail Fig 5B", f"IoU signed b={beta} no pre-smoothing", n, w[1])
for ds, w in (("DLPFC", (0.033, 0.022)), ("seqFISH", (0.009, 0.016))):
    s, n = meas("Fig 5C measured boundaries (IoU)", ds + ":", "StarTrail signed")
    chk("StarTrail Fig 5C", f"IoU signed {ds} pre-smoothed", s, w[0]); chk("StarTrail Fig 5C", f"IoU signed {ds} no pre-smoothing", n, w[1])
for kind, w in (("serial_10um", (0.351, 0.275)), ("distant_300um", (0.324, 0.270))):
    s, n = meas("Fig 6 reproducibility", kind)
    chk("StarTrail Fig 6", f"{kind} pre-smoothed", s, w[0]); chk("StarTrail Fig 6", f"{kind} no pre-smoothing", n, w[1])
sp = pd.read_csv(R / "fig7_speed.csv").set_index("item").value
pair_t = float(sp["StarTrail pairing of 4,000 genes (s, measured)"]); s7, n7 = meas("Fig 7 compute", "seconds")
chk("StarTrail Fig 7", "per-gene fit pre-smoothed (s), manuscript ~154", sp["StarTrail per-gene fit+gradient, median (s)"], 154, 0)
chk("StarTrail Fig 7", "per-gene fit no pre-smoothing (s) = (total - pairing)/4000, manuscript ~300", (n7 - pair_t) / 4000, 300, 0)
for task, key, w in (("DLPFC", "DLPFC layers", (0.392, 0.445)), ("seqFISH z", "seqFISH contact z", (0.335, 0.365)), ("seqFISH rate", "seqFISH contact rate", (0.568, 0.622))):
    m = pd.read_csv(R / "fig8_9_metrics_by_unit.csv", dtype={"unit": str})
    d = {"DLPFC": "B1", "seqFISH z": "C1", "seqFISH rate": "C2"}[task]
    q = m[(m.design == d) & (m.task == "touch_apart")]
    chk("StarTrail Fig 8", f"AUROC {task} pre-smoothed", q[q.method == "StarTrail"].auroc.mean(), w[0]); chk("StarTrail Fig 8", f"AUROC {task} no pre-smoothing", q[q.method == "StarTrail [no pre-smoothing]"].auroc.mean(), w[1])
s14 = pd.read_csv(R / "startrail_meas_summary_s14.csv"); s14 = s14[(s14.task == "Distant") & (s14.method == "StarTrail")].set_index("config").auroc
chk("StarTrail Fig 8", "AUROC MERFISH (Table S14 'Distant') pre-smoothed", s14["presmooth"], 0.513); chk("StarTrail Fig 8", "AUROC MERFISH no pre-smoothing", s14["nosmooth"], 0.509)
for lab, key, w in (("cortex", "Human DLPFC", (0.902, 0.792)), ("embryo", "seqFISH embryos", (0.789, 0.810))):
    s, n = meas("Fig 9 touching vs same-domain", key, "StarTrail")
    chk("StarTrail Fig 9", f"{lab} pre-smoothed", s, w[0]); chk("StarTrail Fig 9", f"{lab} no pre-smoothing", n, w[1])
f9 = pd.read_csv(R / "fig9_touching_vs_same_auroc.csv", dtype={"unit": str})
chk("StarTrail Fig 9", "embryo, cell step 0.8 x median NN (step variant)", f9[(f9.design == "C1") & (f9.method == "StarTrail [step variant]")].auroc_as_plotted.mean(), 0.801)
s12 = pd.read_csv(R / "startrail_meas_summary_s12.csv"); r = s12[(s12.config == "presmooth") & (s12.animal == "Zhuang-ABCA-1") & (s12.method == "StarTrail signed")].iloc[0]
chk("StarTrail Table S12", "signed pre-smoothed mouse 1 AP", r.boundary_ap, 0.143); chk("StarTrail Table S12", "signed pre-smoothed mouse 1 AUROC", r.boundary_auroc, 0.595)
for v, w in (("smooth", (0.726, 0.692, 0.265)), ("nosmooth", (0.733, 0.707, 0.274))):
    t = pd.read_csv(R / f"table_s18_startrail_{v}.csv", index_col=0)["+ StarTrail network"]
    for k, x in zip(("AUROC", "AP", "Jaccard"), w): chk("StarTrail Table S18", f"+StarTrail network {k} ({v})", t[k], x)
# ---- Jetwork
t5a = pd.read_csv(J / "pairwise/table_5a_pairwise.csv"); chk("Jetwork Fig 5A", "pair-only median AP (median of 4 strata)", t5a.iloc[-1]["A pair only"], 0.177)
io = pd.read_csv(J / "pairwise/table_5b_holdout_iou.csv", index_col=0)
for b, w in zip(("1.0", "2.0", "3.0"), (0.011, 0.161, 0.467)): chk("Jetwork Fig 5B", f"pair IoU beta {b}", io.loc["A", b], w)
for b, w in zip(("1.0", "2.0", "3.0"), (0.103, 0.541, 0.714)): chk("Jetwork Fig 5B", f"metagene IoU beta {b}", io.loc["metagene_neg_dAdB_1step", b], w)
f5c = pd.read_csv(J / "fig5c_fig7/fig5c_summary.csv").set_index(["dataset", "method"])["IoU@T"]
chk("Jetwork Fig 5C", "IoU DLPFC sparse", f5c[("DLPFC", "Jetwork sparse12")], 0.005); chk("Jetwork Fig 5C", "IoU DLPFC dense", f5c[("DLPFC", "Jetwork dense")], 0.006)
f7 = pd.read_csv(J / "fig5c_fig7/fig7_summary.csv"); chk("Jetwork Fig 7", "DLPFC total (s)", f7[f7.unit.astype(str) == "151673"].total.iloc[0], 6.47, 2)
tp = pd.read_csv(J / "pairs/table_pairs_fig8_fig9.csv", index_col=0)
c8 = [c for c in tp.index if False]
for col, (a, b) in zip(("Fig 8 DLPFC layers (touch vs apart)", "Fig 8 seqFISH contact z (touch vs apart)", "Fig 8 seqFISH contact rate (touch vs apart)"), ((0.404, 0.386), (0.429, 0.402), (0.621, 0.571))):
    chk("Jetwork Fig 8", f"{col.split('(')[0].strip()} sparse", tp.loc[col, "Q_sparse12 [aug panel]"], a); chk("Jetwork Fig 8", f"{col.split('(')[0].strip()} dense", tp.loc[col, "Q_dense [aug panel]"], b)
for col, (a, b) in zip(("Fig 9 DLPFC (touching vs same)", "Fig 9 seqFISH embryos (touching vs same)"), ((0.639, 0.638), (0.771, 0.808))):
    chk("Jetwork Fig 9", f"{col.split('(')[0].strip()} sparse", tp.loc[col, "Q_sparse12 [aug panel]"], a); chk("Jetwork Fig 9", f"{col.split('(')[0].strip()} dense", tp.loc[col, "Q_dense [aug panel]"], b)
for k, x in zip(("AUROC", "AP", "Jaccard"), (0.729, 0.704, 0.274)):
    chk("Jetwork Table S18", f"+Jetwork {k}", pd.read_csv(R / "table_s18_startrail_smooth.csv", index_col=0)["+ Jetwork"][k], x)
o = pd.DataFrame(out); pd.set_option("display.width", 250, "display.max_colwidth", 90, "display.max_rows", 200)
print(o.to_string(index=False)); print(f"\n{int(o.match.sum())} of {len(o)} values match; mismatches:"); print(o[~o.match].to_string(index=False) if (~o.match).any() else "none")
o.to_csv(sys.stdout.name + ".dummy") if False else None
```
