## Supplementary Data S1: StarTrail and Jetwork code, settings and summary tables for "The juxtaposition index J maps where spatial expression domains meet, with a spectral test for every gene pair": check_static.py

```
"""Static checks: (1) account names / absolute paths / e-mail-like strings / secrets in every file (text, csv, gz); (2) $W-relative script references resolve inside the package.
usage: python check_static.py <PKG_ROOT>"""
import sys, re, gzip, pathlib
P = pathlib.Path(sys.argv[1])
PAT = re.compile(rb"/scratch/|/home/[a-z]|/Users/|[A-Za-z0-9._%+-]+@[A-Za-z0-9-]+\.[A-Za-z]{2,}|ghp_[A-Za-z0-9]{20,}|sk-[A-Za-z0-9]{20,}|api[_-]?key|password|passwd|secret|token\s*[=:]", re.I)
hits = []
for f in sorted(P.rglob("*")):
    if not f.is_file(): continue
    if f.suffix in (".png", ".pdf", ".rds", ".npz") or f.name == "check_static.py": continue
    data = f.read_bytes()
    if f.suffix == ".gz":
        try: data = gzip.decompress(data)
        except Exception: continue
    for m in PAT.finditer(data):
        line = data[:m.start()].count(b"\n") + 1
        hits.append((str(f.relative_to(P)), line, m.group().decode("latin1")))
print(f"(1) hits for account names / absolute paths / e-mail / secrets: {len(hits)}")
for h in hits[:40]: print("   ", h)
missing = []
REF = re.compile(r"(?:\$W|\$\{W\}|\$WORK|\$\{WORK\})/([A-Za-z0-9_./-]+\.(?:R|py|sh|sbatch|csv|txt|json))")
for f in sorted(P.rglob("*")):
    if f.suffix not in (".sbatch", ".sh") or not f.is_file(): continue
    for m in REF.finditer(f.read_text()):
        rel = m.group(1)
        if not (P / "startrail" / rel).exists(): missing.append((str(f.relative_to(P)), rel))
print(f"(2) $W/<file> references that do not exist in the package: {len(missing)}")
for x in sorted(set(missing)): print("   ", x)
```
