## Supplementary Data S1: StarTrail and Jetwork code, settings and summary tables for "The juxtaposition index J maps where spatial expression domains meet, with a spectral test for every gene pair": compare_tables.py

```
"""Compare tables re-generated in CHK_DIR with the shipped ones. A table counts as 'regenerated' only if a shipped script rewrote it
(mtime newer than CHK_DIR/.stamp); all others are static copies and are listed as such, not as reproduced."""
import sys, pathlib
import numpy as np, pandas as pd
pkg, chk = map(pathlib.Path, sys.argv[1:3]); stamp = (chk / ".stamp").stat().st_mtime
shipped = sorted(list((pkg / "results").glob("*.csv")) + list((pkg / "results/superseded").glob("*.csv")) +
                 list((pkg / "jetwork").rglob("table_*.csv")) + list((pkg / "jetwork/fig5c_fig7").glob("*summary.csv")))
def twin(a):
    r = a.relative_to(pkg)
    if r.parts[0] == "results" and r.name.startswith("startrail_meas_summary_"):
        return chk / "startrail/merfish_meas" / r.name          # aggregate_meas.py writes next to its inputs
    if r.parts[0] == "results" and r.name.startswith("table_s18_startrail_"):
        return None                                              # produced by the Table S18 run (needs the gradient files), not by aggregation
    return chk / r
reg, static = [], []
for a in shipped:
    b = twin(a)
    if b is None or not b.exists() or b.stat().st_mtime <= stamp:
        static.append(str(a.relative_to(pkg))); continue
    x, y = pd.read_csv(a), pd.read_csv(b)
    if x.shape != y.shape or list(x.columns) != list(y.columns):
        print(f"REGENERATED {a.relative_to(pkg)}: SHAPE/COLUMNS DIFFER {x.shape} vs {y.shape}"); continue
    num = x.select_dtypes("number").columns
    d = float(np.nanmax(np.abs(x[num].to_numpy(float) - y[num].to_numpy(float)))) if len(num) else 0.0
    nt = int(sum((x[c].fillna("") != y[c].fillna("")).sum() for c in x.columns if c not in num))
    print(f"REGENERATED {a.relative_to(pkg)}: max|numeric diff| {d:.2e}, text cells differing {nt}")
print("\nNOT regenerated by any shipped script in this check (static copies):")
for s in static: print("  ", s)
```
