## Supplementary Data S1: StarTrail and Jetwork code, settings and summary tables for "The juxtaposition index J maps where spatial expression domains meet, with a spectral test for every gene pair": make_fig9.sbatch

```
#!/bin/bash
#SBATCH --job-name=pkg_fig9
#SBATCH --partition=batch
#SBATCH --ntasks=1
#SBATCH --cpus-per-task=1
#SBATCH --mem=16G
#SBATCH --time=00:30:00
#SBATCH --output=logs/pkg_fig9_%j.out
# Redraw Figure 9 with four added rows. The authors' analyze() runs unchanged on BENCH_COPY (needs benchmarks/v3, data/, cache/, revisions/);
# the added rows are read from results/summary_table.csv and jetwork/pairs/pairs_*_metrics_by_unit.csv.
# usage: source config.env; sbatch checks/make_fig9.sbatch
set -e
: "${PKG_ROOT:?source config.env first}"
source "$WORK/env_py.sh"; module load matplotlib/3.7.2-gfbf-2023a
export PYTHONDONTWRITEBYTECODE=1 OMP_NUM_THREADS=1
mkdir -p "$PKG_ROOT/figures/source"
python3.11 "$PKG_ROOT/figures/figure9_with_additions.py" "$BENCH_COPY" "$PKG_ROOT/figures" --source-output "$PKG_ROOT/figures/source"
```
