## Supplementary Data S1: StarTrail and Jetwork code, settings and summary tables for "The juxtaposition index J maps where spatial expression domains meet, with a spectral test for every gene pair": smoke_jetwork.sbatch

```
#!/bin/bash
#SBATCH --job-name=pkg_smokeJW
#SBATCH --partition=batch
#SBATCH --ntasks=1
#SBATCH --cpus-per-task=2
#SBATCH --mem=40G
#SBATCH --time=00:30:00
#SBATCH --output=logs/pkg_smokeJW_%j.out
# Smoke test: Jetwork Fig 5A (all scenes), Fig 5B (section 151507), Fig 8/9 pair ranking (DLPFC and seqFISH, all folds) from the packaged
# scripts, writing to a COPY of jetwork/ (SMOKE_DIR) and comparing with the shipped outputs.
# usage: source config.env; export SMOKE_DIR=...; (J_BUNDLE, BENCH_COPY, FIG5A_RUN, FIG9_REGEN set) sbatch checks/smoke_jetwork.sbatch
set -eo pipefail
: "${PKG_ROOT:?source config.env first}"; : "${SMOKE_DIR:?}"
rm -rf "$SMOKE_DIR/jetwork"; mkdir -p "$SMOKE_DIR"; cp -rp "$PKG_ROOT/jetwork" "$SMOKE_DIR/jetwork"
export JETWORK_DIR="$SMOKE_DIR/jetwork"
sleep 2; touch "$SMOKE_DIR/.stamp"; sleep 2
source "$WORK/env_py.sh"; export PYTHONDONTWRITEBYTECODE=1 OMP_NUM_THREADS=2 OPENBLAS_NUM_THREADS=2
cd "$JETWORK_DIR/pairwise"; python3.11 run_5a.py | tail -2; python3.11 run_5b.py 0 | tail -2
cd "$JETWORK_DIR/pairs"; python3.11 run_pairs.py seqfish | tail -3; python3.11 run_pairs.py dlpfc | tail -3
python3.11 - <<PY
import pandas as pd, numpy as np, os
S, P = "$SMOKE_DIR/jetwork", "$PKG_ROOT/jetwork"
for f in ("pairwise/fig5a_replicates.csv", "pairwise/fig5b_rows_151507.csv.gz", "pairs/pairs_seqfish_metrics_by_unit.csv", "pairs/pairs_dlpfc_metrics_by_unit.csv"):
    new, old = pd.read_csv(f"{S}/{f}"), pd.read_csv(f"{P}/{f}")
    new = new[old.columns]
    num = old.select_dtypes("number").columns
    same_shape = new.shape == old.shape
    d = float(np.nanmax(np.abs(new[num].to_numpy(float) - old[num].to_numpy(float)))) if same_shape else float("nan")
    print(f"{f}: shape {'same' if same_shape else 'DIFFERENT'} {new.shape}, max|numeric diff| {d:.2e}, mtime newer than stamp: {os.stat(f'{S}/{f}').st_mtime > os.stat('$SMOKE_DIR/.stamp').st_mtime}")
PY
```
