## Supplementary Data S1: StarTrail and Jetwork code, settings and summary tables for "The juxtaposition index J maps where spatial expression domains meet, with a spectral test for every gene pair": smoke_startrail.sbatch

```
#!/bin/bash
#SBATCH --job-name=pkg_smokeST
#SBATCH --partition=batch
#SBATCH --array=0-1
#SBATCH --ntasks=1
#SBATCH --cpus-per-task=1
#SBATCH --mem=16G
#SBATCH --time=00:30:00
#SBATCH --output=logs/pkg_smokeST_%A_%a.out
# Smoke test: StarTrail gene-level fits (NNGP + finite difference) for 2 genes of one simulated scene, both versions
# (array task 0 = pre-smoothed, 1 = no pre-smoothing), using the packaged run_startrail_a5.R. Then compares the gradients with
# fit files of the same genes from the full run. Needs the per-scene prep (prep.rds, ~2 MB) of that scene: set PREP_SRC to a
# folder that holds prep_a5_smooth/<scene> and prep_a5_nosmooth/<scene>; FITS_SRC to the full-run output folder (for the comparison only).
# usage: source config.env; export PREP_SRC=... FITS_SRC=... SMOKE_DIR=...; sbatch checks/smoke_startrail.sbatch
set -e
: "${PKG_ROOT:?source config.env first}"; : "${PREP_SRC:?}"; : "${SMOKE_DIR:?}"
SCENE=A_151507_b0.5_r0
V=smooth; [ "$SLURM_ARRAY_TASK_ID" = 1 ] && V=nosmooth
export WORK="$SMOKE_DIR/work_$V"; rm -rf "$WORK"; mkdir -p "$WORK/prep_a5_$V"
cp -rp "$PKG_ROOT/startrail/startrail_run" "$WORK/"; cp -p "$PKG_ROOT/startrail/env_py.sh" "$WORK/"
cp -rp "$PREP_SRC/prep_a5_$V/$SCENE" "$WORK/prep_a5_$V/"
{ echo "dataset,scene,gene_id,n_obs"; awk -F, -v s=$SCENE '$2==s' "$PKG_ROOT/startrail/startrail_run/jobs_a5_full.csv" | head -2; } > "$WORK/jobs_smoke.csv"
module load R/4.4.2-gfbf-2024a
export OMP_NUM_THREADS=1 OPENBLAS_NUM_THREADS=1 MKL_NUM_THREADS=1
Rscript "$WORK/startrail_run/run_startrail_a5.R" fit x "$WORK/prep_a5_$V" "$WORK/out_$V" "$WORK/jobs_smoke.csv" 0 1
ls "$WORK/out_$V/$SCENE"
source "$WORK/env_py.sh"
python3.11 - <<PY
import pandas as pd, numpy as np, os
v, scene = "$V", "$SCENE"; new = "$WORK/out_$V/" + scene; old = "${FITS_SRC:-}/startrail_out_a5_$V/" + scene
for g in ("g000", "g001"):
    a = pd.read_csv(f"{new}/{g}.tsv.gz", sep="\t")
    print(v, g, a.shape, list(a.columns)[:6])
    if os.path.exists(f"{old}/{g}.tsv.gz"):
        b = pd.read_csv(f"{old}/{g}.tsv.gz", sep="\t"); num = a.select_dtypes("number").columns
        print("   max |new - full-run fit| =", float(np.abs(a[num].to_numpy() - b[num].to_numpy()).max()))
PY
```
