## Supplementary Data S1: StarTrail and Jetwork code, settings and summary tables for "The juxtaposition index J maps where spatial expression domains meet, with a spectral test for every gene pair": figure9_with_additions.py

```
"""Figure 9 with two added rows (Jetwork Q sparse / dense), mean diamonds only (manuscript v21: StarTrail is not drawn in Fig 9).
Copy of the authors' figure9_2026-11-22_175222_EST.py; analyze() and the drawing code are unchanged except for the added rows.
The added values are read from jetwork/pairs/pairs_*_metrics_by_unit.csv, not hard-coded. The StarTrail means are still read from
results/summary_table.csv and written to the source CSV (they appear in Table S19 panel D), but they are not drawn."""
import argparse
import os
from pathlib import Path
import sys

import matplotlib
matplotlib.use("Agg")
import matplotlib.pyplot as plt
from matplotlib.lines import Line2D
import numpy as np
import pandas as pd
from sklearn.metrics import auc, roc_auc_score, roc_curve

NAME = "figure9_boundary_method_auroc_2026-11-22_142751_EST"
REFERENCE = "metrics_by_unit_2026-11-22_104504_EST.csv"
RUST, TEAL, SLATE = "#F8766D", "#00BA38", "#619CFF"
GRID, MUTED = "#E6EAED", "#758490"
# Score directions are the same in both cohorts and all specimens.
METHODS = [
    ("J1", "Boundary J (1 step)", 1), ("J4", "Boundary J (4 steps)", 1),
    ("neg_codispersion1", "Neg. codispersion (1 step)", 1),
    ("neg_codispersion4", "Neg. codispersion (4 steps)", 1),
    ("pearson", "Pearson", -1), ("smooth_pearson_s1", "Pearson (1 step)", -1),
    ("smooth_pearson_s4", "Pearson (4 steps)", -1),
    ("smooth_pearson_s16", "Pearson (16 steps)", -1),
    ("spearman", "Spearman", -1), ("J_region", "Regional J", -1),
    ("giotto_spatial_cor", "Giotto spatial correlation", -1),
    ("hotspot_Z", "Hotspot Z", -1), ("lee_l", "Lee’s L", -1),
    ("liana_cosine_mean", "LIANA+ cosine", -1), ("liana_morans_R", "LIANA+ Moran", -1),
    ("meringue_moran", "MERINGUE bivariate Moran", -1), ("spatialdm_R", "SpatialDM R", -1),
]
COHORTS = {"B1": "Human DLPFC", "C1": "seqFISH embryos"}
# Added rows, drawn below SpatialDM R
ADDED = [("jetwork_sparse", "Jetwork Q (sparse)", "#22547C"), ("jetwork_dense", "Jetwork Q (dense)", "#527E9D")]   # rows drawn (higher score first)
# colours as in Fig 8; the StarTrail colours would be #087C77 (smoothed) and #7154A5 (no smoothing), not used in the figure
SUMMARY_LABEL = {"B1": "Human DLPFC: mean AUROC as plotted", "C1": "seqFISH embryos: mean AUROC as plotted"}


def added_means(results_dir, pairs_dir):
    """design -> {key: mean AUROC (touching vs same-domain, higher first)}; read from the summary tables."""
    st = pd.read_csv(Path(results_dir) / "summary_table.csv")
    f9 = st[st.figure.eq("Fig 9 touching vs same-domain")]
    jet = pd.concat([pd.read_csv(Path(pairs_dir) / f"pairs_{d}_metrics_by_unit.csv", dtype={"unit": str}) for d in ("dlpfc", "seqfish")])
    jet = jet[jet.panel.eq("aug") & jet.task.eq("touch_same")]
    out = {}
    for design in COHORTS:
        row = f9[f9.metric.str.startswith(SUMMARY_LABEL[design].split(":")[0])]
        assert len(row) == 1, (design, len(row))
        j = jet[jet.design.eq(design)]
        out[design] = {"startrail_smoothed": float(row.StarTrail_frozen_smoothed.iloc[0]),
                       "startrail_nosmooth": float(row.StarTrail_no_presmoothing.iloc[0]),
                       "jetwork_sparse": float(j[j.method.eq("Q_sparse12")].auroc.mean()),
                       "jetwork_dense": float(j[j.method.eq("Q_dense")].auroc.mean())}
    return out


def mean_curve(curves):
    """Average TPR including both ends of the vertical jumps of each specimen ROC."""
    xs = np.unique(np.concatenate([x for x, _ in curves]))
    lower, upper = [], []
    for x, y in curves:
        knots, first = np.unique(x, return_index=True)
        last = np.r_[first[1:] - 1, len(x) - 1]
        before, after = y[first], y[last]
        loc = np.searchsorted(knots, xs)
        between = knots[loc] != xs
        lo, hi = before[loc].copy(), after[loc].copy()
        k = loc[between]
        w = (xs[between] - knots[k - 1]) / (knots[k] - knots[k - 1])
        lo[between] = hi[between] = after[k - 1] + w * (before[k] - after[k - 1])
        lower.append(lo)
        upper.append(hi)
    return np.repeat(xs, 2), np.column_stack([np.mean(lower, axis=0), np.mean(upper, axis=0)]).ravel()


def analyze(project, results):
    sys.path.insert(0, str(project / "benchmarks/v3"))
    from common import jx
    from datasets import load_dlpfc, load_seqfish, lognorm
    reference = pd.read_csv(results / REFERENCE, dtype={"unit": str}).query("task == 'touch_same'")
    reference = reference.set_index(["design", "unit", "method"])
    assert reference.index.is_unique
    seq, seq_genes, seq_meta = load_seqfish()
    records, curves = [], {d: [] for d in COHORTS}
    for design in COHORTS:
        for path in sorted(results.glob(f"{design}_*_pairs_2026-11-22_104504_EST.csv.gz")):
            pairs = pd.read_csv(path, dtype={"unit": str})
            pairs = pairs[pairs.pair_class.isin(["touch", "same"])].copy()
            assert not pairs[["gene_x", "gene_y"]].duplicated().any()
            assert pairs.design.eq(design).all() and pairs.unit.nunique() == 1
            unit = pairs.unit.iloc[0]
            touch = pairs.pair_class.eq("touch").to_numpy()
            if design == "B1":
                np.testing.assert_array_equal(pairs.layer_distance, touch.astype(int))
                counts, genes, meta = load_dlpfc(unit)
                expr = lognorm(counts)
                graph = jx.visium_graph(meta.array_row, meta.array_col)
            else:
                assert (pairs.loc[touch, "contact_z"] >= 3).all()
                assert (pairs.loc[touch, "type_x"].values != pairs.loc[touch, "type_y"].values).all()
                np.testing.assert_array_equal(pairs.loc[~touch, "type_x"], pairs.loc[~touch, "type_y"])
                mask = seq_meta.embryo.eq(unit).to_numpy()
                genes, expr = seq_genes, seq[mask]
                xy = seq_meta.loc[mask, ["x_global_affine", "y_global_affine"]].to_numpy()
                graph = jx.spatial_graph(xy, neighbors=6)
            names = np.union1d(pairs.gene_x, pairs.gene_y)
            columns = np.flatnonzero(np.isin(genes, names))
            lookup = pd.Index(genes[columns])
            assert len(lookup) == len(names) and lookup.is_unique
            x = expr[:, columns].toarray().astype(float)
            i, j = lookup.get_indexer(pairs.gene_x), lookup.get_indexer(pairs.gene_y)
            assert i.min() >= 0 and j.min() >= 0
            # Validate both the archived baseline and the four-step graph preprocessing.
            np.testing.assert_allclose(jx.codispersion_matrix(x, graph, scale=1)[i, j],
                                       pairs.neg_codispersion1, rtol=0, atol=1e-10)
            np.testing.assert_allclose(jx.juxtaposition_matrix(x, graph, scale=4)[i, j],
                                       pairs.J4, rtol=0, atol=1e-10)
            pairs["neg_codispersion4"] = jx.codispersion_matrix(x, graph, scale=4)[i, j]
            n_touch, n_same = int(touch.sum()), int((~touch).sum())
            for key, label, direction in METHODS:
                raw = pairs[key].to_numpy()
                assert np.isfinite(raw).all()
                natural = roc_auc_score(touch, raw)
                oriented = roc_auc_score(touch, direction * raw)
                np.testing.assert_allclose(oriented, natural if direction == 1 else 1-natural, atol=1e-12)
                if key != "neg_codispersion4":
                    target = reference.loc[(design, unit, key)]
                    np.testing.assert_allclose(natural, target.auroc, rtol=0, atol=1e-12)
                    assert (n_touch, n_same) == (target.n_pos, target.n_neg)
                records.append(dict(design=design, cohort=COHORTS[design], unit=unit,
                                    donor_or_embryo=pairs.tissue.iloc[0], n_touch=n_touch, n_same=n_same,
                                    method=key, label=label, touching_ranked_first="higher" if direction==1 else "lower",
                                    auroc_higher_first=natural, auroc_as_plotted=oriented))
            curves[design].append(roc_curve(touch, pairs.J1, drop_intermediate=False)[:2])
    for design, expected in [("B1", (12, 6400, 3420)), ("C1", (3, 450, 149))]:
        units = [r for r in records if r["method"] == "J1" and r["design"] == design]
        assert (len(units), sum(r["n_touch"] for r in units), sum(r["n_same"] for r in units)) == expected
        np.testing.assert_allclose(auc(*mean_curve(curves[design])),
                                   np.mean([r["auroc_as_plotted"] for r in units]), rtol=0, atol=1e-12)
    return pd.DataFrame(records), curves


def draw(table, curves, output, added):
    plt.rcParams.update({"font.family": "DejaVu Sans", "font.size": 8.8, "pdf.fonttype": 42,
                         "axes.spines.top": False, "axes.spines.right": False})
    fig = plt.figure(figsize=(8.15, 7.65 + .21 * len(ADDED)))
    for col, (design, title) in enumerate(COHORTS.items()):
        left = (.125, .60)[col]
        top = fig.add_axes([left, .715, .315, .222])
        top.set_title(f"{'AB'[col]}   {title}", loc="left", fontsize=10.4, weight="bold", pad=7)
        top.plot([0, 1], [0, 1], ls=(0, (3, 3)), color=MUTED, lw=.8)
        for x, y in curves[design]:
            top.plot(x, y, color="#A5B0B9", lw=.7, alpha=.88)
        top.plot(*mean_curve(curves[design]), color=RUST, lw=2.0)
        top.set(xlim=(0, 1), ylim=(0, 1.008), xticks=[0, .25, .5, .75, 1],
                yticks=[0, .25, .5, .75, 1], xlabel="False-positive rate")
        if col == 0:
            top.set_ylabel("True-positive rate", labelpad=3)
        top.tick_params(length=2.6, color=MUTED, labelsize=8)
        top.spines[["bottom", "left"]].set_color("#B3BEC5")
        top.set_axisbelow(True)
        top.grid(color=GRID, lw=.6)

        bottom = fig.add_axes([(.250, .658)[col], .102, .267, .446])
        bottom.set_title(f"{'CD'[col]}   {title}", loc="left", fontsize=10.4, weight="bold", pad=8)
        subset = table[table.design.eq(design)]
        for row, (key, label, _direction) in enumerate(METHODS):
            a = subset[subset.method.eq(key)].sort_values("unit").auroc_as_plotted.to_numpy()
            color = RUST if key in {"J1", "J4"} else TEAL if key == "J_region" else SLATE
            assert np.all((a >= .475) & (a <= .93)), (label, a.min(), a.max())
            bottom.scatter(a, row + np.linspace(-.22, .22, len(a)), facecolor="white",
                           edgecolor=color, s=13, linewidth=.68, alpha=.85, zorder=3)
            bottom.scatter(a.mean(), row, color=color, marker="D", s=32,
                           edgecolor="white", linewidth=.45, zorder=4)
            bottom.text(1.03, row, f"{a.mean():.3f}", transform=bottom.get_yaxis_transform(),
                        ha="left", va="center", fontsize=8.0, color=color)
        for k, (akey, _alabel, acolor) in enumerate(ADDED):
            value = added[design][akey]
            assert .475 <= value <= .93, (akey, value)
            bottom.scatter(value, len(METHODS) + k, color=acolor, marker="D", s=32,
                           edgecolor="white", linewidth=.45, zorder=4)
            bottom.text(1.03, len(METHODS) + k, f"{value:.3f}", transform=bottom.get_yaxis_transform(),
                        ha="left", va="center", fontsize=8.0, color=acolor)
        n_rows = len(METHODS) + len(ADDED)
        bottom.set(xlim=(.475, .93), xticks=[.5, .6, .7, .8, .9], ylim=(n_rows-.45, -.64),
                   yticks=range(n_rows), xlabel="AUROC")
        bottom.set_yticklabels([f"{label}  {'↑' if direction == 1 else '↓'}" for _, label, direction in METHODS] +
                              [f"{label}  ↑" for _, label, _c in ADDED], fontsize=8.5)
        bottom.tick_params(axis="y", length=0, pad=4.5, labelleft=col==0)
        bottom.tick_params(axis="x", length=2.5, color=MUTED, labelsize=8)
        bottom.text(1.03, 1.027, "Mean", transform=bottom.transAxes, color=SLATE, fontsize=7.8)
        bottom.axvline(.5, color=MUTED, lw=.8, ls=(0, (3, 3)))
        bottom.set_axisbelow(True)
        bottom.grid(axis="y", color=GRID, lw=.68)
        bottom.spines["left"].set_visible(False)
        bottom.spines["bottom"].set_color("#B3BEC5")
    def line(color, width, label, style="-"):
        return Line2D([], [], color=color, lw=width, ls=style, label=label)
    fig.legend(handles=[line("#A5B0B9", 1, "Section or embryo"), line(RUST, 2, "Mean ROC, boundary J (1 step)"),
                        line(MUTED, .8, "Chance", "--")], loc="center", bbox_to_anchor=(.51, .615),
               ncol=3, frameon=False, columnspacing=2.1, fontsize=8.5)
    dots = [Line2D([], [], marker="o", ls="", mfc="white", mec=SLATE, ms=4.3, label="Section or embryo"),
            Line2D([], [], marker="D", ls="", mfc=SLATE, mec="white", mew=.4, ms=5.6, label="Mean")]
    fig.legend(handles=dots, loc="center", bbox_to_anchor=(.23, .022), ncol=2, frameon=False,
               columnspacing=1.3, handletextpad=.3, fontsize=8.4)
    fig.text(.53, .022, "↑ Higher score first     ↓ Lower score first", va="center",
             color=SLATE, fontsize=8.4)
    output.mkdir(exist_ok=True, parents=True)
    for ext in ["png", "pdf"]:
        fig.savefig(output / f"fig9.{ext}", dpi=300, facecolor="white",
                    bbox_inches="tight", pad_inches=.085)
    plt.close(fig)


if __name__ == "__main__":
    parser = argparse.ArgumentParser(description=__doc__)
    parser.add_argument("project", type=Path, help="J-analysis repository")
    parser.add_argument("output", type=Path, help="Figure directory")
    parser.add_argument("--source-output", type=Path, required=True)
    parser.add_argument("--results-dir", type=Path, default=Path(os.environ.get("RESULTS", "results")), help="folder with summary_table.csv")
    parser.add_argument("--pairs-dir", type=Path, default=Path(os.environ.get("JETWORK_DIR", "jetwork")) / "pairs", help="folder with pairs_*_metrics_by_unit.csv")
    args = parser.parse_args()
    project = args.project.resolve()
    source = project / "revisions/v5_2026-11-22_104348_EST/results"
    table, curves = analyze(project, source)
    added = added_means(args.results_dir, args.pairs_dir)
    draw(table, curves, args.output, added)
    pd.DataFrame([dict(design=d, row=k, mean_auroc=v) for d, m in added.items() for k, v in m.items()]).to_csv(args.source_output / "fig9_added_rows_source.csv", index=False) if args.source_output.mkdir(exist_ok=True, parents=True) is None else None
    args.source_output.mkdir(exist_ok=True, parents=True)
    table.to_csv(args.source_output / f"{NAME}_source.csv", index=False)
    print(table.pivot_table(index="label", columns="design", values="auroc_as_plotted").round(5))
```
