## Supplementary Data S1: StarTrail and Jetwork code, settings and summary tables for "The juxtaposition index J maps where spatial expression domains meet, with a spectral test for every gene pair": run_fig5c.py

```
"""Fig 5C with Jetwork (exploratory, J only). usage: python run_fig5c.py dlpfc|seqfish
Per held-out group (table_s18.py leave-one-specimen-out, exact top-512 panel) build Jetwork on the other specimens, score EVERY edge of
each held-out section with -dx'Q dx/m (full-panel Jetwork, same map for every marker pair of that section) and evaluate with
bench_jaccard.interface_metrics against the true interfaces; marker pairs and interfaces = the archived rows of results/fig5c_jaccard_m1_interfaces.csv.gz.
Q_sparse12 = Table S18 Jetwork; Q_dense = same pipeline with no 12-link cut in P+ and P- (as declared in pairs/run_pairs.py).
Also recomputes J_local_lazy4_ridge1 (benchmark LocalMaps formulas) and compares with the archived rows."""
import os
import sys, time, json
import numpy as np, pandas as pd
from scipy import sparse
sys.dont_write_bytecode = True
BUNDLE = os.environ["J_BUNDLE"]
RESULTS = os.environ["RESULTS"]
sys.path[:0] = [BUNDLE + "/juxtaposed_python/src", BUNDLE, os.environ["BENCH_COPY"] + "/benchmarks/v3"]
import juxtaposed as jx
import jetwork as jw, loaders, table_s18 as s18
from bench_jaccard import interface_metrics

design = sys.argv[1]
OUT = os.environ["JETWORK_DIR"] + "/fig5c_fig7"
DATA = os.environ["BENCH_COPY"] + "/data"
PANEL, PARTNERS = 512, 12
T0 = time.time()

def fit_layers(training, cols):
    per = []
    for s in training:
        x = s["X"][:, cols].toarray(); u = jw.smoothed(x, s["graph"]); zu = jx.standardize(u)
        co = jw._scaled(zu.T @ zu / len(zu))
        o = np.asarray(jx.juxtaposition_matrix(u, s["graph"], scale=0, standardized=True), dtype=float)
        per.append((s["group"], co, jw._scaled(0.5 * (o + o.T))))
    groups = sorted({g for g, _, _ in per})
    avg = lambda k: np.mean([np.mean([t[k] for t in per if t[0] == g], axis=0) for g in groups], axis=0)
    return avg(1), avg(2)

def mix_of(co):
    return sparse.diags(1 - 0.25 * np.asarray(co.sum(axis=1)).ravel()) + 0.25 * co

def networks(co, op):
    G = co.shape[0]
    co12, op12, coD, opD = jw._walk(co, PARTNERS), jw._walk(op, PARTNERS), jw._walk(co, G), jw._walk(op, G)
    m12, mD = mix_of(co12), mix_of(coD)
    return {"Jetwork_sparse12": (m12 @ op12 @ m12).toarray(), "Jetwork_dense": (mD @ opD @ mD).toarray()}

def zcols(m):
    m = np.asarray(m, float); sd = m.std(axis=0); sd[sd == 0] = np.nan
    return (m - m.mean(axis=0)) / sd

class Edges:
    def __init__(self, graph):
        up = sparse.triu(graph, k=1).tocoo()
        self.i, self.j, self.w = up.row, up.col, up.data
        n, m = graph.shape[0], len(self.i)
        inc = sparse.csr_matrix((np.ones(2 * m), (np.r_[np.arange(m), np.arange(m)], np.r_[self.i, self.j])), shape=(m, n))
        self.pool = (inc @ inc.T).tocsr(); self.lazy = jx.lazy_walk(graph)
    def jetwork(self, u, Q):
        part = u @ Q.T
        return -((u[self.i] - u[self.j]) * (part[self.i] - part[self.j])).mean(axis=1)
    def lazy4(self, x, pa, pb, ridge=1.0):       # bench_jaccard.LocalMaps.maps, J_local_lazy4_ridge1
        zs = zcols(x)
        for _ in range(4): zs = self.lazy @ zs
        d = (zs[self.j] - zs[self.i]) * np.sqrt(self.w)[:, None]
        dx, dy = d[:, pa], d[:, pb]
        cross = -2 * (self.pool @ (dx * dy)); ea, eb = self.pool @ (dx * dx), self.pool @ (dy * dy)
        mass = np.asarray(self.pool @ self.w).ravel()[:, None]
        ref = (np.sum(dx * dx, axis=0) + np.sum(dy * dy, axis=0)) / self.w.sum()
        den = ea + eb + ridge * mass * ref[None, :]
        return np.divide(cross, den, out=np.zeros_like(cross), where=den > 0)

sections = loaders.dlpfc(DATA + "/dlpfc") if design == "dlpfc" else loaders.seqfish(DATA + "/seqfish")
sections = s18.align_genes(sections)
genes = sections[0]["genes"]; gidx = {g: k for k, g in enumerate(genes)}
print(design, len(sections), "sections", len(genes), "genes", f"{time.time()-T0:.0f}s", flush=True)
arch = pd.read_csv(RESULTS + "/fig5c_jaccard_m1_interfaces.csv.gz", dtype={"unit": str})
arch = arch[(arch.method == "J_local_lazy4_ridge1") & (arch.dataset == ("DLPFC" if design == "dlpfc" else "seqFISH"))]
groups = sorted({s["group"] for s in sections})
rows, runtime = [], []
for fold, g in enumerate(groups):
    train = [s for s in sections if s["group"] != g]; test = [s for s in sections if s["group"] == g]
    cols = s18.ranked_genes(train)[:PANEL]
    t = time.time(); co, op = fit_layers(train, cols); nets = networks(co, op); t_fit = time.time() - t
    if fold == 0:
        d = np.abs(nets["Jetwork_sparse12"] - s18.fit_networks(train, cols, PARTNERS)["Jetwork"]).max()
        print("table_s18 check: max |Q_sparse12 - fit_networks['Jetwork']| =", d, flush=True); assert d < 1e-12
    for s in test:
        t = time.time()
        E = Edges(s["graph"]); u = jw.smoothed(s["X"][:, cols].toarray(), s["graph"])
        maps = {k: E.jetwork(u, Q) for k, Q in nets.items()}
        lab = s["annotation"].to_numpy()
        a = arch[arch.unit == s["section"]]
        for iface, ga in a.groupby("interface"):
            if design == "dlpfc":
                ta, tb = iface.split("|")
            else:
                types = [x for x in pd.unique(lab) if isinstance(x, str)]
                ta, tb = next((p, q) for p in types for q in types if f"{p}|{q}" == iface)
            truth = ((lab[E.i] == ta) & (lab[E.j] == tb)) | ((lab[E.i] == tb) & (lab[E.j] == ta))
            res = {k: interface_metrics(m, truth) for k, m in maps.items()}
            # reproduce J lazy4 ridge1 for these marker pairs
            ug = sorted(set(ga.gene_x) | set(ga.gene_y)); pos = {n: k for k, n in enumerate(ug)}
            x = s["X"][:, [gidx[n] for n in ug]].toarray()
            jm = E.lazy4(x, np.array([pos[n] for n in ga.gene_x]), np.array([pos[n] for n in ga.gene_y]))
            for r, (gx, gy) in enumerate(zip(ga.gene_x, ga.gene_y)):
                ar = ga.iloc[r]
                jr = interface_metrics(jm[:, r], truth)
                rows.append(dict(dataset=ar.dataset, unit=s["section"], interface=iface, gene_x=gx, gene_y=gy, method="J_local_lazy4_ridge1 (recomputed)", **jr,
                                 arch_iou_at_T=ar.iou_at_T, arch_jaccard_auc=ar.jaccard_auc, arch_ap=ar.ap))
                for k, rs in res.items():
                    rows.append(dict(dataset=ar.dataset, unit=s["section"], interface=iface, gene_x=gx, gene_y=gy, method=k, **rs))
        runtime.append(dict(held_out=g, section=s["section"], fit_s=t_fit, edges_and_eval_s=time.time() - t))
        print(g, s["section"], f"{time.time()-T0:.0f}s", flush=True)
res = pd.DataFrame(rows)
res.to_csv(f"{OUT}/fig5c_{design}_rows.csv.gz", index=False)
json.dump(dict(design=design, wall_s=time.time() - T0, folds=runtime), open(f"{OUT}/fig5c_{design}_runtime.json", "w"), indent=1)
print("done", time.time() - T0)
```
