## Supplementary Data S1: StarTrail and Jetwork code, settings and summary tables for "The juxtaposition index J maps where spatial expression domains meet, with a spectral test for every gene pair": run_fig7.py

```
"""Fig 7 timing for Jetwork, 1 core, median of 5 runs. usage: python run_fig7.py dlpfc151673|seqfish
 a0  smooth + standardize the expression (u)
 a   all-pairs J: jx.juxtaposition_matrix(u, graph, scale=0, standardized=True)  (opposition layer input)
 b   build the Jetwork layers and Q from J: scale + symmetrize J, co-expression Gram z'z, 12-link walks, mixing, Q = T P- T (dense array)
 c   score all edges: partner = u Q', -(dx . dpartner).mean over genes for every edge
Training = the specimen itself (timing only, no held-out evaluation). Genes: 4,000 highest-variance genes (DLPFC); all genes in the seqFISH panel."""
import sys, time, json, os
import numpy as np, pandas as pd
from scipy import sparse
sys.dont_write_bytecode = True
BUNDLE = os.environ["J_BUNDLE"]
RESULTS = os.environ["RESULTS"]
sys.path[:0] = [BUNDLE + "/juxtaposed_python/src", BUNDLE]
import juxtaposed as jx, jetwork as jw, loaders
DATA = os.environ["BENCH_COPY"] + "/data"; OUT = os.environ["JETWORK_DIR"] + "/fig5c_fig7"
which = sys.argv[1]; NG, REP = 4000, 5
if which == "dlpfc151673":
    secs = [s for s in loaders.dlpfc(DATA + "/dlpfc") if s["section"] == "151673"]
else:
    secs = loaders.seqfish(DATA + "/seqfish")
out = []
for s in secs:
    X = s["X"]; mean = np.asarray(X.mean(axis=0)).ravel(); var = np.asarray(X.multiply(X).mean(axis=0)).ravel() - mean ** 2
    cols = np.argsort(-var)[:NG]; x = X[:, cols].toarray(); g = s["graph"]; n, p = x.shape
    i, j = jw.edge_list(g)
    T = {k: [] for k in ("a0_smooth", "a_allpairs_J", "b_build_Q", "c_score_edges")}
    for r in range(REP + 1):                      # run 0 = warm-up (discarded)
        t = time.perf_counter(); u = jw.smoothed(x, g); t1 = time.perf_counter()
        op = np.asarray(jx.juxtaposition_matrix(u, g, scale=0, standardized=True), dtype=float); t2 = time.perf_counter()
        zu = jx.standardize(u); co = jw._scaled(zu.T @ zu / n); o = jw._scaled(0.5 * (op + op.T))
        co12, op12 = jw._walk(co, 12), jw._walk(o, 12)
        mix = sparse.diags(1 - 0.25 * np.asarray(co12.sum(axis=1)).ravel()) + 0.25 * co12
        Q = (mix @ op12 @ mix).toarray(); t3 = time.perf_counter()
        part = u @ Q.T; sc = np.empty(len(i))
        for a in range(0, len(i), 8192):
            b = slice(a, a + 8192); sc[b] = -((u[i[b]] - u[j[b]]) * (part[i[b]] - part[j[b]])).mean(axis=1)
        t4 = time.perf_counter()
        if r:
            for k, v in zip(T, (t1 - t, t2 - t1, t3 - t2, t4 - t3)): T[k].append(v)
        print(s["section"], r, [f"{v:.1f}" for v in (t1 - t, t2 - t1, t3 - t2, t4 - t3)], flush=True)
    med = {k: float(np.median(v)) for k, v in T.items()}
    out.append(dict(section=s["section"], spots=n, genes=p, edges=len(i), runs=REP, median_s=med, all_runs_s=T, total_median_s=sum(med.values()),
                    threads=os.environ.get("OMP_NUM_THREADS")))
json.dump(out, open(f"{OUT}/fig7_{which}.json", "w"), indent=1)
```
