## Supplementary Data S1: StarTrail and Jetwork code, settings and summary tables for "The juxtaposition index J maps where spatial expression domains meet, with a spectral test for every gene pair": run_fig7.sbatch

```
#!/bin/bash
#SBATCH --job-name=jw_f7
#SBATCH --partition=batch
#SBATCH --array=0-1
#SBATCH --ntasks=1
#SBATCH --cpus-per-task=1
#SBATCH --mem=40G
#SBATCH --time=06:00:00
#SBATCH --output=logs/jw_f7_%A_%a.out
W="${WORK:?source config.env first}"
source $W/env_py.sh
export PYTHONDONTWRITEBYTECODE=1 OMP_NUM_THREADS=1 OPENBLAS_NUM_THREADS=1 MKL_NUM_THREADS=1
cd "$JETWORK_DIR/fig5c_fig7"
D=(dlpfc151673 seqfish)
python3.11 run_fig7.py ${D[$SLURM_ARRAY_TASK_ID]}
```
