## Supplementary Data S1: StarTrail and Jetwork code, settings and summary tables for "The juxtaposition index J maps where spatial expression domains meet, with a spectral test for every gene pair": summarize.py

```
import pandas as pd, numpy as np, json
import os
O=os.environ["JETWORK_DIR"]+"/fig5c_fig7"; R=os.environ["RESULTS"]
r=pd.concat([pd.read_csv(f"{O}/fig5c_{d}_rows.csv.gz",dtype={"unit":str}) for d in ("dlpfc","seqfish")])
# reproduction check
rc=r[r.method.str.startswith("J_local")]
print("J recompute vs archived (rows=%d): max|iou diff| %.2e, max|jaccard_auc diff| %.2e, max|ap diff| %.2e"%(len(rc),(rc.iou_at_T-rc.arch_iou_at_T).abs().max(),(rc.jaccard_auc-rc.arch_jaccard_auc).abs().max(),(rc.ap-rc.arch_ap).abs().max()))
def agg(d,c): return d.groupby("unit")[c].median().mean()
s=pd.read_csv(R+"/fig5c_jaccard_m1_summary.csv")
a=pd.read_csv(R+"/fig5c_jaccard_m1_interfaces.csv.gz",dtype={"unit":str})
tab=[]
for ds in ("DLPFC","seqFISH"):
    for name,mm in [("J lazy4 ridge1 (recomputed)","J_local_lazy4_ridge1 (recomputed)"),("Jetwork sparse12","Jetwork_sparse12"),("Jetwork dense","Jetwork_dense")]:
        d=r[(r.dataset==ds)&(r.method==mm)]
        tab.append((ds,name,agg(d,"iou_at_T"),agg(d,"jaccard_auc"),agg(d,"ap"),agg(d,"best_iou")))
    for name,mm in [("SpatialDM local Moran","spatialdm_local_moran"),("StarTrail signed","StarTrail signed"),("StarTrail magnitude","StarTrail gradient magnitude")]:
        d=a[(a.dataset==ds)&(a.method==mm)]
        tab.append((ds,name,agg(d,"iou_at_T"),agg(d,"jaccard_auc"),agg(d,"ap"),agg(d,"best_iou")))
    d=r[(r.dataset==ds)&(r.method=="Jetwork_sparse12")]; tab.append((ds,"chance (prevalence)",d.groupby("unit").prevalence.median().mean(),np.nan,np.nan,np.nan))
t=pd.DataFrame(tab,columns=["dataset","method","IoU@T","Jaccard AUC","AP","best IoU"]); t.to_csv(O+"/fig5c_summary.csv",index=False)
print(t.round(4).to_string(index=False))
# per-unit jetwork
u=r[r.method.isin(["Jetwork_sparse12","Jetwork_dense","J_local_lazy4_ridge1 (recomputed)"])].groupby(["dataset","unit","method"])[["iou_at_T","jaccard_auc"]].median().unstack("method").round(4)
u.to_csv(O+"/fig5c_by_unit.csv"); 
# fraction of units where jetwork beats J
for k in ("Jetwork_sparse12","Jetwork_dense"):
    for ds in ("DLPFC","seqFISH"):
        x=u.loc[ds]; print(k,ds,"units IoU > J:",int((x[("iou_at_T",k)]>x[("iou_at_T","J_local_lazy4_ridge1 (recomputed)")]).sum()),"/",len(x))
f=[]
for fn in ("dlpfc151673","seqfish"):
    for e in json.load(open(f"{O}/fig7_{fn}.json")):
        m=e["median_s"]; f.append(dict(unit=e["section"],spots=e["spots"],genes=e["genes"],edges=e["edges"],a0_smooth=m["a0_smooth"],a_allpairs_J=m["a_allpairs_J"],b_build_Q=m["b_build_Q"],c_score_edges=m["c_score_edges"],total=e["total_median_s"]))
f=pd.DataFrame(f); f.to_csv(O+"/fig7_summary.csv",index=False); print(f.round(2).to_string(index=False))
```
