## Supplementary Data S1: StarTrail and Jetwork code, settings and summary tables for "The juxtaposition index J maps where spatial expression domains meet, with a spectral test for every gene pair": pairs_summary.md

## Mean AUROC over units, higher-first (natural direction); leave-one-specimen-out Jetwork
benchmark                                Fig 8 DLPFC layers (touch vs apart) Fig 8 seqFISH contact z (touch vs apart) Fig 8 seqFISH contact rate (touch vs apart) Fig 9 DLPFC (touching vs same) Fig 9 seqFISH embryos (touching vs same)
units                                                                     12                                        3                                           3                             12                                        3
Q_sparse12 [aug panel]                                                 0.404                                    0.429                                       0.621                          0.639                                    0.771
Q_dense [aug panel]                                                    0.386                                    0.402                                       0.571                          0.638                                    0.808
Q_denseP-_sparseT [aug panel]                                            0.4                                     0.37                                       0.575                          0.688                                    0.801
Q_sparse12 [exact-512 panel]                                           0.438                                    0.429                                       0.621                           0.79                                    0.771
Q_dense [exact-512 panel]                                              0.456                                    0.402                                       0.571                           0.75                                    0.808
Q_denseP-_sparseT [exact-512 panel]                                    0.418                                     0.37                                       0.575                          0.785                                    0.801
Q_sparse12 aug: pairs in tie block                                     0.144                                    0.004                                       0.002                          0.222                                    0.035
Q_sparse12 aug: pos-neg comparisons tied                               0.023                                      0.0                                         0.0                          0.055                                    0.001
Q_sparse12 aug: exactly zero                                           0.144                                    0.004                                       0.002                          0.222                                    0.035
Q_dense aug: pairs in tie block                                          0.0                                      0.0                                         0.0                            0.0                                      0.0
exact-512 coverage of pairs                                            0.086                                      1.0                                         1.0                          0.086                                      1.0
J4                                                                     0.445                                    0.316                                         NaN                          0.786                                    0.775
regional J                                                             0.805                                    0.777                                       0.745                          0.217                                    0.228
best published comparator                           smooth_pearson_s16 0.816                 giotto_spatial_cor 0.779                    smooth_pearson_s16 0.763       smooth_pearson_s16 0.787                            pearson 0.785
StarTrail                                                              0.392                                    0.335                                       0.568                          0.902                                    0.789
StarTrail no pre-smoothing                                             0.445                                    0.365                                       0.622                          0.792                                     0.81

## exact-512 panel: pairs scored
                            covered  total   frac
design task                                      
B1     touch_apart             2088  24220  0.086
       touch_apart_or_same     2088  24220  0.086
       touch_same              2088  24220  0.086
C1     touch_apart             3741   3741  1.000
       touch_apart_or_same     3741   3741  1.000
       touch_same              3741   3741  1.000
C2     touch_apart             1605   1605  1.000
       touch_apart_or_same     1605   1605  1.000
       touch_same              1605   1605  1.000

## exact-512: Q_sparse12 vs J4 / regional J on the same covered pairs
                               J4  J_region  Q_sparse12 (exact-512)
design task                                                        
B1     touch_apart          0.413     0.715                   0.438
       touch_apart_or_same  0.528     0.570                   0.521
       touch_same           0.893     0.110                   0.790
C1     touch_apart          0.316     0.777                   0.429
       touch_apart_or_same  0.342     0.746                   0.449
       touch_same           0.775     0.228                   0.771

## Runtime (2 CPUs, one job per dataset)
dlpfc: job wall 26s (data load 7s); per fold fit of the three Q's 1.6s, scoring 485 ms
seqfish: job wall 11s (data load 5s); per fold fit of the three Q's 0.5s, scoring 133 ms
