## Supplementary Data S1: StarTrail and Jetwork code, settings and summary tables for "The juxtaposition index J maps where spatial expression domains meet, with a spectral test for every gene pair": README.md

# Jetwork pair ranking for Fig 8 / Fig 9 (exploratory, J only)

Everything is in this folder (`WORK/results/jetwork_extra/pairs/`); nothing else was touched. Job 50642913 (array of 2: DLPFC, seqFISH); summary job via srun.
Files: `pairs_summary.md` and `table_pairs_fig8_fig9.csv` (main table), `pairs_<design>_metrics_by_unit.csv` (every unit/task/method row incl. tie fractions),
`pairs_<design>_scores.csv.gz` (per-pair Jetwork scores, aug panel), `runtime_*.json`, `run_pairs.py/.sbatch`, `summarize_pairs.py`.

## What was run
- Network: leave-one-specimen-out as in `table_s18.py` (DLPFC: held-out donor, 2 donors train; seqFISH: held-out embryo). Layers, averaging over groups, 12-link walks and T = 0.75 I + 0.25 P+ use the same lines as `fit_networks`;
  for fold 1 of each dataset the sparse Q equals `table_s18.fit_networks(...)['Jetwork']` exactly (max abs diff 0.0). Loaders are the bundle's `loaders.py` on the benchmark data copy; recomputed J4 equals the archived pair-file J4 (max diff 3e-12), so data and graphs are the benchmark's.
- Pair sets and AUROC: the manuscript's own. B1 (DLPFC) and C1 (seqFISH contact z): the regenerated archive pair files `repro/fig9_regen/{B1,C1}_*_pairs_*.csv.gz`; C2 (contact rate): pair sets rebuilt with `c2_pairs` of `benchmark_region_*.py` (counts match the archived per-embryo n_pos / n_neg, asserted).
  AUROC = `roc_auc_score(touch, score)` as in `metric_rows` (ties averaged), higher score first (natural direction), mean over units (12 sections, 3 embryos). Fig 8 = task touch_apart; Fig 9 = touch_same.
- Scores: `Q_sparse12` = the Jetwork matrix entry (Q is not symmetric, so (Q[x,y] + Q[y,x]) / 2 is used, which is the part the edge score uses). `Q_dense` = same pipeline with no 12-link cut in P+ and P- (all positive links, symmetrized, row-normalized; T built from the dense P+).
  `Q_denseP-_sparseT` = dense P- with the 12-link T (extra, since "dense" can be read either way).
- Panels: `exact512` = Table S18's top-512-variance panel of the training specimens. The DLPFC marker pairs mostly lie outside it (only 8.6% of the 24,220 pairs have both genes inside), so the main column is `aug` = exact512 + the benchmark pair genes of the held-out specimen
  (the pair genes are leave-one-donor-out markers from the training donors' layer labels, not from the held-out labels). seqFISH has 351 genes, so both panels are identical there (100% coverage).
- Ties: `frac_pairs_in_tie_block` = share of evaluated pairs whose Q score equals another pair's (all of these are exact zeros); `frac_pos_neg_comparisons_tied` = share of touching-control pair comparisons that are ties.
