## Supplementary Data S1: StarTrail and Jetwork code, settings and summary tables for "The juxtaposition index J maps where spatial expression domains meet, with a spectral test for every gene pair": run_pairs.py

```
"""Fig 8 / Fig 9 pair ranking with Jetwork, leave-one-specimen-out as in table_s18.py (exploratory, J only).
usage: python run_pairs.py dlpfc|seqfish
Scores per benchmark pair (x, y): symmetrized entry of Q = T P- T for
  Q_sparse12        the Table S18 Jetwork (12 strongest links per gene in both layers)
  Q_dense           same pipeline with no 12-link cut in P+ or P- (all positive links, symmetrized, row-normalized)
  Q_denseP-_sparseT dense P- with the 12-link T
Panels: exact512 = table_s18's top-512-by-variance panel of the training specimens (pairs with both genes inside are scored);
        aug = exact512 + the benchmark pair genes of the held-out specimen (all pairs scored)."""
import os
import sys, time, json
from pathlib import Path
import numpy as np, pandas as pd
from scipy import sparse
from sklearn.metrics import roc_auc_score

sys.dont_write_bytecode = True
BUNDLE = os.environ["J_BUNDLE"]
sys.path[:0] = [BUNDLE + "/juxtaposed_python/src", BUNDLE]
import juxtaposed as jx
import jetwork as jw
import loaders
import table_s18 as s18
from scipy.spatial import cKDTree

RESULTS = os.environ["RESULTS"]
OUT = os.environ["JETWORK_DIR"] + "/pairs"
DATA = os.environ["BENCH_COPY"] + "/data"
PAIRS = os.environ["FIG9_REGEN"]
STAMP = "2026-11-22_104504_EST"
design = sys.argv[1]
T0 = time.time()
PANEL, PARTNERS = 512, 12
TASKS = {"touch_apart": ("apart",), "touch_same": ("same",), "touch_apart_or_same": ("same", "apart")}


# ------------------------------------------------------------------ network (Jetwork only, same lines as table_s18.fit_networks)
def fit_layers(training, cols):
    per = []
    for s in training:
        x = s["X"][:, cols].toarray()
        u = jw.smoothed(x, s["graph"])
        zu = jx.standardize(u)
        co = jw._scaled(zu.T @ zu / len(zu))
        o = np.asarray(jx.juxtaposition_matrix(u, s["graph"], scale=0, standardized=True), dtype=float)
        per.append((s["group"], co, jw._scaled(0.5 * (o + o.T))))
    groups = sorted({g for g, _, _ in per})
    avg = lambda k: np.mean([np.mean([t[k] for t in per if t[0] == g], axis=0) for g in groups], axis=0)
    return avg(1), avg(2)


def mix_of(co):
    return sparse.diags(1 - 0.25 * np.asarray(co.sum(axis=1)).ravel()) + 0.25 * co


def networks(co, op):
    G = co.shape[0]
    co12, op12 = jw._walk(co, PARTNERS), jw._walk(op, PARTNERS)
    coD, opD = jw._walk(co, G), jw._walk(op, G)
    m12, mD = mix_of(co12), mix_of(coD)
    return {"Q_sparse12": (m12 @ op12 @ m12).toarray(), "Q_dense": (mD @ opD @ mD).toarray(),
            "Q_denseP-_sparseT": (m12 @ opD @ m12).toarray()}


# ------------------------------------------------------------------ evaluation (metric_rows logic of benchmark_region_*.py)
def tie_stats(score, target):
    _, inv, cnt = np.unique(score, return_inverse=True, return_counts=True)
    in_block = (cnt[inv] > 1).mean()
    npos, nneg = target.sum(), (~target).sum()
    pos_c = np.bincount(inv[target], minlength=len(cnt)); neg_c = np.bincount(inv[~target], minlength=len(cnt))
    return float(in_block), float((pos_c * neg_c).sum() / (npos * nneg)), float((score == 0).mean())


def evaluate(pf, cols, covered, meta):
    rows = []
    for task, controls in TASKS.items():
        use = pf.pair_class.isin(("touch",) + controls).to_numpy()
        if task == "touch_apart_or_same":
            use &= ~pf.duplicated(["gene_x", "gene_y"]).to_numpy()
        df, cov = pf[use], covered[use]
        target_all = (df.pair_class == "touch").to_numpy()
        if np.unique(target_all).size < 2:
            continue
        for name in cols:
            sc = df[name].to_numpy(dtype=float)
            ok = cov & np.isfinite(sc)
            t = target_all[ok]
            if np.unique(t).size < 2:
                continue
            tie_pairs, tie_pn, zero = tie_stats(sc[ok], t)
            rows.append(dict(**meta, task=task, method=name, n_pos=int(t.sum()), n_neg=int((~t).sum()),
                             n_pos_all=int(target_all.sum()), n_neg_all=int((~target_all).sum()),
                             auroc=roc_auc_score(t, sc[ok]), frac_pairs_in_tie_block=tie_pairs,
                             frac_pos_neg_comparisons_tied=tie_pn, frac_zero=zero))
    return rows


def gaussian_knn8(coords, k=8):          # bench_gold_accuracy.gaussian_knn8
    n = len(coords)
    dists, idx = cKDTree(coords).query(coords, k=k + 1)
    sigma = float(np.median(dists[:, 1:]))
    w = np.exp(-0.5 * (dists[:, 1:].ravel() / sigma) ** 2)
    a = sparse.csr_matrix((w, (np.repeat(np.arange(n), k), idx[:, 1:].ravel())), shape=(n, n))
    a = 0.5 * (a + a.T); a.setdiag(0); a.eliminate_zeros()
    return a.tocsr()


def c2_pair_sets(x, genes, labels, a):   # c2_pairs of benchmark_region_*.py (uses jx.standardize)
    z = jx.standardize(x)
    types = [ct for ct, n in pd.Series(labels).value_counts().items() if n >= 100]
    markers = []
    for ct in types:
        within = labels == ct
        diff = z[within].mean(0) - z[~within].mean(0)
        markers.append([i for i in np.argsort(diff)[::-1][:3] if diff[i] > 1.0])
    ids = pd.Categorical(labels, categories=types).codes.astype(int)
    coo = a.tocoo()
    ok = (ids[coo.row] >= 0) & (ids[coo.col] >= 0)
    contacts = np.zeros((len(types), len(types)))
    np.add.at(contacts, (ids[coo.row[ok]], ids[coo.col[ok]]), 1.)
    size = np.bincount(ids[ids >= 0], minlength=len(types))
    rates = contacts / np.sqrt(np.outer(size, size))
    sets = {"touch": set(), "apart": set(), "same": set()}
    for i, gi in enumerate(markers):
        for k, gene in enumerate(gi):
            for g in gi[k + 1:]:
                sets["same"].add(tuple(sorted((gene, g))))
        for j in range(i + 1, len(types)):
            kind = "touch" if rates[i, j] >= .15 else "apart" if rates[i, j] <= .01 else None
            if kind:
                sets[kind].update(tuple(sorted((u, v))) for u in gi for v in markers[j] if u != v)
    sets["apart"] -= sets["touch"]; sets["same"] -= sets["touch"]
    return pd.concat([pd.DataFrame([(genes[i], genes[j]) for i, j in sorted(v)], columns=["gene_x", "gene_y"]).assign(pair_class=k)
                      for k, v in sets.items()], ignore_index=True)


# ------------------------------------------------------------------ data
t = time.time()
if design == "dlpfc":
    sections = loaders.dlpfc(DATA + "/dlpfc")
else:
    sections = loaders.seqfish(DATA + "/seqfish")
sections = s18.align_genes(sections)
t_load = time.time() - t
genes = sections[0]["genes"]
gidx = {g: k for k, g in enumerate(genes)}
print(design, "loaded", len(sections), "sections,", len(genes), "genes", f"{t_load:.0f}s", flush=True)
by_name = {s["section"]: s for s in sections}
groups = sorted({s["group"] for s in sections})
ref = pd.read_csv(RESULTS + "/fig8_9_metrics_by_unit.csv", dtype={"unit": str})

def pairs_for(s):
    """list of (design_tag, unit, DataFrame with gene_x, gene_y, pair_class and (B1/C1) every archived method's score)"""
    if design == "dlpfc":
        pf = pd.read_csv(f"{PAIRS}/B1_{s['section']}_pairs_{STAMP}.csv.gz", dtype={"unit": str})
        return [("B1", s["section"], pf)]
    pf = pd.read_csv(f"{PAIRS}/C1_{s['section']}_pairs_{STAMP}.csv.gz", dtype={"unit": str})
    x = s["X"].toarray()
    c2 = c2_pair_sets(x, genes, s["annotation"].reindex(s["sites"]).to_numpy(), gaussian_knn8(s["xy"]))
    r = ref[(ref.design == "C2") & (ref.unit == s["section"]) & (ref.task == "touch_apart") & (ref.method == "J_region")]
    n_t, n_a = int((c2.pair_class == "touch").sum()), int((c2.pair_class == "apart").sum())
    assert (n_t, n_a) == (int(r.n_pos.iloc[0]), int(r.n_neg.iloc[0])), (s["section"], n_t, n_a, r.n_pos.iloc[0], r.n_neg.iloc[0])
    return [("C1", s["section"], pf), ("C2", s["section"], c2)]

pair_sets = {s["section"]: pairs_for(s) for s in sections}
meth_cols = {}
for sec, lst in pair_sets.items():
    for tag, unit, pf in lst:
        meth_cols[tag] = [c for c in pf.columns if c not in ("gene_x", "gene_y", "layer_x", "layer_y", "layer_distance", "type_x", "type_y", "contact_z",
                                                              "pair_class", "design", "unit", "tissue") and pd.api.types.is_numeric_dtype(pf[c])]
# validate data/graph equivalence: recompute J4 for the first unit and compare with the archived pair file
s0 = sections[0]; tag0, u0, pf0 = pair_sets[s0["section"]][0]
nm = np.union1d(pf0.gene_x, pf0.gene_y); cc = np.array([gidx[g] for g in nm])
j4 = jx.juxtaposition_matrix(s0["X"][:, cc].toarray(), s0["graph"], scale=4)
look = {g: k for k, g in enumerate(nm)}
d = np.abs(j4[[look[g] for g in pf0.gene_x], [look[g] for g in pf0.gene_y]] - pf0.J4.to_numpy()).max()
print("data check: max |J4 recomputed - archived| =", d, flush=True)
assert d < 1e-8

rows, pair_out, timing = [], [], []
for fold, g in enumerate(groups):
    train = [s for s in sections if s["group"] != g]
    test = [s for s in sections if s["group"] == g]
    exact = s18.ranked_genes(train)[:PANEL]
    need = sorted({gidx[n] for s in test for _, _, pf in pair_sets[s["section"]] for n in pd.concat([pf.gene_x, pf.gene_y]).unique() if n in gidx} - set(exact))
    panels = {"exact512": exact, "aug": np.r_[exact, np.array(need, dtype=int)]}
    for pname, cols in panels.items():
        t = time.time(); co, op = fit_layers(train, cols); Q = networks(co, op); t_fit = time.time() - t
        if fold == 0 and pname == "exact512":     # exactness check against table_s18.fit_networks (all four networks are fitted there)
            ref_q = s18.fit_networks(train, cols, PARTNERS)["Jetwork"]
            print("table_s18 check: max |Q_sparse12 - fit_networks['Jetwork']| =", np.abs(Q["Q_sparse12"] - ref_q).max(), flush=True)
            assert np.abs(Q["Q_sparse12"] - ref_q).max() < 1e-12
        pos = {int(c): k for k, c in enumerate(cols)}
        t = time.time()
        for s in test:
            for tag, unit, pf in pair_sets[s["section"]]:
                pf = pf.copy()
                ix = np.array([pos.get(gidx.get(n, -1), -1) for n in pf.gene_x]); iy = np.array([pos.get(gidx.get(n, -1), -1) for n in pf.gene_y])
                covered = (ix >= 0) & (iy >= 0)
                for qn, M in Q.items():
                    pf[qn] = np.where(covered, 0.5 * (M[np.where(covered, ix, 0), np.where(covered, iy, 0)] + M[np.where(covered, iy, 0), np.where(covered, ix, 0)]), np.nan)
                meta = dict(design=tag, unit=unit, held_out_group=g, panel=pname, panel_genes=len(cols), pairs_total=len(pf), pairs_covered=int(covered.sum()))
                rows += evaluate(pf, list(Q), covered, meta)
                if pname == "exact512":     # comparators on exactly the pairs Jetwork could score (full set when everything is covered)
                    mc = meth_cols.get(tag, [])
                    if mc:
                        rows += [dict(r, panel="exact512_subset_comparator") for r in evaluate(pf, mc, covered, meta)]
                else:
                    pf["_unit"] = unit
                    pair_out.append(pf[["gene_x", "gene_y", "pair_class", *Q]].assign(design=tag, unit=unit))
                    if mc := meth_cols.get(tag, []):
                        rows += [dict(r, panel="full_comparator") for r in evaluate(pf, mc, np.ones(len(pf), bool), meta)]
        timing.append(dict(held_out=g, panel=pname, panel_genes=len(cols), fit_all_three_Q_s=t_fit, score_s=time.time() - t, train_sections=len(train)))
        print(g, pname, f"{time.time()-T0:.0f}s", flush=True)
res = pd.DataFrame(rows)
res.to_csv(f"{OUT}/pairs_{design}_metrics_by_unit.csv", index=False)
pd.concat(pair_out).to_csv(f"{OUT}/pairs_{design}_scores.csv.gz", index=False)
json.dump(dict(design=design, job_wall_s=time.time() - T0, load_s=t_load, folds=timing), open(f"{OUT}/runtime_{design}.json", "w"), indent=1)
print("done", time.time() - T0)
```
