## Supplementary Data S1: StarTrail and Jetwork code, settings and summary tables for "The juxtaposition index J maps where spatial expression domains meet, with a spectral test for every gene pair": summarize_pairs.py

```
import os
import json
import numpy as np, pandas as pd
RESULTS = os.environ["RESULTS"]; OUT = os.environ["JETWORK_DIR"] + "/pairs"
pd.set_option("display.width", 280, "display.max_columns", 40)
r = pd.concat([pd.read_csv(f"{OUT}/pairs_{d}_metrics_by_unit.csv", dtype={"unit": str}) for d in ("dlpfc", "seqfish")], ignore_index=True)
ref = pd.read_csv(RESULTS + "/fig8_9_metrics_by_unit.csv", dtype={"unit": str})
sm = pd.read_csv(RESULTS + "/summary_table.csv")
cells = [("Fig 8 DLPFC layers (touch vs apart)", "B1", "touch_apart", sm.iloc[27]), ("Fig 8 seqFISH contact z (touch vs apart)", "C1", "touch_apart", sm.iloc[28]),
         ("Fig 8 seqFISH contact rate (touch vs apart)", "C2", "touch_apart", sm.iloc[29]), ("Fig 9 DLPFC (touching vs same)", "B1", "touch_same", sm.iloc[30]),
         ("Fig 9 seqFISH embryos (touching vs same)", "C1", "touch_same", sm.iloc[31])]
rows = []
for label, des, task, srow in cells:
    def mean(df, **kw):
        q = df[(df.design == des) & (df.task == task)]
        for k, v in kw.items(): q = q[q[k] == v]
        return q
    row = {"benchmark": label, "units": ref[(ref.design == des) & (ref.task == task) & (ref.method == "J_region")].unit.nunique()}
    for pn, tag in (("aug", "aug panel"), ("exact512", "exact-512 panel")):
        for qn in ("Q_sparse12", "Q_dense", "Q_denseP-_sparseT"):
            q = mean(r, panel=pn, method=qn)
            if len(q): row[f"{qn} [{tag}]"] = q.auroc.mean()
    q = mean(r, panel="aug", method="Q_sparse12")
    row["Q_sparse12 aug: pairs in tie block"] = q.frac_pairs_in_tie_block.mean(); row["Q_sparse12 aug: pos-neg comparisons tied"] = q.frac_pos_neg_comparisons_tied.mean()
    row["Q_sparse12 aug: exactly zero"] = q.frac_zero.mean()
    q = mean(r, panel="aug", method="Q_dense"); row["Q_dense aug: pairs in tie block"] = q.frac_pairs_in_tie_block.mean()
    q = mean(r, panel="exact512", method="Q_sparse12"); row["exact-512 coverage of pairs"] = (q.pairs_covered.sum() / q.pairs_total.sum()) if len(q) else np.nan
    for m, nm in (("J4", "J4"), ("J_region", "regional J")):
        q = ref[(ref.design == des) & (ref.task == task) & (ref.method == m)]
        if len(q): row[nm] = q.auroc.mean()
    row["best published comparator"] = f"{srow.best_published_comparator} {srow.best_published_value:.3f}"
    for m, nm in (("StarTrail", "StarTrail"), ("StarTrail [no pre-smoothing]", "StarTrail no pre-smoothing")):
        q = ref[(ref.design == des) & (ref.task == task) & (ref.method == m)]
        if len(q): row[nm] = q.auroc.mean()
    rows.append(row)
t = pd.DataFrame(rows).set_index("benchmark"); t.to_csv(OUT + "/table_pairs_fig8_fig9.csv")
out = ["## Mean AUROC over units, higher-first (natural direction); leave-one-specimen-out Jetwork", t.round(3).T.to_string()]
# unit-level spread and the covered-subset comparison
sub = r[r.panel == "exact512_subset_comparator"].copy()
cov = r[(r.panel == "exact512") & (r.method == "Q_sparse12")].groupby(["design", "task"]).agg(covered=("pairs_covered", "sum"), total=("pairs_total", "sum"))
out += ["\n## exact-512 panel: pairs scored", cov.assign(frac=lambda d: d.covered / d.total).round(3).to_string()]
js = sub[sub.method.isin(["J4", "J_region"])].groupby(["design", "task", "method"]).auroc.mean().unstack().round(3)
qs = r[(r.panel == "exact512") & (r.method == "Q_sparse12")].groupby(["design", "task"]).auroc.mean().round(3).rename("Q_sparse12 (exact-512)")
out += ["\n## exact-512: Q_sparse12 vs J4 / regional J on the same covered pairs", js.join(qs).to_string()]
rt = [json.load(open(f"{OUT}/runtime_{d}.json")) for d in ("dlpfc", "seqfish")]
out += ["\n## Runtime (2 CPUs, one job per dataset)"] + [f"{x['design']}: job wall {x['job_wall_s']:.0f}s (data load {x['load_s']:.0f}s); per fold fit of the three Q's {np.mean([f['fit_all_three_Q_s'] for f in x['folds']]):.1f}s, scoring {np.mean([f['score_s'] for f in x['folds']])*1e3:.0f} ms" for x in rt]
open(OUT + "/pairs_summary.md", "w").write("\n".join(out) + "\n"); print("\n".join(out))
```
