## Supplementary Data S1: StarTrail and Jetwork code, settings and summary tables for "The juxtaposition index J maps where spatial expression domains meet, with a spectral test for every gene pair": check_identity.py

```
"""Numerical check that version A (genes {x,y}) reduces to the one-step signed product, on synthetic scenes
covering all three branches of the closed form (the real-scene branch counts are logged by the 5A/5B jobs)."""
import numpy as np, pandas as pd
from pw_common import *

gj = load_graphj()
rng = np.random.default_rng(1)
rows = []
for trial in range(60):
    n = 1500
    xy = rng.uniform(size=(n, 2)) * 0.4
    adj, i, j = gj.spatial_graph(xy, neighbors=8, radius=np.inf)
    # random mix of shared smooth signal (co-expression sign) and an edge-opposed step (J sign)
    a, b = rng.normal(size=2)
    s = np.sin(6 * xy[:, 0]) + 0.3 * np.cos(9 * xy[:, 1])
    step = np.sign(xy[:, 0] - 0.2)
    x = a * s + 1.0 * step + 0.7 * rng.normal(size=n)
    y = b * s + rng.choice([-1, 1]) * step + 0.7 * rng.normal(size=n)
    if trial % 3 == 2:   # shared smooth signal + rough anti-phase component: positive co-expression AND positive J
        rr = rng.normal(size=n)
        x, y = 4 * s + rr, 4 * s - rr
    r = case_of_pair(np.column_stack([x, y]), adj)
    sc, nd = r["score"], r["neg_dxdy"]
    rows.append(dict(trial=trial, case=r["case"], J_xy=r["J_xy"], co_xy=r["co_xy"], q01=r["q01"], q00=r["q00"],
                     max_abs_err_closed_form=r["max_abs_err"],
                     spearman_vs_neg_dxdy=(np.nan if sc.std() == 0 else pd.Series(sc).corr(pd.Series(nd), method="spearman")),
                     pearson_vs_neg_dxdy=(np.nan if sc.std() == 0 else np.corrcoef(sc, nd)[0, 1]),
                     ratio_to_neg_dxdy=(np.nan if sc.std() == 0 else float(np.polyfit(nd, sc, 1)[0]))))
d = pd.DataFrame(rows)
d.to_csv(OUT + "/identity_check_synthetic.csv", index=False)
pd.set_option("display.width", 200)
print(d.groupby("case").agg(n=("trial", "size"), worst_err=("max_abs_err_closed_form", "max"),
                            q01=("q01", "mean"), q00=("q00", "mean"),
                            min_pearson=("pearson_vs_neg_dxdy", "min"), min_spearman=("spearman_vs_neg_dxdy", "min"),
                            slope=("ratio_to_neg_dxdy", "mean")).to_string())
```
