## Supplementary Data S1: StarTrail and Jetwork code, settings and summary tables for "The juxtaposition index J maps where spatial expression domains meet, with a spectral test for every gene pair": pairwise_aug_summary.md

checks vs earlier runs: A (pair only) rows 3456 max|AP diff| 2.2e-16; oracle metagene scenes 384 max|AP diff| 4.4e-16

## IoU at true size (median per section, mean over 12)
beta                      1.0     2.0     3.0
variant                                      
A                      0.0112  0.1606  0.4674
B                      0.0087  0.3038  0.6478
C                      0.0016  0.0252  0.0888
oracle_metagene_1step  0.1032  0.5407  0.7143

## AP
beta                      1.0     2.0     3.0
variant                                      
A                      0.0179  0.2127  0.6702
B                      0.0212  0.4061  0.8629
C                      0.0136  0.0414  0.1232
oracle_metagene_1step  0.1254  0.7596  0.9216

## Version B partner selection (per focal gene; at most 2 same-layer markers exist in the panel, so max precision at 12 partners is 2/12)
beta                           1.0       2.0       3.0
pairs                     1152.000  1152.000  1152.000
partners_per_gene           11.875    11.681    11.734
precision_same_layer         0.168     0.171     0.170
recall_of_2_same_layer       0.999     1.000     1.000
frac_opposite_focal          0.021     0.007     0.002
frac_other_layer_markers     0.045     0.007     0.002
frac_bg_random               0.223     0.177     0.137
frac_bg_smooth               0.543     0.638     0.688
both_correct_pairs           0.997     1.000     1.000
mean_panel_genes            69.500    69.500    69.500
mean_other_marker_genes     13.500    13.500    13.500

B gene-set size (genes in the Jetwork fit): min/mean/max 16/21.6/26

## Background field settings per section (layer width in hops, heat steps, corr at that width)
section  layer_width_hops  smooth_heat_steps  corr_at_width
 151507             10.90                128           0.35
 151508             12.30                128           0.29
 151509              8.79                 64           0.29
 151510              8.01                 64           0.40
 151669             15.84                400           0.22
 151670             11.49                128           0.31
 151671             14.14                256           0.41
 151672             16.47                256           0.33
 151673             11.83                400           0.34
 151674             11.46                128           0.32
 151675             10.33                128           0.34
 151676             10.63                128           0.43

## Runtime (1 CPU per array task)
job wall 12-23s per section (210 CPU-s total, 3456 pairs, 384 scenes)
per pair: A 15 ms, B (partner search + fit) 22 ms; per scene: C (full panel fit) 69 ms, oracle metagene 1 ms
