## Supplementary Data S1: StarTrail and Jetwork code, settings and summary tables for "The juxtaposition index J maps where spatial expression domains meet, with a spectral test for every gene pair": pairwise_augk_summary.md

check: B_k12 vs earlier B rows 3456, max|AP diff| 0.0e+00, max|IoU diff| 0.0e+00

## IoU at true size (median per section, mean over 12)
beta                                                             1.0     2.0     3.0
variant                                                                             
A                                                             0.0112  0.1606  0.4674
B_k2                                                          0.0663  0.5333  0.7149
B_k4                                                          0.0383  0.4872  0.7041
B_k8                                                          0.0157  0.3896  0.6780
B_k12                                                         0.0087  0.3038  0.6478
B_thr0.3                                                      0.0058  0.4469  0.7042
B_thr0.5                                                      0.0334  0.5256  0.7117
combined_thr0.5_J_lazy4_ridge1                                0.2168  0.3239  0.3405
combined_thr0.5_neg_dAdB_1step                                0.0611  0.5256  0.7096
oracle metagene J lazy4 ridge1 (true groups, from 3rd check)  0.2720  0.3284  0.3412
oracle metagene -dAdB 1step (true groups)                     0.1032  0.5407  0.7143

## AP
beta                                                             1.0     2.0     3.0
variant                                                                             
A                                                             0.0179  0.2127  0.6702
B_k2                                                          0.0815  0.7528  0.9216
B_k4                                                          0.0480  0.6921  0.9120
B_k8                                                          0.0272  0.5332  0.8878
B_k12                                                         0.0212  0.4061  0.8629
B_thr0.3                                                      0.0173  0.6309  0.9106
B_thr0.5                                                      0.0446  0.7447  0.9208
combined_thr0.5_J_lazy4_ridge1                                0.3139  0.4835  0.4981
combined_thr0.5_neg_dAdB_1step                                0.0700  0.7381  0.9178
oracle metagene J lazy4 ridge1 (true groups, from 3rd check)  0.4151  0.4927  0.5010
oracle metagene -dAdB 1step (true groups)                     0.1254  0.7596  0.9216

## Partner selection per focal gene (recall = share of the 2 same-layer markers found; precision = same-layer share of kept partners)
               partners_kept  precision  recall  frac_background  frac_other_layer_marker  min_kept  max_kept
rule     beta                                                                                                
B_k12    1.0          11.875      0.168   0.999            0.766                    0.045         3        12
         2.0          11.681      0.171   1.000            0.815                    0.007         3        12
         3.0          11.734      0.170   1.000            0.825                    0.002         3        12
B_k2     1.0           2.000      0.990   0.990            0.008                    0.002         2         2
         2.0           2.000      1.000   1.000            0.000                    0.000         2         2
         3.0           2.000      1.000   1.000            0.000                    0.000         2         2
B_k4     1.0           3.996      0.500   0.999            0.481                    0.015         3         4
         2.0           3.996      0.500   1.000            0.498                    0.001         3         4
         3.0           3.999      0.500   1.000            0.500                    0.000         3         4
B_k8     1.0           7.957      0.251   0.999            0.703                    0.033         3         8
         2.0           7.902      0.253   1.000            0.739                    0.004         3         8
         3.0           7.936      0.252   1.000            0.746                    0.001         3         8
B_thr0.3 1.0          28.023      0.071   1.000            0.796                    0.099         2        65
         2.0           5.047      0.396   1.000            0.600                    0.003         2        20
         3.0           3.483      0.574   1.000            0.426                    0.000         2        10
B_thr0.5 1.0           6.757      0.295   0.998            0.605                    0.076         1        49
         2.0           2.130      0.939   1.000            0.061                    0.000         2         5
         3.0           2.100      0.952   1.000            0.048                    0.000         2         4

## Runtime (1 CPU per array task)
job wall 15-34s per section (261 CPU-s total, 3456 pairs)
Jetwork fits for all six partner rules 47 ms/pair (identical gene sets reused within a scene); combined metagene scores 7 ms/pair
