## Supplementary Data S1: StarTrail and Jetwork code, settings and summary tables for "The juxtaposition index J maps where spatial expression domains meet, with a spectral test for every gene pair": pairwise_followup_summary.md

## Fig 5B follow-up: IoU at true interface size (median per section, mean over 12 sections)
beta                                                  1.0     2.0     3.0
A (pair, 2 genes)                                  0.0112  0.1606  0.4674
B=C (6 marker genes)                               0.0675  0.5333  0.7149
pooled J lazy4 ridge1: mean                        0.2835  0.3456  0.3625
pooled J lazy4 ridge1: mean of positive parts      0.2839  0.3456  0.3625
pooled J heat1 (no ridge): mean                    0.1974  0.3060  0.3027
pooled J heat1 (no ridge): mean of positive parts  0.1872  0.3060  0.3027
pooled Q: mean                                     0.0847  0.3760  0.4174
pooled Q: mean of positive parts                   0.0311  0.3694  0.4171
pooled |grad diff|: mean                           0.0101  0.3160  0.4262
B_real (in-sample, real HVG partners)              0.0067  0.0364  0.0886
J_local_lazy4_ridge1 (per pair, published)         0.1867  0.2949  0.3201

## AP
beta                                                  1.0     2.0     3.0
A (pair, 2 genes)                                  0.0179  0.2127  0.6702
B=C (6 marker genes)                               0.0818  0.7528  0.9216
pooled J lazy4 ridge1: mean                        0.4261  0.5136  0.5336
pooled J lazy4 ridge1: mean of positive parts      0.4261  0.5136  0.5336
pooled J heat1 (no ridge): mean                    0.2630  0.4611  0.4561
pooled J heat1 (no ridge): mean of positive parts  0.2438  0.4615  0.4561
pooled Q: mean                                     0.1182  0.5524  0.6149
pooled Q: mean of positive parts                   0.0547  0.5396  0.6143
pooled |grad diff|: mean                           0.0278  0.4720  0.6604
B_real (in-sample, real HVG partners)              0.0181  0.0444  0.1042
J_local_lazy4_ridge1 (per pair, published)         0.2543  0.4453  0.4781

Pooled |grad diff| mean == posmean (non-negative map): True

B_real set size (genes in the Jetwork): {'min': 18.0, 'mean': 23.9, 'max': 26.0}; partners per gene mean x/y 12.0/12.0; shared partners mean 2.1
Real B maps differ per pair (distinct AP values per scene, mean count): 8.98

## Runtime (1 CPU per array task)
12 array tasks, job wall 6-14s each (124 CPU-s total); HVG selection + smoothing 2000 genes 0.8s/section; real B 27 ms/pair (partner search + Jetwork fit + scoring, 3456 pairs); pooled baselines 36 ms/scene
