## Supplementary Data S1: StarTrail and Jetwork code, settings and summary tables for "The juxtaposition index J maps where spatial expression domains meet, with a spectral test for every gene pair": pairwise_holdout_summary.md

## Fig 5B checks 3: IoU at true size
beta                                1.0     2.0     3.0
variant                                                
A                                0.0112  0.1606  0.4674
metagene_neg_dAdB_raw            0.0295  0.2389  0.6332
metagene_neg_dAdB_1step          0.1032  0.5407  0.7143
metagene_J_heat1                 0.1071  0.2287  0.2271
metagene_J_lazy4_ridge1          0.2720  0.3284  0.3412
pooled_J_lazy4_ridge1_mean       0.2835  0.3456  0.3625
pooled_J_s1_mean                 0.1974  0.3060  0.3027
pooled_Q_mean                    0.0847  0.3760  0.4174
pooled_absgrad_mean              0.0101  0.3160  0.4262
B=C in-sample (run_5b)           0.0675  0.5333  0.7149
C_heldout_replicate              0.0680  0.5370  0.7171
C_heldout_donor                  0.0535  0.5413  0.7149
J_local_lazy4_ridge1 (per pair)  0.1867  0.2949  0.3201

## AP
beta                                1.0     2.0     3.0
variant                                                
A                                0.0179  0.2127  0.6702
metagene_neg_dAdB_raw            0.0392  0.3388  0.8359
metagene_neg_dAdB_1step          0.1254  0.7596  0.9216
metagene_J_heat1                 0.1335  0.3383  0.3518
metagene_J_lazy4_ridge1          0.4151  0.4927  0.5010
pooled_J_lazy4_ridge1_mean       0.4261  0.5136  0.5336
pooled_J_s1_mean                 0.2630  0.4611  0.4561
pooled_Q_mean                    0.1182  0.5524  0.6149
pooled_absgrad_mean              0.0278  0.4720  0.6604
B=C in-sample (run_5b)           0.0818  0.7528  0.9216
C_heldout_replicate              0.0847  0.7569  0.9217
C_heldout_donor                  0.0694  0.7603  0.9217
J_local_lazy4_ridge1 (per pair)  0.2543  0.4453  0.4781

in-sample B=C reproduced inside this job vs run_5b: rows 384, max |AP diff| 0.0e+00, max |IoU diff| 0.0e+00
scenes scored: 384 ({1.0: 128, 2.0: 128, 3.0: 128}); donor-held-out training scenes per target (same beta+interface, other donors): min/mean/max [8, 14.0, 16]

## Runtime (1 CPU, single job)
{
 "job_wall_s": 48.088,
 "scene_generation_s": 3.91,
 "scenes": 384,
 "metagene_s_per_scene": 0.003,
 "insample_fit_apply_s_per_scene": 0.013,
 "heldout_replicate_s_per_scene": 0.013,
 "heldout_donor_s_per_scene": 0.071,
 "donor_training_scenes_min_mean_max": [
  8,
  14.0,
  16
 ]
}
