## Supplementary Data S1: StarTrail and Jetwork code, settings and summary tables for "The juxtaposition index J maps where spatial expression domains meet, with a spectral test for every gene pair": pairwise_summary.md

## Fig 5A: median AP over 16 replicates (4 strata)
|                                   |   A pair only |   B pair+partners |   C full panel |   J ridge1/lazy4 (published) |   J no ridge (published) |   Q = signed_gradient (published) |   |grad diff| = unsigned_gradient (published) |   LIANA+ Pearson (published) |   StarTrail signed, pre-smoothed |   StarTrail signed, no pre-smoothing |   prevalence |
|:----------------------------------|--------------:|------------------:|---------------:|-----------------------------:|-------------------------:|----------------------------------:|----------------------------------------------:|-----------------------------:|---------------------------------:|-------------------------------------:|-------------:|
| ('Zhuang-ABCA-3.012', 'moderate') |        0.2841 |            0.2841 |         0.2841 |                       0.3792 |                   0.2497 |                            0.4036 |                                        0.4231 |                       0.2629 |                           0.2237 |                               0.1169 |       0.0011 |
| ('Zhuang-ABCA-3.012', 'sparse')   |        0.0593 |            0.0593 |         0.0593 |                       0.3291 |                   0.1865 |                            0.3633 |                                        0.3725 |                       0.2012 |                           0.0785 |                               0.0235 |       0.0011 |
| ('Zhuang-ABCA-4.002', 'moderate') |        0.2926 |            0.2926 |         0.2926 |                       0.3604 |                   0.2259 |                            0.3784 |                                        0.3926 |                       0.2032 |                           0.3181 |                               0.112  |       0.0012 |
| ('Zhuang-ABCA-4.002', 'sparse')   |        0.0694 |            0.0694 |         0.0694 |                       0.301  |                   0.1249 |                            0.3387 |                                        0.3461 |                       0.1441 |                           0.1253 |                               0.0223 |       0.0012 |
| ('MEDIAN OF 4 STRATA', '')        |        0.1767 |            0.1767 |         0.1767 |                       0.3448 |                   0.2062 |                            0.3709 |                                        0.3825 |                       0.2022 |                           0.1745 |                               0.0677 |       0.0011 |

Scene check: my regenerated scenes reproduce the private reproduction repro/fig5a_run/results/heldout/heldout_replicates.csv exactly (max |AP diff| = 0 over all 64 replicate x method rows for j, j_regularized, signed_gradient, unsigned_gradient at scale 4). Versus the published local_replicates.csv the 16-rep medians differ by at most 9.0e-05 (j_regularized), 1.8e-04 (j), 3.5e-04 (signed_gradient); the published columns are shown in the table.

Closed-form branch of version A per scene (all 384 scenes: 2 sections x 2 regimes x 16 reps x 6 scenarios):
case           a_J_nonpositive  b_J_pos_co_nonpos  c_J_pos_co_pos
scenario                                                         
broad                       33                 31               0
concordant                  61                  0               3
focal_opposed                8                 56               0
independent                 37                 27               0
staggered                   31                 33               0
unilateral                  38                  0              26
max |score - closed form| over all scenes: 1.78e-15
Edge-level Spearman, A vs -dx*dy (scenes with a non-constant score): {'count': 176.0, 'min': 0.808, 'mean': 0.9722}
Edge-level Spearman, A vs signed_gradient (scale 4) / vs j (scale 4), mean by branch:
                   edge_spearman_vs_neg_dxdy  edge_spearman_vs_signed_gradient4  edge_spearman_vs_j4
case                                                                                                
a_J_nonpositive                          NaN                                NaN                  NaN
b_J_pos_co_nonpos                      1.000                              0.184                0.201
c_J_pos_co_pos                         0.831                              0.162                0.175

## Fig 5B: IoU at true interface size (median per section, mean over 12 sections)
      A pair only  B pair+partners  C full panel  J ridge1/lazy4 (recomputed here)  J ridge1/lazy4 (published)  J no ridge, 1 step (published)  Q (published)  |grad diff| (published)  LIANA+ Pearson, negated (published)  StarTrail signed, pre-smoothed  StarTrail signed, no pre-smoothing
beta                                                                                                                                                                                                                                                                                           
1.0        0.0112           0.0675        0.0675                            0.1867                      0.1867                          0.0257         0.0116                   0.0063                               0.0676                          0.0711                              0.0646
2.0        0.1606           0.5333        0.5333                            0.2949                      0.2949                          0.1346         0.1832                   0.1478                               0.2091                          0.0513                              0.2471
3.0        0.4674           0.7149        0.7149                            0.3201                      0.3201                          0.2040         0.3541                   0.3724                               0.2270                          0.0288                              0.2829

## Fig 5B: AP (median per section, mean over 12 sections)
      A pair only  B pair+partners  C full panel  J ridge1/lazy4 (recomputed here)  J ridge1/lazy4 (published)  J no ridge, 1 step (published)  Q (published)  |grad diff| (published)  LIANA+ Pearson, negated (published)  StarTrail signed, pre-smoothed  StarTrail signed, no pre-smoothing
beta                                                                                                                                                                                                                                                                                           
1.0        0.0179           0.0818        0.0818                            0.2543                      0.2543                          0.0373         0.0290                   0.0214                               0.0797                          0.1452                              0.0774
2.0        0.2127           0.7528        0.7528                            0.4453                      0.4453                          0.1795         0.2475                   0.1999                               0.3122                          0.1408                              0.3584
3.0        0.6702           0.9216        0.9216                            0.4781                      0.4781                          0.2981         0.5253                   0.5527                               0.3510                          0.1174                              0.4208

Scene check (recomputed vs published J_local_lazy4_ridge1, row level): rows joined 3456 of 3456; max |AP diff| 2.22e-16, max |IoU diff| 0.00e+00

Version A closed-form branch, 5B pairs:
case  a_J_nonpositive  b_J_pos_co_nonpos  c_J_pos_co_pos
beta                                                    
1.0               654                149             349
2.0                67                531             554
3.0                 1                798             353
max |score - closed form|: 1.78e-15
Mean edge-level Spearman of A vs Q_s1 / vs J_s1 / vs -dxdy by branch:
                   spearman_vs_Q_s1  spearman_vs_J_s1  spearman_vs_neg_dxdy
case                                                                       
a_J_nonpositive                 NaN               NaN                   NaN
b_J_pos_co_nonpos             0.537             0.532                 1.000
c_J_pos_co_pos                0.462             0.466                 0.815

Version B gene-set size distribution (5B, 6-gene panel): {6: 3456}; B == C in 100.0% of pairs
Version C is pair-agnostic: identical map for all 9 pairs in a scene (yes by construction; nunique ap per scene/interface/beta/rep = 1).

## Runtime (1 CPU each)
5A: job wall 39s for 384 scenes; Jetwork A (incl. closed-form check) 36 ms/scene vs published-style J edge scores (6 methods, 4 diffusion steps) 6 ms/scene
5B: per-section job wall 10-18s (12 array tasks, total 165 CPU-s); Jetwork A 22 ms/pair (incl. closed-form check); B+C network fits 6s total over 384 scenes
