## Supplementary Data S1: StarTrail and Jetwork code, settings and summary tables for "The juxtaposition index J maps where spatial expression domains meet, with a spectral test for every gene pair": pw_common.py

```
"""Pair-specific Jetwork helpers (exploratory, J only). Uses jetwork.py from the Table S18 bundle unchanged.

Variants for a focal pair (x, y) inside a scene panel:
  A  genes {x, y}
  B  {x, y} + up to 12 strongest positive co-expression partners of x and of y (partners taken from the
     scene's own co-expression layer, i.e. the same top-k-positive rule jetwork._walk uses)
  C  every gene in the scene panel (pair-agnostic)
The network is always fitted on the scene it is applied to (one section, one group).
"""
import importlib.util
import os
import sys
import time

import numpy as np
import pandas as pd

BUNDLE = os.environ["J_BUNDLE"]
sys.dont_write_bytecode = True
sys.path[:0] = [BUNDLE + "/juxtaposed_python/src", BUNDLE]
import juxtaposed as jx  # noqa: E402
import jetwork as jw  # noqa: E402

RESULTS = os.environ["RESULTS"]
OUT = os.environ["JETWORK_DIR"] + "/pairwise"
PARTNERS = 12


def load_graphj():
    """The 5A graph/edge helpers from the private repro copy, loaded by path (name clash with juxtaposed)."""
    spec = importlib.util.spec_from_file_location("graphj", os.environ["FIG5A_RUN"] + "/juxtaposed/_graph.py")
    m = importlib.util.module_from_spec(spec)
    spec.loader.exec_module(m)
    return m


def coexpression(panel: np.ndarray, graph) -> np.ndarray:
    """Scaled co-expression layer exactly as fit_jetwork builds it (smoothed, standardized, correlation)."""
    u = jw.smoothed(panel, graph)
    z = jx.standardize(u)
    return jw._scaled(z.T @ z / z.shape[0])


def top_partners(co: np.ndarray, g: int, k: int = PARTNERS) -> np.ndarray:
    pos = np.flatnonzero(co[g] > 0)
    if not pos.size:
        return pos
    return pos[np.lexsort((pos, -co[g, pos]))][:k]


def gene_set(variant: str, co: np.ndarray, x: int, y: int) -> list[int]:
    n = co.shape[0]
    if variant == "A":
        return sorted({x, y})
    if variant == "B":
        return sorted({x, y, *top_partners(co, x), *top_partners(co, y)})
    if variant == "C":
        return list(range(n))
    raise ValueError(variant)


def fit_q(panel: np.ndarray, genes: list[int], graph):
    names = [f"g{k}" for k in genes]
    expr = pd.DataFrame(panel[:, genes], columns=names)
    model = jw.fit_jetwork([{"expression": expr, "graph": graph, "group": "scene"}], genes=names, partners=PARTNERS)
    return model, expr


def jetwork_scores(panel: np.ndarray, genes: list[int], graph) -> np.ndarray:
    """Per-edge Jetwork score, edges in jetwork.edge_list order (row-major upper triangle)."""
    model, expr = fit_q(panel, genes, graph)
    return jw.score_jetwork_edges(model, expr, graph)["jetwork"].to_numpy()


def case_of_pair(panel2: np.ndarray, graph) -> dict:
    """Which branch of the two-gene closed form a pair falls in, plus the closed-form score."""
    model, expr = fit_q(panel2, [0, 1], graph)
    q = model["q"]
    u = jw.smoothed(panel2, graph)
    i, j = jw.edge_list(graph)
    dx, dy = u[i, 0] - u[j, 0], u[i, 1] - u[j, 1]
    jmat = jx.juxtaposition_matrix(u, graph, scale=0, standardized=True)
    co = coexpression(panel2, graph)
    jpos, copos = bool(jmat[0, 1] > 0), bool(co[0, 1] > 0)
    case = "a_J_nonpositive" if not jpos else ("c_J_pos_co_pos" if copos else "b_J_pos_co_nonpos")
    if case == "a_J_nonpositive":
        pred = np.zeros_like(dx)
    elif case == "b_J_pos_co_nonpos":
        pred = -dx * dy
    else:
        pred = -0.625 * dx * dy - 0.1875 * (dx ** 2 + dy ** 2)
    got = jw.score_jetwork_edges(model, expr, graph)["jetwork"].to_numpy()
    return dict(case=case, max_abs_err=float(np.abs(got - pred).max()), score=got, neg_dxdy=-dx * dy,
                q01=float(q[0, 1]), q00=float(q[0, 0]), J_xy=float(jmat[0, 1]), co_xy=float(co[0, 1]))
```
