## Supplementary Data S1: StarTrail and Jetwork code, settings and summary tables for "The juxtaposition index J maps where spatial expression domains meet, with a spectral test for every gene pair": README.md

# Pair-specific Jetwork for Fig 5A / 5B (exploratory, reference only; J only, no StarTrail fits)

Everything here was written under `WORK/results/jetwork_extra/pairwise/` (WORK = this run folder per `figure_map.md`).
All computation ran through srun/sbatch (jobs 50642466 for 5A, array 50642467 for 5B).

**Same-scene networks.** Jetwork (opposition layer from positive one-step boundary J, co-expression layer, T = 0.75 I + 0.25 P+,
Q = T P- T, edge score -dx'Q dx / m) is fitted on the very scene it is then applied to (one section, one group), and the
local J maps it is compared with use that same scene too. This is not the held-out protocol of Table S18.
Code: `jetwork.py` from `jetwork_s18/jetwork_table_s18`, unchanged (`pw_common.py`).

## 1. Version A (genes {x, y}) vs -w dx dy: analytic

With two genes, `_scaled` turns each layer into [[0, +-r],[+-r, 0]] / (sqrt2 |r|) and `_walk` keeps positive links and row-normalizes,
so each layer is either empty or the swap matrix S = [[0,1],[1,0]] (weight w = 1 exactly, not just proportional). Hence

| branch | condition (from the scene itself) | Q | score per edge |
|---|---|---|---|
| a | J_xy <= 0 (P- empty) | 0 | 0 for every edge (all ties) |
| b | J_xy > 0, co-expression <= 0 (P+ empty, T = I) | S | **-dx dy** (m = 2, w = 1): the one-step signed product, exactly |
| c | J_xy > 0, co-expression > 0 (T = 0.75 I + 0.25 S) | 0.625 S + 0.375 I | -0.625 dx dy - 0.1875 (dx^2 + dy^2) |

dx, dy are differences of the heat-smoothed (one step) standardized genes. So the claim "A equals -w dx dy up to a constant"
holds exactly in branch b only. In branch a A is a constant (the scene-level gate switches the pair off), and in branch c a
gradient-energy term is added (in 5B the c pairs are 1,256 of 3,456).
Numerical check: `check_identity.py` (60 synthetic scenes, all three branches, max error 6.7e-16, branch-b score = -dx dy with slope 1.000,
Pearson/Spearman 1) and the real scenes (max error 1.8e-15 over all 384 5A scenes and 3,456 5B pairs). See `pairwise_summary.md`.

Relation to the published columns: A is un-pooled (single-edge) and un-normalized. 'J (no ridge)' pools -2 dx dy over the edges
incident to the focal edge and divides by the pooled energy, and 'Q' is the pooled, mass-normalized cross-energy (not
normalized by the energies); edge-level Spearman between A (branch b) and Q / J is only about 0.2 in 5A and 0.5 in 5B, so A is a much noisier map.

## 2. Mapping of the Table S3 columns (Table S3 in this folder has no 'J (no ridge)' / 'Q' columns)
- Table S3 here (`results/table_s3_startrail.csv`) has only the headline J, the best comparator and StarTrail columns (and its part B is Fig 5C, not 5B).
  The underlying result files were used instead:
  - 5A: `fig5a_local_replicates.csv`: J (ridge 1, lazy 4) = `j_regularized`; J (no ridge) = `j`; Q = `signed_gradient`;
    absolute gradient difference = `unsigned_gradient`; LIANA+ Pearson = `liana_pearson`; all at diffusion 4.
  - 5B: `fig5b_jaccard_m2_semisynthetic.csv.gz`: J = `J_local_lazy4_ridge1`; J (no ridge) = `J_local_s1`; Q = `Q_signed_cross_energy_s1`;
    absolute gradient difference = `unsigned_gradient_s1`; LIANA+ Pearson = `liana_local_pearson_negated`.
  - StarTrail signed, "both versions" = A5 pre-smoothed and A5 no pre-smoothing (Table S3's `smoothed` / `nosmooth`).
  - **Please confirm that 'Q' means these columns.**
- 5A aggregation: median AP over 16 replicates per stratum (joint AP over the six stacked scenarios, as in `heldout_benchmark.py`).
  5B aggregation: median per section, mean over 12 sections (reproduces `summary_table.csv`).

## 3. Caveat: B and C are degenerate on these benchmarks
- Fig 5A scenes contain only the two focal genes, so "12 strongest partners" and "full panel" do not exist: A = B = C identically (asserted in code).
- Fig 5B scenes contain 6 genes (3 per layer). B takes {x, y} plus the positive co-expression partners, which were all 6 genes in 100% of pairs, so B = C,
  and C is one map per scene, the same for all 9 gene pairs. The 5B B/C columns are therefore **not pair-specific** and aggregate
  all six marker genes of both layers, which is an easier task than scoring one gene pair. Do not read them as a like-for-like comparison with the pair-wise J columns.
  A real pair-vs-panel test would need background genes added to the scenes; that was not done.

## 4. Files
- `pairwise_summary.md` all tables and checks; `table_5a_pairwise.csv`, `table_5b_pairwise_iou.csv`, `table_5b_pairwise_ap.csv`
- `fig5a_replicates.csv`, `fig5a_scene_cases.csv`, `fig5b_rows_<section>.csv.gz` row-level results
- `identity_check_synthetic.csv`, `runtime_*.json`, scripts (`pw_common.py`, `run_5a.py`, `run_5b.py`, `check_identity.py`, `summarize.py`) and `.sbatch` files
- Scene checks: the regenerated 5A scenes reproduce `repro/fig5a_run/.../heldout_replicates.csv` exactly (64 replicates x 4 methods);
  the regenerated 5B scenes reproduce the published `J_local_lazy4_ridge1` AP and IoU on all 3,456 rows (max AP diff 2e-16).

## 5. Follow-up (Fig 5B only): pooled baselines and real-gene version B
Scripts `run_5b_followup.py/.sbatch` (array job 50642604), `summarize_followup.py`; outputs `pairwise_followup_summary.md`, `table_5b_followup_iou.csv`, `table_5b_followup_ap.csv`, `fig5b_followup_rows_<section>.csv.gz`.
**Both are in-sample, not held-out like Table S18**: every network is fitted on the same scene (same section, same simulated counts) it is scored on.
- Pooled baselines: per scene, the 9 per-pair maps (J_local_lazy4_ridge1, J heat 1 = J_local_s1, Q_s1, |grad diff|_s1) are averaged with equal weight
  (also mean of positive parts; identical for |grad diff|, which is non-negative) and the single map is scored for all 9 pairs, like B=C.
  Like B=C these use all six marker genes of both layers, so they are scene-level, not pair-level, scores.
- Real B: HVGs = top 2,000 genes of the section by variance of log-normalized expression (the `table_s18.ranked_genes` rule, not scanpy HVG).
  For each pair, the 12 strongest positive co-expression partners (correlation of heat-smoothed standardized expression) of x and of y among those genes;
  Jetwork on {x, y, partners} (18-26 genes, mean 23.9), x and y being the simulated markers and the partners real expression. The other four simulated markers are not used.
  Real partners can follow the real layer structure (the truth labels), so this is also not independent of the interface.

## 6. Checks 3 (Fig 5B): metagene baselines and held-out B=C network
`run_5b_holdout.py/.sbatch` (job 50642715), `summarize_holdout.py`; outputs `pairwise_holdout_summary.md`, `table_5b_holdout_{iou,ap}.csv`, `fig5b_holdout_rows.csv.gz`.
- Metagenes: z-score each marker, average genes 0-2 (layer a) and 3-5 (layer b) into A and B. (a) -dA*dB on heat-1-step-smoothed metagenes (`_1step`) and on unsmoothed ones (`_raw`); (b) local J lazy4 ridge1 and heat-1 J on the (A, B) pair.
- Held-out B=C (6-gene Jetwork; genes matched by role, g0-g2 = layer a, g3-g5 = layer b): `C_heldout_replicate` = fitted on the other replicate of the same section, beta and interface (same interface edges as the target, new counts);
  `C_heldout_donor` = fitted on all scenes with the same beta and interface from the other two donors (8-16 scenes, groups = donor), applied to the target. The in-sample B=C is re-run in the same job and matches run_5b exactly.
- Both held-out variants still share the simulation design with the target (gene roles and layer pair are known), so they test transfer of the learned network, not independence from the marker design.

## 7. Check 4 (Fig 5B): groups must be found by the network (augmented scenes)
`run_5b_augmented.py/.sbatch` (array 50642747-), `summarize_augmented.py`; outputs `pairwise_aug_summary.md`, `table_5b_aug_{iou,ap,partner_precision}.csv`, `fig5b_aug_rows_<section>.csv.gz`, `fig5b_aug_partners_<section>.csv.gz`. In-sample (network fitted on the scene it scores).
- Panel per scene (mean 69.5 genes): 6 focal markers + 3 markers for each other present layer (taken from the section's other scenes, same beta and replicate; independent Poisson draws, mean 13.5 genes) + 25 spatially random + 25 smooth random genes. Columns shuffled; no labels given to the method.
- Background genes use the marker count model (library sizes, mean count 2, exp(beta*ind)): random genes ind ~ U(0,1) i.i.d.; smooth genes ind = Phi(field), field = white noise passed through k graph-heat steps (a Gaussian graph field, Matern-like but not an exact Matern).
  k is chosen per section from {4..400} so the field correlation at the layer width (4 x mean hop distance to the nearest other-layer spot, 8-16 hops) is closest to 1/e (achieved 0.22-0.43).
- B: partners are the 12 strongest positive links per focal gene in the augmented panel's co-expression layer (the jetwork `_walk` rule), Jetwork fitted on {x, y, partners}. C: Jetwork on all genes (one map per scene). Oracle: -dA*dB on 1-step-smoothed metagenes of the true groups. A and oracle reproduce the earlier runs exactly.

## 8. Check 5 (Fig 5B, same augmented scenes): partner count k, threshold rules, combined metagene score
`run_5b_augk.py/.sbatch` (array 50642845), `summarize_augk.py`; outputs `pairwise_augk_summary.md`, `table_5b_augk_{iou,ap,partner_precision}.csv`, `fig5b_augk_{rows,partners}_<section>.csv.gz`. In-sample. Scenes identical to section 7 (B_k12 reproduces the earlier B on all 3,456 rows).
- Fixed k: top-k positive co-expression partners per focal gene. Threshold rule: positive partners whose scaled co-expression weight >= thr x the gene's strongest partner (thr 0.5 and 0.3), no cap (Jetwork's own top-12-per-gene step still applies inside the fit).
- Note k=2 uses knowledge of the design (exactly two same-layer markers exist); only the threshold rules are design-free.
- Combined: metagene X = mean standardized expression of {x} + thr-0.5 partners of x, metagene Y likewise for y (genes picked by both sides dropped from both), scored with local J lazy4 ridge1; the 1-step product on the same metagenes is added as a secondary column.
