## Supplementary Data S1: StarTrail and Jetwork code, settings and summary tables for "The juxtaposition index J maps where spatial expression domains meet, with a spectral test for every gene pair": run_5a.py

```
"""Fig 5A (MERFISH known-truth count scenes): pair-specific Jetwork A/B/C vs the published local J columns.
Scenes are regenerated with count_scenes copied verbatim from EXTRA/heldout_benchmark.py (seed 202611220 + rep)."""
import os
import time, json
import numpy as np, pandas as pd
from scipy.stats import poisson
from sklearn.metrics import average_precision_score
from pw_common import *

T0 = time.time()
SCENARIOS = ('focal_opposed', 'concordant', 'unilateral', 'staggered', 'broad', 'independent')
COUNTS = {'sparse': 1., 'moderate': 4.}
REPLICATES = 16


def count_scenes(xy, i, j, count_level, seed):   # verbatim from heldout_benchmark.py
    position = (xy - np.median(xy, axis=0)) / np.std(xy, axis=0)
    x, y = position.T
    rng = np.random.default_rng(seed)
    phase = rng.uniform(-np.pi, np.pi)
    offset = rng.uniform(-.22, .22)
    normal = x - offset - .22 * np.sin(2.7 * y + phase)
    window = np.exp(-0.42 * y**4)
    change = 1.0 * window * np.sign(normal)
    shifted = 1.0 * window * np.sign(normal - .55)
    broad = .80 * np.tanh(normal / .65)
    pattern_x = .33*np.sin(2.1*y + phase) + .28*np.cos(1.7*x + .5)
    pattern_y = .27*np.cos(1.8*y + phase) + .21*np.sin(2.4*x - .5)
    alternatives = {
        'focal_opposed': (change, -change),
        'concordant': (change, change),
        'unilateral': (change, 0.35*np.sin(2*y + .7*phase)),
        'staggered': (change, -shifted),
        'broad': (broad, -broad),
        'independent': (0.65*np.sin(1.2*x - 3.3*y), 0.65*np.cos(2.9*x + 1.6*y)),
    }
    exposure = np.exp(.30*rng.normal(size=len(x)) + .20*np.sin(1.7*y))
    gamma = rng.gamma(7, 1/7, size=(len(x), 2))
    uniforms = rng.uniform(size=(len(x), 2))
    truth = ((normal[i] * normal[j]) < 0) & (np.minimum(window[i], window[j]) >= .65)
    if not truth.any():
        raise RuntimeError('The simulated interface has no allowable graph edges')
    output = {}
    for name in SCENARIOS:
        sx, sy = alternatives[name]
        mu = count_level * exposure[:, None] * np.exp(np.column_stack([sx + pattern_x, sy + pattern_y]))
        counts = poisson.ppf(uniforms, mu * gamma)
        expressed = np.log1p(counts / exposure[:, None])
        output[name] = (expressed - expressed.mean(axis=0)) / expressed.std(axis=0)
    return truth, output


gj = load_graphj()
pts = pd.read_csv(os.environ["FIG5A_RUN"] + "/results/heldout/geometry_coordinates.csv.gz")
rows, scen_rows = [], []
t_jw = t_ref = 0.0
n_jw = 0
for section, tab in pts.groupby('section', sort=True):
    xy = tab[['x_mm', 'y_mm']].to_numpy()
    adj, i, j = gj.spatial_graph(xy)
    mean, walk, _ = gj.graph_operators(adj)
    ji, jj_ = jw.edge_list(adj)
    assert (ji == i).all() and (jj_ == j).all(), "edge order differs from the benchmark"
    for regime, base in COUNTS.items():
        for rep in range(REPLICATES):
            mask, scenes = count_scenes(xy, i, j, base, 202611220 + rep)
            truth = np.concatenate((mask, np.zeros(len(i) * (len(SCENARIOS) - 1), dtype=bool)))
            sc = {"A": [], "B": [], "C": [], "jreg4": [], "j4": [], "sg4": [], "ug4": []}
            for name in SCENARIOS:
                panel = scenes[name]
                co = coexpression(panel, adj)
                t = time.time()
                r = case_of_pair(panel, adj)           # genes {x, y}, closed-form check included
                t_jw += time.time() - t
                n_jw += 1
                sets = {v: gene_set(v, co, 0, 1) for v in "ABC"}
                same = sets["B"] == sets["A"] and sets["C"] == sets["A"]
                assert same, f"B or C differs from A in a 2-gene scene: {sets}"
                sc["A"].append(r["score"]); sc["B"].append(r["score"]); sc["C"].append(r["score"])
                t = time.time()
                e = gj.edge_scores(gj.diffuse(panel, walk, 4), mean, i, j)
                t_ref += time.time() - t
                sc["jreg4"].append(e["j_regularized"]); sc["j4"].append(e["j"])
                sc["sg4"].append(e["signed_gradient"]); sc["ug4"].append(e["unsigned_gradient"])
                scen_rows.append(dict(section=section, regime=regime, replicate=rep, scenario=name, case=r["case"],
                                      J_xy=r["J_xy"], co_xy=r["co_xy"], closed_form_err=r["max_abs_err"],
                                      edge_spearman_vs_neg_dxdy=(np.nan if r["score"].std() == 0 else
                                                                 pd.Series(r["score"]).corr(pd.Series(r["neg_dxdy"]), method="spearman")),
                                      edge_spearman_vs_signed_gradient4=(np.nan if r["score"].std() == 0 else
                                                                         pd.Series(r["score"]).corr(pd.Series(e["signed_gradient"]), method="spearman")),
                                      edge_spearman_vs_j4=(np.nan if r["score"].std() == 0 else
                                                           pd.Series(r["score"]).corr(pd.Series(e["j"]), method="spearman"))))
            row = dict(section=section, regime=regime, replicate=rep, prevalence=truth.mean())
            for k, v in sc.items():
                row["ap_" + k] = average_precision_score(truth, np.concatenate(v))
            rows.append(row)
        print(section, regime, f"{time.time()-T0:.0f}s", flush=True)

pd.DataFrame(rows).to_csv(OUT + "/fig5a_replicates.csv", index=False)
pd.DataFrame(scen_rows).to_csv(OUT + "/fig5a_scene_cases.csv", index=False)
json.dump(dict(job_wall_s=time.time() - T0, jetwork_A_s_per_scene=t_jw / n_jw, ref_J_edge_scores_s_per_scene=t_ref / n_jw,
               scenes=n_jw), open(OUT + "/runtime_5a.json", "w"), indent=1)
print("done", time.time() - T0)
```
