## Supplementary Data S1: StarTrail and Jetwork code, settings and summary tables for "The juxtaposition index J maps where spatial expression domains meet, with a spectral test for every gene pair": run_5b.py

```
"""Fig 5B (semi-synthetic exclusive markers on DLPFC): pair-specific Jetwork A/B/C, one section per array task.
The scene generator is m2_semisynthetic from bench_jaccard.py copied line for line (same rng stream [SEED, section, 7])."""
import os
import sys, time, json
import numpy as np, pandas as pd
from scipy import sparse
from sklearn.metrics import average_precision_score
sys.path.insert(0, W_ := os.environ["BENCH_COPY"] + "/benchmarks/v3")
from pw_common import *
from datasets import SECTIONS, LAYER_ORDER, load_dlpfc   # read-only use of the benchmark copy

SEED, MIN_SPOTS = 20261122, 30
BETAS, REPS, PER_LAYER, MEAN_COUNT = (1.0, 2.0, 3.0), 2, 3, 2.0
section = SECTIONS[int(sys.argv[1])]
T0 = time.time()


def iou_ap(scores, truth):
    t = int(truth.sum())
    top = np.argpartition(-scores, t - 1)[:t]
    tp = truth[top].sum()
    return average_precision_score(truth, scores), tp / (2 * t - tp)


def spear(a, b):
    return np.nan if a.std() == 0 or b.std() == 0 else float(pd.Series(a).corr(pd.Series(b), method="spearman"))


counts, _, meta = load_dlpfc(section)
graph = jx.visium_graph(meta.array_row.values, meta.array_col.values)
i, j = jw.edge_list(graph)
up = sparse.triu(graph, k=1).tocoo()
assert (up.row == i).all() and (up.col == j).all() and (up.data == 1).all()
m, n = len(i), graph.shape[0]
inc = sparse.csr_matrix((np.ones(2 * m), (np.r_[np.arange(m), np.arange(m)], np.r_[i, j])), shape=(m, n))
pool = (inc @ inc.T).tocsr()
heat, lazy = jx.smoother(graph), jx.lazy_walk(graph)
mass = np.asarray(pool @ np.ones(m)).ravel()[:, None]


def local_J(x, pa, pb):
    """J_local_s1, J_local_lazy4_ridge1 and Q_signed_cross_energy_s1 as in LocalMaps.maps (unit edge weights)."""
    sd = x.std(axis=0); sd[sd == 0] = np.nan
    z = (x - x.mean(axis=0)) / sd
    out = {}
    for tag, op, steps, ridge in (("J_local_s1", heat, 1, 0.0), ("J_local_lazy4_ridge1", lazy, 4, 1.0)):
        zs = z
        for _ in range(steps):
            zs = op @ zs
        d = zs[j] - zs[i]
        dx, dy = d[:, pa], d[:, pb]
        cross = -2 * (pool @ (dx * dy))
        ea, eb = pool @ (dx * dx), pool @ (dy * dy)
        ref = (np.sum(dx * dx, axis=0) + np.sum(dy * dy, axis=0)) / m
        den = ea + eb + ridge * mass * ref[None, :]
        out[tag] = np.divide(cross, den, out=np.zeros_like(cross), where=den > 0)
        if tag == "J_local_s1":
            out["Q_s1"] = cross / mass
    return out


lay = meta.layer.values
lib = np.asarray(counts.sum(axis=1)).ravel().astype(float)
rel = lib / lib.mean()
present = [l for l in LAYER_ORDER if (lay == l).sum() >= MIN_SPOTS]
rng = np.random.default_rng([SEED, int(section), 7])
rows = []
t_A = t_BC = t_ref = 0.0
nA = nBC = 0
for beta in BETAS:
    for rep in range(REPS):
        for a_l, b_l in zip(LAYER_ORDER[:-1], LAYER_ORDER[1:]):
            if a_l not in present or b_l not in present:
                continue
            ind = heat @ np.column_stack([(lay == a_l).astype(float)] * PER_LAYER + [(lay == b_l).astype(float)] * PER_LAYER)
            lam = rel[:, None] * np.exp(beta * ind)
            lam *= MEAN_COUNT / lam.mean(axis=0, keepdims=True)
            x = np.log1p(1e4 * rng.poisson(lam) / lib[:, None])
            pa = np.repeat(np.arange(PER_LAYER), PER_LAYER)
            pb = np.tile(np.arange(PER_LAYER, 2 * PER_LAYER), PER_LAYER)
            truth = ((lay[i] == a_l) & (lay[j] == b_l)) | ((lay[i] == b_l) & (lay[j] == a_l))
            t = time.time(); ref = local_J(x, pa, pb); t_ref += time.time() - t
            co = coexpression(x, graph)
            cache = {}
            def score(genes):
                key = tuple(genes)
                if key not in cache:
                    cache[key] = jetwork_scores(x, list(genes), graph)
                return cache[key]
            t = time.time(); sC = score(range(2 * PER_LAYER)); t_BC += time.time() - t; nBC += 1
            for k, (p, q) in enumerate(zip(pa, pb)):
                base = dict(unit=section, interface=f"{a_l}|{b_l}", beta=beta, rep=rep, gene_x=int(p), gene_y=int(q))
                t = time.time(); r = case_of_pair(x[:, [p, q]], graph); t_A += time.time() - t; nA += 1
                gsB = gene_set("B", co, p, q)
                t = time.time(); sB = score(gsB); t_BC += time.time() - t
                for var, s, gs in (("A", r["score"], [p, q]), ("B", sB, gsB), ("C", sC, list(range(2 * PER_LAYER)))):
                    ap, iou = iou_ap(s, truth)
                    rows.append(dict(**base, variant=var, ap=ap, iou_at_T=iou, set_size=len(gs),
                                     case=r["case"] if var == "A" else "", closed_form_err=r["max_abs_err"] if var == "A" else np.nan,
                                     spearman_vs_Q_s1=spear(s, ref["Q_s1"][:, k]), spearman_vs_J_s1=spear(s, ref["J_local_s1"][:, k]),
                                     spearman_vs_neg_dxdy=spear(s, r["neg_dxdy"]) if var == "A" else np.nan))
                ap, iou = iou_ap(ref["J_local_lazy4_ridge1"][:, k], truth)
                rows.append(dict(**base, variant="recomputed_J_lazy4_ridge1", ap=ap, iou_at_T=iou, set_size=2))
    print(section, beta, f"{time.time()-T0:.0f}s", flush=True)
pd.DataFrame(rows).to_csv(f"{OUT}/fig5b_rows_{section}.csv.gz", index=False)
json.dump(dict(section=section, job_wall_s=time.time() - T0, A_s_per_pair=t_A / max(nA, 1), BC_s_total=t_BC, scenes=nBC,
               ref_local_J_s_total=t_ref), open(f"{OUT}/runtime_5b_{section}.json", "w"))
print("done", time.time() - T0)
```
