## Supplementary Data S1: StarTrail and Jetwork code, settings and summary tables for "The juxtaposition index J maps where spatial expression domains meet, with a spectral test for every gene pair": run_5b_augmented.py

```
"""Fig 5B check 4: the network has to find the groups itself. One section per array task.
Augmented scene = 6 focal markers + markers of the other layers (from the section's other scenes, same beta/rep)
+ 25 spatially random + 25 smooth random background genes; columns shuffled, no labels given to the method."""
import os
import sys, time, json
import numpy as np, pandas as pd
from scipy import sparse
from scipy.sparse.csgraph import dijkstra
from scipy.stats import norm
from sklearn.metrics import average_precision_score
sys.path.insert(0, W_ := os.environ["BENCH_COPY"] + "/benchmarks/v3")
from pw_common import *
from datasets import SECTIONS, LAYER_ORDER, load_dlpfc

SEED, MIN_SPOTS = 20261122, 30
BETAS, REPS, PER_LAYER, MEAN_COUNT = (1.0, 2.0, 3.0), 2, 3, 2.0
N_RAND, N_SMOOTH = 25, 25
section = SECTIONS[int(sys.argv[1])]
T0 = time.time()


def iou_ap(scores, truth):
    t = int(truth.sum())
    top = np.argpartition(-scores, t - 1)[:t]
    tp = truth[top].sum()
    return average_precision_score(truth, scores), tp / (2 * t - tp)


counts, _, meta = load_dlpfc(section)
graph = jx.visium_graph(meta.array_row.values, meta.array_col.values)
i, j = jw.edge_list(graph)
n = graph.shape[0]
heat = jx.smoother(graph)
lay = meta.layer.values
lib = np.asarray(counts.sum(axis=1)).ravel().astype(float)
rel = lib / lib.mean()
present = [l for l in LAYER_ORDER if (lay == l).sum() >= MIN_SPOTS]

# ---- layer width (hops) and the heat-step count whose field correlation at that distance is ~1/e
widths = []
for L in present:
    src = np.flatnonzero(lay != L)
    d = dijkstra(graph, directed=False, unweighted=True, indices=src, min_only=True)
    widths.append(4 * d[lay == L].mean())          # strip of width w: mean distance to the nearest outside spot = w/4
width = float(np.median(widths))
hw = max(int(round(width)), 1)
crng = np.random.default_rng([SEED, int(section), 99])
srcs = crng.choice(n, 20, replace=False)
dist = dijkstra(graph, directed=False, unweighted=True, indices=srcs)
white = crng.normal(size=(n, 40))
best = None
f = white
done = 0
for k in (4, 8, 16, 32, 64, 128, 256, 400):
    for _ in range(k - done):
        f = heat @ f
    done = k
    fs = (f - f.mean(0)) / f.std(0)
    cs = [np.mean(fs[s] * fs[np.flatnonzero(dist[a] == hw)].mean(axis=0)) if (dist[a] == hw).any() else np.nan for a, s in enumerate(srcs)]
    # correlation at distance hw: mean over sources/targets of f_s * f_t averaged over the 40 fields
    cs = [np.mean(fs[s][None, :] * fs[np.flatnonzero(dist[a] == hw)]) for a, s in enumerate(srcs) if (dist[a] == hw).any()]
    c_hw = float(np.mean(cs))
    if best is None or abs(c_hw - np.exp(-1)) < abs(best[1] - np.exp(-1)):
        best = (k, c_hw)
K_SMOOTH = best[0]
print(f"{section}: layer width ~{width:.1f} hops, smooth fields use {K_SMOOTH} heat steps (corr at {hw} hops = {best[1]:.2f})", flush=True)

# ---- regenerate the section's scenes exactly as run_5b.py
rng = np.random.default_rng([SEED, int(section), 7])
scenes = {}
for bi, beta in enumerate(BETAS):
    for rep in range(REPS):
        for a_l, b_l in zip(LAYER_ORDER[:-1], LAYER_ORDER[1:]):
            if a_l not in present or b_l not in present:
                continue
            ind = heat @ np.column_stack([(lay == a_l).astype(float)] * PER_LAYER + [(lay == b_l).astype(float)] * PER_LAYER)
            lam = rel[:, None] * np.exp(beta * ind)
            lam *= MEAN_COUNT / lam.mean(axis=0, keepdims=True)
            x = np.log1p(1e4 * rng.poisson(lam) / lib[:, None])
            truth = ((lay[i] == a_l) & (lay[j] == b_l)) | ((lay[i] == b_l) & (lay[j] == a_l))
            scenes[(beta, rep, a_l, b_l)] = (x, truth)


def count_expr(ind, beta, r):
    lam = rel[:, None] * np.exp(beta * ind)
    lam *= MEAN_COUNT / lam.mean(axis=0, keepdims=True)
    return np.log1p(1e4 * r.poisson(lam) / lib[:, None])


rows, prow = [], []
t_aug = t_A = t_B = t_C = t_or = 0.0
npairs = nsc = 0
for bi, beta in enumerate(BETAS):
    for rep in range(REPS):
        t = time.time()
        r = np.random.default_rng([SEED, int(section), 11, bi, rep])
        rand_g = count_expr(r.uniform(size=(n, N_RAND)), beta, r)                      # spatially random, same marginal as the fields
        fld = r.normal(size=(n, N_SMOOTH))
        for _ in range(K_SMOOTH):
            fld = heat @ fld
        fld = (fld - fld.mean(0)) / fld.std(0)
        smooth_g = count_expr(norm.cdf(fld), beta, r)
        t_aug += time.time() - t
        keys = [k for k in scenes if k[0] == beta and k[1] == rep]
        for key in keys:
            _, _, a_l, b_l = key
            x, truth = scenes[key]
            t = time.time()
            extra, extra_layer = [], []
            for L in present:
                if L in (a_l, b_l):
                    continue
                other = next((k for k in keys if k != key and L in (k[2], k[3])), None)
                if other is None:
                    continue
                cols = slice(0, PER_LAYER) if other[2] == L else slice(PER_LAYER, 2 * PER_LAYER)
                extra.append(scenes[other][0][:, cols]); extra_layer += [L] * PER_LAYER
            blocks = [x] + extra + [rand_g, smooth_g]
            role = (["focal_a"] * PER_LAYER + ["focal_b"] * PER_LAYER + ["other_marker"] * sum(len(e[0]) for e in [(0,)] * 0) )
            role = ["focal_a"] * PER_LAYER + ["focal_b"] * PER_LAYER + ["other_marker"] * len(extra_layer) + ["bg_random"] * N_RAND + ["bg_smooth"] * N_SMOOTH
            panel = np.hstack(blocks)
            perm = np.random.default_rng([SEED, int(section), 13, bi, rep, LAYER_ORDER.index(a_l)]).permutation(panel.shape[1])
            panel, role = panel[:, perm], np.asarray(role)[perm]
            pos = {int(o): int(p) for p, o in enumerate(perm)}          # original column -> shuffled column
            t_aug += time.time() - t
            nsc += 1
            G = panel.shape[1]
            t = time.time(); co = coexpression(panel, graph); t_B += time.time() - t
            t = time.time(); sC = jetwork_scores(panel, list(range(G)), graph); t_C += time.time() - t
            ac, ic = iou_ap(sC, truth)
            t = time.time()
            u = heat @ np.column_stack([jx.standardize(x[:, :PER_LAYER]).mean(axis=1), jx.standardize(x[:, PER_LAYER:]).mean(axis=1)])
            so = -(u[i, 0] - u[j, 0]) * (u[i, 1] - u[j, 1]); t_or += time.time() - t
            ao, io = iou_ap(so, truth)
            for p0 in range(PER_LAYER):
                for q0 in range(PER_LAYER, 2 * PER_LAYER):
                    px, qy = pos[p0], pos[q0]
                    base = dict(unit=section, interface=f"{a_l}|{b_l}", beta=beta, rep=rep, gene_x=p0, gene_y=q0)
                    t = time.time(); sA = jetwork_scores(panel, sorted({px, qy}), graph); t_A += time.time() - t
                    t = time.time()
                    px_p, qy_p = top_partners(co, px), top_partners(co, qy)
                    gs = sorted({px, qy, *px_p, *qy_p})
                    sB = jetwork_scores(panel, gs, graph); t_B += time.time() - t
                    npairs += 1
                    for var, s_, size in (("A", sA, 2), ("B", sB, len(gs)), ("C", sC, G), ("oracle_metagene_1step", so, 6)):
                        ap, iou = iou_ap(s_, truth)
                        rows.append(dict(**base, variant=var, ap=ap, iou_at_T=iou, set_size=size))
                    pr = dict(**base, panel_genes=G, n_other_marker_genes=len(extra_layer))
                    for tag, g, plist, own_group in (("x", px, px_p, range(PER_LAYER)), ("y", qy, qy_p, range(PER_LAYER, 2 * PER_LAYER))):
                        same = {pos[o] for o in own_group} - {g}
                        opp = {pos[o] for o in range(2 * PER_LAYER)} - same - {g}
                        pr.update({f"n_{tag}": len(plist), f"{tag}_same_layer": len(same & set(plist)), f"{tag}_opp_focal": len(opp & set(plist)),
                                   f"{tag}_other_marker": int(sum(role[g_] == "other_marker" for g_ in plist)),
                                   f"{tag}_bg_random": int(sum(role[g_] == "bg_random" for g_ in plist)),
                                   f"{tag}_bg_smooth": int(sum(role[g_] == "bg_smooth" for g_ in plist))})
                    prow.append(pr)
        print(section, beta, rep, f"{time.time()-T0:.0f}s", flush=True)
pd.DataFrame(rows).to_csv(f"{OUT}/fig5b_aug_rows_{section}.csv.gz", index=False)
pd.DataFrame(prow).to_csv(f"{OUT}/fig5b_aug_partners_{section}.csv.gz", index=False)
json.dump(dict(section=section, job_wall_s=time.time() - T0, layer_width_hops=width, smooth_heat_steps=K_SMOOTH, corr_at_width=best[1],
               scenes=nsc, pairs=npairs, augment_s=t_aug, A_s_per_pair=t_A / npairs, B_s_per_pair_incl_coexpression=t_B / npairs,
               C_s_per_scene=t_C / nsc, oracle_s_per_scene=t_or / nsc), open(f"{OUT}/runtime_aug_{section}.json", "w"))
print("done", time.time() - T0)
```
