## Supplementary Data S1: StarTrail and Jetwork code, settings and summary tables for "The juxtaposition index J maps where spatial expression domains meet, with a spectral test for every gene pair": run_5b_followup.py

```
"""FOLLOW-UP to run_5b.py: pooled baselines + real-gene version B. Fig 5B (semi-synthetic exclusive markers on DLPFC): pair-specific Jetwork A/B/C, one section per array task.
The scene generator is m2_semisynthetic from bench_jaccard.py copied line for line (same rng stream [SEED, section, 7])."""
import os
import sys, time, json
import numpy as np, pandas as pd
from scipy import sparse
from sklearn.metrics import average_precision_score
sys.path.insert(0, W_ := os.environ["BENCH_COPY"] + "/benchmarks/v3")
from pw_common import *
from datasets import SECTIONS, LAYER_ORDER, load_dlpfc, lognorm   # read-only use of the benchmark copy

SEED, MIN_SPOTS = 20261122, 30
BETAS, REPS, PER_LAYER, MEAN_COUNT = (1.0, 2.0, 3.0), 2, 3, 2.0
section = SECTIONS[int(sys.argv[1])]
T0 = time.time()


def iou_ap(scores, truth):
    t = int(truth.sum())
    top = np.argpartition(-scores, t - 1)[:t]
    tp = truth[top].sum()
    return average_precision_score(truth, scores), tp / (2 * t - tp)


def spear(a, b):
    return np.nan if a.std() == 0 or b.std() == 0 else float(pd.Series(a).corr(pd.Series(b), method="spearman"))


counts, _, meta = load_dlpfc(section)
graph = jx.visium_graph(meta.array_row.values, meta.array_col.values)
i, j = jw.edge_list(graph)
up = sparse.triu(graph, k=1).tocoo()
assert (up.row == i).all() and (up.col == j).all() and (up.data == 1).all()
m, n = len(i), graph.shape[0]
inc = sparse.csr_matrix((np.ones(2 * m), (np.r_[np.arange(m), np.arange(m)], np.r_[i, j])), shape=(m, n))
pool = (inc @ inc.T).tocsr()
heat, lazy = jx.smoother(graph), jx.lazy_walk(graph)
mass = np.asarray(pool @ np.ones(m)).ravel()[:, None]


HVG = 2000


def local_maps(x, pa, pb):
    """Per-pair maps (edges x 9): J_local_lazy4_ridge1, J_local_s1, Q_s1, unsigned_gradient_s1 (as LocalMaps.maps, unit weights)."""
    sd = x.std(axis=0); sd[sd == 0] = np.nan
    z = (x - x.mean(axis=0)) / sd
    out = {}
    for tag, op, steps, ridge in (("J_lazy4_ridge1", lazy, 4, 1.0), ("J_s1", heat, 1, 0.0)):
        zs = z
        for _ in range(steps):
            zs = op @ zs
        d = zs[j] - zs[i]
        dx, dy = d[:, pa], d[:, pb]
        cross = -2 * (pool @ (dx * dy))
        ea, eb = pool @ (dx * dx), pool @ (dy * dy)
        ref = (np.sum(dx * dx, axis=0) + np.sum(dy * dy, axis=0)) / m
        den = ea + eb + ridge * mass * ref[None, :]
        out[tag] = np.divide(cross, den, out=np.zeros_like(cross), where=den > 0)
        if tag == "J_s1":
            out["Q"] = cross / mass
            out["absgrad"] = (pool @ np.abs(dx - dy)) / mass
    return out


# ---- real genes of this section: top HVGs by variance of log-normalized expression (table_s18.ranked_genes rule), smoothed once
T1 = time.time()
ln = lognorm(counts)
mean_ = np.asarray(ln.mean(axis=0)).ravel()
var = np.asarray(ln.multiply(ln).mean(axis=0)).ravel() - mean_ ** 2
gnames = np.load(W_ + "/../../cache/dlpfc_%s_genes.npy" % section, allow_pickle=True)
order = np.lexsort((gnames.astype(str), -var))
real_idx = order[:HVG]
real = ln[:, real_idx].toarray()
u_real = jw.smoothed(real, graph)           # one heat step on standardized expression, as Jetwork does
z_real = jx.standardize(u_real)
t_hvg = time.time() - T1

lay = meta.layer.values
lib = np.asarray(counts.sum(axis=1)).ravel().astype(float)
rel = lib / lib.mean()
present = [l for l in LAYER_ORDER if (lay == l).sum() >= MIN_SPOTS]
rng = np.random.default_rng([SEED, int(section), 7])
rows = []
t_pool = t_real = 0.0
npairs = nscenes = 0
for beta in BETAS:
    for rep in range(REPS):
        for a_l, b_l in zip(LAYER_ORDER[:-1], LAYER_ORDER[1:]):
            if a_l not in present or b_l not in present:
                continue
            ind = heat @ np.column_stack([(lay == a_l).astype(float)] * PER_LAYER + [(lay == b_l).astype(float)] * PER_LAYER)
            lam = rel[:, None] * np.exp(beta * ind)
            lam *= MEAN_COUNT / lam.mean(axis=0, keepdims=True)
            x = np.log1p(1e4 * rng.poisson(lam) / lib[:, None])
            pa = np.repeat(np.arange(PER_LAYER), PER_LAYER)
            pb = np.tile(np.arange(PER_LAYER, 2 * PER_LAYER), PER_LAYER)
            truth = ((lay[i] == a_l) & (lay[j] == b_l)) | ((lay[i] == b_l) & (lay[j] == a_l))
            nscenes += 1
            # 1. pooled baselines: equal-weight mean over the 9 pair maps, and mean of positive parts
            t = time.time()
            maps = local_maps(x, pa, pb)
            pooled = {}
            for k, mp in maps.items():
                pooled[f"pooled_{k}_mean"] = mp.mean(axis=1)
                pooled[f"pooled_{k}_posmean"] = np.clip(mp, 0, None).mean(axis=1)
            pooled_metrics = {k: iou_ap(v, truth) for k, v in pooled.items()}
            t_pool += time.time() - t
            # 2. real version B
            t = time.time()
            u_syn = jw.smoothed(x, graph)
            z_syn = jx.standardize(u_syn)
            c_real = z_syn.T @ z_real / n          # 6 x 2000 correlations (smoothed, standardized)
            for k, (p, q) in enumerate(zip(pa, pb)):
                base = dict(unit=section, interface=f"{a_l}|{b_l}", beta=beta, rep=rep, gene_x=int(p), gene_y=int(q))
                parts = []
                for g in (p, q):
                    pos = np.flatnonzero(c_real[g] > 0)
                    parts.append(pos[np.lexsort((pos, -c_real[g, pos]))][:PARTNERS])
                sel = sorted(set(parts[0]) | set(parts[1]))
                panel = np.column_stack([x[:, p], x[:, q], real[:, sel]]) if sel else x[:, [p, q]]
                s = jetwork_scores(panel, list(range(panel.shape[1])), graph)
                ap, iou = iou_ap(s, truth)
                rows.append(dict(**base, variant="B_real", ap=ap, iou_at_T=iou, set_size=panel.shape[1],
                                 partners_x=len(parts[0]), partners_y=len(parts[1]), shared=len(set(parts[0]) & set(parts[1]))))
                for nm, (a_, i_) in pooled_metrics.items():
                    rows.append(dict(**base, variant=nm, ap=a_, iou_at_T=i_, set_size=6))
                npairs += 1
            t_real += time.time() - t
    print(section, beta, f"{time.time()-T0:.0f}s", flush=True)
pd.DataFrame(rows).to_csv(f"{OUT}/fig5b_followup_rows_{section}.csv.gz", index=False)
json.dump(dict(section=section, job_wall_s=time.time() - T0, hvg_select_smooth_s=t_hvg, pooled_s_total=t_pool, scenes=nscenes,
               real_B_s_total=t_real, real_B_s_per_pair=t_real / npairs, pairs=npairs), open(f"{OUT}/runtime_followup_{section}.json", "w"))
print("done", time.time() - T0)
```
