## Supplementary Data S1: StarTrail and Jetwork code, settings and summary tables for "The juxtaposition index J maps where spatial expression domains meet, with a spectral test for every gene pair": run_5b_followup.sbatch

```
#!/bin/bash
#SBATCH --job-name=pw_5b_fu
#SBATCH --partition=batch
#SBATCH --array=0-11%6
#SBATCH --ntasks=1
#SBATCH --cpus-per-task=1
#SBATCH --mem=16G
#SBATCH --time=04:00:00
#SBATCH --output=logs/pw_5b_fu_%A_%a.out
W="${WORK:?source config.env first}"
source $W/env_py.sh
export PYTHONDONTWRITEBYTECODE=1 OMP_NUM_THREADS=1 OPENBLAS_NUM_THREADS=1 MKL_NUM_THREADS=1
cd "$JETWORK_DIR/pairwise"
python3.11 run_5b_followup.py $SLURM_ARRAY_TASK_ID
```
