## Supplementary Data S1: StarTrail and Jetwork code, settings and summary tables for "The juxtaposition index J maps where spatial expression domains meet, with a spectral test for every gene pair": run_5b_holdout.py

```
"""Fig 5B checks 3: (1) metagene baselines, (2) held-out B=C network. Single job, all 12 sections.
Scenes are regenerated exactly as in run_5b.py (rng [SEED, section, 7]); same loop order."""
import os
import sys, time, json
import numpy as np, pandas as pd
from scipy import sparse
from sklearn.metrics import average_precision_score
sys.path.insert(0, W_ := os.environ["BENCH_COPY"] + "/benchmarks/v3")
from pw_common import *
from datasets import SECTIONS, LAYER_ORDER, load_dlpfc, DONOR

SEED, MIN_SPOTS = 20261122, 30
BETAS, REPS, PER_LAYER, MEAN_COUNT = (1.0, 2.0, 3.0), 2, 3, 2.0
T0 = time.time()


def iou_ap(scores, truth):
    t = int(truth.sum())
    top = np.argpartition(-scores, t - 1)[:t]
    tp = truth[top].sum()
    return average_precision_score(truth, scores), tp / (2 * t - tp)


class Ctx:
    pass


def build(section):
    c = Ctx()
    counts, _, meta = load_dlpfc(section)
    c.graph = jx.visium_graph(meta.array_row.values, meta.array_col.values)
    c.i, c.j = jw.edge_list(c.graph)
    c.m, c.n = len(c.i), c.graph.shape[0]
    inc = sparse.csr_matrix((np.ones(2 * c.m), (np.r_[np.arange(c.m), np.arange(c.m)], np.r_[c.i, c.j])), shape=(c.m, c.n))
    c.pool = (inc @ inc.T).tocsr()
    c.mass = np.asarray(c.pool @ np.ones(c.m)).ravel()[:, None]
    c.heat, c.lazy = jx.smoother(c.graph), jx.lazy_walk(c.graph)
    c.lay = meta.layer.values
    c.lib = np.asarray(counts.sum(axis=1)).ravel().astype(float)
    c.rel = c.lib / c.lib.mean()
    c.present = [l for l in LAYER_ORDER if (c.lay == l).sum() >= MIN_SPOTS]
    return c


def local_J(c, x, pa, pb, tag):
    sd = x.std(axis=0); sd[sd == 0] = np.nan
    z = (x - x.mean(axis=0)) / sd
    op, steps, ridge = (c.lazy, 4, 1.0) if tag == "lazy4" else (c.heat, 1, 0.0)
    for _ in range(steps):
        z = op @ z
    d = z[c.j] - z[c.i]
    dx, dy = d[:, pa], d[:, pb]
    cross = -2 * (c.pool @ (dx * dy))
    ea, eb = c.pool @ (dx * dx), c.pool @ (dy * dy)
    ref = (np.sum(dx * dx, axis=0) + np.sum(dy * dy, axis=0)) / c.m
    den = ea + eb + ridge * c.mass * ref[None, :]
    return np.divide(cross, den, out=np.zeros_like(cross), where=den > 0)[:, 0]


# ---- regenerate every scene
t = time.time()
ctx, scenes = {}, {}
for s in SECTIONS:
    c = ctx[s] = build(s)
    rng = np.random.default_rng([SEED, int(s), 7])
    for beta in BETAS:
        for rep in range(REPS):
            for a_l, b_l in zip(LAYER_ORDER[:-1], LAYER_ORDER[1:]):
                if a_l not in c.present or b_l not in c.present:
                    continue
                ind = c.heat @ np.column_stack([(c.lay == a_l).astype(float)] * PER_LAYER + [(c.lay == b_l).astype(float)] * PER_LAYER)
                lam = c.rel[:, None] * np.exp(beta * ind)
                lam *= MEAN_COUNT / lam.mean(axis=0, keepdims=True)
                x = np.log1p(1e4 * rng.poisson(lam) / c.lib[:, None])
                truth = ((c.lay[c.i] == a_l) & (c.lay[c.j] == b_l)) | ((c.lay[c.i] == b_l) & (c.lay[c.j] == a_l))
                scenes[(s, beta, rep, f"{a_l}|{b_l}")] = (x, truth)
t_gen = time.time() - t
print("scenes", len(scenes), f"{t_gen:.0f}s", flush=True)
names = [f"g{k}" for k in range(2 * PER_LAYER)]


def frame(x):
    return pd.DataFrame(x, columns=names)


def train(keys, group_of):
    tr = [dict(expression=frame(scenes[k][0]), graph=ctx[k[0]].graph, group=group_of(k)) for k in keys]
    return jw.fit_jetwork(tr, genes=names, partners=PARTNERS)


def apply(model, key):
    x, _ = scenes[key]
    return jw.score_jetwork_edges(model, frame(x), ctx[key[0]].graph)["jetwork"].to_numpy()


rows = []
t_meta = t_in = t_rep = t_don = 0.0
n_in = n_rep = n_don = 0
n_train_don = []
for key, (x, truth) in scenes.items():
    s, beta, rep, iface = key
    c = ctx[s]
    base = dict(unit=s, interface=iface, beta=beta, rep=rep)
    # 1. metagenes
    t = time.time()
    sd = x.std(axis=0); sd[sd == 0] = np.nan
    z = np.nan_to_num((x - x.mean(axis=0)) / sd)
    mg = np.column_stack([z[:, :PER_LAYER].mean(axis=1), z[:, PER_LAYER:].mean(axis=1)])
    u = c.heat @ mg
    maps = {"metagene_neg_dAdB_1step": -(u[c.i, 0] - u[c.j, 0]) * (u[c.i, 1] - u[c.j, 1]),
            "metagene_neg_dAdB_raw": -(mg[c.i, 0] - mg[c.j, 0]) * (mg[c.i, 1] - mg[c.j, 1]),
            "metagene_J_lazy4_ridge1": local_J(c, mg, [0], [1], "lazy4"),
            "metagene_J_heat1": local_J(c, mg, [0], [1], "heat1")}
    t_meta += time.time() - t
    for nm, sc in maps.items():
        ap, iou = iou_ap(sc, truth); rows.append(dict(**base, variant=nm, ap=ap, iou_at_T=iou))
    # 2. in-sample B=C (check) and held-out networks
    t = time.time(); mod = train([key], lambda k: "self"); sc = apply(mod, key); t_in += time.time() - t; n_in += 1
    ap, iou = iou_ap(sc, truth); rows.append(dict(**base, variant="C_insample", ap=ap, iou_at_T=iou))
    t = time.time()
    other = (s, beta, 1 - rep, iface)
    mod = train([other], lambda k: "rep"); sc = apply(mod, key); t_rep += time.time() - t; n_rep += 1
    ap, iou = iou_ap(sc, truth); rows.append(dict(**base, variant="C_heldout_replicate", ap=ap, iou_at_T=iou))
    t = time.time()
    trk = [k for k in scenes if k[1] == beta and k[3] == iface and DONOR[k[0]] != DONOR[s]]
    n_train_don.append(len(trk))
    mod = train(trk, lambda k: DONOR[k[0]]); sc = apply(mod, key); t_don += time.time() - t; n_don += 1
    ap, iou = iou_ap(sc, truth); rows.append(dict(**base, variant="C_heldout_donor", ap=ap, iou_at_T=iou))
    if len(rows) % 400 < 8: print(len(rows), f"{time.time()-T0:.0f}s", flush=True)
pd.DataFrame(rows).to_csv(OUT + "/fig5b_holdout_rows.csv.gz", index=False)
json.dump(dict(job_wall_s=time.time() - T0, scene_generation_s=t_gen, scenes=len(scenes), metagene_s_per_scene=t_meta / len(scenes),
               insample_fit_apply_s_per_scene=t_in / n_in, heldout_replicate_s_per_scene=t_rep / n_rep,
               heldout_donor_s_per_scene=t_don / n_don, donor_training_scenes_min_mean_max=[min(n_train_don), float(np.mean(n_train_don)), max(n_train_don)]),
          open(OUT + "/runtime_holdout.json", "w"), indent=1)
print("done", time.time() - T0)
```
