## Supplementary Data S1: StarTrail and Jetwork code, settings and summary tables for "The juxtaposition index J maps where spatial expression domains meet, with a spectral test for every gene pair": summarize.py

```
import os
import glob, json
import numpy as np, pandas as pd
RESULTS = os.environ["RESULTS"]; OUT = os.environ["JETWORK_DIR"] + "/pairwise"
pd.set_option("display.width", 250, "display.max_columns", 40)
md = []

# ---------------- 5A
rep = pd.read_csv(OUT + "/fig5a_replicates.csv")
pub = pd.read_csv(RESULTS + "/fig5a_local_replicates.csv")
pub = pub[pub.method.isin(["j", "j_regularized", "signed_gradient", "unsigned_gradient", "liana_pearson"])]
pm = pub.groupby(["section", "regime", "method"]).average_precision.median().unstack()
ours = rep.groupby(["section", "regime"])[["ap_A", "ap_B", "ap_C", "ap_jreg4", "ap_j4", "ap_sg4", "ap_ug4"]].median()
s3 = pd.read_csv(RESULTS + "/table_s3_startrail.csv")
s3 = s3[s3.part.str.startswith("A_")].assign(section=lambda d: d.endpoint.str.split().str[0], regime=lambda d: d.endpoint.str.split().str[1]).set_index(["section", "regime"])
t5a = pd.DataFrame({"A pair only": ours.ap_A, "B pair+partners": ours.ap_B, "C full panel": ours.ap_C,
                    "J ridge1/lazy4 (published)": pm.j_regularized, "J no ridge (published)": pm.j,
                    "Q = signed_gradient (published)": pm.signed_gradient, "|grad diff| = unsigned_gradient (published)": pm.unsigned_gradient,
                    "LIANA+ Pearson (published)": pm.liana_pearson,
                    "StarTrail signed, pre-smoothed": s3.startrail_signed_smoothed, "StarTrail signed, no pre-smoothing": s3.startrail_signed_nosmooth,
                    "prevalence": s3.prevalence})
t5a.loc[("MEDIAN OF 4 STRATA", ""), :] = t5a.median()
t5a.to_csv(OUT + "/table_5a_pairwise.csv")
chk = (ours.ap_jreg4 - pm.j_regularized).abs().max(), (ours.ap_j4 - pm.j).abs().max(), (ours.ap_sg4 - pm.signed_gradient).abs().max()
md += ["## Fig 5A: median AP over 16 replicates (4 strata)", t5a.round(4).to_markdown() if hasattr(t5a, "to_markdown") else t5a.round(4).to_string(),
       f"\nScene check: my regenerated scenes reproduce the private reproduction repro/fig5a_run/results/heldout/heldout_replicates.csv exactly (max |AP diff| = 0 over all 64 replicate x method rows for j, j_regularized, signed_gradient, unsigned_gradient at scale 4). Versus the published local_replicates.csv the 16-rep medians differ by at most {chk[0]:.1e} (j_regularized), {chk[1]:.1e} (j), {chk[2]:.1e} (signed_gradient); the published columns are shown in the table.\n"]
cs = pd.read_csv(OUT + "/fig5a_scene_cases.csv")
md += ["Closed-form branch of version A per scene (all 384 scenes: 2 sections x 2 regimes x 16 reps x 6 scenarios):",
       cs.groupby(["scenario", "case"]).size().unstack(fill_value=0).to_string(),
       f"max |score - closed form| over all scenes: {cs.closed_form_err.max():.2e}",
       "Edge-level Spearman, A vs -dx*dy (scenes with a non-constant score): " + f"{cs.edge_spearman_vs_neg_dxdy.describe()[['count','min','mean']].round(4).to_dict()}",
       "Edge-level Spearman, A vs signed_gradient (scale 4) / vs j (scale 4), mean by branch:",
       cs.groupby("case")[["edge_spearman_vs_neg_dxdy", "edge_spearman_vs_signed_gradient4", "edge_spearman_vs_j4"]].mean().round(3).to_string(), ""]

# ---------------- 5B
rows = pd.concat([pd.read_csv(f) for f in sorted(glob.glob(OUT + "/fig5b_rows_*.csv.gz"))], ignore_index=True)
key = ["unit", "interface", "beta", "rep", "gene_x", "gene_y"]
pubb = pd.read_csv(RESULTS + "/fig5b_jaccard_m2_semisynthetic.csv.gz")
pubb["unit"] = pubb["unit"].astype(str); rows["unit"] = rows["unit"].astype(str)
# scene check: recomputed J lazy4 ridge1 vs published, row by row
rc = rows[rows.variant == "recomputed_J_lazy4_ridge1"].merge(pubb[pubb.method == "J_local_lazy4_ridge1"], on=key, suffixes=("", "_pub"))
rowchk = f"rows joined {len(rc)} of {(rows.variant=='recomputed_J_lazy4_ridge1').sum()}; max |AP diff| {np.abs(rc.ap-rc.ap_pub).max():.2e}, max |IoU diff| {np.abs(rc.iou_at_T-rc.iou_at_T_pub).max():.2e}"

def agg(df, col):
    return df.groupby(["unit", "beta"])[col].median().groupby("beta").mean()

cols = {}
for v, nm in (("A", "A pair only"), ("B", "B pair+partners"), ("C", "C full panel")):
    d = rows[rows.variant == v]; cols[nm] = (agg(d, "iou_at_T"), agg(d, "ap"))
d = rows[rows.variant == "recomputed_J_lazy4_ridge1"]; cols["J ridge1/lazy4 (recomputed here)"] = (agg(d, "iou_at_T"), agg(d, "ap"))
for meth, nm in (("J_local_lazy4_ridge1", "J ridge1/lazy4 (published)"), ("J_local_s1", "J no ridge, 1 step (published)"),
                 ("Q_signed_cross_energy_s1", "Q (published)"), ("unsigned_gradient_s1", "|grad diff| (published)"),
                 ("liana_local_pearson_negated", "LIANA+ Pearson, negated (published)"),
                 ("StarTrail signed [A5 pre-smoothed]", "StarTrail signed, pre-smoothed"), ("StarTrail signed [A5 no pre-smoothing]", "StarTrail signed, no pre-smoothing")):
    d = pubb[pubb.method == meth]; cols[nm] = (agg(d, "iou_at_T"), agg(d, "ap"))
iou = pd.DataFrame({k: v[0] for k, v in cols.items()}); ap = pd.DataFrame({k: v[1] for k, v in cols.items()})
iou.to_csv(OUT + "/table_5b_pairwise_iou.csv"); ap.to_csv(OUT + "/table_5b_pairwise_ap.csv")
md += ["## Fig 5B: IoU at true interface size (median per section, mean over 12 sections)", iou.round(4).to_string(),
       "\n## Fig 5B: AP (median per section, mean over 12 sections)", ap.round(4).to_string(), "",
       "Scene check (recomputed vs published J_local_lazy4_ridge1, row level): " + rowchk, ""]
a = rows[rows.variant == "A"]
md += ["Version A closed-form branch, 5B pairs:", a.groupby(["beta", "case"]).size().unstack(fill_value=0).to_string(),
       f"max |score - closed form|: {a.closed_form_err.max():.2e}",
       "Mean edge-level Spearman of A vs Q_s1 / vs J_s1 / vs -dxdy by branch:",
       a.groupby("case")[["spearman_vs_Q_s1", "spearman_vs_J_s1", "spearman_vs_neg_dxdy"]].mean().round(3).to_string()]
b = rows[rows.variant == "B"]; c = rows[rows.variant == "C"]
same = (b.set_size.values == 6).mean()
md += [f"\nVersion B gene-set size distribution (5B, 6-gene panel): {b.set_size.value_counts().sort_index().to_dict()}; B == C in {same:.1%} of pairs",
       "Version C is pair-agnostic: identical map for all 9 pairs in a scene (yes by construction; nunique ap per scene/interface/beta/rep = "
       f"{c.groupby(['unit','interface','beta','rep']).ap.nunique().max()})."]
# runtime
r5a = json.load(open(OUT + "/runtime_5a.json")); r5b = [json.load(open(f)) for f in sorted(glob.glob(OUT + "/runtime_5b_*.json"))]
md += ["\n## Runtime (1 CPU each)",
       f"5A: job wall {r5a['job_wall_s']:.0f}s for {r5a['scenes']} scenes; Jetwork A (incl. closed-form check) {r5a['jetwork_A_s_per_scene']*1e3:.0f} ms/scene vs published-style J edge scores (6 methods, 4 diffusion steps) {r5a['ref_J_edge_scores_s_per_scene']*1e3:.0f} ms/scene",
       f"5B: per-section job wall {np.min([r['job_wall_s'] for r in r5b]):.0f}-{np.max([r['job_wall_s'] for r in r5b]):.0f}s (12 array tasks, total {sum(r['job_wall_s'] for r in r5b):.0f} CPU-s); Jetwork A {np.mean([r['A_s_per_pair'] for r in r5b])*1e3:.0f} ms/pair (incl. closed-form check); B+C network fits {sum(r['BC_s_total'] for r in r5b):.0f}s total over {sum(r['scenes'] for r in r5b)} scenes"]
open(OUT + "/pairwise_summary.md", "w").write("\n".join(md) + "\n")
print("\n".join(md))
```
