## Supplementary Data S1: StarTrail and Jetwork code, settings and summary tables for "The juxtaposition index J maps where spatial expression domains meet, with a spectral test for every gene pair": summarize_augk.py

```
import os
import glob, json
import numpy as np, pandas as pd
RESULTS = os.environ["RESULTS"]; OUT = os.environ["JETWORK_DIR"] + "/pairwise"
pd.set_option("display.width", 250)
rd = lambda p: pd.concat([pd.read_csv(f) for f in sorted(glob.glob(OUT + p))], ignore_index=True).assign(unit=lambda d: d.unit.astype(str))
k, kp, au = rd("/fig5b_augk_rows_*.csv.gz"), rd("/fig5b_augk_partners_*.csv.gz"), rd("/fig5b_aug_rows_*.csv.gz")
ho = pd.read_csv(OUT + "/fig5b_holdout_rows.csv.gz"); ho["unit"] = ho["unit"].astype(str)
key = ["unit", "interface", "beta", "rep", "gene_x", "gene_y"]
chk = k[k.variant == "B_k12"].merge(au[au.variant == "B"], on=key, suffixes=("", "_o"))
out = [f"check: B_k12 vs earlier B rows {len(chk)}, max|AP diff| {(chk.ap-chk.ap_o).abs().max():.1e}, max|IoU diff| {(chk.iou_at_T-chk.iou_at_T_o).abs().max():.1e}"]
ref = ho[ho.variant == "metagene_J_lazy4_ridge1"].assign(variant="oracle metagene J lazy4 ridge1 (true groups, from 3rd check)")[["unit","interface","beta","rep","variant","ap","iou_at_T"]]
ref["gene_x"] = 0; ref["gene_y"] = 3
allr = pd.concat([k, au[au.variant.isin(["A", "oracle_metagene_1step"])].assign(variant=lambda d: d.variant.replace({"oracle_metagene_1step": "oracle metagene -dAdB 1step (true groups)"})), ref])
order = ["A", "B_k2", "B_k4", "B_k8", "B_k12", "B_thr0.3", "B_thr0.5", "combined_thr0.5_J_lazy4_ridge1", "combined_thr0.5_neg_dAdB_1step",
         "oracle metagene J lazy4 ridge1 (true groups, from 3rd check)", "oracle metagene -dAdB 1step (true groups)"]
tab = lambda c: allr.groupby(["variant", "unit", "beta"])[c].median().groupby(["variant", "beta"]).mean().unstack().reindex(order)
iou, ap = tab("iou_at_T"), tab("ap"); iou.to_csv(OUT + "/table_5b_augk_iou.csv"); ap.to_csv(OUT + "/table_5b_augk_ap.csv")
out += ["\n## IoU at true size (median per section, mean over 12)", iou.round(4).to_string(), "\n## AP", ap.round(4).to_string()]
rows = []
for (rule, beta), d in kp.groupby(["rule", "beta"]):
    sel = d.n_x.sum() + d.n_y.sum(); same = d.x_same_layer.sum() + d.y_same_layer.sum()
    rows.append(dict(rule=rule, beta=beta, partners_kept=sel / (2 * len(d)), precision=same / sel, recall=same / (4 * len(d)),
                     frac_background=(d.x_bg.sum() + d.y_bg.sum()) / sel, frac_other_layer_marker=(d.x_other_marker.sum() + d.y_other_marker.sum()) / sel,
                     min_kept=min(d.n_x.min(), d.n_y.min()), max_kept=max(d.n_x.max(), d.n_y.max())))
pt = pd.DataFrame(rows).set_index(["rule", "beta"]); pt.to_csv(OUT + "/table_5b_augk_partner_precision.csv")
out += ["\n## Partner selection per focal gene (recall = share of the 2 same-layer markers found; precision = same-layer share of kept partners)", pt.round(3).to_string()]
rt = [json.load(open(f)) for f in sorted(glob.glob(OUT + "/runtime_augk_*.json"))]
out += ["\n## Runtime (1 CPU per array task)",
        f"job wall {min(x['job_wall_s'] for x in rt):.0f}-{max(x['job_wall_s'] for x in rt):.0f}s per section ({sum(x['job_wall_s'] for x in rt):.0f} CPU-s total, {sum(x['pairs'] for x in rt)} pairs)",
        f"Jetwork fits for all six partner rules {np.mean([x['fits_s_per_pair_all_rules'] for x in rt])*1e3:.0f} ms/pair (identical gene sets reused within a scene); combined metagene scores {np.mean([x['combined_s_per_pair'] for x in rt])*1e3:.0f} ms/pair"]
open(OUT + "/pairwise_augk_summary.md", "w").write("\n".join(out) + "\n"); print("\n".join(out))
```
