## Supplementary Data S1: StarTrail and Jetwork code, settings and summary tables for "The juxtaposition index J maps where spatial expression domains meet, with a spectral test for every gene pair": summarize_augmented.py

```
import os
import glob, json
import numpy as np, pandas as pd
RESULTS = os.environ["RESULTS"]; OUT = os.environ["JETWORK_DIR"] + "/pairwise"
pd.set_option("display.width", 250)
rd = lambda p: pd.concat([pd.read_csv(f) for f in sorted(glob.glob(OUT + p))], ignore_index=True).assign(unit=lambda d: d.unit.astype(str))
r, pr, old = rd("/fig5b_aug_rows_*.csv.gz"), rd("/fig5b_aug_partners_*.csv.gz"), rd("/fig5b_rows_1*.csv.gz")
ho = pd.read_csv(OUT + "/fig5b_holdout_rows.csv.gz"); ho["unit"] = ho["unit"].astype(str)
key = ["unit", "interface", "beta", "rep", "gene_x", "gene_y"]
chkA = r[r.variant == "A"].merge(old[old.variant == "A"], on=key, suffixes=("", "_o"))
chkO = r[r.variant == "oracle_metagene_1step"].drop_duplicates(key[:4]).merge(ho[ho.variant == "metagene_neg_dAdB_1step"], on=key[:4], suffixes=("", "_o"))
out = [f"checks vs earlier runs: A (pair only) rows {len(chkA)} max|AP diff| {(chkA.ap-chkA.ap_o).abs().max():.1e}; oracle metagene scenes {len(chkO)} max|AP diff| {(chkO.ap-chkO.ap_o).abs().max():.1e}"]
def tab(c):
    return r.groupby(["variant", "unit", "beta"])[c].median().groupby(["variant", "beta"]).mean().unstack().reindex(["A", "B", "C", "oracle_metagene_1step"])
iou, ap = tab("iou_at_T"), tab("ap"); iou.to_csv(OUT + "/table_5b_aug_iou.csv"); ap.to_csv(OUT + "/table_5b_aug_ap.csv")
out += ["\n## IoU at true size (median per section, mean over 12)", iou.round(4).to_string(), "\n## AP", ap.round(4).to_string()]
# partner selection
rows = []
for beta, d in pr.groupby("beta"):
    for tag in "xy":
        pass
    sel = d[["n_x", "n_y"]].sum().sum()
    cat = {k: (d[f"x_{k}"].sum() + d[f"y_{k}"].sum()) for k in ("same_layer", "opp_focal", "other_marker", "bg_random", "bg_smooth")}
    rec = (d.x_same_layer.sum() + d.y_same_layer.sum()) / (2 * PER * len(d)) if False else (d.x_same_layer.sum() + d.y_same_layer.sum()) / (2 * 2 * len(d))
    rows.append(dict(beta=beta, pairs=len(d), partners_per_gene=sel / (2 * len(d)), precision_same_layer=cat["same_layer"] / sel,
                     recall_of_2_same_layer=rec, frac_opposite_focal=cat["opp_focal"] / sel, frac_other_layer_markers=cat["other_marker"] / sel,
                     frac_bg_random=cat["bg_random"] / sel, frac_bg_smooth=cat["bg_smooth"] / sel,
                     both_correct_pairs=((d.x_same_layer == 2) & (d.y_same_layer == 2)).mean(),
                     mean_panel_genes=d.panel_genes.mean(), mean_other_marker_genes=d.n_other_marker_genes.mean()))
pt = pd.DataFrame(rows).set_index("beta"); pt.to_csv(OUT + "/table_5b_aug_partner_precision.csv")
out += ["\n## Version B partner selection (per focal gene; at most 2 same-layer markers exist in the panel, so max precision at 12 partners is 2/12)", pt.round(3).T.to_string()]
b = r[r.variant == "B"]
out += [f"\nB gene-set size (genes in the Jetwork fit): min/mean/max {b.set_size.min()}/{b.set_size.mean():.1f}/{b.set_size.max()}"]
rt = [json.load(open(f)) for f in sorted(glob.glob(OUT + "/runtime_aug_*.json"))]
out += ["\n## Background field settings per section (layer width in hops, heat steps, corr at that width)",
        pd.DataFrame(rt)[["section", "layer_width_hops", "smooth_heat_steps", "corr_at_width"]].round(2).to_string(index=False),
        "\n## Runtime (1 CPU per array task)",
        f"job wall {min(x['job_wall_s'] for x in rt):.0f}-{max(x['job_wall_s'] for x in rt):.0f}s per section ({sum(x['job_wall_s'] for x in rt):.0f} CPU-s total, {sum(x['pairs'] for x in rt)} pairs, {sum(x['scenes'] for x in rt)} scenes)",
        f"per pair: A {np.mean([x['A_s_per_pair'] for x in rt])*1e3:.0f} ms, B (partner search + fit) {np.mean([x['B_s_per_pair_incl_coexpression'] for x in rt])*1e3:.0f} ms; per scene: C (full panel fit) {np.mean([x['C_s_per_scene'] for x in rt])*1e3:.0f} ms, oracle metagene {np.mean([x['oracle_s_per_scene'] for x in rt])*1e3:.0f} ms"]
open(OUT + "/pairwise_aug_summary.md", "w").write("\n".join(out) + "\n"); print("\n".join(out))
```
