## Supplementary Data S1: StarTrail and Jetwork code, settings and summary tables for "The juxtaposition index J maps where spatial expression domains meet, with a spectral test for every gene pair": summarize_followup.py

```
import os
import glob, json
import numpy as np, pandas as pd
RESULTS = os.environ["RESULTS"]; OUT = os.environ["JETWORK_DIR"] + "/pairwise"
pd.set_option("display.width", 250, "display.max_columns", 40)
fu = pd.concat([pd.read_csv(f) for f in sorted(glob.glob(OUT + "/fig5b_followup_rows_*.csv.gz"))], ignore_index=True)
old = pd.concat([pd.read_csv(f) for f in sorted(glob.glob(OUT + "/fig5b_rows_*.csv.gz"))], ignore_index=True)
for d in (fu, old): d["unit"] = d["unit"].astype(str)
pub = pd.read_csv(RESULTS + "/fig5b_jaccard_m2_semisynthetic.csv.gz"); pub["unit"] = pub["unit"].astype(str)
allr = pd.concat([fu[["unit","beta","variant","ap","iou_at_T"]], old[["unit","beta","variant","ap","iou_at_T"]]])
def agg(d, c): return d.groupby(["unit", "beta"])[c].median().groupby("beta").mean()
def table(c):
    cols = {"A (pair, 2 genes)": allr[allr.variant == "A"], "B=C (6 marker genes)": allr[allr.variant == "C"]}
    for k, nm in (("J_lazy4_ridge1", "J lazy4 ridge1"), ("J_s1", "J heat1 (no ridge)"), ("Q", "Q"), ("absgrad", "|grad diff|")):
        cols[f"pooled {nm}: mean"] = allr[allr.variant == f"pooled_{k}_mean"]
        if k != "absgrad": cols[f"pooled {nm}: mean of positive parts"] = allr[allr.variant == f"pooled_{k}_posmean"]
    cols["B_real (in-sample, real HVG partners)"] = allr[allr.variant == "B_real"]
    cols["J_local_lazy4_ridge1 (per pair, published)"] = pub[pub.method == "J_local_lazy4_ridge1"]
    return pd.DataFrame({k: agg(v, c) for k, v in cols.items()}).T
iou, ap = table("iou_at_T"), table("ap")
iou.to_csv(OUT + "/table_5b_followup_iou.csv"); ap.to_csv(OUT + "/table_5b_followup_ap.csv")
b = fu[fu.variant == "B_real"]
pm = fu[fu.variant == "pooled_absgrad_mean"]; pp = fu[fu.variant == "pooled_absgrad_posmean"]
r = [json.load(open(f)) for f in sorted(glob.glob(OUT + "/runtime_followup_*.json"))]
md = ["## Fig 5B follow-up: IoU at true interface size (median per section, mean over 12 sections)", iou.round(4).to_string(),
      "\n## AP", ap.round(4).to_string(),
      f"\nPooled |grad diff| mean == posmean (non-negative map): {np.allclose(pm.ap.values, pp.ap.values)}",
      "\nB_real set size (genes in the Jetwork): " + str(b.set_size.describe()[["min","mean","max"]].round(1).to_dict()) +
      f"; partners per gene mean x/y {b.partners_x.mean():.1f}/{b.partners_y.mean():.1f}; shared partners mean {b.shared.mean():.1f}",
      "Real B maps differ per pair (distinct AP values per scene, mean count): " + str(b.groupby(['unit','interface','beta','rep']).ap.nunique().mean().round(2)),
      "\n## Runtime (1 CPU per array task)",
      f"12 array tasks, job wall {min(x['job_wall_s'] for x in r):.0f}-{max(x['job_wall_s'] for x in r):.0f}s each ({sum(x['job_wall_s'] for x in r):.0f} CPU-s total); "
      f"HVG selection + smoothing 2000 genes {np.mean([x['hvg_select_smooth_s'] for x in r]):.1f}s/section; "
      f"real B {np.mean([x['real_B_s_per_pair'] for x in r])*1e3:.0f} ms/pair (partner search + Jetwork fit + scoring, {sum(x['pairs'] for x in r)} pairs); "
      f"pooled baselines {sum(x['pooled_s_total'] for x in r)/sum(x['scenes'] for x in r)*1e3:.0f} ms/scene"]
open(OUT + "/pairwise_followup_summary.md", "w").write("\n".join(md) + "\n"); print("\n".join(md))
```
