## Supplementary Data S1: StarTrail and Jetwork code, settings and summary tables for "The juxtaposition index J maps where spatial expression domains meet, with a spectral test for every gene pair": summarize_holdout.py

```
import os
import glob, json
import numpy as np, pandas as pd
RESULTS = os.environ["RESULTS"]; OUT = os.environ["JETWORK_DIR"] + "/pairwise"
pd.set_option("display.width", 250)
ho = pd.read_csv(OUT + "/fig5b_holdout_rows.csv.gz"); ho["unit"] = ho["unit"].astype(str)
rd = lambda p: pd.concat([pd.read_csv(f) for f in sorted(glob.glob(OUT + p))], ignore_index=True).assign(unit=lambda d: d.unit.astype(str))
old, fu = rd("/fig5b_rows_*.csv.gz"), rd("/fig5b_followup_rows_*.csv.gz")
key = ["unit", "interface", "beta", "rep"]
c = old[old.variant == "C"].drop_duplicates(key)
chk = ho[ho.variant == "C_insample"].merge(c, on=key, suffixes=("", "_old"))
print("in-sample B=C check vs run_5b: rows", len(chk), "max |AP diff|", (chk.ap - chk.ap_old).abs().max(), "max |IoU diff|", (chk.iou_at_T - chk.iou_at_T_old).abs().max())
pub = pd.read_csv(RESULTS + "/fig5b_jaccard_m2_semisynthetic.csv.gz"); pub["unit"] = pub["unit"].astype(str)
pub = pub[pub.method == "J_local_lazy4_ridge1"].assign(variant="J_local_lazy4_ridge1 (per pair)")
sel = lambda d, v: d[d.variant == v][key + ["variant", "ap", "iou_at_T"]]
parts = [ho, sel(old, "A"), sel(old, "C").assign(variant="B=C in-sample (run_5b)"), pub.assign(rep=pub.rep)[key + ["variant", "ap", "iou_at_T"]]]
for v in ("pooled_J_lazy4_ridge1_mean", "pooled_Q_mean", "pooled_absgrad_mean", "pooled_J_s1_mean"): parts.append(sel(fu, v))
allr = pd.concat(parts)
order = ["A", "metagene_neg_dAdB_raw", "metagene_neg_dAdB_1step", "metagene_J_heat1", "metagene_J_lazy4_ridge1", "pooled_J_lazy4_ridge1_mean", "pooled_J_s1_mean",
         "pooled_Q_mean", "pooled_absgrad_mean", "B=C in-sample (run_5b)", "C_heldout_replicate", "C_heldout_donor", "J_local_lazy4_ridge1 (per pair)"]
def tab(c):
    t = allr.groupby(["variant", "unit", "beta"])[c].median().groupby(["variant", "beta"]).mean().unstack()
    return t.reindex(order)
iou, ap = tab("iou_at_T"), tab("ap")
iou.to_csv(OUT + "/table_5b_holdout_iou.csv"); ap.to_csv(OUT + "/table_5b_holdout_ap.csv")
r = json.load(open(OUT + "/runtime_holdout.json"))
n = ho[ho.variant == "C_insample"].groupby("beta").size()
out = ["## Fig 5B checks 3: IoU at true size", iou.round(4).to_string(), "\n## AP", ap.round(4).to_string(),
       f"\nin-sample B=C reproduced inside this job vs run_5b: rows {len(chk)}, max |AP diff| {(chk.ap-chk.ap_old).abs().max():.1e}, max |IoU diff| {(chk.iou_at_T-chk.iou_at_T_old).abs().max():.1e}",
       f"scenes scored: {n.sum()} ({n.to_dict()}); donor-held-out training scenes per target (same beta+interface, other donors): min/mean/max {r['donor_training_scenes_min_mean_max']}",
       "\n## Runtime (1 CPU, single job)", json.dumps({k: round(v, 3) if isinstance(v, float) else v for k, v in r.items()}, indent=1)]
open(OUT + "/pairwise_holdout_summary.md", "w").write("\n".join(out) + "\n"); print("\n".join(out))
```
