## Supplementary Data S1: StarTrail and Jetwork code, settings and summary tables for "The juxtaposition index J maps where spatial expression domains meet, with a spectral test for every gene pair": README.md

# StarTrail comparison and Jetwork additions for the J score manuscript (bioRxiv; manuscript version v21) - code and summary tables

Package date: 2026-11-30. Manuscript version: **v21**. This package collects the scripts, SLURM files, settings and summary tables of the two analyses that were
added to the J score paper: **(1) the StarTrail comparison** and **(2) the additional Jetwork analyses** (Fig 5A-5C, 7, 8, 9, Table S18).
It does not contain new results. Everything that the manuscript reports for these two analyses can be traced through `MAPPING.csv`; `CHECKS.md`
records what was re-run before the package was made. Raw data, intermediate fit files and the StarTrail source are not included (see "Not shipped").

## 1. Status relative to the original benchmark protocol
Both analyses were added after the benchmark protocol of the original paper; existing-method values in every figure come from the authors' original code and
published tables (marked "authors' original code" in `MAPPING.csv`), not from this package.

**StarTrail.** One configuration was frozen before the full run (`startrail/startrail_settings.json`, frozen 2026-11-26 01:03 UTC; version "pre-smoothed").
Five amendments are in `amendments/`:
* **A1** (library size 0 handling) and **A2** (simulated scenes use the log1p z-score fallback normalisation) are technical changes made before the full run.
* **A3** (single-cell step 0.8 x median nearest-neighbour distance), **A4** (no pre-smoothing) and **A5** (simulated scenes use the same library input as J) are
  post hoc variants that were added after earlier StarTrail results had been seen. They are reported next to, and never replace, the frozen-rule results,
  except that A5 replaces the superseded simulated-scene values (below).
* In the amendment files, 'user' refers to the analyst who ran these analyses.
* `amendments/AMENDMENT_TIMELINE.md` lists, for every amendment, the time stamp in the file, the file time, the sha256 and the creation times of the result files.

**Jetwork.** Exploratory, J only, run after the StarTrail comparison; no StarTrail fit is involved.
* Fig 5A and 5B are **in-sample**: the Jetwork network is built from the same scene that is scored (one section/scene, same expression as the local J maps).
  Fig 5B also has held-out and augmented-panel checks (`jetwork/pairwise`); they are labelled in the table names and in `jetwork/pairwise/README.md`.
* Fig 5C, 8, 9 and Table S18 are **held-out**: the network is trained on the other specimens (leave-one-specimen-out, as in the authors' `table_s18.py`) and applied to the held-out one.
* Two versions are reported: sparse (12 strongest links per gene in both layers, as in Table S18) and dense (same pipeline without the 12-link cut).
  `jetwork/pairs` also computes a third variant (dense P-, sparse T). According to the file records, all three variants (sparse, dense, dense P- with sparse T) are in the first run of `run_pairs.py`; there is no earlier plan file (see `CHECKS.md`).

## 2. StarTrail versions
* **Pre-smoothed** (frozen pipeline): radius pre-smoothing of the counts, SCTransform v2 (measured data) or log1p/z-score fallback (simulated scenes), `fit_NNGP(coords, y, 10, 1)`, `finite_difference` step 0.8 x min_sep.
* **No pre-smoothing** (A4): identical, but the raw counts go straight to normalisation.
* **seqFISH / MERFISH cell-level step** (A3): for MERFISH (simulated) and seqFISH (measured) the finite-difference step is 0.8 x median nearest-neighbour distance of the scaled coordinates
  (rows tagged `[step variant]`; e.g. Fig 9 embryo 0.801); the frozen min_sep step is degenerate on irregular single-cell coordinates. In the A5 and no-smoothing runs the step rule of A3 is used for MERFISH/seqFISH.
* **A5**: simulated scenes (Fig 4, 5A, 5B) use as library the real per-spot/per-cell library of the manuscript's scene generator, i.e. the input J receives (`export_lib_a5.py`, `run_startrail_a5.R`).
  In `results/summary_table.csv` the columns `StarTrail_A5_presmoothed` and `StarTrail_A5_no_presmoothing` are the values used for the simulated figures.

### Superseded, not used in the manuscript
`results/superseded/summary_table_pre_a5.csv` and `summary_table_superseded_fallback.csv` hold the simulated-scene StarTrail values obtained before A5, with the
12-70-gene simulated library of A2. The library removed most of the interface signal; e.g. Fig 5A median AP was 0.001 (frozen), 0.019 (step variant) and 0.008 (no pre-smoothing), i.e. 0.001-0.019,
versus 0.175 / 0.068 after A5. They are kept only so that the change can be audited.

## 2b. Manuscript tables and where their values come from (by content; details in `MAPPING.csv`)
S3 = local maps (Fig 5); S12 = measured MERFISH near-interface ranking; S13 = semi-synthetic pair benchmark by beta (Fig 4); S14 = observed anatomical contacts, regional J (Fig 8, with the Jetwork rows);
S15 = touching vs same-domain (Fig 9; lower panel Jetwork sparse / dense / hybrid, no StarTrail; no file is named S15, see `MAPPING.csv`); S16 = original benchmark record (no StarTrail or Jetwork rows); S18 = held-out tissue-edge ranking (seqFISH, StarTrail network);
S19 = new table: panel D (touching vs same-domain) holds the StarTrail Fig 9 values (cortex 0.902 / 0.792, embryo 0.789 / 0.810, cell step 0.801; pre-smoothed / no pre-smoothing), plus the StarTrail Fig 6 reproducibility and redundancy, the S12 rows and the S14 AP / Jaccard / MERFISH rows.
In v21 Fig 9 no longer shows StarTrail.
`results/table_s3_startrail.csv` and `results/manuscript_extra_values.csv` are static copies whose generator was not located.

## 3. Layout
```
README.md  MAPPING.csv  CHECKS.md  MANIFEST.sha256  config.env
startrail/   scripts and SLURM files (startrail_run/, score/, merfish_meas/, s18_fix_20261128/, diagnostics/), settings, environment/, docs/figure_map.md,
             table_s18_startrail.py (wrapper around the authors' table_s18.py, which is used unchanged), startrail_out*/ (timing rows of the Fig 7 scene only)
jetwork/     pairwise/ (Fig 5A-B), fig5c_fig7/ (Fig 5C, 7), pairs/ (Fig 8, 9): scripts, SLURM files, summary tables, row-level outputs
amendments/  A1-A5 (cp -p), AMENDMENT_TIMELINE.md, amendment_times.csv
results/     summary tables from which the manuscript numbers are read; startrail_rows*/ (score rows); superseded/
figures/     Fig 9 with two added rows, Jetwork Q sparse and dense (fig9.png 300 dpi, fig9.pdf; StarTrail not drawn, v21), figure9_with_additions.py, the authors' original figure9 script (byte-identical copy)
checks/      scripts that produced CHECKS.md
```
`config.env` is the only place with paths: `source config.env` sets `PKG_ROOT`, `WORK`, `RESULTS`, `JETWORK_DIR` from its own location; set the external inputs
(authors' repository, bundle, data) in its "EXTERNAL INPUTS" block. SLURM output goes to `logs/` of the submission directory (`mkdir logs; sbatch ...` from `$PKG_ROOT`).

## 4. Software
R 4.4.2 (module `R/4.4.2-gfbf-2024a`), StarTrail 1.0.0 (installed from the repository at commit 863e9441675cd452c78ed09796d8104675a1dbaf, as recorded in the installed package description), Seurat 5.5.0, SeuratObject 5.4.0,
sctransform 0.4.3, spNNGP 1.0.2, data.table 1.18.4, Matrix 1.7.4 (`startrail/environment/R_sessionInfo.txt`). glmGamPoi is not installed (sctransform native implementation).
Python 3.11.3, numpy 1.25.1, scipy 1.11.1, pandas 2.0.3, h5py 3.9.0, scikit-learn 1.3.1 (`startrail/env_py.sh`, EasyBuild modules GCCcore/12.3.0, SciPy-bundle/2023.07, h5py/3.9.0, scikit-learn/1.3.1);
matplotlib/3.7.2-gfbf-2023a only for `figures/`. Jetwork uses the authors' `jetwork.py`, `loaders.py`, `table_s18.py` and `juxtaposed` (python) from their Table S18 bundle, unmodified (`J_BUNDLE`).
Seeds: manuscript SEED 20261122; MERFISH replicate seed 202611220 + rep; StarTrail fit seed = sum(utf8ToInt(paste0(scene, gene_id))).

## 5. Run order
Submit from `$PKG_ROOT` after `source config.env`; the job tables (`jobs_*.csv`) list every fit. Each step is resumable (existing outputs are skipped).
**StarTrail** (`startrail/startrail_run`, `startrail/score`; ids in `jobs_*.csv`)
1. `export.sbatch` (array 0-27; `export_full.py`: b2 x12, m2 x12, dlpfc_meas, seqfish, merfish) and `convert.sbatch` (seqFISH counts).
2. Prep (pre-smoothing + normalisation): `prep_sim.sbatch` (+`prep_sim_retry`), `prep_meas.sbatch`; no-smoothing: `prep_nosmooth_sim.sbatch`, `prep_nosmooth_meas.sbatch`; A5: `export_lib_a5.py`, `a5full_lib.sbatch`, `a5full_prep.sbatch`.
3. Fits (one gene per job, `run_startrail*.R fit`): `fit_full.sbatch` (frozen, array 0-399), `fit_variant.sbatch` (A3), `fit_nosmooth.sbatch` (A4), `a5full_fitA.sbatch` / `a5full_fitB.sbatch` / `a5full_fitretry.sbatch` (A5); pilots (`fit_pilot`, `fit_a5_pilot`) are documentation only.
4. Scoring: `score/score.sbatch` (frozen), `score_variant.sbatch`, `score_nosmooth.sbatch`, `score_a5.sbatch`, `score/j4.sbatch` (J4 rows for Fig 4).
5. Aggregation: `score/aggregate_a5.sbatch` (writes `summary_table.csv`, Fig 4-9 tables; `aggregate.py` is the pre-A5 version).
6. Measured MERFISH (Table S12/S14): `merfish_meas/prep_*_mm.sbatch`, `fit_meas_variants.sbatch`, `fit_meas_timing.sbatch`, `score_meas_presmooth.sbatch`, `score_meas_nosmooth.sbatch`, `aggregate_meas.sbatch`.
7. Table S18 (seqFISH): `s18_prep23.sbatch`, `s18_fit.sbatch` / `s18_fit2.sbatch`, `s18_table.sbatch <smooth|nosmooth>`.
**Jetwork** (`jetwork/`, scripts run from their own folder; `J_BUNDLE`, `BENCH_COPY`, `FIG5A_RUN`, `FIG9_REGEN` set)
1. `pairwise/run_5a.sbatch`, `run_5b.sbatch` (array 0-11), then `run_5b_followup`, `run_5b_holdout`, `run_5b_augmented` (array 0-11), `run_5b_augk` (array 0-11), then `python summarize*.py`.
2. `fig5c_fig7/run_fig5c.sbatch`, `run_fig7.sbatch`, `python summarize.py`.
3. `pairs/run_pairs.sbatch` (array 0-1: dlpfc, seqfish), `python summarize_pairs.py`.
4. `figures`: `sbatch checks/make_fig9.sbatch` (needs `BENCH_COPY`).

## 6. Time and resources (this cluster, one core per task unless noted)
* StarTrail: one gene fit + gradient about 154 s (pre-smoothed) and about 300 s (no pre-smoothing; extrapolated) on a 3,611-spot Visium section (Fig 7 scene; simulated scenes with about 4,200 spots take about 5-5.5 min per fit); 16 GB, 12 h limit per task.
  Frozen full run 400 tasks, 1,225 CPU-hours; A3, A4 and A5 repeat the fits for the affected figures (A5: 14,472 simulated genes x 2 versions, about 5.5 h per array task); `compute_summary.csv` is not shipped.
  Scoring: array of 5-6 tasks (one per figure family), 48 GB, up to 12 h limit; aggregation under 1 minute.
* Jetwork: each script needs seconds to a minute (Fig 5A 39 s for 384 scenes; Fig 5B 10-23 s per section; Fig 8/9 pair ranking 26 s DLPFC, 11 s seqFISH with 2 CPUs; Fig 7 DLPFC 6.47 s total); up to 40 GB for the DLPFC data.

## 7. Not run
* StarTrail network in Table S18 was run for seqFISH only (not for DLPFC or MERFISH).
* A no-smoothing version of the Fig 6 overlap-with-other-methods table (`results/fig6_startrail_overlap_with_methods.csv` is for the pre-smoothed version only).
* StarTrail combined with the quadratic Hotspot network (not run).
* Jetwork for Fig 4 and Fig 6 (not run).

## 8. Not shipped (location and size on the cluster where the analysis was run)
Raw and prepared data: DLPFC / seqFISH / MERFISH inputs and `benchmark_copy` data (149 MB data + 175 MB cache), per-scene exports `export/` 550 MB, `export_a5/` 73 MB, measured MERFISH `merfish_meas/{cache,export,prep,merfish_root}` ~270 MB.
Preparation: `prep/` 627 MB, `prep_nosmooth/` 564 MB, `prep_a5_smooth/` 494 MB, `prep_a5_nosmooth/` 401 MB, `prep_s18*/` 150 MB.
Fit outputs (about 29,000 gene fits per full set, `.tsv.gz`): `startrail_out/` 5.9 GB, `startrail_out_nosmooth/` 5.7 GB, `startrail_out_variant/` 0.5 GB, `startrail_out_a5_smooth/` 4.6 GB, `startrail_out_a5_nosmooth/` 4.4 GB, `startrail_out_s18_*` 1.7 GB,
`merfish_meas/out_{presmooth,nosmooth}_step/` 1.5 GB, Table S18 gradient files `s18_startrail/grads_*` 2 x 159 MB. The StarTrail package source is not included (version and commit above).
The Jetwork Table S18 edge files (the authors' `table_s18.py` run on DLPFC and seqFISH: `jetwork_s18/results/dlpfc/` 12 `edges_<section>.csv.gz` + metrics, about 15 MB; `jetwork_s18/results/seqfish/` 3 `edges_<embryo>.csv.gz` + metrics, about 10 MB) are not shipped; they sit next to the bundle on the cluster where the analysis was run.
The authors' repository, the Table S18 bundle and the supplement are inputs (`config.env`).
