## Supplementary Data S1: StarTrail and Jetwork code, settings and summary tables for "The juxtaposition index J maps where spatial expression domains meet, with a spectral test for every gene pair": readme_check.txt

AUROC    Gradient           README 0.613 got 0.613 OK
AUROC    + Pearson          README 0.714 got 0.714 OK
AUROC    + Lee's L          README 0.702 got 0.702 OK
AUROC    + Hotspot-derived  README 0.705 got 0.705 OK
AUROC    + Jetwork          README 0.729 got 0.729 OK
AP       Gradient           README 0.446 got 0.446 OK
AP       + Pearson          README 0.666 got 0.666 OK
AP       + Lee's L          README 0.643 got 0.643 OK
AP       + Hotspot-derived  README 0.645 got 0.645 OK
AP       + Jetwork          README 0.704 got 0.704 OK
Jaccard  Gradient           README 0.122 got 0.122 OK
Jaccard  + Pearson          README 0.249 got 0.249 OK
Jaccard  + Lee's L          README 0.236 got 0.236 OK
Jaccard  + Hotspot-derived  README 0.236 got 0.236 OK
Jaccard  + Jetwork          README 0.274 got 0.274 OK
README CHECK: ALL 15 MATCH
         Gradient  + Pearson  + Lee's L  + Hotspot-derived  + Jetwork  + StarTrail network  + startrail_edge  + startrail_l2  startrail_edge alone  startrail_l2 alone
AUROC       0.613      0.714      0.702              0.705      0.729                0.733             0.647           0.616                 0.617               0.573
AP          0.446      0.666      0.643              0.645      0.704                0.707             0.512           0.461                 0.484               0.424
Jaccard     0.122      0.249      0.236              0.236      0.274                0.274             0.161           0.132                 0.153               0.122
