## Supplementary Data S1: StarTrail and Jetwork code, settings and summary tables for "The juxtaposition index J maps where spatial expression domains meet, with a spectral test for every gene pair": check_5a.py

```
"""Fig 5A pipeline check on 3 MERFISH simulated scenes: (1) cell order, (2) g vs local slope, (3) identical edge-score code with local-slope gradients.
Inputs compared: frozen (startrail_out), step variant (startrail_out_variant), no pre-smoothing (startrail_out_nosmooth)."""
import os
import sys, re
from pathlib import Path
import numpy as np, pandas as pd
from scipy.spatial import cKDTree
from sklearn.metrics import average_precision_score, roc_curve
W = Path(os.environ["WORK"]); FS = W / "merfish_meas/fig5a_s12"
sys.path.insert(0, str(FS))
import heldout_benchmark as hb
from graph_j import spatial_graph, graph_operators, diffuse, edge_scores
SCEN = list(hb.SCENARIOS)
SCENES = ["F_Zhuang-ABCA-3.012_moderate_r0", "F_Zhuang-ABCA-4.002_moderate_r0", "F_Zhuang-ABCA-3.012_sparse_r0"]
CFG = {"frozen": W / "startrail_out", "variant": W / "startrail_out_variant", "nosmooth": W / "startrail_out_nosmooth"}
geo = pd.read_csv(hb.RESULTS / "geometry_coordinates.csv.gz")
K = 12

def local_slope(xs, y, nbr):
    """local-linear slope of y on (s1,s2) in each cell's k-NN neighbourhood (self included)."""
    X = xs[nbr] - xs[:, None, :]                     # n,k,2
    Y = y[nbr] - y[nbr].mean(1, keepdims=True)
    X = X - X.mean(1, keepdims=True)
    sxx = (X[..., 0] ** 2).sum(1); syy = (X[..., 1] ** 2).sum(1); sxy = (X[..., 0] * X[..., 1]).sum(1)
    bx = (X[..., 0] * Y).sum(1); by = (X[..., 1] * Y).sum(1)
    det = sxx * syy - sxy ** 2
    return (syy * bx - sxy * by) / det, (sxx * by - sxy * bx) / det

def ap_scores(joint_truth, full, mask, scs):
    fpr, rec, _ = roc_curve(joint_truth, full)
    named = [s[mask].mean() for s in scs]
    return average_precision_score(joint_truth, full), rec[fpr <= .01].max(), average_precision_score(np.r_[True, np.zeros(5, bool)], named)

def score(g1, g2, i, j, mask):
    out = {}
    for name in ("signed", "magnitude"):
        scs = []
        for k in range(6):
            a, b = 2 * k, 2 * k + 1
            v = -(g1[:, a] * g1[:, b] + g2[:, a] * g2[:, b]) if name == "signed" else 0.5 * (np.hypot(g1[:, a], g2[:, a]) + np.hypot(g1[:, b], g2[:, b]))
            scs.append(0.5 * (v[i] + v[j]))
        jt = np.concatenate((mask, np.zeros(len(i) * 5, bool)))
        out[name] = ap_scores(jt, np.concatenate(scs), mask, scs)
    return out

rows, corr, order = [], [], []
for sc in SCENES:
    sec, regime, rep = re.match(r"F_(.+)_(sparse|moderate)_r(\d+)$", sc).groups(); rep = int(rep)
    d = W / "export/merfish" / sc
    xy = pd.read_csv(d / "xy.csv").values; ed = pd.read_csv(d / "edges.csv"); genes = pd.read_csv(d / "genes.csv").gene.tolist()
    i, j, mask = ed.i.to_numpy(), ed.j.to_numpy(), ed.truth.to_numpy().astype(bool)
    xs = xy - xy.min(); xs = xs / xs.max()
    # (1a) exported coords vs manuscript geometry; edges vs spatial_graph(xy); truth vs regenerated scene
    g = geo[geo.section == sec][["x_mm", "y_mm"]].to_numpy()
    adj, i2, j2 = spatial_graph(g)
    m2, expr = hb.count_scenes(g, i2, j2, hb.COUNTS[regime], 202611220 + rep)
    order.append(dict(scene=sc, xy_equal_geometry=bool(np.allclose(xy, g)), edges_equal=bool(np.array_equal(i, i2) and np.array_equal(j, j2)),
                      truth_equal=bool(np.array_equal(mask, m2)), n=len(xy), n_edges=len(i)))
    nbr = cKDTree(xs).query(xs, k=K)[1]
    mean, walk, _ = graph_operators(adj)
    # reference: published edge scores on the manuscript's own input at diffusion 0 / 4 (signed_gradient), joint over the 6 scenarios
    for scale in (0, 4):
        scs = [edge_scores(diffuse(expr[s], walk, scale), mean, i2, j2)["signed_gradient"] for s in SCEN]
        jt = np.concatenate((m2, np.zeros(len(i2) * 5, bool)))
        rows.append(dict(scene=sc, input=f"published signed_gradient, scale {scale}", method="signed_gradient", **dict(zip(["ap", "recall1", "iface_ap"], ap_scores(jt, np.concatenate(scs), m2, scs)))))
    # (3b) input test: local slope (same estimator, same scoring code) on the manuscript's own input (oracle-exposure log1p, z-scored), diffused 0 / 4
    E = np.column_stack([expr[s_][:, c] for s_ in SCEN for c in (0, 1)])
    for st in (0, 4):
        Ed = diffuse(E, walk, st) if st else E
        D1, D2 = [], []
        for k in range(Ed.shape[1]):
            b1, b2 = local_slope(xs, Ed[:, k], nbr); sd = Ed[:, k].std(); D1.append(b1 / sd); D2.append(b2 / sd)
        D1, D2 = np.nan_to_num(np.column_stack(D1)), np.nan_to_num(np.column_stack(D2))
        for m, v in score(D1, D2, i, j, mask).items():
            rows.append(dict(scene=sc, input=f"manuscript input (oracle exposure), diffused {st}: local slope", method=m, ap=v[0], recall1=v[1], iface_ap=v[2]))
    # correlation of StarTrail's input (variant y) with the manuscript input diffused 4, per gene
    Yv = np.column_stack([pd.read_csv(CFG["variant"] / sc / f"{g_}.tsv.gz", sep="\t", usecols=["y"]).y.to_numpy() for g_ in genes])
    E4 = diffuse(E, walk, 4)
    for k, g_ in enumerate(genes):
        corr.append(dict(scene=sc, cfg="input_corr", gene=g_, pearson_g1=np.corrcoef(Yv[:, k], E4[:, k])[0, 1], pearson_g2=np.corrcoef(Yv[:, k], E[:, k])[0, 1], med_abs_g=np.nan, med_abs_slope=np.nan))
    for cfg, base in CFG.items():
        G1, G2, S1, S2, Y = [], [], [], [], []
        for gname in genes:
            t = pd.read_csv(base / sc / f"{gname}.tsv.gz", sep="\t", usecols=["s1", "s2", "y", "g1", "g2"])
            if gname == "S0x": order[-1][f"{cfg}_s_equal_xs"] = bool(np.allclose(t[["s1", "s2"]].values, xs, atol=1e-9))
            sd = t.y.std(); y = t.y.to_numpy()
            G1.append(t.g1.to_numpy() / sd); G2.append(t.g2.to_numpy() / sd); Y.append(y)
            b1, b2 = local_slope(xs, y, nbr); S1.append(b1 / sd); S2.append(b2 / sd)
        G1, G2, S1, S2, Y = (np.column_stack(a) for a in (G1, G2, S1, S2, Y))
        # (2) correlation per gene
        for k, gname in enumerate(genes):
            ok = np.isfinite(S1[:, k]) & np.isfinite(S2[:, k])
            corr.append(dict(scene=sc, cfg=cfg, gene=gname, pearson_g1=np.corrcoef(G1[ok, k], S1[ok, k])[0, 1], pearson_g2=np.corrcoef(G2[ok, k], S2[ok, k])[0, 1],
                             med_abs_g=np.median(np.hypot(G1[:, k], G2[:, k])), med_abs_slope=np.median(np.hypot(S1[ok, k], S2[ok, k]))))
        # (3) identical edge-score code, StarTrail gradients vs local-slope gradients
        S1 = np.nan_to_num(S1); S2 = np.nan_to_num(S2)
        for lab, (a, b) in {"StarTrail g": (G1, G2), "local slope": (S1, S2)}.items():
            for m, v in score(a, b, i, j, mask).items():
                rows.append(dict(scene=sc, input=f"{cfg}: {lab}", method=f"{m}", ap=v[0], recall1=v[1], iface_ap=v[2]))
        if cfg in ("variant", "nosmooth"):   # same local slope after extra graph diffusion of StarTrail's own input (smoothing-level test)
            for sc_steps in (1, 2, 4):
                Yd = diffuse(Y, walk, sc_steps); D1, D2 = [], []
                for k in range(Yd.shape[1]):
                    b1, b2 = local_slope(xs, Yd[:, k], nbr); sd = Yd[:, k].std(); D1.append(b1 / sd); D2.append(b2 / sd)
                D1, D2 = np.nan_to_num(np.column_stack(D1)), np.nan_to_num(np.column_stack(D2))
                for m, v in score(D1, D2, i, j, mask).items():
                    rows.append(dict(scene=sc, input=f"{cfg}: local slope after +{sc_steps} diffusion steps", method=m, ap=v[0], recall1=v[1], iface_ap=v[2]))
        # published signed_gradient on StarTrail's own input y (no extra smoothing; scale 0)
        scs = [edge_scores(Y[:, [2 * k, 2 * k + 1]], mean, i, j)["signed_gradient"] for k in range(6)]
        jt = np.concatenate((mask, np.zeros(len(i) * 5, bool)))
        rows.append(dict(scene=sc, input=f"{cfg}: published signed_gradient on StarTrail input y", method="signed_gradient", **dict(zip(["ap", "recall1", "iface_ap"], ap_scores(jt, np.concatenate(scs), mask, scs)))))
    print("done", sc, flush=True)
o = W / "diagnostics/fig5a_check"
pd.DataFrame(order).to_csv(o / "1_cell_order.csv", index=False); pd.DataFrame(corr).to_csv(o / "2_gradient_vs_local_slope.csv", index=False); pd.DataFrame(rows).to_csv(o / "3_edge_scores.csv", index=False)
print(pd.DataFrame(order).T.to_string())
c = pd.DataFrame(corr).groupby("cfg")[["pearson_g1", "pearson_g2", "med_abs_g", "med_abs_slope"]].median(); print(c.to_string())
r = pd.DataFrame(rows); print(r.groupby(["input", "method"])[["ap", "recall1", "iface_ap"]].mean().round(4).to_string())
```
