## Supplementary Data S1: StarTrail and Jetwork code, settings and summary tables for "The juxtaposition index J maps where spatial expression domains meet, with a spectral test for every gene pair": check_5a_input.py

```
"""Which part of StarTrail's input loses the Fig 5A signal? Rebuild the input from exported counts and score local slopes (same estimator/scoring as check_5a.py)."""
import os
import sys, re, gzip
from pathlib import Path
import numpy as np, pandas as pd
from scipy import io as sio, sparse
from scipy.spatial import cKDTree
sys.argv = ["x"]; W = Path(os.environ["WORK"])
sys.path.insert(0, str(W / "diagnostics/fig5a_check")); sys.path.insert(0, str(W / "merfish_meas/fig5a_s12"))
import importlib.util
src = open(W / "diagnostics/fig5a_check/check_5a.py").read().split("rows, corr, order = [], [], []")[0]   # reuse helpers only
exec(src)
res = []
for sc in SCENES:
    sec, regime, rep = re.match(r"F_(.+)_(sparse|moderate)_r(\d+)$", sc).groups(); rep = int(rep)
    d = W / "export/merfish" / sc
    xy = pd.read_csv(d / "xy.csv").values; ed = pd.read_csv(d / "edges.csv"); i, j, mask = ed.i.to_numpy(), ed.j.to_numpy(), ed.truth.to_numpy().astype(bool)
    xs = xy - xy.min(); xs = xs / xs.max(); nbr = cKDTree(xs).query(xs, k=K)[1]
    cnt = sio.mmread(gzip.open(d / "counts.mtx.gz")).tocsr().toarray().astype(float)   # genes x cells
    r = float(pd.read_csv(d / "scene_meta.csv").radius[0])
    nb = cKDTree(xy).query_ball_point(xy, r)
    Wm = sparse.lil_matrix((len(xy), len(xy)))
    for a, lst in enumerate(nb): Wm[a, lst] = 1.0 / len(lst)
    Wm = Wm.tocsr()
    sm = (Wm @ cnt.T).T                                      # genes x cells, pre-smoothed counts
    z = lambda M: (M - M.mean(1, keepdims=True)) / M.std(1, keepdims=True)
    lib = sm.sum(0); Ylib = z(np.log1p(1e4 * sm / lib))      # StarTrail fallback (library over the 12 genes)
    Ynol = z(np.log1p(sm))                                   # no library normalisation
    Ylib_raw = z(np.log1p(1e4 * cnt / cnt.sum(0)))           # no smoothing, library normalised
    g = geo[geo.section == sec][["x_mm", "y_mm"]].to_numpy(); adj, i2, j2 = spatial_graph(g)
    _, expr = hb.count_scenes(g, i2, j2, hb.COUNTS[regime], 202611220 + rep)
    E = np.column_stack([expr[s_][:, c] for s_ in SCEN for c in (0, 1)]).T
    Esm = z((Wm @ E.T).T)                                    # oracle-exposure input, same one-shot pre-smoothing
    mean, walk, _ = graph_operators(adj)
    yv = np.column_stack([pd.read_csv(CFG["variant"] / sc / f"{g_}.tsv.gz", sep="\t", usecols=["y"]).y for g_ in pd.read_csv(d / "genes.csv").gene])
    res.append(dict(scene=sc, check="corr(rebuilt Ylib, StarTrail variant y), min over genes", value=min(np.corrcoef(Ylib[k], yv[:, k])[0, 1] for k in range(12))))
    for lab, Y in {"smoothed counts, library-normalised (StarTrail fallback)": Ylib, "smoothed counts, NO library normalisation": Ynol,
                   "unsmoothed counts, library-normalised": Ylib_raw, "oracle-exposure input, same pre-smoothing": Esm}.items():
        for st in (0, 4):
            Yd = diffuse(Y.T, walk, st) if st else Y.T
            D1, D2 = [], []
            for k in range(12):
                b1, b2 = local_slope(xs, Yd[:, k], nbr); sd = Yd[:, k].std(); D1.append(b1 / sd); D2.append(b2 / sd)
            D1, D2 = np.nan_to_num(np.column_stack(D1)), np.nan_to_num(np.column_stack(D2))
            res.append(dict(scene=sc, check=f"{lab}; +{st} diffusion", value=score(D1, D2, i, j, mask)["signed"][0]))
R = pd.DataFrame(res); R.to_csv(W / "diagnostics/fig5a_check/4_input_test.csv", index=False)
print(R.groupby("check").value.mean().round(4).to_string())
```
