## Supplementary Data S1: StarTrail and Jetwork code, settings and summary tables for "The juxtaposition index J maps where spatial expression domains meet, with a spectral test for every gene pair": figure_map.md

# Figure map

Paths used:
- J_ROOT = $J_ROOT (authors' J repository; config.env)
- WORK   = $WORK (config.env)
- EXTRA  = WORK/extra
- PILOT  = $PILOT_DIR (pilot repository, not shipped)
- BM     = J_ROOT/analysis/benchmark ; code in BM/benchmarks/v3 ; published tables in BM/results/v3
- Reproduction runs use a copy of BM at WORK/repro/benchmark_copy (J_ROOT untouched). Python env: WORK/env_py.sh.

Protocol hash check: sha256(PROTOCOL_v3_amendment.md) = e849d9ec...ae282 = results/v3/protocol_v3_amendment.sha256 (match).
Seeds: SEED = 20261122 (bench_dlpfc, bench_seqfish). B2 stream: default_rng([SEED, section]). M2 stream: default_rng([SEED, section, 7]).

| Figure | Function / script | Seeds | Published file(s) | Status |
|---|---|---|---|---|
| Fig 4, Table S13 (simulated markers, pair ranking) | `bench_gold_accuracy.b2()` (12 sections x beta 0.5/1/2 x 5 reps, 10 markers/layer, mean count 2) | `[SEED, section]` | `results/v3/gold_b2_semisynthetic.csv` (+ v2 `dlpfc_b2_semisynthetic.csv` read by `figure4_*.py`, **not in zip**) | mapped; reproducible |
| Fig 4 observed-tissue panels / Fig 8 (anatomical proximity, DLPFC) | `bench_gold_accuracy.b1()` (K = 5/10/20, leave-one-donor-out markers) | none (deterministic) | `gold_b1_auroc.csv`, `gold_b1_pairs_K10.csv.gz` (pairs file **not in zip**) | mapped; reproducible |
| Fig 8 / Fig 4 (seqFISH) | `bench_gold_accuracy.c_seqfish()` (C1 contact-z, C2 contact-rate) | `default_rng(SEED)` | `gold_c1_seqfish_contactz.csv`, `gold_c2_seqfish_contactrate*.csv`, `external_parallel/seqfish_global_benchmark.csv` | mapped; **seqFISH data not downloadable by `download_data.py`** |
| Fig 5A (MERFISH known-truth local maps) | `EXTRA/heldout_benchmark.py` `count_scenes()` + `evaluate()`; geometries 3, 4 (middle section each), 6 scenarios, counts 1 / 4, 16 reps, seed `202611220 + rep` | `202611220 + rep` | `external_parallel/local_summary.csv`, `local_replicates.csv`, `merfish_edge_iou.csv` | mapped; **script imports `graph_j`, `download_data` (heldout variant), `heldout_figures`, none provided** |
| Fig 5B (simulated exclusive markers, IoU) | `bench_jaccard.m2_semisynthetic()` (12 sections x beta 1/2/3 x 2 reps, 3 markers/layer) | `[SEED, section, 7]` | `jaccard_m2_semisynthetic.csv.gz` (**not in zip**; fetched from GitHub to WORK/repro/github_large) | mapped; reproducible |
| Fig 5C (measured boundaries) | `bench_jaccard.m1_dlpfc()`, `m1_seqfish()`; `external_parallel/seqfish_edge_iou.csv` | seqFISH: `default_rng(SEED)` for contact z | `jaccard_m1_interfaces.csv.gz` (**not in zip**; fetched), `jaccard_m1_summary.csv` | DLPFC part reproducible; seqFISH blocked on data |
| Fig 6 (top-1% overlap, serial-section reproducibility) | `bench_jaccard.m3_m4()` with `donor_panels(top=300)` | none | `jaccard_m3_reproducibility.csv`, `jaccard_m4_redundancy.csv` | mapped; reproducible |
| Fig 7 (compute) | `bench_gold_speed.py` (4,000 genes, 151673, 3,611 spots, 1 BLAS thread) | none | `gold_speed.csv`, `speed_v3.csv` | mapped; timing, compare order of magnitude only |
| Fig 9 (touching vs same-domain markers) | **`J_ROOT/analysis/code/rgb/figure9_2026-11-22_175222_EST.py`** reads `revisions/v5_2026-11-22_104348_EST/results/B1_<section>_pairs_*.csv.gz` and `C1_<embryo>_pairs_*.csv.gz`; its output source table is `boundary_J1_touching_vs_same_..._source.csv`. | n/a | `B1_*`, `C1_*` pair files (all present) | **AMBIGUOUS, see below** |

## Open issues
1. **Fig 9 generator is missing.** `figure9_*.py` only draws from the pair files. The code that made the pair files
   (`revisions/v5_2026-11-22_104348_EST/code/`, e.g. `allen_transfer.py`) is not in the zip (only `results/` is). The pair
   files do contain the gene pairs, layer labels and every existing method's score, so StarTrail can be scored on exactly
   those pairs, but the scenes cannot be regenerated with the manuscript code.
   Fig 9 B1 pair sets (gene_x, gene_y, layer_distance, pair_class) are DLPFC observed data; C1 are seqFISH.
2. **seqFISH data** (`data/seqfish/seqfish_z2_meta.csv.gz`, `seqfish_z2_exprs.mtx.gz`, `seqfish_genes.txt`, Lohoff et al. 2022) are
   not fetched by `download_data.py`; source/URL not recorded in the repo.
3. **Fig 5A helper modules** missing (`graph_j.py`, heldout `download_data.py`, `heldout_figures.py`).
4. Large published tables left out of the zip; two were fetched from GitHub for comparison only
   (`jaccard_m2_semisynthetic.csv.gz`, `jaccard_m1_interfaces.csv.gz`); `gold_b1_pairs_K10.csv.gz` etc. not needed.

## Update after the supplement (startrail_supplement.zip, extracted to $SUPPLEMENT)
- **seqFISH data**: copied into repro/benchmark_copy/data/seqfish/ (Lohoff 2022, 3 files). Fig 5C seqFISH, Fig 8 C1/C2 now reproduced (C1/C2 tables exact).
- **Fig 9**: generator is `fig9_code/v5_code/benchmark_region_2026-11-22_104504_EST.py` (writes B1_/C1_/C2_ pair files and
  metrics_by_unit; inputs `dlpfc_b1_pairs_K10.csv.gz`, `gold_b1_pairs_K10.csv.gz` (fetched from GitHub), `seqfish_c_pairs.csv.gz`)
  and `touching_vs_same_*.py` / `figure9_*.py` (analysis + plot). Its C2 branch imports `run_seqfish_benchmark`, which is in no archive;
  C2 was skipped (Fig 9 uses only B1 and C1). The two `figure9_*.py` files (142751 = v12, 175222 = v13) differ only in the colour
  palette; the numbers are identical, and the 175222 file is byte-identical to the one in J_ROOT/analysis/code/rgb. The v16 PDF is not
  on the cluster, so "matches v16" is established by code identity with the J_ROOT figure script, not by comparing printed values.
  Regenerated B1/C1 pair files match the archive to <=4e-13 and metrics_by_unit matches exactly (1305 rows).
- **Fig 5A**: `fig5a_extras/heldout_benchmark.py` is byte-identical to EXTRA's; `geometry_coordinates.csv.gz` identical. Run without
  --prepare in a private copy (repro/fig5a_run), figure writer stubbed. NOTE: the published numbers the manuscript reads for Fig 5A
  are `external_parallel/local_replicates.csv` (includes LIANA+/SpatialDM, run elsewhere with official packages); `heldout_replicates.csv`
  holds only the J-family/graph methods, so only those are reproducible here.
