## Supplementary Data S1: StarTrail and Jetwork code, settings and summary tables for "The juxtaposition index J maps where spatial expression domains meet, with a spectral test for every gene pair": env_py.sh

```
# Python stack for the manuscript benchmark code (source this; do not pipe module load)
module load GCCcore/12.3.0 Python/3.11.3-GCCcore-12.3.0 SciPy-bundle/2023.07-gfbf-2023a h5py/3.9.0-foss-2023a scikit-learn/1.3.1-gfbf-2023a
```
