## Supplementary Data S1: StarTrail and Jetwork code, settings and summary tables for "The juxtaposition index J maps where spatial expression domains meet, with a spectral test for every gene pair": aggregate_meas.py

```
"""Merge the two measured-MERFISH configurations with the published reference rows -> merfish_meas/startrail_meas_summary.csv (+ _s12/_s14 detail)."""
import os
from pathlib import Path
import pandas as pd
MM = Path(os.environ["WORK"]) / "merfish_meas"
cfgs = ["presmooth", "nosmooth"]
# S12: per-animal primary medians (cross-compartment pairs), StarTrail rows + published rows of the same table
s12 = pd.concat([pd.read_csv(MM / f"results_{c}_step/s12_primary_summary.csv") for c in cfgs], ignore_index=True)
pub = pd.read_csv(MM / "fig5a_s12/results/single_cell/atlas_primary_summary.csv").assign(config="published")
pub["animal"] = pub["animal"].astype(str)
s12["animal"] = s12["animal"].astype(str)
s12o = pd.concat([s12, pub], ignore_index=True); s12o.to_csv(MM / "startrail_meas_summary_s12.csv", index=False)
# S14: mean over the 4 sections per task
s14 = pd.concat([pd.read_csv(MM / f"results_{c}_step/s14_metrics.csv") for c in cfgs], ignore_index=True)
ref = pd.read_csv(MM / "s14_transfer/merfish_metrics.csv").assign(config="published")
allm = pd.concat([s14, ref[ref.method.isin(["Boundary J4", "Regional J", "Hotspot Z", "Boundary J1", "Pearson", "Frozen DLPFC J4 + regional J"])]], ignore_index=True)
allm.to_csv(MM / "startrail_meas_summary_s14_sections.csv", index=False)
agg = allm.groupby(["config", "task", "method"])[["auroc", "ap", "jaccard_20"]].mean().reset_index()
agg.to_csv(MM / "startrail_meas_summary_s14.csv", index=False)
print("S12 (median over cross-compartment pairs, per animal)\n", s12o[s12o.method.str.contains("StarTrail|Boundary J|j_reg|Hotspot|edge_length", case=False)].to_string())
print("\nS14 (mean over 4 sections)\n", agg.to_string())

# ---- S12 on exactly the two Methods contrasts (Slc17a7-Mog, Syt6-Mog): animal-level medians over 3 sections x 2 contrasts.
# Existing methods: per-edge rows of atlas_edge_benchmark.csv (the file holds only these 3 panel genes, so the published primary already is this pair set).
CONTR = {("Slc17a7", "Mog"), ("Syt6", "Mog")}
eb = pd.read_csv(MM / "fig5a_s12/results/single_cell/atlas_edge_benchmark.csv")
eb = eb[[(a, b) in CONTR for a, b in zip(eb.gene_x, eb.gene_y)]]
assert eb.groupby(["animal", "steps", "method"]).size().eq(6).all()          # 3 sections x 2 contrasts
cols = ["boundary_ap", "boundary_auroc", "full_boundary_ap", "celltype_ap", "celltype_auroc"]
ex = eb.groupby(["steps", "animal", "method"])[cols].median().reset_index()
ex["config"] = "existing method"; ex["animal"] = ex["animal"].astype(str)
chk = ex[ex.steps == 4].merge(pub, on=["animal", "method"], suffixes=("", "_pub"))
print("check vs atlas_primary_summary (scale 4): max |diff| boundary_ap =", (chk.boundary_ap - chk.boundary_ap_pub).abs().max())
st = pd.concat([pd.read_csv(MM / f"results_{c}_step/s12_edge_rows.csv") for c in cfgs], ignore_index=True)
st = st[[(a, b) in CONTR for a, b in zip(st.gene_x, st.gene_y)]]
sst = st.groupby(["config", "animal", "method"])[cols].median().reset_index(); sst["animal"] = sst["animal"].astype(str); sst["steps"] = pd.NA
cmp_ = pd.concat([ex, sst], ignore_index=True).rename(columns={"steps": "diffusion_steps"})
cmp_.to_csv(MM / "startrail_meas_s12_same_pairs.csv", index=False)
print("\nS12 on Slc17a7-Mog + Syt6-Mog, median over 3 sections x 2 contrasts (existing methods at scale 4, StarTrail has no scale)")
v = cmp_[(cmp_.diffusion_steps.isna()) | (cmp_.diffusion_steps == 4)]
for a, g in v.groupby("animal"): print("animal", a); print(g.sort_values("boundary_ap", ascending=False)[["config", "method"] + cols].round(4).to_string(index=False))
```
