## Supplementary Data S1: StarTrail and Jetwork code, settings and summary tables for "The juxtaposition index J maps where spatial expression domains meet, with a spectral test for every gene pair": aggregate_meas.sbatch

```
#!/bin/bash
#SBATCH --job-name=st_aggm
#SBATCH --partition=batch
#SBATCH --ntasks=1
#SBATCH --cpus-per-task=1
#SBATCH --mem=8G
#SBATCH --time=00:30:00
#SBATCH --output=logs/aggrmeas_%j.out
W="${WORK:?source config.env first}"
source $W/env_py.sh
export PYTHONDONTWRITEBYTECODE=1
python3.11 $W/merfish_meas/aggregate_meas.py
```
