## Supplementary Data S1: StarTrail and Jetwork code, settings and summary tables for "The juxtaposition index J maps where spatial expression domains meet, with a spectral test for every gene pair": export_merfish_meas.py

```
"""Export measured-MERFISH scenes for StarTrail (added scope item).  Modes: s12 | s14.
S12 (Table S12): ABCA-1/2, the 3 'selected' sections per animal (atlas_section_inventory.csv); genes Slc17a7, Syt6, Mog.
S14 (Table S14): sections ABCA-1.096, 1.093, 2.030, 2.045; markers from the other animal (allen_transfer.markers).
Raw counts of the full 1,122-gene panel are exported per section (SCTransform needs the full panel); requested genes are the ones fitted."""
import os
import gzip, sys
from pathlib import Path
import numpy as np, pandas as pd
from scipy import sparse, io as sio
from scipy.spatial import cKDTree
import h5py
mode = sys.argv[1]
W = Path(os.environ["WORK"]); MM = W / "merfish_meas"; EXP = W / "export" / "merfish_meas"
DATA = Path(os.environ["MERFISH_DATA"])
S = Path(os.environ["SUPPLEMENT"])
inv = pd.read_csv(S / "fig5a_extras/results/single_cell/atlas_section_inventory.csv")


def median_nn(xy):
    d, _ = cKDTree(xy).query(xy, k=2); return float(np.median(d[:, 1]))


def write_scene(d, counts_gs, gene_ids, xy, requested, meta, extras):
    d.mkdir(parents=True, exist_ok=True)
    tmp = d / "counts.mtx"; sio.mmwrite(str(tmp), sparse.coo_matrix(counts_gs), field="integer")
    with open(tmp, "rb") as f, gzip.open(d / "counts.mtx.gz", "wb", compresslevel=3) as g: g.write(f.read())
    tmp.unlink()
    (d / "gene_ids.txt").write_text("\n".join(gene_ids) + "\n"); (d / "genes_requested.txt").write_text("\n".join(requested) + "\n")
    pd.DataFrame(xy, columns=["x", "y"]).to_csv(d / "xy.csv", index=False); pd.DataFrame([meta]).to_csv(d / "scene_meta.csv", index=False)
    for k, v in extras.items(): v.to_csv(d / k, index=False)


def scene_meta(name, xy, n_genes):
    return dict(scene=name, dataset="MERFISH_meas", radius=3.65 * median_nn(xy), radius_rule="3.65 x median nearest-neighbour distance",
                median_nn=median_nn(xy), n_obs=len(xy), units="mm")


if mode == "s12":
    sys.path.insert(0, str(MM / "fig5a_s12"))
    import single_cell_benchmark as sc
    from graph_j import spatial_graph
    rows = []
    for animal in (1, 2):
        meta = sc.read_atlas_metadata(animal)
        selected = inv[(inv.animal == animal) & inv.selected].section.tolist()
        with h5py.File(DATA / f"ABCA{animal}-raw.h5ad", "r") as h5:
            cells = pd.Index(sc.index_values(h5["obs"])); var = h5["var"]
            key = next((n for n in ("gene_symbol", "gene_name") if n in var), var.attrs["_index"])
            genes = pd.Index(var[key].asstr()[:])
            for section in selected:
                sub = meta[meta.brain_section_label == section].copy(); sub["row"] = cells.get_indexer(sub.cell_label)
                assert (sub.row >= 0).all(); sub = sub.sort_values("row")
                counts = sc.expression_rows(h5, sub.row.to_numpy())
                ok = counts.sum(axis=1) > 0; counts, sub = counts[ok], sub[ok]
                xy = sub[["x", "y"]].to_numpy(); layer = sc.compartment(sub)
                _, i, j = spatial_graph(xy)
                iface, near = sc.reference_edges(xy, i, j, layer)
                req = [g for g in ("Slc17a7", "Syt6", "Mog")]
                assert all(g in genes for g in req)
                ids = [f"g{k}" for k in range(len(genes))]
                rid = [f"g{genes.get_loc(g)}" for g in req]
                name = f"X12_{section}"
                write_scene(EXP / name, sparse.csr_matrix(counts.T.astype(np.int64)), ids, xy, rid, scene_meta(name, xy, len(genes)),
                            {"genes_used.csv": pd.DataFrame(dict(gene_id=rid, symbol=req)),
                             "edges.csv": pd.DataFrame(dict(i=i, j=j, boundary=iface, near=near, eligible=iface | near))})
                rows.append(dict(scene=name, animal=animal, n_cells=len(xy), n_genes=len(genes), n_edges=len(i), n_boundary=int(iface.sum()), n_near=int(near.sum()), n_requested=3))
                print(rows[-1], flush=True)
    pd.DataFrame(rows).to_csv(EXP / "s12_summary.csv", index=False)

else:
    sys.path[:0] = [str(MM / "merfish_root"), str(MM / "merfish_root/packages/python_v0.3/src")]
    import juxtaposed as jx
    from allen_transfer import expression_rows, index_values, markers
    regs_tab = pd.read_csv(DATA / "regions.csv", usecols=["parcellation_index", "structure"])
    sections = inv.loc[~inv.selected].groupby("animal", sort=False).head(2)
    assert sorted(sections.section) == ["Zhuang-ABCA-1.093", "Zhuang-ABCA-1.096", "Zhuang-ABCA-2.030", "Zhuang-ABCA-2.045"], list(sections.section)
    cache = MM / "cache"; rows = []
    raw = {}
    for animal, grp in sections.groupby("animal"):
        cells = pd.concat([v[v.brain_section_label.isin(grp.section)] for v in pd.read_csv(DATA / f"ABCA{animal}-cells.csv", usecols=["cell_label", "brain_section_label", "x", "y"], dtype={"cell_label": str}, chunksize=100000)], ignore_index=True)
        ccf = pd.concat([v[v.cell_label.isin(set(cells.cell_label))] for v in pd.read_csv(DATA / f"ABCA{animal}-ccf.csv", usecols=["cell_label", "parcellation_index"], dtype={"cell_label": str}, chunksize=100000)], ignore_index=True)
        cells = cells.merge(ccf, on="cell_label", validate="one_to_one").merge(regs_tab, on="parcellation_index", how="left", validate="many_to_one")
        with h5py.File(DATA / f"ABCA{animal}-raw.h5ad", "r") as h5:
            index = pd.Index(index_values(h5["obs"])); var = h5["var"]; key = next((k for k in ("gene_symbol", "gene_name") if k in var), var.attrs["_index"])
            genes = np.asarray(var[key].asstr()[:], dtype=str)
            for name in grp.section:
                tab = cells[cells.brain_section_label.eq(name)].copy(); tab["index"] = index.get_indexer(tab.cell_label); tab = tab.sort_values("index")
                counts = expression_rows(h5, tab["index"].to_numpy()); tot = counts.sum(axis=1, dtype=float); keep = tot > 0
                raw[name] = dict(counts=counts[keep], xy=tab[["x", "y"]].to_numpy()[keep], genes=genes, animal=animal)
                with np.load(cache / (name + ".npz")) as z:   # built by allen_transfer.py (reproduction job)
                    assert np.array_equal(z["genes"], genes) and np.allclose(z["xy"], raw[name]["xy"])
                    x = np.log1p(raw[name]["counts"].astype(np.float32) * (1000 / tot[keep, None]).astype(np.float32))
                    assert np.array_equal(x, z["x"]), "exported counts do not reproduce the cached normalised matrix"
                    raw[name]["x"], raw[name]["region"] = z["x"], z["region"]
    for animal in (1, 2):
        train = [n for n in raw if raw[n]["animal"] != animal]
        mk = markers(np.concatenate([raw[n]["x"] for n in train]), np.concatenate([raw[n]["region"] for n in train]))
        for name in [n for n in raw if raw[n]["animal"] == animal]:
            r = raw[name]; genes = r["genes"]; lab = r["region"]
            regs, freq = np.unique(lab, return_counts=True)
            regs = [g for g, n in zip(regs, freq) if n >= 100 and g in mk and len(mk[g])]
            idx = np.concatenate([mk[g] for g in regs]); target = np.repeat(regs, [len(mk[g]) for g in regs])
            graph = jx.spatial_graph(r["xy"], neighbors=6); tr = sparse.triu(graph, k=1).tocoo()
            region = pd.Index(regs).get_indexer(lab); valid = (region[tr.row] >= 0) & (region[tr.col] >= 0)
            ct = np.zeros((len(regs), len(regs)), int); np.add.at(ct, (region[tr.row[valid]], region[tr.col[valid]]), 1); ct = ct + ct.T
            i, j = np.triu_indices(len(idx), 1); s = pd.Index(regs).get_indexer(target)
            crossing = ct[s[i], s[j]]; same = s[i] == s[j]; keep = same | (crossing == 0) | (crossing >= 10)
            i, j, crossing, same = i[keep], j[keep], crossing[keep], same[keep]
            category = np.where(same, "Same", np.where(crossing >= 10, "Touch", "Distant"))
            ids = [f"g{k}" for k in range(len(genes))]; rid = [f"g{k}" for k in idx]
            pairs = pd.DataFrame(dict(section=name, gene_x=genes[idx[i]], gene_y=genes[idx[j]], id_x=[f"g{k}" for k in idx[i]], id_y=[f"g{k}" for k in idx[j]],
                                      structure_x=target[i], structure_y=target[j], cross_edges=crossing, category=category))
            sc_name = f"X14_{name}"
            write_scene(EXP / sc_name, sparse.csr_matrix(r["counts"].T.astype(np.int64)), ids, r["xy"], rid, scene_meta(sc_name, r["xy"], len(genes)),
                        {"genes_used.csv": pd.DataFrame(dict(gene_id=rid, symbol=genes[idx], structure=target)), "pairs.csv": pairs})
            rows.append(dict(scene=sc_name, animal=animal, n_cells=len(r["xy"]), n_genes=len(genes), n_regions=len(regs), n_requested=len(rid),
                             n_pairs=len(pairs), n_touch=int((category == "Touch").sum()), n_distant=int((category == "Distant").sum()), n_same=int((category == "Same").sum())))
            print(rows[-1], flush=True)
    pd.DataFrame(rows).to_csv(EXP / "s14_summary.csv", index=False)
```
