## Supplementary Data S1: StarTrail and Jetwork code, settings and summary tables for "The juxtaposition index J maps where spatial expression domains meet, with a spectral test for every gene pair": export_merfish_meas.sbatch

```
#!/bin/bash
#SBATCH --job-name=st_mexp
#SBATCH --partition=batch
#SBATCH --ntasks=1
#SBATCH --cpus-per-task=1
#SBATCH --mem=64G
#SBATCH --time=03:00:00
#SBATCH --output=logs/mexp_%j.out
W="${WORK:?source config.env first}"
source $W/env_py.sh
export OMP_NUM_THREADS=1 PYTHONDONTWRITEBYTECODE=1
python3.11 -I -c "import sys" 2>/dev/null
cd $W/merfish_meas && python3.11 export_merfish_meas_scenes.py
```
