## Supplementary Data S1: StarTrail and Jetwork code, settings and summary tables for "The juxtaposition index J maps where spatial expression domains meet, with a spectral test for every gene pair": export_merfish_meas_scenes.py

```
"""Export measured-MERFISH scenes for StarTrail (S12: 6 sections x Slc17a7/Syt6/Mog; S14: 4 sections x transfer marker panels).
Raw counts of all 1,122 genes, cells with positive depth only (same filter as the manuscript code). Writes merfish_meas/export/<scene>/."""
import os
import sys, gzip
from pathlib import Path
import numpy as np, pandas as pd
from scipy import sparse, io as sio
from scipy.spatial import cKDTree
import h5py
MM = Path(os.environ["WORK"]) / "merfish_meas"
sys.path.insert(0, str(MM / "merfish_root"))
from allen_transfer import expression_rows, index_values
DATA = MM / "fig5a_s12/data/single_cell"; OUT = MM / "export"
S12 = {1: ["Zhuang-ABCA-1.050", "Zhuang-ABCA-1.090", "Zhuang-ABCA-1.044"], 2: ["Zhuang-ABCA-2.020", "Zhuang-ABCA-2.021", "Zhuang-ABCA-2.044"]}
S14 = {1: ["Zhuang-ABCA-1.093", "Zhuang-ABCA-1.096"], 2: ["Zhuang-ABCA-2.030", "Zhuang-ABCA-2.045"]}
S12G = ["Slc17a7", "Syt6", "Mog"]
pairs = pd.read_csv(MM / "s14_published/v5_results/allen_transfer_pairs.csv.gz", usecols=["section", "gene_x", "gene_y"])
s14genes = {s: sorted(set(g.gene_x) | set(g.gene_y)) for s, g in pairs.groupby("section")}
def median_nn(xy):
    d, _ = cKDTree(xy).query(xy, k=2); return float(np.median(d[:, 1]))
summ = []
for animal in (1, 2):
    want = {s: ("S12", S12G) for s in S12[animal]} | {s: ("S14", s14genes[s]) for s in S14[animal]}
    cells = pd.read_csv(DATA / f"ABCA{animal}-cells.csv", dtype={"cell_label": str}, low_memory=False)
    cells = cells[cells.brain_section_label.isin(want)]
    ccf = pd.concat([c[c.cell_label.isin(set(cells.cell_label))] for c in pd.read_csv(DATA / f"ABCA{animal}-ccf.csv", usecols=["cell_label", "parcellation_index"], dtype={"cell_label": str}, chunksize=200000)])
    regs = pd.read_csv(DATA / "regions.csv", usecols=["parcellation_index", "structure"])
    cells = cells.merge(ccf, on="cell_label", validate="one_to_one").merge(regs, on="parcellation_index", how="left", validate="many_to_one")
    with h5py.File(DATA / f"ABCA{animal}-raw.h5ad", "r") as h5:
        index = pd.Index(index_values(h5["obs"])); var = h5["var"]
        key = next((k for k in ("gene_symbol", "gene_name") if k in var), var.attrs["_index"])
        genes = np.asarray(var[key].asstr()[:], dtype=str); assert pd.Index(genes).is_unique
        ids = [g.replace("_", "-") for g in genes]; assert len(set(ids)) == len(ids)
        for sec, (task, req) in want.items():
            tab = cells[cells.brain_section_label == sec].copy()
            tab["row"] = index.get_indexer(tab.cell_label); assert (tab.row >= 0).all()
            tab = tab.sort_values("row")
            cnt = expression_rows(h5, tab.row.to_numpy())
            assert np.allclose(cnt, np.round(cnt)), "non-integer counts"
            keep = cnt.sum(axis=1) > 0
            cnt = np.round(cnt[keep]).astype(np.int64); tab = tab[keep.tolist() if hasattr(keep, 'tolist') else keep]
            miss = [g for g in req if g not in set(genes)]; assert not miss, miss
            xy = tab[["x", "y"]].to_numpy(); r = 3.65 * median_nn(xy)
            d = OUT / f"{task}_{sec}"; d.mkdir(parents=True, exist_ok=True)
            m = sparse.coo_matrix(cnt.T)
            sio.mmwrite(str(d / "counts.mtx"), m, field="integer")
            with open(d / "counts.mtx", "rb") as f, gzip.open(d / "counts.mtx.gz", "wb", compresslevel=3) as g: g.write(f.read())
            (d / "counts.mtx").unlink()
            (d / "gene_ids.txt").write_text("\n".join(ids) + "\n")
            (d / "genes_requested.txt").write_text("\n".join(g.replace("_", "-") for g in req) + "\n")
            pd.DataFrame(xy, columns=["x", "y"]).to_csv(d / "xy.csv", index=False)
            sc = f"{task}_{sec}"
            pd.DataFrame([dict(scene=sc, dataset="MERFISH_meas", radius=r, radius_rule="3.65 x median nearest-neighbour distance",
                               median_nn=median_nn(xy), n_obs=len(xy), units="mm")]).to_csv(d / "scene_meta.csv", index=False)
            tab.drop(columns=["row"]).to_csv(d / "spots.csv", index=False)
            summ.append(dict(scene=sc, task=task, n_cells=len(xy), n_genes_total=len(genes), n_requested=len(req), radius=r))
            print(summ[-1], flush=True)
pd.DataFrame(summ).to_csv(MM / "export_summary.csv", index=False)
jobs = []
for s in summ:
    for g in (OUT / s["scene"] / "genes_requested.txt").read_text().split():
        jobs.append(dict(dataset="MERFISH_meas", scene=s["scene"], gene_id=g, n_obs=s["n_cells"]))
pd.DataFrame(jobs).to_csv(MM / "jobs_meas.csv", index=False); print(len(jobs), "fits")
```
