## Supplementary Data S1: StarTrail and Jetwork code, settings and summary tables for "The juxtaposition index J maps where spatial expression domains meet, with a spectral test for every gene pair": fit_meas_timing.sbatch

```
#!/bin/bash
#SBATCH --job-name=st_mtime
#SBATCH --partition=batch
#SBATCH --ntasks=1
#SBATCH --cpus-per-task=1
#SBATCH --mem=24G
#SBATCH --time=08:00:00
#SBATCH --output=logs/mtime_%j.out
W="${WORK:?source config.env first}"
MM=$W/merfish_meas
module load R/4.4.2-gfbf-2024a
export OMP_NUM_THREADS=1 OPENBLAS_NUM_THREADS=1 MKL_NUM_THREADS=1
Rscript $W/startrail_run/run_startrail.R fit x $MM/prep $MM/timing_out $MM/jobs_meas_timing.csv 0 1
```
