## Supplementary Data S1: StarTrail and Jetwork code, settings and summary tables for "The juxtaposition index J maps where spatial expression domains meet, with a spectral test for every gene pair": fit_meas_variants.sbatch

```
#!/bin/bash
#SBATCH --job-name=st_fitm
#SBATCH --partition=batch
#SBATCH --array=0-657%99
#SBATCH --ntasks=1
#SBATCH --cpus-per-task=1
#SBATCH --mem=16G
#SBATCH --time=06:00:00
#SBATCH --output=logs/fitm_%A_%a.out
# Measured MERFISH (S12 18 + S14 311 = 329 fits) x 2 configurations, one fit per task, resumable.
# tasks   0-328: config 1 = pre-smoothed (merfish_meas/prep),   step = 0.8 x median NN -> merfish_meas/out_presmooth_step
# tasks 329-657: config 2 = no pre-smoothing (prep_nosmooth),   step = 0.8 x median NN -> merfish_meas/out_nosmooth_step
# The frozen 0.8 x min_sep rule is NOT run (degenerate on cell coordinates).
W="${WORK:?source config.env first}"
MM=$W/merfish_meas
module load R/4.4.2-gfbf-2024a
export OMP_NUM_THREADS=1 OPENBLAS_NUM_THREADS=1 MKL_NUM_THREADS=1
T=$SLURM_ARRAY_TASK_ID
if [ $T -lt 329 ]; then
  Rscript $W/startrail_run/run_startrail_variant.R fit x $MM/prep $MM/out_presmooth_step $MM/jobs_meas.csv $T 329
else
  Rscript $MM/run_startrail_nosmooth_step.R fit x $W/prep_nosmooth $MM/out_nosmooth_step $MM/jobs_meas.csv $((T-329)) 329
fi
```
