## Supplementary Data S1: StarTrail and Jetwork code, settings and summary tables for "The juxtaposition index J maps where spatial expression domains meet, with a spectral test for every gene pair": prep_check_mm.sbatch

```
#!/bin/bash
#SBATCH --job-name=st_prepMMchk
#SBATCH --partition=batch
#SBATCH --ntasks=1
#SBATCH --cpus-per-task=1
#SBATCH --mem=48G
#SBATCH --time=03:00:00
#SBATCH --output=logs/prepMMchk_%j.out
# safety: every measured MERFISH scene must have prep_nosmooth/<scene>/DONE; redo missing ones once; fail otherwise
W="${WORK:?source config.env first}"
module load R/4.4.2-gfbf-2024a
export OMP_NUM_THREADS=1 OPENBLAS_NUM_THREADS=1 MKL_NUM_THREADS=1
for SC in $(cat $W/merfish_meas/scenes_mm.txt); do
  if [ ! -f $W/prep_nosmooth/$SC/DONE ]; then
    echo "retry $SC"; Rscript $W/merfish_meas/run_startrail_nosmooth_step.R prep $W/merfish_meas/export $W/prep_nosmooth $SC
  fi
done
bad=0; for SC in $(cat $W/merfish_meas/scenes_mm.txt); do [ -f $W/prep_nosmooth/$SC/DONE ] || { echo "MISSING $SC"; bad=1; }; done
exit $bad
```
