## Supplementary Data S1: StarTrail and Jetwork code, settings and summary tables for "The juxtaposition index J maps where spatial expression domains meet, with a spectral test for every gene pair": prep_meas_mm.sbatch

```
#!/bin/bash
#SBATCH --job-name=st_prepMM
#SBATCH --partition=batch
#SBATCH --array=0-9
#SBATCH --ntasks=1
#SBATCH --cpus-per-task=1
#SBATCH --mem=48G
#SBATCH --time=03:00:00
#SBATCH --output=logs/prepMM_%A_%a.out
W="${WORK:?source config.env first}"
MM=$W/merfish_meas
module load R/4.4.2-gfbf-2024a
export OMP_NUM_THREADS=1 OPENBLAS_NUM_THREADS=1 MKL_NUM_THREADS=1
SC=$(sed -n "$((SLURM_ARRAY_TASK_ID+1))p" $MM/scenes_mm.txt)
Rscript $W/startrail_run/run_startrail.R prep $MM/export $MM/prep $SC
```
