## Supplementary Data S1: StarTrail and Jetwork code, settings and summary tables for "The juxtaposition index J maps where spatial expression domains meet, with a spectral test for every gene pair": repro_merfish.sbatch

```
#!/bin/bash
#SBATCH --job-name=st_mrepro
#SBATCH --partition=batch
#SBATCH --array=0-1
#SBATCH --ntasks=1
#SBATCH --cpus-per-task=1
#SBATCH --mem=64G
#SBATCH --time=08:00:00
#SBATCH --output=logs/mrepro_%A_%a.out
W="${WORK:?source config.env first}"
source $W/env_py.sh
export OMP_NUM_THREADS=1 OPENBLAS_NUM_THREADS=1 MKL_NUM_THREADS=1 PYTHONDONTWRITEBYTECODE=1
MM=$W/merfish_meas
export PYTHONPATH=$MM/merfish_root:$MM/merfish_root/packages/python_v0.3/src:$PYTHONPATH
if [ $SLURM_ARRAY_TASK_ID -eq 0 ]; then      # Table S12
  cd $MM/fig5a_s12 && python3.11 $MM/run_s12.py
else                                          # Table S14 (cache -> allen_transfer -> transfer.py)
  cd $MM/merfish_root
  python3.11 allen_transfer.py --root $MM/merfish_root --cache $MM/cache --out $MM/s14_allen
  python3.11 $J_BENCH/revisions/merfish_combo_transfer_2026-11-23_001853_EST/transfer.py $MM/merfish_root $MM/cache $MM/s14_transfer
fi
```
