## Supplementary Data S1: StarTrail and Jetwork code, settings and summary tables for "The juxtaposition index J maps where spatial expression domains meet, with a spectral test for every gene pair": run_s12.py

```
import sys, types
m = types.ModuleType("single_cell_figures"); m.plot_examples = lambda *a, **k: None; sys.modules["single_cell_figures"] = m
sys.path.insert(0, ".")
import single_cell_benchmark as sc
sc.OUTPUT.mkdir(exist_ok=True, parents=True)
sc.run((1, 2), 3, False)       # no --download, no timing
```
