## Supplementary Data S1: StarTrail and Jetwork code, settings and summary tables for "The juxtaposition index J maps where spatial expression domains meet, with a spectral test for every gene pair": s14_transfer.sbatch

```
#!/bin/bash
#SBATCH --job-name=st_s14
#SBATCH --partition=batch
#SBATCH --ntasks=1
#SBATCH --cpus-per-task=1
#SBATCH --mem=64G
#SBATCH --time=04:00:00
#SBATCH --output=logs/s14transfer_%j.out
W="${WORK:?source config.env first}"
source $W/env_py.sh
export OMP_NUM_THREADS=1 OPENBLAS_NUM_THREADS=1 MKL_NUM_THREADS=1 PYTHONDONTWRITEBYTECODE=1
MM=$W/merfish_meas
export PYTHONPATH=$MM/merfish_root:$MM/merfish_root/packages/python_v0.3/src:$PYTHONPATH
cd $MM/merfish_root
python3.11 $J_BENCH/revisions/merfish_combo_transfer_2026-11-23_001853_EST/transfer.py $MM/merfish_root $MM/cache $MM/s14_transfer
```
