## Supplementary Data S1: StarTrail and Jetwork code, settings and summary tables for "The juxtaposition index J maps where spatial expression domains meet, with a spectral test for every gene pair": score_meas.py

```
"""Score StarTrail gradients on measured MERFISH: S12 (atlas edge benchmark) and S14 (animal-held-out pair transfer).
usage: python score_meas.py <config> [--selftest]     config in presmooth | nosmooth   (both: step = 0.8 x median NN)
Uses the manuscript's own evaluation pieces: single_cell_benchmark (compartment, reference_edges, measures, spatial_graph)
and transfer_relaxed.metrics / select (same tie-break, same pair sets). Only the pre-declared StarTrail scores:
  pair: 'StarTrail' = -2 sum(gx.gy)/sum(|gx|^2+|gy|^2) (natural sign, higher = boundary-like)
  edge: 'StarTrail signed' = -gx.gy, 'StarTrail gradient magnitude' = (|g_x|+|g_y|)/2, averaged over the edge endpoints
Gradients are divided by the SD of the GP input (column y), as in score_startrail.py."""
import os
import sys
from pathlib import Path
import numpy as np, pandas as pd
W = Path(os.environ["WORK"]); MM = W / "merfish_meas"
RES = Path(os.environ["RESULTS"])
cfg = sys.argv[1]; SELF = "--selftest" in sys.argv
assert cfg in ("presmooth", "nosmooth")
OUT = MM / f"out_{cfg}_step"; RES = MM / f"results_{cfg}_step"; RES.mkdir(exist_ok=True)
sys.path.insert(0, str(MM / "fig5a_s12")); sys.path.insert(0, str(MM))
import single_cell_benchmark as scb
from graph_j import spatial_graph
import transfer_relaxed as tr
EDGE_S, EDGE_M, PAIR = "StarTrail signed", "StarTrail gradient magnitude", "StarTrail"

def grads(scene, ids):
    g1, g2 = [], []
    for g in ids:
        d = pd.read_csv(OUT / scene / f"{g}.tsv.gz", sep="\t", usecols=["y", "g1", "g2"])
        sd = d["y"].std(); sd = sd if np.isfinite(sd) and sd > 0 else 1.0
        g1.append(d.g1.to_numpy() / sd); g2.append(d.g2.to_numpy() / sd)
    g1, g2 = np.column_stack(g1), np.column_stack(g2)
    assert np.isfinite(g1).all() and np.isfinite(g2).all(), scene
    return g1, g2

# ---------------- S12
rows = []
pub = pd.read_csv(MM / "fig5a_s12/results/single_cell/atlas_edge_benchmark.csv")
for animal in (1, 2):
    meta = scb.read_atlas_metadata(animal)
    for sec in sorted({d.name[4:] for d in (MM / "export").glob("S12_*") if d.name[4:].startswith(f"Zhuang-ABCA-{animal}.")}):
        scene = f"S12_{sec}"
        spots = pd.read_csv(MM / "export" / scene / "spots.csv", dtype={"cell_label": str}, usecols=["cell_label", "x", "y"])
        t = meta[meta.brain_section_label == sec].set_index("cell_label").loc[spots.cell_label].reset_index()
        xy = t[["x", "y"]].to_numpy(); assert np.allclose(xy, spots[["x", "y"]].to_numpy())
        adj, i, j = spatial_graph(xy)
        layer = scb.compartment(t); inter, near = scb.reference_edges(xy, i, j, layer); elig = inter | near
        allv = np.ones(len(i), bool)
        oligo = t.subclass.fillna("").str.contains(r"\bOligo\b", regex=True).to_numpy()
        exc = (t.neurotransmitter.eq("Glut") & t.division.eq("Isocortex")).to_numpy()
        ctp = (oligo[i] & exc[j]) | (oligo[j] & exc[i])
        p0 = pub[(pub.section == sec)].iloc[0]
        assert (p0.n_cells, p0.n_edges, p0.n_boundary, p0.n_near) == (len(t), len(i), inter.sum(), near.sum()), (sec, p0.n_cells, len(t))
        if SELF: print("selftest S12 truth ok", sec, len(t), len(i), int(inter.sum())); continue
        genes = [g for g in ("Slc17a7", "Syt6", "Mog")]
        g1, g2 = grads(scene, genes)
        # xy of the fit files equals min-max scaled xy in the same cell order
        d0 = pd.read_csv(OUT / scene / "Mog.tsv.gz", sep="\t", usecols=["s1", "s2"]); xs = xy - xy.min(); xs = xs / xs.max()
        assert np.allclose(d0.to_numpy(), xs, atol=1e-9), "cell order mismatch " + scene
        for a, b in [("Slc17a7", "Syt6"), ("Slc17a7", "Mog"), ("Syt6", "Mog")]:
            x, y = genes.index(a), genes.index(b)
            dot = g1[:, x] * g1[:, y] + g2[:, x] * g2[:, y]; mag = 0.5 * (np.hypot(g1[:, x], g2[:, x]) + np.hypot(g1[:, y], g2[:, y]))
            sc_ = {EDGE_S: -dot, EDGE_M: mag}
            for m, node in sc_.items():
                s = 0.5 * (node[i] + node[j])
                ap, au = scb.measures(inter, elig, s); tap, tau = scb.measures(ctp, elig, s); fap, fau = scb.measures(inter, allv, s)
                rows.append(dict(config=cfg, section=sec, animal=sec.split(".")[0], gene_x=a, gene_y=b, method=m,
                                 pair_role="cross-compartment" if b == "Mog" else "same-compartment", n_cells=len(t), n_edges=len(i),
                                 n_boundary=int(inter.sum()), boundary_ap=ap, boundary_auroc=au, full_boundary_ap=fap, full_boundary_auroc=fau,
                                 celltype_ap=tap, celltype_auroc=tau))
if not SELF:
    r = pd.DataFrame(rows); r.to_csv(RES / "s12_edge_rows.csv", index=False)
    prim = r[r.pair_role == "cross-compartment"].groupby(["config", "animal", "method"])[["boundary_ap", "boundary_auroc", "full_boundary_ap", "celltype_ap", "celltype_auroc"]].median().reset_index()
    prim.to_csv(RES / "s12_primary_summary.csv", index=False); print(prim.to_string())

# ---------------- S14
pred = pd.read_csv(MM / "s14_transfer/merfish_predictions.csv.gz", usecols=["section", "animal", "gene_x", "gene_y", "category", "contact", "task"])
mets = []; out_pairs = []
for sec, sp in pred.groupby("section"):
    scene = f"S14_{sec}"
    need = sorted((set(sp.gene_x) | set(sp.gene_y)))
    ids = [g.replace("_", "-") for g in need]
    req = (MM / "export" / scene / "genes_requested.txt").read_text().split()
    assert set(ids) == set(req), (sec, len(ids), len(req))
    if SELF: print("selftest S14 genes ok", sec, len(ids)); continue
    g1, g2 = grads(scene, ids)
    c = g1.T @ g1 + g2.T @ g2; e = np.diag(c); den = e[:, None] + e[None, :]
    P = np.divide(-2 * c, den, out=np.zeros_like(c), where=den > 0)
    pos = {g: k for k, g in enumerate(need)}
    for task, fr in sp.groupby("task"):
        fr = fr.reset_index(drop=True)
        s = P[fr.gene_x.map(pos).to_numpy(), fr.gene_y.map(pos).to_numpy()]
        assert np.isfinite(s).all()
        mets.append(dict(config=cfg, section=sec, animal=fr.animal.iloc[0], task=task, **tr.metrics(fr, PAIR, s)))
if not SELF:
    m = pd.DataFrame(mets); m.to_csv(RES / "s14_metrics.csv", index=False)
    print(m.groupby(["task"])[["auroc", "ap", "jaccard_20"]].mean())
```
