## Supplementary Data S1: StarTrail and Jetwork code, settings and summary tables for "The juxtaposition index J maps where spatial expression domains meet, with a spectral test for every gene pair": consist.R

```
W <- Sys.getenv("WORK"); F <- file.path(W, "s18_fix_20261128"); set.seed(1)
for (pair in list(c("prep","prep_s18"), c("prep_nosmooth","prep_s18_nosmooth"))) {
  o <- readRDS(file.path(W, pair[1], "S_embryo1", "prep.rds")); n <- readRDS(file.path(F, pair[2], "S_embryo1", "prep.rds"))
  g <- sample(rownames(o$Y), 3)
  cat(pair, "old genes", nrow(o$Y), "new genes", nrow(n$Y), " xy identical:", identical(o$xy, n$xy), "min_sep equal:", o$min_sep == n$min_sep, "\n")
  for (x in g) cat("  ", x, "max abs diff", max(abs(o$Y[x, ] - n$Y[x, ])), "\n")
  cat("  all old genes max abs diff:", max(abs(o$Y - n$Y[rownames(o$Y), ])), "\n")
}
```
