## Supplementary Data S1: StarTrail and Jetwork code, settings and summary tables for "The juxtaposition index J maps where spatial expression domains meet, with a spectral test for every gene pair": repro.R

```
options(error = function() { traceback(3); q(status = 1) })
p <- readRDS(file.path(Sys.getenv("WORK"), "prep/S_embryo1/prep.rds"))
cat("g8 in Y:", "g8" %in% rownames(p$Y), " g0 in Y:", "g0" %in% rownames(p$Y), "\n")
y <- as.numeric(p$Y["g0", ])
```
