## Supplementary Data S1: StarTrail and Jetwork code, settings and summary tables for "The juxtaposition index J maps where spatial expression domains meet, with a spectral test for every gene pair": test2.sh

```
#!/bin/bash
module load R/4.4.2-gfbf-2024a
export OMP_NUM_THREADS=1 OPENBLAS_NUM_THREADS=1 MKL_NUM_THREADS=1
Rscript $WORK/s18_fix_20261128/consist.R
Rscript $WORK/s18_fix_20261128/s18_run_variant.R fit x $WORK/s18_fix_20261128/prep_s18 $WORK/s18_fix_20261128/out_test_smooth $WORK/s18_fix_20261128/jobs_test.csv 0 1
Rscript $WORK/s18_fix_20261128/s18_run_nosmooth.R fit x $WORK/s18_fix_20261128/prep_s18_nosmooth $WORK/s18_fix_20261128/out_test_nosmooth $WORK/s18_fix_20261128/jobs_test.csv 0 1
```
