## Supplementary Data S1: StarTrail and Jetwork code, settings and summary tables for "The juxtaposition index J maps where spatial expression domains meet, with a spectral test for every gene pair": test.sh

```
#!/bin/bash
module load R/4.4.2-gfbf-2024a
export OMP_NUM_THREADS=1 OPENBLAS_NUM_THREADS=1 MKL_NUM_THREADS=1
W="${WORK:?source config.env first}"; F=$WORK/s18_fix_20261128
echo "scene,dataset,gene_id,n_obs
seqFISH,S_embryo1,g0,10150" > $F/jobs_test.csv
Rscript $F/s18_run_variant.R prep $W/export/seqfish $F/prep_s18 S_embryo1 && Rscript $F/s18_run_variant.R fit x $F/prep_s18 $F/out_test_smooth $F/jobs_test.csv 0 1
Rscript $F/s18_run_nosmooth.R prep $W/export/seqfish $F/prep_s18_nosmooth S_embryo1 && Rscript $F/s18_run_nosmooth.R fit x $F/prep_s18_nosmooth $F/out_test_nosmooth $F/jobs_test.csv 0 1
```
