## Supplementary Data S1: StarTrail and Jetwork code, settings and summary tables for "The juxtaposition index J maps where spatial expression domains meet, with a spectral test for every gene pair": aggregate.sbatch

```
#!/bin/bash
#SBATCH --job-name=st_aggr
#SBATCH --partition=batch
#SBATCH --ntasks=1
#SBATCH --cpus-per-task=1
#SBATCH --mem=16G
#SBATCH --time=01:00:00
#SBATCH --output=logs/aggr_%j.out
W="${WORK:?source config.env first}"
source $W/env_py.sh
cd $W && python3.11 score/aggregate.py
```
