## Supplementary Data S1: StarTrail and Jetwork code, settings and summary tables for "The juxtaposition index J maps where spatial expression domains meet, with a spectral test for every gene pair": aggregate_a5.py

```
"""Amendment 5 re-aggregation (copy of aggregate.py + A5 columns; aggregate.py itself is unchanged).
Simulated-scene figures (Fig 4/S13 simulated, Fig 5A, Fig 5B) take StarTrail from startrail_rows_a5_smooth / startrail_rows_a5_nosmooth;
the superseded fallback columns (frozen / step variant / no pre-smoothing) of those rows go to results/summary_table_superseded_fallback.csv only.
Other figures (measured data) are unaffected by Amendment 5 and keep their columns.
Step 7: merge StarTrail rows into the published tables (same format), then summarise per figure.
Existing-method rows are copied unchanged from the published result files. Aggregations follow
figures_v3_rgb.py and figure4/8/9 scripts of analysis/code/rgb. Headline J per row follows the v16 Table 1 (2026-11-26).
Rows tagged ' [variant]' are the post hoc single-cell step-size variant (amendment 3); they never replace the frozen-rule rows."""
import os
from pathlib import Path
import numpy as np, pandas as pd

W = Path(os.environ["WORK"])
RES = Path(os.environ["RESULTS"])
R, ST = RES, RES / "startrail_rows"
JR = Path(os.environ["J_BENCH"])
PUB, EXT, V5, GH = JR / "results/v3", JR / "results/v3/external_parallel", JR / "revisions/v5_2026-11-22_104348_EST/results", Path(os.environ["GH_LARGE"])
PAIR, ES, EM = "StarTrail", "StarTrail signed", "StarTrail gradient magnitude"
rd = lambda p, **k: pd.read_csv(p, **k)
st = lambda n: rd(ST / f"{n}.csv.gz", dtype={"section": str, "unit": str, "section_a": str, "section_b": str})
VT, NT = " [step variant]", " [no pre-smoothing]"
A5S, A5N = " [A5 pre-smoothed]", " [A5 no pre-smoothing]"
SIMFIG = ("Fig 4 / S13 simulated markers", "Fig 5A known-truth MERFISH", "Fig 5B exclusive markers (IoU)", "Fig 5B exclusive markers (AP)")


def stv(n):
    """post hoc variant rows: amendment 3 (single-cell step) and amendment 4 (no pre-smoothing), method names tagged"""
    parts = []
    for d_, t_ in (("startrail_rows_variant", VT), ("startrail_rows_nosmooth", NT)):
        f = RES / d_ / f"{n}.csv.gz"
        if f.exists():
            d = rd(f, dtype={"section": str, "unit": str, "section_a": str, "section_b": str}); d["method"] = d.method + t_; parts.append(d)
    return pd.concat(parts, ignore_index=True) if parts else None


def st5(n):
    """Amendment 5 rows (simulated scenes), method names tagged"""
    parts = []
    for v_, t_ in (("smooth", A5S), ("nosmooth", A5N)):
        f = RES / f"startrail_rows_a5_{v_}" / f"{n}.csv.gz"
        assert f.exists(), f
        d = rd(f, dtype={"section": str, "unit": str}); d["method"] = d.method + t_; parts.append(d)
    return pd.concat(parts, ignore_index=True)


def cat(*dfs):
    return pd.concat([d for d in dfs if d is not None], ignore_index=True)


summary = []
COLOCAL = {"hotspot_Z", "liana_morans_R", "giotto_spatial_cor", "lee_l", "spatialdm_R", "meringue_moran", "spearman", "pearson", "liana_cosine_mean"}


def add(fig, metric, jl, j, sl, s, bl=None, b=np.nan, note="", jo="", sv=np.nan, sn=np.nan, a5s=np.nan, a5n=np.nan):
    summary.append(dict(figure=fig, metric=metric, J_headline_method=jl, J_headline=j, J_other=jo,
                        best_published_comparator=bl, best_published_value=b,
                        StarTrail_method=sl, StarTrail_frozen_smoothed=s, StarTrail_step_variant=sv, StarTrail_no_presmoothing=sn, StarTrail_A5_presmoothed=a5s, StarTrail_A5_no_presmoothing=a5n,
                        frozen_vs_J="StarTrail" if s > j else "J" if j > s else "tie",
                        highest_of_J_and_StarTrail_columns=max([("J", j), ("StarTrail frozen", s), ("StarTrail step variant", sv), ("StarTrail no pre-smoothing", sn)],
                                                               key=lambda t: -np.inf if not np.isfinite(t[1]) else t[1])[0], note=note))


def best(d, exclude_prefix=()):
    d = {k: v for k, v in d.items() if not str(k).startswith(tuple(exclude_prefix)) and np.isfinite(v)}
    k = max(d, key=d.get); return k, d[k]


def jother(m, names, labels=None):
    return "; ".join(f"{(labels or {}).get(n, n)} {m[n]:.3f}" for n in names)


# ---------------------------------------------------------------- Fig 4 / S13: simulated markers (headline J = J4)
b2 = rd(PUB / "gold_b2_semisynthetic.csv", dtype={"section": str}); b2s = st("fig4_b2")
j4 = st("j4_b2"); j4 = j4[j4.method == "J4"]                       # J1 re-derived rows were checked against the published file (max diff 1.1e-16)
b2a = cat(b2, j4, b2s, stv("fig4_b2"), st5("fig4_b2")); b2a.to_csv(R / "fig4_gold_b2_semisynthetic.csv", index=False)
V16_J4 = {0.5: 0.606, 1.0: 0.853, 2.0: 0.995}
for beta in (0.5, 1.0, 2.0):
    m = b2a[b2a.beta == beta].groupby("method").auc_touch_vs_apart.mean()
    assert abs(m["J4"] - V16_J4[beta]) < 0.0006, ("J4 differs from v16", beta, m["J4"])
    bl, bv = best(m.to_dict(), ("J", "Q1", PAIR))
    add("Fig 4 / S13 simulated markers", f"mean AUROC adjacent vs distant, beta={beta:g} (12 sections x 5 reps)", "J4", m["J4"], PAIR,
        m[PAIR], bl, bv, "J4 matches v16 Table 1 (0.606 / 0.853 / 0.995)", jo=jother(m, ["J1"]), sn=m.get(PAIR + NT, np.nan), a5s=m.get(PAIR + A5S, np.nan), a5n=m.get(PAIR + A5N, np.nan))
    # adjacent vs same: orientation as the figure script (co-localisation scores reversed, J-type natural)
    ms = b2a[b2a.beta == beta].groupby("method").auc_touch_vs_same.mean()
    orient = {k: (1 - v if k in COLOCAL else v) for k, v in ms.items()}
    bl, bv = best(orient, ("J", "Q1", PAIR, "Q"))
    add("Fig 4 / S13 simulated markers", f"mean AUROC adjacent vs same layer, beta={beta:g} (co-localisation scores lower-first)", "J4", ms["J4"], PAIR,
        ms[PAIR], bl, bv, "", jo=jother(ms, ["J1"]), sn=ms.get(PAIR + NT, np.nan), a5s=ms.get(PAIR + A5S, np.nan), a5n=ms.get(PAIR + A5N, np.nan))

# ---------------------------------------------------------------- Fig 8 / Table S16: observed DLPFC and seqFISH (v3 gold tables)
b1 = rd(PUB / "gold_b1_auroc.csv", dtype={"section": str}); b1s = st("fig4_b1_K10")
cat(b1, b1s, stv("fig4_b1_K10")).to_csv(R / "fig8_gold_b1_auroc.csv", index=False)
c1 = rd(PUB / "gold_c1_seqfish_contactz.csv")
cat(c1, st("fig4_c1"), stv("fig4_c1")).to_csv(R / "fig8_gold_c1_seqfish_contactz.csv", index=False)
c2 = rd(PUB / "gold_c2_seqfish_contactrate.csv")
cat(c2, st("fig8_c2_gold"), stv("fig8_c2_gold")).to_csv(R / "fig8_gold_c2_seqfish_contactrate.csv", index=False)
rho = rd(PUB / "gold_c2_seqfish_contactrate_rho.csv")
cat(rho, st("fig4_c2_rho"), stv("fig4_c2_rho")).to_csv(R / "fig8_gold_c2_seqfish_contactrate_rho.csv", index=False)

# ---------------------------------------------------------------- Fig 5A
rep = rd(EXT / "local_replicates.csv"); allr = cat(rep, st("fig5a_local"), stv("fig5a_local"), st5("fig5a_local"))
allr.to_csv(R / "fig5a_local_replicates.csv", index=False)
pc = allr.groupby(["section", "regime", "method"])[["average_precision", "prevalence"]].median().reset_index()
summ = allr.groupby(["section", "regime", "method"])[["prevalence", "average_precision", "recall_at_1pct_fpr", "supplied_interface_ap"]].median().reset_index()
pub_sum = rd(EXT / "local_summary.csv")
pd.concat([pub_sum, summ[summ.method.str.startswith("StarTrail")]], ignore_index=True).to_csv(R / "fig5a_local_summary.csv", index=False)
m = pc.groupby("method").average_precision.median()
bl, bv = best(m.to_dict(), ("j", "signed_gradient", "unsigned_gradient", "negative", "StarTrail"))
for s_ in (ES, EM):
    add("Fig 5A known-truth MERFISH", "median AP over 4 strata (section x count level)", "j_regularized", m["j_regularized"], s_, m[s_], bl, bv,
        "J = 'J, local (ridge 1)' as in the figure", jo=jother(m, ["j", "signed_gradient"]), sv=m.get(s_ + VT, np.nan), sn=m.get(s_ + NT, np.nan), a5s=m.get(s_ + A5S, np.nan), a5n=m.get(s_ + A5N, np.nan))

# ---------------------------------------------------------------- Fig 5B
m2 = rd(GH / "jaccard_m2_semisynthetic.csv.gz", dtype={"unit": str}); m2s = st("fig5b_m2")
m2a = cat(m2, m2s, stv("fig5b_m2"), st5("fig5b_m2")); m2a.to_csv(R / "fig5b_jaccard_m2_semisynthetic.csv.gz", index=False)
for beta in (1.0, 2.0, 3.0):
    d = m2a[m2a.beta == beta].groupby(["method", "unit"]).iou_at_T.median().groupby("method").mean()
    bl, bv = best(d.to_dict(), ("J_local", "Q_", "unsigned", "joint", "StarTrail"))
    for s_ in (ES, EM):
        add("Fig 5B exclusive markers (IoU)", f"IoU at true interface size, beta={beta:g} (median per section, mean over sections)",
            "J_local_lazy4_ridge1", d["J_local_lazy4_ridge1"], s_, d[s_], bl, bv, "", jo=jother(d, ["Q_signed_cross_energy_s1"]), sn=d.get(s_ + NT, np.nan),
            a5s=d.get(s_ + A5S, np.nan), a5n=d.get(s_ + A5N, np.nan))
    # AP per beta (same aggregation: median per (method, section), mean over sections; AP of the same edge scores)
    dp = m2a[m2a.beta == beta].groupby(["method", "unit"]).ap.median().groupby("method").mean()
    bl, bv = best(dp.to_dict(), ("J_local", "Q_", "unsigned", "joint", "StarTrail"))
    for s_ in (ES, EM):
        add("Fig 5B exclusive markers (AP)", f"AP (edge scores vs interface edges), beta={beta:g} (median per section, mean over sections)",
            "J_local_lazy4_ridge1", dp["J_local_lazy4_ridge1"], s_, dp[s_], bl, bv, "", jo=jother(dp, ["Q_signed_cross_energy_s1"]), sn=dp.get(s_ + NT, np.nan),
            a5s=dp.get(s_ + A5S, np.nan), a5n=dp.get(s_ + A5N, np.nan))

# ---------------------------------------------------------------- Fig 5C
m1 = rd(GH / "jaccard_m1_interfaces.csv.gz", dtype={"unit": str})
m1a = cat(m1, st("fig5c_m1_dlpfc"), st("fig5c_m1_seqfish"), stv("fig5c_m1_dlpfc"), stv("fig5c_m1_seqfish"))
m1a.to_csv(R / "fig5c_jaccard_m1_interfaces.csv.gz", index=False)
tab = []
for ds in ("DLPFC", "seqFISH"):
    d = m1a[m1a.dataset == ds].groupby(["unit", "method"]).iou_at_T.median().groupby("method").mean()
    prev = m1a[m1a.dataset == ds].prevalence.median()
    bl, bv = best(d.to_dict(), ("J_local", "Q_", "unsigned", "joint", "StarTrail"))
    for s_ in (ES, EM):
        add("Fig 5C measured boundaries (IoU)", f"{ds}: IoU at true interface size", "J_local_lazy4_ridge1", d["J_local_lazy4_ridge1"], s_, d[s_], bl, bv,
            "", jo=jother(d, ["Q_signed_cross_energy_s1"]), sv=d.get(s_ + VT, np.nan) if ds == "seqFISH" else np.nan, sn=d.get(s_ + NT, np.nan))
    for k, v in d.items():
        tab.append(dict(ds=ds, method=k, v=v, chance=prev / (2 - prev)))
pd.DataFrame(tab).to_csv(R / "fig5c_jaccard_m1_summary.csv", index=False)

# ---------------------------------------------------------------- Fig 6
r3 = rd(PUB / "jaccard_m3_reproducibility.csv", dtype={"section_a": str, "section_b": str})
r4 = rd(PUB / "jaccard_m4_redundancy.csv", dtype={"section": str})
n3, n4 = st("fig6_m3_recomputed_all_methods"), st("fig6_m4_recomputed_all_methods")
c = r3.merge(n3, on=["kind", "section_a", "section_b", "method"], suffixes=("_pub", "_new")); assert len(c) == len(r3)
chk3 = float((c.jaccard_pub - c.jaccard_new).abs().max())
c = r4.merge(n4, on=["section", "method_a", "method_b"], suffixes=("_pub", "_new")); assert len(c) == len(r4)
chk4 = float((c.jaccard_pub - c.jaccard_new).abs().max())
print("Fig 6 recomputed existing methods vs published: max |diff| M3", chk3, "M4", chk4)
n3v = stv("fig6_m3_recomputed_all_methods")
n3v = n3v[n3v.method.str.startswith(PAIR)] if n3v is not None else None
n4v = None
for d_, t_ in (("startrail_rows_nosmooth", NT),):
    f = RES / d_ / "fig6_m4_recomputed_all_methods.csv.gz"
    if f.exists():
        n4v = rd(f, dtype={"section": str}); n4v = n4v[(n4v.method_a == PAIR) | (n4v.method_b == PAIR)].copy()
        n4v["method_a"] = n4v.method_a.replace({PAIR: PAIR + t_}); n4v["method_b"] = n4v.method_b.replace({PAIR: PAIR + t_})
pd.concat([r3, n3[n3.method == PAIR]] + ([n3v] if n3v is not None else []), ignore_index=True).to_csv(R / "fig6_jaccard_m3_reproducibility.csv", index=False)
pd.concat([r4, n4[(n4.method_a == PAIR) | (n4.method_b == PAIR)]] + ([n4v] if n4v is not None else []), ignore_index=True).to_csv(R / "fig6_jaccard_m4_redundancy.csv", index=False)
r3a = pd.concat([r3, n3[n3.method == PAIR]] + ([n3v] if n3v is not None else []))
for kind in ("serial_10um", "distant_300um"):
    m = r3a[r3a.kind == kind].groupby("method").jaccard.mean()
    bl, bv = best(m.to_dict(), ("J", PAIR))
    add("Fig 6 reproducibility", f"mean Jaccard of top-1% pairs, {kind}", "J1", m["J1"], PAIR, m[PAIR], bl, bv, "", jo=jother(m, ["J4"]), sn=m.get(PAIR + NT, np.nan))
mm = n4[((n4.method_a == PAIR) | (n4.method_b == PAIR))].copy()
mm["other"] = np.where(mm.method_a == PAIR, mm.method_b, mm.method_a)
mm.groupby("other").jaccard.mean().sort_values(ascending=False).to_csv(R / "fig6_startrail_overlap_with_methods.csv")

# ---------------------------------------------------------------- Fig 7
lg = pd.concat([pd.read_csv(f) for f in (W / "startrail_out").glob("timing_log_task*.csv")])
lg = lg[lg.ok & (lg.scene == "M_151673")]
per = (lg.fit_s + lg.finite_diff_s)
pair_t = float(rd(ST / "fig7_pairing_time.csv.gz").seconds_pairing.iloc[0])
sp = rd(PUB / "speed_v3.csv"); j1 = sp[(sp.threads == 1) & (sp.genes == 4000) & (sp.task == "J scale 1 (v0.3)")].seconds.iloc[0]
tot = per.median() * 4000 + pair_t
pd.DataFrame([
    dict(item="StarTrail per-gene fit+gradient, median (s)", value=per.median(), n_genes=len(per), note="section 151673, 3,611 spots, 1 core, all fitted genes of the full run (concurrent cluster load)"),
    dict(item="StarTrail per-gene fit+gradient, mean (s)", value=per.mean(), n_genes=len(per), note=""),
    dict(item="StarTrail per-gene min (s)", value=per.min(), n_genes=len(per), note=""),
    dict(item="StarTrail per-gene max (s)", value=per.max(), n_genes=len(per), note=""),
    dict(item="StarTrail 4,000 genes fits, extrapolated (s)", value=per.median() * 4000, n_genes=4000, note="median x 4000, 1 core"),
    dict(item="StarTrail 4,000 genes fits, extrapolated (h)", value=per.median() * 4000 / 3600, n_genes=4000, note=""),
    dict(item="StarTrail pairing of 4,000 genes (s, measured)", value=pair_t, n_genes=4000, note="1 thread, median of 3"),
    dict(item="StarTrail total (s)", value=tot, n_genes=4000, note=""),
    dict(item="J scale 1 (v0.3), 8.0M pairs (s, published)", value=j1, n_genes=4000, note="speed_v3.csv, 1 thread"),
]).to_csv(R / "fig7_speed.csv", index=False)
tot_n = np.nan
fn = list((W / "startrail_out_nosmooth").glob("timing_log_task*.csv")) if (W / "startrail_out_nosmooth").exists() else []
if fn:
    ln = pd.concat([pd.read_csv(f) for f in fn]); ln = ln[ln.ok & (ln.scene == "M_151673")]
    if len(ln):
        tot_n = (ln.fit_s + ln.finite_diff_s).median() * 4000 + pair_t
summary.append(dict(figure="Fig 7 compute", metric="seconds, 4,000 genes, 1 core (lower is better)", J_headline_method="J scale 1 (v0.3)", J_headline=j1,
                    J_other="", best_published_comparator="", best_published_value=np.nan, StarTrail_method=PAIR, StarTrail_frozen_smoothed=tot,
                    StarTrail_step_variant=np.nan, StarTrail_no_presmoothing=tot_n, frozen_vs_J="J faster",
                    highest_of_J_and_StarTrail_columns="J faster",
                    note=f"StarTrail {tot / 3600:.0f} h = {tot / j1:,.0f}x J; per gene median {per.median():.0f} s; extrapolated; no-smoothing column from its own fit logs (same genes)"))

# ---------------------------------------------------------------- Fig 8 / 9 (archived pair files, v5)
mu = rd(V5 / "metrics_by_unit_2026-11-22_104504_EST.csv", dtype={"unit": str})
mua = cat(mu, st("fig8_9_B1_metrics"), st("fig8_9_seqfish_metrics"), stv("fig8_9_B1_metrics"), stv("fig8_9_seqfish_metrics")); mua.to_csv(R / "fig8_9_metrics_by_unit.csv", index=False)
for design, lab, tag in (("B1", "DLPFC layers (Table S16)", ""), ("C1", "seqFISH contact z (Table S16)", ""), ("C2", "seqFISH contact rate", "")):
    d = mua[(mua.design == design) & (mua.task == "touch_apart")].groupby("method").auroc.mean()
    bl, bv = best(d.to_dict(), ("J", "Q1", "StarTrail", "Neg_Codisp", "neg_codispersion", "gradient_coenergy"))
    add("Fig 8 anatomical proximity", f"{lab}: mean AUROC touch vs apart", "J_region (regional J)", d["J_region"], PAIR, d[PAIR], bl, bv,
        "StarTrail natural sign (stored orientation, as for J1)", jo=jother(d, ["J1"], {"J1": "one-step boundary J (J1)"}),
        sv=d.get(PAIR + VT, np.nan), sn=d.get(PAIR + NT, np.nan))
# Fig 9: direction as in the figure script (J-type higher-first, co-localisation lower-first)
METH9 = [("J1", 1), ("J4", 1), ("neg_codispersion1", 1), ("pearson", -1), ("smooth_pearson_s1", -1), ("smooth_pearson_s4", -1),
         ("smooth_pearson_s16", -1), ("spearman", -1), ("J_region", -1), ("giotto_spatial_cor", -1), ("hotspot_Z", -1), ("lee_l", -1),
         ("liana_cosine_mean", -1), ("liana_morans_R", -1), ("meringue_moran", -1), ("spatialdm_R", -1), (PAIR, 1), (PAIR + VT, 1), (PAIR + NT, 1)]
rec = []
for design in ("B1", "C1"):
    sub = mua[(mua.design == design) & (mua.task == "touch_same")]
    for k, dr in METH9:
        for r in sub[sub.method == k].itertuples():
            rec.append(dict(design=design, unit=r.unit, method=k, touching_ranked_first="higher" if dr == 1 else "lower",
                            auroc_higher_first=r.auroc, auroc_as_plotted=r.auroc if dr == 1 else 1 - r.auroc,
                            auroc_lower_first=1 - r.auroc, n_touch=r.n_pos, n_same=r.n_neg))
f9 = pd.DataFrame(rec); f9.to_csv(R / "fig9_touching_vs_same_auroc.csv", index=False)
for design, lab in (("B1", "Human DLPFC"), ("C1", "seqFISH embryos")):
    d = f9[f9.design == design].groupby("method").auroc_as_plotted.mean()
    bl, bv = best(d.to_dict(), ("J1", "J4", "neg_codisp", "StarTrail"))
    add("Fig 9 touching vs same-domain", f"{lab}: mean AUROC as plotted", "J4 (four-step boundary J)", d["J4"], PAIR, d[PAIR], bl, bv,
        f"best comparator is lower-first; StarTrail higher-first like J-type scores (lower-first would be {1 - d[PAIR]:.3f}, information only)",
        jo=jother(d, ["J1"], {"J1": "one-step J"}), sv=d.get(PAIR + VT, np.nan), sn=d.get(PAIR + NT, np.nan))

S = pd.DataFrame(summary)
import shutil
(R / "superseded").mkdir(exist_ok=True)
bk = R / "superseded" / "summary_table_pre_a5.csv"
if not bk.exists(): shutil.copy(R / "summary_table.csv", bk)   # the previous (superseded-for-simulated) table, kept once
sim = S.figure.isin(SIMFIG)
OLD = ["StarTrail_frozen_smoothed", "StarTrail_step_variant", "StarTrail_no_presmoothing", "frozen_vs_J", "highest_of_J_and_StarTrail_columns"]
S[sim].drop(columns=["StarTrail_A5_presmoothed", "StarTrail_A5_no_presmoothing"]).to_csv(R / "superseded" / "summary_table_superseded_fallback.csv", index=False)
M = S.copy()
M.loc[sim, OLD[:4]] = np.nan
M["highest_of_J_and_StarTrail_columns"] = [
    max([("J", r.J_headline), ("StarTrail frozen", r.StarTrail_frozen_smoothed), ("StarTrail step variant", r.StarTrail_step_variant),
         ("StarTrail no pre-smoothing", r.StarTrail_no_presmoothing), ("StarTrail A5 pre-smoothed", r.StarTrail_A5_presmoothed),
         ("StarTrail A5 no pre-smoothing", r.StarTrail_A5_no_presmoothing)], key=lambda t: -np.inf if not np.isfinite(t[1]) else t[1])[0]
    if r.highest_of_J_and_StarTrail_columns != "J faster" else "J faster" for r in M.itertuples()]
M["A5_best_vs_J"] = ["" if not np.isfinite(np.nanmax([r.StarTrail_A5_presmoothed, r.StarTrail_A5_no_presmoothing, -np.inf])) else
                     ("StarTrail" if np.nanmax([r.StarTrail_A5_presmoothed, r.StarTrail_A5_no_presmoothing]) > r.J_headline else "J") for r in M.itertuples()]
cols = list(S.columns); i = cols.index("StarTrail_no_presmoothing") + 1
M = M[[c for c in cols[:i] if c in M] + ["StarTrail_A5_presmoothed", "StarTrail_A5_no_presmoothing", "A5_best_vs_J"] + [c for c in cols[i:] if c not in ("StarTrail_A5_presmoothed", "StarTrail_A5_no_presmoothing")]]
M.to_csv(R / "summary_table.csv", index=False); M.to_csv(RES / "table1_changes.csv", index=False)
print(M.drop(columns=["note"]).round(4).to_string(index=False))
print("\nsuperseded fallback columns (simulated figures only) ->", R / "superseded" / "summary_table_superseded_fallback.csv")
```
