## Supplementary Data S1: StarTrail and Jetwork code, settings and summary tables for "The juxtaposition index J maps where spatial expression domains meet, with a spectral test for every gene pair": diag_5b.py

```
"""Fig 5B diagnostic (read-only on $PILOT_DIR). Same scoring code (interface_metrics, endpoint-averaged edge scores)."""
import os
import sys
from pathlib import Path
import numpy as np, pandas as pd
W = Path(os.environ["WORK"]); PIL = Path(os.environ["PILOT_DIR"])
sys.path.insert(0, str(Path(os.environ["BENCH_COPY"]) / "benchmarks/v3"))
from bench_jaccard import interface_metrics
OUT = W / "diagnostics"

def grads(base, scene, ids):
    g1, g2, y, xy = [], [], [], None
    for g in ids:
        d = pd.read_csv(base / scene / f"{g}.tsv.gz", sep="\t", usecols=["s1", "s2", "y", "g1", "g2"])
        sd = d.y.std(); sd = sd if sd > 0 else 1.0
        g1.append(d.g1.values / sd); g2.append(d.g2.values / sd); y.append(d.y.values); xy = d[["s1", "s2"]].values
    return np.column_stack(g1), np.column_stack(g2), np.column_stack(y), xy

def score(g1, g2, genes, edges):
    i, j = edges.i.values, edges.j.values; rows = []
    for iface, gi in genes.groupby("interface", sort=False):
        truth = edges[f"truth_{iface}"].values.astype(bool)
        for x in gi.index[gi.side == "a"]:
            for y in gi.index[gi.side == "b"]:
                dot = g1[:, x] * g1[:, y] + g2[:, x] * g2[:, y]
                mag = 0.5 * (np.hypot(g1[:, x], g2[:, x]) + np.hypot(g1[:, y], g2[:, y]))
                for nm, v in (("StarTrail signed", -dot), ("StarTrail gradient magnitude", mag)):
                    r = interface_metrics(0.5 * (v[i] + v[j]), truth)
                    if r: rows.append(dict(interface=iface, method=nm, ap=r["ap"], iou_at_T=r["iou_at_T"], prevalence=r["prevalence"]))
    return pd.DataFrame(rows)

# ---------- (a) pilot (unsmoothed) vs full run (pre-smoothed), pilot scenes, beta 2, rep 0
res = []
for s in ("151507", "151669", "151673"):
    sc = f"B_{s}_b2_r0"
    pg = pd.read_csv(PIL / "inputs" / sc / "genes.csv"); pe = pd.read_csv(PIL / "inputs" / sc / "edges.csv")
    fg = pd.read_csv(W / "export/dlpfc_sim" / sc / "genes.csv"); fe = pd.read_csv(W / "export/dlpfc_sim" / sc / "edges.csv")
    same = (len(pe) == len(fe)) and all((pe[c].values == fe[c].values).all() for c in pe.columns if c.startswith(("truth", "i", "j")))
    assert (pg.gene.values == fg.gene.values).all() and same, "pilot and full scenes differ"
    for lab, base in (("pilot, unsmoothed", PIL / "outputs"), ("full run, pre-smoothed r=500px", W / "startrail_out")):
        g1, g2, y, _ = grads(base, sc, pg.gene)
        d = score(g1, g2, pg, pe); d["section"] = s; d["input"] = lab; res.append(d)
R = pd.concat(res)
t = R.groupby(["input", "method"])[["ap", "iou_at_T", "prevalence"]].mean().reset_index()
t2 = R.groupby(["section", "input", "method"])[["ap", "iou_at_T"]].mean().reset_index()
t.to_csv(OUT / "fig5b_pilot_vs_full.csv", index=False); t2.to_csv(OUT / "fig5b_pilot_vs_full_by_section.csv", index=False)
print(t.round(4).to_string(index=False)); print(t2.round(4).to_string(index=False))

# ---------- (b) why does IoU fall with beta? full-run scenes, same 3 sections, rep 0, beta 1/2/3
rows = []
for s in ("151507", "151669", "151673"):
    for b in ("1", "2", "3"):
        sc = f"B_{s}_b{b}_r0"
        fg = pd.read_csv(W / "export/dlpfc_sim" / sc / "genes.csv"); fe = pd.read_csv(W / "export/dlpfc_sim" / sc / "edges.csv")
        g1, g2, y, xy = grads(W / "startrail_out", sc, fg.gene)
        i, j = fe.i.values, fe.j.values
        ap = score(g1, g2, fg, fe)
        mag = np.hypot(g1, g2)
        # gradient concentration: ratio of mean |g| on true interface edges to mean |g| on all edges, per gene pair side
        ratios, spread, skew = [], [], []
        for iface, gi in fg.groupby("interface", sort=False):
            truth = fe[f"truth_{iface}"].values.astype(bool)
            for x in gi.index:
                e = 0.5 * (mag[i, x] + mag[j, x]); ratios.append(e[truth].mean() / e.mean())
            # share of the total |g| of the a-side markers lying within the true interface edges
        for x in range(g1.shape[1]):
            m = mag[:, x]; skew.append(np.quantile(m, .99) / np.median(m))
        rows.append(dict(section=s, beta=float(b), ap_signed=ap[ap.method == "StarTrail signed"].ap.mean(),
                         iou_signed=ap[ap.method == "StarTrail signed"].iou_at_T.mean(),
                         ap_mag=ap[ap.method == "StarTrail gradient magnitude"].ap.mean(),
                         iou_mag=ap[ap.method == "StarTrail gradient magnitude"].iou_at_T.mean(),
                         prevalence=ap.prevalence.mean(),
                         interface_to_mean_abs_grad_ratio=np.mean(ratios), p99_over_median_abs_grad=np.mean(skew),
                         median_abs_grad_over_sd_y=np.median(mag), input_sd_excess_kurtosis=float(pd.DataFrame(y).kurt().mean()),
                         input_frac_zero_or_min=float(np.mean(np.isclose(y, y.min(axis=0))))))
B = pd.DataFrame(rows); B.to_csv(OUT / "fig5b_beta_diagnostics_by_section.csv", index=False)
print(B.groupby("beta").mean(numeric_only=True).round(4).T.to_string())
```
