## Supplementary Data S1: StarTrail and Jetwork code, settings and summary tables for "The juxtaposition index J maps where spatial expression domains meet, with a spectral test for every gene pair": diag_5b_profile.py

```
import os
import sys
from pathlib import Path
import numpy as np, pandas as pd
from scipy.spatial import cKDTree
sys.path.insert(0, os.environ["WORK"] + "/score")
W = Path(os.environ["WORK"]); PIL = Path(os.environ["PILOT_DIR"])
def load(base, sc, ids):
    g1, g2 = [], []
    for g in ids:
        d = pd.read_csv(base / sc / f"{g}.tsv.gz", sep="\t", usecols=["s1", "s2", "y", "g1", "g2"]); sd = d.y.std()
        g1.append(d.g1.values / sd); g2.append(d.g2.values / sd); xy = d[["s1", "s2"]].values
    return np.column_stack(g1), np.column_stack(g2), xy
out = []
for lab, base, betas in (("full run (pre-smoothed)", W / "startrail_out", ("1", "2", "3")), ("pilot (unsmoothed)", PIL / "outputs", ("2",))):
    for b in betas:
        prof = []; frac = []
        for s in ("151507", "151669", "151673"):
            sc = f"B_{s}_b{b}_r0"
            fg = pd.read_csv(W / "export/dlpfc_sim" / sc / "genes.csv"); fe = pd.read_csv(W / "export/dlpfc_sim" / sc / "edges.csv")
            g1, g2, xy = load(base, sc, fg.gene)
            i, j = fe.i.values, fe.j.values
            # spot spacing in this coordinate frame = median NN distance
            sp = np.median(cKDTree(xy).query(xy, k=2)[0][:, 1])
            mid = 0.5 * (xy[i] + xy[j])
            for iface, gi in fg.groupby("interface", sort=False):
                truth = fe[f"truth_{iface}"].values.astype(bool)
                dist = cKDTree(mid[truth]).query(mid)[0] / sp   # distance of each edge to the true interface, in spot spacings
                for x in gi.index[gi.side == "a"]:
                    for y in gi.index[gi.side == "b"]:
                        dot = -(g1[:, x] * g1[:, y] + g2[:, x] * g2[:, y]); v = 0.5 * (dot[i] + dot[j])
                        T = int(truth.sum()); top = np.argpartition(-v, T - 1)[:T]
                        frac.append([np.mean(dist[top] <= 0.5), np.mean(dist[top] <= 2), np.mean(dist[top] <= 4), np.median(dist[top])])
                        vv = np.clip(v, 0, None); vv = vv / (vv.max() or 1)
                        prof.append([vv[(dist >= a) & (dist < a + 1)].mean() for a in range(0, 8)])
        P = np.mean(prof, 0); F = np.mean(frac, 0)
        out.append(dict(input=lab, beta=float(b), **{f"mean_score_dist_{a}-{a+1}": P[a] for a in range(8)},
                        top_T_on_interface=F[0], top_T_within_2=F[1], top_T_within_4=F[2], top_T_median_dist=F[3]))
D = pd.DataFrame(out); D.to_csv(W / "diagnostics/fig5b_score_vs_distance.csv", index=False)
print(D.round(3).T.to_string())
```
