## Supplementary Data S1: StarTrail and Jetwork code, settings and summary tables for "The juxtaposition index J maps where spatial expression domains meet, with a spectral test for every gene pair": diag_step.py

```
"""min_sep, median NN distance (min-max scaled coordinates), step sizes and median |g|/SD(y) for MERFISH and seqFISH.
usage: diag_step.py <out_dir_name: startrail_out | startrail_out_variant> <label>"""
import sys, os
from pathlib import Path
import numpy as np, pandas as pd
from scipy.spatial import cKDTree
W = Path(os.environ["WORK"])
base = W / sys.argv[1]; rows = []
jobs = pd.read_csv(W / "startrail_run/jobs_all.csv")
prep = pd.read_csv(W / "full_prep_summary.csv").set_index("scene")
def stats(scenes, ds, rng=np.random.default_rng(0)):
    per_scene = []
    for sc in scenes:
        d = W / "export" / {"MERFISH": "merfish", "seqFISH": "seqfish"}[ds] / sc
        xy = pd.read_csv(d / "xy.csv").values; xs = xy - xy.min(); xs = xs / xs.max()
        nn = cKDTree(xs).query(xs, k=2)[0][:, 1]
        files = [f for f in sorted(os.listdir(base / sc)) if f.endswith(".tsv.gz")][:12]
        gm = []
        for f in files:
            g = pd.read_csv(base / sc / f, sep="\t", usecols=["y", "g1", "g2"]); gm.append((np.hypot(g.g1, g.g2) / g.y.std()).median())
        per_scene.append(dict(scene=sc, min_sep=nn[nn > 0].min(), median_nn=np.median(nn), n_zero_nn=int((nn == 0).sum()),
                              step_frozen=0.8 * nn[nn > 0].min(), step_variant=0.8 * np.median(nn), median_abs_g_over_sd=np.median(gm)))
    return pd.DataFrame(per_scene)
out = []
for ds in ("MERFISH", "seqFISH"):
    sc = jobs[jobs.dataset == ds].scene.unique()
    if ds == "MERFISH":     # one scene per (section, regime) is enough for the coordinates; use first 8 scenes per section-regime
        sc = [s for s in sc if s.endswith(("_r0", "_r7"))]
    t = stats(sc, ds); t["dataset"] = ds; out.append(t)
T = pd.concat(out); T["input"] = sys.argv[2]
T.to_csv(W / f"diagnostics/step_diag_{sys.argv[2]}.csv", index=False)
print(T.groupby("dataset")[["min_sep", "median_nn", "n_zero_nn", "step_frozen", "step_variant", "median_abs_g_over_sd"]].median().to_string())
```
