## Supplementary Data S1: StarTrail and Jetwork code, settings and summary tables for "The juxtaposition index J maps where spatial expression domains meet, with a spectral test for every gene pair": j4.sbatch

```
#!/bin/bash
#SBATCH --job-name=st_j4
#SBATCH --partition=batch
#SBATCH --array=0-11
#SBATCH --ntasks=1
#SBATCH --cpus-per-task=1
#SBATCH --mem=24G
#SBATCH --time=04:00:00
#SBATCH --output=logs/j4_%A_%a.out
W="${WORK:?source config.env first}"
source $W/env_py.sh
export OMP_NUM_THREADS=1 OPENBLAS_NUM_THREADS=1 MKL_NUM_THREADS=1 PYTHONDONTWRITEBYTECODE=1
S=(151507 151508 151509 151510 151669 151670 151671 151672 151673 151674 151675 151676)
cd $BENCH_COPY/benchmarks/v3
python3.11 $W/score/j4_b2.py ${S[$SLURM_ARRAY_TASK_ID]}
```
