## Supplementary Data S1: StarTrail and Jetwork code, settings and summary tables for "The juxtaposition index J maps where spatial expression domains meet, with a spectral test for every gene pair": j4_b2.py

```
"""Fig 4 / S13: J1 (check vs published) and J4 (jx.juxtaposition_matrix scale=4) on scenes regenerated with the
manuscript B2 generator (copy of bench_gold_accuracy.b2 / export_full.mode_b2). usage: j4_b2.py <section>"""
import os
import sys
from pathlib import Path
import numpy as np, pandas as pd
W = Path(os.environ["WORK"])
RES = Path(os.environ["RESULTS"])
sys.path.insert(0, str(Path(os.environ["BENCH_COPY"]) / "benchmarks/v3"))
from scipy.linalg import cholesky
from scipy.spatial.distance import cdist
from bench_dlpfc import MIN_SPOTS, RANK, SEED
from bench_gold_accuracy import three_aucs
from datasets import LAYER_ORDER, load_dlpfc
from common import hex_xy, jx
s = sys.argv[1]
counts, _, meta = load_dlpfc(s)
graph = jx.visium_graph(meta.array_row.values, meta.array_col.values)
xy = hex_xy(meta.array_row.values, meta.array_col.values)
sm = jx.smoother(graph)
a = np.sqrt(3) * cdist(xy, xy) / 3.0
lc = cholesky((1 + a) * np.exp(-a) + 1e-6 * np.eye(len(xy)), lower=True, check_finite=False); del a
lib = np.asarray(counts.sum(axis=1)).ravel().astype(float); rel = lib / lib.mean()
present = [l for l in LAYER_ORDER if meta.layer.value_counts().get(l, 0) >= MIN_SPOTS]
lay_of_gene = np.repeat(present, 10); p = len(lay_of_gene)
ind = sm @ np.column_stack([(meta.layer.values == l).astype(float) for l in lay_of_gene])
rng = np.random.default_rng([SEED, int(s)])
iu, ju = np.triu_indices(p, k=1)
rk = np.array([RANK[l] for l in lay_of_gene]); dist = np.abs(rk[iu] - rk[ju])
adj, far, same = dist == 1, dist >= 2, dist == 0
pub = pd.read_csv(Path(os.environ["BENCH_COPY"]) / "results/v3/gold_b2_semisynthetic.csv", dtype={"section": str}).query("method=='J1' and section==@s")
rows, chk = [], 0.0
for beta in (0.5, 1.0, 2.0):
    for rep in range(5):
        bg = 0.3 * (lc @ rng.normal(size=(len(xy), p)))
        lam = rel[:, None] * np.exp(beta * ind + bg); lam *= 2.0 / lam.mean(axis=0, keepdims=True)
        y = rng.poisson(lam); x = np.log1p(1e4 * y / lib[:, None])
        for name, sc in (("J1", 1), ("J4", 4)):
            r = three_aucs(jx.juxtaposition_matrix(x, graph, scale=sc)[iu, ju], adj, far, same)
            rows.append(dict(section=s, beta=beta, rep=rep, method=name, **r))
            if name == "J1":
                ref = pub[(pub.beta == beta) & (pub.rep == rep)].iloc[0]
                chk = max(chk, abs(r["auc_touch_vs_apart"] - ref.auc_touch_vs_apart))
pd.DataFrame(rows).to_csv(RES / f"startrail_rows/j4_b2_{s}.csv", index=False)
print("section", s, "max |J1 diff vs published|", chk)
```
