## Supplementary Data S1: StarTrail and Jetwork code, settings and summary tables for "The juxtaposition index J maps where spatial expression domains meet, with a spectral test for every gene pair": jx_import_fix_wrapper.py

```
"""Run a scoring script with the juxtaposed v0.3 / heldout_benchmark import conflict fixed (Amendment 5 pilot, 2026-11-27).

Problem: benchmarks/v3/common.py puts packages/python_v0.3/src on sys.path, so `import bench_jaccard` loads the v0.3 `juxtaposed`.
repro/fig5a_run/heldout_benchmark.py (via graph_j.py) needs the `juxtaposed` copy next to it (it has `diffuse`), so a script that imports
bench_jaccard first and heldout_benchmark second fails with ImportError (cannot import name 'diffuse').
Fix (no project file is modified): import bench_jaccard first, drop all `juxtaposed*` modules from sys.modules, then run the target script;
its later `import heldout_benchmark` then resolves juxtaposed from fig5a_run. bench_jaccard.interface_metrics does not use juxtaposed (checked).
usage (cwd = $BENCH_COPY/benchmarks/v3):  python3.11 $WORK/score/jx_import_fix_wrapper.py <script.py> [args ...]"""
import sys, runpy
import os
sys.path.insert(0, os.environ["BENCH_COPY"] + "/benchmarks/v3"); sys.path.insert(0, os.environ["FIG5A_RUN"])
import bench_jaccard  # noqa: F401  (pulls the v0.3 juxtaposed through common.py)
for m in [m for m in sys.modules if m == "juxtaposed" or m.startswith("juxtaposed.")]: del sys.modules[m]
script = sys.argv[1]; sys.argv = sys.argv[1:]
runpy.run_path(script, run_name="__main__")
```
