## Supplementary Data S1: StarTrail and Jetwork code, settings and summary tables for "The juxtaposition index J maps where spatial expression domains meet, with a spectral test for every gene pair": plot_5b.py

```
import os
from pathlib import Path
import numpy as np, pandas as pd
import matplotlib; matplotlib.use("Agg")
import matplotlib.pyplot as plt
from matplotlib.collections import LineCollection
W = Path(os.environ["WORK"]); PIL = Path(os.environ["PILOT_DIR"])
sc, iface = "B_151673_b2_r0", "L3|L4"
fg = pd.read_csv(W / "export/dlpfc_sim" / sc / "genes.csv"); fe = pd.read_csv(W / "export/dlpfc_sim" / sc / "edges.csv")
gi = fg[fg.interface == iface]; gx, gy = gi.gene[gi.side == "a"].iloc[0], gi.gene[gi.side == "b"].iloc[0]
def rd(base, g):
    d = pd.read_csv(base / sc / f"{g}.tsv.gz", sep="\t"); sd = d.y.std(); return d, d.g1 / sd, d.g2 / sd
dx, ax1, ax2 = rd(W / "startrail_out", gx); dy, by1, by2 = rd(W / "startrail_out", gy)
px, pa1, pa2 = rd(PIL / "outputs", gx); py, pb1, pb2 = rd(PIL / "outputs", gy)
mag = 0.5 * (np.hypot(ax1, ax2) + np.hypot(by1, by2)); pmag = 0.5 * (np.hypot(pa1, pa2) + np.hypot(pb1, pb2))
xy = dx[["s1", "s2"]].values; i, j = fe.i.values, fe.j.values; t = fe[f"truth_{iface}"].values.astype(bool)
seg = np.stack([xy[i[t]], xy[j[t]]], axis=1)
fig, axs = plt.subplots(1, 5, figsize=(17, 3.9))
def pan(ax, v, title, cmap, edges=False, pxy=xy, clip=False):
    v = np.asarray(v, float); lo, hi = (np.quantile(v, .01), np.quantile(v, .99)) if clip else (v.min(), v.max())
    s = ax.scatter(pxy[:, 0], pxy[:, 1], c=v, s=3.5, cmap=cmap, linewidths=0, vmin=lo, vmax=hi); ax.set_aspect("equal"); ax.invert_yaxis(); ax.axis("off"); ax.set_title(title, fontsize=8)
    if edges: ax.add_collection(LineCollection(seg, colors="k", linewidths=0.9))
    plt.colorbar(s, ax=ax, fraction=0.04, pad=0.01)
pan(axs[0], dx.y, f"input, layer-3 marker {gx}\n(pre-smoothed r=500 px, z-scored)", "viridis", clip=True)
pan(axs[1], dy.y, f"input, layer-4 marker {gy}\n(pre-smoothed r=500 px, z-scored)", "viridis", clip=True)
pan(axs[2], np.zeros(len(xy)), "true L3|L4 interface edges\n(black), section 151673", "Greys", edges=True)
pan(axs[3], mag, "full run (pre-smoothed): gradient magnitude (|gx|+|gy|)/2, SD units\ncolour clipped at 1st-99th pct; true edges black", "magma", edges=True, clip=True)
pan(axs[4], pmag, "pilot (unsmoothed): gradient magnitude (|gx|+|gy|)/2, SD units\ncolour clipped at 1st-99th pct; true edges black", "magma", edges=True, pxy=px[["s1", "s2"]].values, clip=True)
fig.suptitle(f"Fig 5B diagnostic, {sc}, interface {iface}, markers {gx}/{gy}", fontsize=9)
fig.savefig(W / "diagnostics/fig5b_interface_example.png", dpi=170, bbox_inches="tight")
```
