## Supplementary Data S1: StarTrail and Jetwork code, settings and summary tables for "The juxtaposition index J maps where spatial expression domains meet, with a spectral test for every gene pair": score.sbatch

```
#!/bin/bash
#SBATCH --job-name=st_score
#SBATCH --partition=batch
#SBATCH --array=0-4
#SBATCH --ntasks=1
#SBATCH --cpus-per-task=1
#SBATCH --mem=48G
#SBATCH --time=12:00:00
#SBATCH --output=logs/score_%A_%a.out
W="${WORK:?source config.env first}"
source $W/env_py.sh
export OMP_NUM_THREADS=1 OPENBLAS_NUM_THREADS=1 MKL_NUM_THREADS=1 PYTHONDONTWRITEBYTECODE=1
cd $BENCH_COPY/benchmarks/v3
MODES=(b2 m2 dlpfc_meas seqfish merfish)
python3.11 $W/score/score_startrail.py ${MODES[$SLURM_ARRAY_TASK_ID]}
```
