## Supplementary Data S1: StarTrail and Jetwork code, settings and summary tables for "The juxtaposition index J maps where spatial expression domains meet, with a spectral test for every gene pair": score_a5.sbatch

```
#!/bin/bash
#SBATCH --job-name=st_scoreA5
#SBATCH --partition=batch
#SBATCH --array=0-5
#SBATCH --ntasks=1
#SBATCH --cpus-per-task=1
#SBATCH --mem=48G
#SBATCH --time=12:00:00
#SBATCH --output=logs/scoreA5_%A_%a.out
# Amendment 5 scoring (simulated scenes only): b2 (Fig 4/S13), m2 (Fig 5B), merfish (Fig 5A) x {pre-smoothed, no pre-smoothing}; same code as score_startrail.py, run through the import-fix wrapper
W="${WORK:?source config.env first}"
source $W/env_py.sh
export OMP_NUM_THREADS=1 OPENBLAS_NUM_THREADS=1 MKL_NUM_THREADS=1 PYTHONDONTWRITEBYTECODE=1
cd $BENCH_COPY/benchmarks/v3
MODES=(b2 m2 merfish b2 m2 merfish); VERS=(smooth smooth smooth nosmooth nosmooth nosmooth)
ST_A5=${VERS[$SLURM_ARRAY_TASK_ID]} python3.11 $W/score/jx_import_fix_wrapper.py $W/score/score_startrail.py ${MODES[$SLURM_ARRAY_TASK_ID]}
```
