## Supplementary Data S1: StarTrail and Jetwork code, settings and summary tables for "The juxtaposition index J maps where spatial expression domains meet, with a spectral test for every gene pair": score_a5_pilot.py

```
"""Amendment 5 pilot scoring: B_ (Fig 5B, M2 beta 2 rep 0) and F_ (Fig 5A) pilot scenes, both versions (pre-smoothed / no pre-smoothing),
against the superseded fallback results and J on the same scenes. Edge scores / metrics identical to score_startrail.py (run_m2, run_merfish)."""
import os
import re, sys, gzip
from pathlib import Path
import numpy as np, pandas as pd
from scipy import io as sio
from sklearn.metrics import average_precision_score, roc_curve
W = Path(os.environ["WORK"]); EXP = W / "export"
RES = Path(os.environ["RESULTS"])
sys.path.insert(0, str(Path(os.environ["BENCH_COPY"]) / "benchmarks/v3")); sys.path.insert(0, str(Path(os.environ["FIG5A_RUN"])))
from bench_jaccard import interface_metrics
import heldout_benchmark as hb
from graph_j import spatial_graph
SCEN = list(hb.SCENARIOS)
SC = [l.split()[1] for l in open(W / "startrail_run/scenes_a5_pilot.txt")]
VER = {"smooth": "A5 pre-smoothed", "nosmooth": "A5 no pre-smoothing"}
DOUT = W / "diagnostics/a5_pilot"; DOUT.mkdir(exist_ok=True)

def load(base, sc, ids):
    g1, g2, Y = [], [], []
    for g in ids:
        d = pd.read_csv(base / sc / f"{g}.tsv.gz", sep="\t", usecols=["y", "g1", "g2"]); sd = d.y.std(); sd = sd if np.isfinite(sd) and sd > 0 else 1.0
        g1.append(d.g1.to_numpy() / sd); g2.append(d.g2.to_numpy() / sd); Y.append(d.y.to_numpy())
    return np.column_stack(g1), np.column_stack(g2), np.column_stack(Y)

def node_scores(g1, g2, x, y):
    return {"StarTrail signed": -(g1[:, x] * g1[:, y] + g2[:, x] * g2[:, y]),
            "StarTrail gradient magnitude": 0.5 * (np.hypot(g1[:, x], g2[:, x]) + np.hypot(g1[:, y], g2[:, y]))}

z = lambda M: (M - M.mean(0)) / M.std(0)
rows5b, rows5a, ver = [], [], []
for sc in SC:
    d = EXP / ("dlpfc_sim" if sc[0] == "B" else "merfish") / sc
    genes = pd.read_csv(d / "genes.csv"); edges = pd.read_csv(d / "edges.csv"); ids = genes.gene.tolist()
    for v, lab in VER.items():
        base = W / f"startrail_out_a5_{v}"
        g1, g2, Y = load(base, sc, ids)
        # input check (no pre-smoothing only): fitted y == the input J receives
        if v == "nosmooth":
            if sc[0] == "B":
                cnt = sio.mmread(gzip.open(d / "counts.mtx.gz")).toarray().T; lib = pd.read_csv(W / "export_a5/dlpfc_sim" / sc / "lib_real.csv").lib.to_numpy()
                ref = z(np.log1p(1e4 * cnt / lib[:, None]))
            else:
                sec, regime, rep = re.match(r"F_(.+)_(sparse|moderate)_r(\d+)$", sc).groups()
                g = pd.read_csv(hb.RESULTS / "geometry_coordinates.csv.gz"); g = g[g.section == sec][["x_mm", "y_mm"]].to_numpy()
                _, i0, j0 = spatial_graph(g); _, expr = hb.count_scenes(g, i0, j0, hb.COUNTS[regime], 202611220 + int(rep))
                ref = np.column_stack([expr[s][:, c] for s in SCEN for c in (0, 1)])
            ver.append(dict(scene=sc, max_abs_y_minus_manuscript_input=float(np.abs(Y - ref).max())))
        i, j = edges.i.to_numpy(), edges.j.to_numpy()
        if sc[0] == "B":
            _, s_, b, r = sc.split("_")
            for iface, gi in genes.groupby("interface", sort=False):
                truth = edges[f"truth_{iface}"].to_numpy().astype(bool)
                ia, ib = gi.index[gi.side == "a"].to_numpy(), gi.index[gi.side == "b"].to_numpy()
                for x in ia:
                    for y in ib:
                        for name, val in node_scores(g1, g2, x, y).items():
                            res = interface_metrics(0.5 * (val[i] + val[j]), truth)
                            if res is not None: rows5b.append(dict(scene=sc, unit=int(s_), version=lab, method=name, **res))
        else:
            mask = edges.truth.to_numpy().astype(bool)
            jt = np.concatenate((mask, np.zeros(len(i) * 5, bool))); named_truth = np.r_[True, np.zeros(5, bool)]
            for name in ("StarTrail signed", "StarTrail gradient magnitude"):
                scs = [0.5 * (node_scores(g1, g2, 2 * k, 2 * k + 1)[name][i] + node_scores(g1, g2, 2 * k, 2 * k + 1)[name][j]) for k in range(6)]
                full = np.concatenate(scs); fpr, rec, _ = roc_curve(jt, full)
                rows5a.append(dict(scene=sc, version=lab, method=name, ap=average_precision_score(jt, full), recall1=rec[fpr <= .01].max(),
                                   iface_ap=average_precision_score(named_truth, [s[mask].mean() for s in scs])))
pd.DataFrame(ver).to_csv(DOUT / "input_check.csv", index=False)
print("input check (A5 no-smoothing y vs manuscript input, max abs):"); print(pd.DataFrame(ver).to_string(index=False))

# ------- Fig 5B comparison: iou_at_T / ap, median over interfaces x gene pairs, per scene, beta 2 rep 0
n = pd.DataFrame(rows5b)
cur = {}
pub = pd.read_csv(RES / "fig5b_jaccard_m2_semisynthetic.csv.gz")
old = {"old fallback, pre-smoothed (frozen)": pd.read_csv(RES / "startrail_rows/fig5b_m2.csv.gz"),
       "old fallback, no pre-smoothing": pd.read_csv(RES / "startrail_rows_nosmooth/fig5b_m2.csv.gz")}
tab = []
for sc in sorted(n.scene.unique()):
    sec = int(sc.split("_")[1])
    for m in ("StarTrail signed", "StarTrail gradient magnitude"):
        for lab in VER.values():
            q = n[(n.scene == sc) & (n.version == lab) & (n.method == m)]; tab.append(dict(scene=sc, method=m, version=lab, iou_at_T=q.iou_at_T.median(), ap=q.ap.median(), n=len(q)))
        for lab, o in old.items():
            q = o[(o.unit == sec) & (o.beta == 2.0) & (o.rep == 0) & (o.method == m)]; tab.append(dict(scene=sc, method=m, version=lab, iou_at_T=q.iou_at_T.median(), ap=q.ap.median(), n=len(q)))
    q = pub[(pub.unit == sec) & (pub.beta == 2.0) & (pub.rep == 0) & (pub.method == "J_local_lazy4_ridge1")]
    tab.append(dict(scene=sc, method="J_local_lazy4_ridge1", version="J (published)", iou_at_T=q.iou_at_T.median(), ap=q.ap.median(), n=len(q)))
T5b = pd.DataFrame(tab); T5b.to_csv(DOUT / "fig5b_pilot_scene_medians.csv", index=False)
print("\nFig 5B pilot (beta 2, rep 0): per-scene median IoU at true interface size [AP]"); 
P = T5b.pivot_table(index=["method", "version"], columns="scene", values="iou_at_T"); P["mean"] = P.mean(1); print(P.round(3).to_string())
P2 = T5b.pivot_table(index=["method", "version"], columns="scene", values="ap"); P2["mean"] = P2.mean(1); print("\nAP"); print(P2.round(3).to_string())

# ------- Fig 5A comparison
a = pd.DataFrame(rows5a); tab = []
for sc in sorted(a.scene.unique()):
    sec, regime, rep = re.match(r"F_(.+)_(sparse|moderate)_r(\d+)$", sc).groups(); rep = int(rep)
    for _, r in a[a.scene == sc].iterrows(): tab.append(dict(scene=sc, method=r.method, version=r.version, ap=r.ap, recall1=r.recall1, iface_ap=r.iface_ap))
    for lab, p in {"old fallback, frozen (min_sep, degenerate)": RES / "startrail_rows/fig5a_local.csv.gz", "old fallback, step variant": RES / "startrail_rows_variant/fig5a_local.csv.gz", "old fallback, no pre-smoothing": RES / "startrail_rows_nosmooth/fig5a_local.csv.gz"}.items():
        o = pd.read_csv(p); o = o[(o.section == sec) & (o.regime == regime) & (o.replicate == rep)]
        for _, r in o.iterrows(): tab.append(dict(scene=sc, method=r.method, version=lab, ap=r.average_precision, recall1=r.recall_at_1pct_fpr, iface_ap=r.supplied_interface_ap))
    h = pd.read_csv(FS := W / "merfish_meas/fig5a_s12/results/heldout/heldout_replicates.csv"); h = h[(h.section == sec) & (h.regime == regime) & (h.replicate == rep) & (h.diffusion_steps == 4) & h.method.isin(["j_regularized", "signed_gradient"])]
    for _, r in h.iterrows(): tab.append(dict(scene=sc, method=r.method, version="J / published (scale 4)", ap=r.average_precision, recall1=r.recall_at_1pct_fpr, iface_ap=r.supplied_interface_ap))
T5a = pd.DataFrame(tab); T5a.to_csv(DOUT / "fig5a_pilot_scenes.csv", index=False)
print("\nFig 5A pilot (3 scenes): mean over scenes of AP / recall@1%FPR / interface AP")
print(T5a.groupby(["method", "version"])[["ap", "recall1", "iface_ap"]].mean().round(4).to_string())
```
