## Supplementary Data S1: StarTrail and Jetwork code, settings and summary tables for "The juxtaposition index J maps where spatial expression domains meet, with a spectral test for every gene pair": score_startrail.py

```
"""Step 6: score the frozen StarTrail gradients with the manuscript's own evaluation code.

Only the two pre-declared StarTrail scores are computed (startrail_settings.json):
  pair tasks : 'StarTrail'                         = -2 sum(gx.gy) / sum(|gx|^2 + |gy|^2)   (natural sign)
  edge tasks : 'StarTrail signed'                  = -gx.gy, averaged over the two edge endpoints
               'StarTrail gradient magnitude'      = (|gx| + |gy|)/2, averaged over the two endpoints
Gradients are divided by the SD of the GP input (column y of each fit file).
Existing-method numbers are never recomputed here except where the manuscript code needs them to build a
set-based metric (Fig 6 top-1% sets); those are checked against the published tables.

usage: python score_startrail.py <mode>   mode in b2 | m2 | dlpfc_meas | seqfish | merfish
Writes ST-only rows to WORK/results/startrail_rows/<name>.csv.gz
"""
import os, sys, re, time
from pathlib import Path
import numpy as np, pandas as pd
from scipy import sparse
from sklearn.metrics import roc_auc_score, average_precision_score, roc_curve

W = Path(os.environ["WORK"])
RES = Path(os.environ["RESULTS"])
BM = Path(os.environ["BENCH_COPY"])
sys.path.insert(0, str(BM / "benchmarks/v3"))
# post hoc variants: ST_VARIANT=1 -> amendment 3 (single-cell step); ST_NOSMOOTH=1 -> amendment 4 (no pre-smoothing)
VARIANT = os.environ.get("ST_VARIANT") == "1"
NOSMOOTH = os.environ.get("ST_NOSMOOTH") == "1"
A5 = os.environ.get("ST_A5")  # Amendment 5: "smooth" | "nosmooth" -> startrail_out_a5_<v>, results/startrail_rows_a5_<v> (simulated modes b2, m2, merfish only)
_sfx = f"_a5_{A5}" if A5 else "_nosmooth" if NOSMOOTH else "_variant" if VARIANT else ""
assert A5 in (None, "smooth", "nosmooth")
OUT, EXP = W / f"startrail_out{_sfx}", W / "export"
RES = RES / f"startrail_rows{_sfx}"; RES.mkdir(parents=True, exist_ok=True)
JR = Path(os.environ["J_BENCH"])
PUB = JR / "results/v3"
V5 = JR / "revisions/v5_2026-11-22_104348_EST/results"
GH = Path(os.environ["GH_LARGE"])

PAIR = "StarTrail"
EDGE_S, EDGE_M = "StarTrail signed", "StarTrail gradient magnitude"
T0 = time.time()


def log(*a):
    print(f"[{time.time() - T0:6.0f}s]", *a, flush=True)


def load_grads(scene, ids):
    """(n, p) arrays g1, g2, each column divided by the SD of that gene's GP input."""
    g1, g2 = [], []
    for g in ids:
        d = pd.read_csv(OUT / scene / f"{g}.tsv.gz", sep="\t", usecols=["y", "g1", "g2"])
        sd = d["y"].std()
        sd = sd if np.isfinite(sd) and sd > 0 else 1.0
        g1.append(d["g1"].to_numpy() / sd); g2.append(d["g2"].to_numpy() / sd)
    return np.column_stack(g1), np.column_stack(g2)


def st_pair(g1, g2):
    c = g1.T @ g1 + g2.T @ g2
    e = np.diag(c)
    den = e[:, None] + e[None, :]
    return np.divide(-2 * c, den, out=np.zeros_like(c), where=den > 0)


def edge_node_scores(g1, g2, x, y):
    dot = g1[:, x] * g1[:, y] + g2[:, x] * g2[:, y]
    mag = 0.5 * (np.hypot(g1[:, x], g2[:, x]) + np.hypot(g1[:, y], g2[:, y]))
    return {EDGE_S: -dot, EDGE_M: mag}


def save(df, name):
    df.to_csv(RES / f"{name}.csv.gz", index=False)
    log("wrote", name, len(df))


# ============================================================================ Fig 4 / S13: B2
def run_b2():
    from bench_dlpfc import RANK
    from bench_gold_accuracy import three_aucs
    rows = []
    scenes = sorted(p.name for p in (EXP / "dlpfc_sim").iterdir() if p.name.startswith("A_"))
    for sc in scenes:
        genes = pd.read_csv(EXP / "dlpfc_sim" / sc / "genes.csv")
        g1, g2 = load_grads(sc, genes.gene)
        S = st_pair(g1, g2)
        iu, ju = np.triu_indices(len(genes), k=1)
        rk = genes.layer.map(RANK).to_numpy(); dist = np.abs(rk[iu] - rk[ju])
        _, s, b, r = sc.split("_")
        rows.append(dict(section=s, beta=float(b[1:]), rep=int(r[1:]), method=PAIR,
                         **three_aucs(S[iu, ju], dist == 1, dist >= 2, dist == 0)))
    save(pd.DataFrame(rows), "fig4_b2")


# ============================================================================ Fig 5B: M2
def run_m2():
    from bench_jaccard import interface_metrics
    rows = []
    scenes = sorted(p.name for p in (EXP / "dlpfc_sim").iterdir() if p.name.startswith("B_"))
    for sc in scenes:
        d = EXP / "dlpfc_sim" / sc
        genes = pd.read_csv(d / "genes.csv"); edges = pd.read_csv(d / "edges.csv")
        g1, g2 = load_grads(sc, genes.gene)
        i, j = edges.i.to_numpy(), edges.j.to_numpy()
        _, s, b, r = sc.split("_")
        for iface, gi in genes.groupby("interface", sort=False):
            truth = edges[f"truth_{iface}"].to_numpy().astype(bool)
            ia, ib = gi.index[gi.side == "a"].to_numpy(), gi.index[gi.side == "b"].to_numpy()
            for x in ia:
                for y in ib:
                    for name, v in edge_node_scores(g1, g2, x, y).items():
                        res = interface_metrics(0.5 * (v[i] + v[j]), truth)
                        if res is not None:
                            rows.append(dict(dataset="DLPFC_semisynthetic", unit=s, interface=iface, beta=float(b[1:]),
                                             rep=int(r[1:]), gene_x=int(gi.k[x]), gene_y=3 + int(gi.k[y]),
                                             method=name, **res))
        if len(rows) % 5000 < 60:
            log("m2", sc, len(rows))
    save(pd.DataFrame(rows), "fig5b_m2")


# ============================================================================ pair-file metrics (Fig 8, Fig 9)
def metric_rows(pf, score):
    """benchmark_region.metric_rows for one score column named 'score' (same budget/tie rule)."""
    rows = []
    for task, controls in {"touch_apart": ("apart",), "touch_same": ("same",),
                           "touch_apart_or_same": ("same", "apart")}.items():
        df = pf[pf.pair_class.isin(("touch",) + controls)]
        target = (df.pair_class == "touch").to_numpy()
        if np.unique(target).size < 2:
            continue
        s = df[score].to_numpy()
        assert np.isfinite(s).all()
        budget = int(np.ceil(0.2 * len(s)))
        cut = np.partition(s, len(s) - budget)[len(s) - budget]
        above, tie = s > cut, s == cut
        tp = target[above].sum() + target[tie].mean() * (budget - above.sum())
        rows.append(dict(design=df.design.iloc[0], unit=df.unit.iloc[0], tissue=df.tissue.iloc[0], method=PAIR,
                         task=task, n_pos=int(target.sum()), n_neg=int((~target).sum()), prevalence=target.mean(),
                         budget=budget, auroc=roc_auc_score(target, s), ap=average_precision_score(target, s),
                         jaccard_20=tp / (budget + target.sum() - tp)))
    return rows


def symbol_map(gu, sym_col="symbol"):
    """symbol -> gene_id among requested genes; ambiguous symbols are returned as lists."""
    m = {}
    for g, s in zip(gu.gene_id, gu[sym_col]):
        m.setdefault(s, []).append(g)
    return m


def score_pairfile(path, gu, S, col, layer_cols=None):
    pf = pd.read_csv(path, dtype={"unit": str})
    sm = symbol_map(gu)
    def ids(names, layers=None):
        out = []
        for k, n in enumerate(names):
            c = sm[n]
            if len(c) > 1 and layers is not None:
                lab = gu.set_index("gene_id").marker_layer
                c = [g for g in c if lab[g] == layers[k]]
            assert len(c) == 1, (n, c)
            out.append(col[c[0]])
        return np.array(out)
    lx = pf.layer_x.to_numpy() if layer_cols else None
    ly = pf.layer_y.to_numpy() if layer_cols else None
    ix, iy = ids(pf.gene_x, lx), ids(pf.gene_y, ly)
    pf["score"] = S[ix, iy]
    return pf, metric_rows(pf, "score")


# ============================================================================ DLPFC measured
def run_dlpfc_meas():
    from datasets import load_dlpfc, lognorm, SECTIONS, DONOR, LAYER_ORDER
    from bench_dlpfc import RANK, MIN_SPOTS
    from bench_gold_accuracy import three_aucs, method_scores
    from bench_jaccard import (interface_metrics, donor_panels, top_set, jac, jaccard_auc_matrix, SERIAL, DISTANT,
                               TOP_FRAC)
    from common import jx, hex_xy
    from gold import GoldStandards
    b1, m1, f89, sets, rows4, timing = [], [], [], {}, [], []
    panels, genes0 = donor_panels()
    log("panels")
    for s in SECTIONS:
        sc = f"M_{s}"
        gu = pd.read_csv(EXP / "dlpfc_meas" / sc / "genes_used.csv", keep_default_na=False)
        counts, genes, meta = load_dlpfc(s)
        assert (genes == genes0).all()
        ids = list(gu.gene_id); col = {g: k for k, g in enumerate(ids)}
        g1, g2 = load_grads(sc, ids)
        S = st_pair(g1, g2)
        graph = jx.visium_graph(meta.array_row.values, meta.array_col.values)
        up = sparse.triu(graph, k=1).tocoo(); ei, ej = up.row, up.col
        lay = meta.layer.values
        xall = lognorm(counts)
        present = [l for l in LAYER_ORDER if (lay == l).sum() >= MIN_SPOTS]
        mk = {l: gu[gu.marker_layer == l] for l in present}
        mk = {l: v for l, v in mk.items() if len(v)}
        # ---- Fig 4 observed (B1, K = 10)
        gids = np.concatenate([mk[l].gene_id.to_numpy() for l in mk]); glay = np.concatenate([[l] * len(mk[l]) for l in mk])
        gidx = np.concatenate([mk[l].gene_index.to_numpy() for l in mk])
        keep = xall[:, gidx].toarray().std(axis=0) > 0
        gids, glay = gids[keep], glay[keep]
        sel = np.array([col[g] for g in gids])
        iu, ju = np.triu_indices(len(sel), k=1)
        rk = np.array([RANK[l] for l in glay]); dist = np.abs(rk[iu] - rk[ju])
        b1.append(dict(section=s, donor=DONOR[s], K=10, method=PAIR,
                       **three_aucs(S[np.ix_(sel, sel)][iu, ju], dist == 1, dist >= 2, dist == 0)))
        # ---- Fig 8 / 9 pair files (B1)
        pf, mr = score_pairfile(next(V5.glob(f"B1_{s}_pairs_*.csv.gz")), gu, S, col, layer_cols=True)
        f89 += mr
        # ---- Fig 5C DLPFC (M1)
        for a_l, b_l in zip(LAYER_ORDER[:-1], LAYER_ORDER[1:]):
            if a_l not in mk or b_l not in mk:
                continue
            ga, gb = mk[a_l], mk[b_l]
            idx = np.r_[ga.gene_index.to_numpy(), gb.gene_index.to_numpy()]
            x = xall[:, idx].toarray(); ok = x.std(axis=0) > 0
            pa = [k for k in range(len(ga)) if ok[k]]; pb = [len(ga) + k for k in range(len(gb)) if ok[len(ga) + k]]
            gid = np.r_[ga.gene_id.to_numpy(), gb.gene_id.to_numpy()]
            sym = np.r_[ga.symbol.to_numpy(), gb.symbol.to_numpy()]
            truth = ((lay[ei] == a_l) & (lay[ej] == b_l)) | ((lay[ei] == b_l) & (lay[ej] == a_l))
            for p_ in pa:
                for q_ in pb:
                    for name, v in edge_node_scores(g1, g2, col[gid[p_]], col[gid[q_]]).items():
                        res = interface_metrics(0.5 * (v[ei] + v[ej]), truth)
                        if res is not None:
                            m1.append(dict(dataset="DLPFC", unit=s, interface=f"{a_l}|{b_l}", gene_x=sym[p_],
                                           gene_y=sym[q_], method=name, **res))
        # ---- Fig 6: top-1% sets on the donor panel
        pidx = panels[DONOR[s]]
        pid = [f"g{k}" for k in pidx]
        x = xall[:, pidx].toarray()
        gs = GoldStandards(hex_xy(meta.array_row.values, meta.array_col.values), graph)
        sc_ = method_scores(x, graph, gs)
        sc_["jaccard_auc_similarity"] = jaccard_auc_matrix(x)
        sc_["J1_concordant"] = -sc_["J1"]
        sc_["J2"] = jx.juxtaposition_matrix(x, graph, scale=2)
        sc_["J4"] = jx.juxtaposition_matrix(x, graph, scale=4)
        sel_p = np.array([col[g] for g in pid])
        sc_[PAIR] = S[np.ix_(sel_p, sel_p)]
        sets[s] = {k: top_set(v, TOP_FRAC) for k, v in sc_.items()}
        names = list(sc_)
        for a in range(len(names)):
            for b in range(a + 1, len(names)):
                rows4.append(dict(section=s, method_a=names[a], method_b=names[b],
                                  jaccard=jac(sets[s][names[a]], sets[s][names[b]])))
        log("dlpfc_meas", s)
    rows3 = []; npairs = 300 * 299 // 2; k = int(round(TOP_FRAC * npairs))
    for kind, prs in (("serial_10um", SERIAL), ("distant_300um", DISTANT)):
        for a, b in prs:
            for mth in sets[a]:
                rows3.append(dict(kind=kind, section_a=a, section_b=b, method=mth,
                                  jaccard=jac(sets[a][mth], sets[b][mth]), chance=k / (2 * npairs - k)))
    save(pd.DataFrame(b1), "fig4_b1_K10")
    save(pd.DataFrame(f89), "fig8_9_B1_metrics")
    save(pd.DataFrame(m1), "fig5c_m1_dlpfc")
    save(pd.DataFrame(rows3), "fig6_m3_recomputed_all_methods")
    save(pd.DataFrame(rows4), "fig6_m4_recomputed_all_methods")
    # ---- Fig 7 pairing time: all pairs of 4,000 genes, 3,611 spots, one thread
    rng = np.random.default_rng(1)
    a1, a2 = rng.normal(size=(3611, 4000)), rng.normal(size=(3611, 4000))
    ts = []
    for _ in range(3):
        t = time.perf_counter(); st_pair(a1, a2); ts.append(time.perf_counter() - t)
    save(pd.DataFrame([dict(genes=4000, spots=3611, threads=1, seconds_pairing=np.median(ts), repeats=str(np.round(ts, 3)))]),
         "fig7_pairing_time")


# ============================================================================ seqFISH
def run_seqfish():
    from datasets import load_seqfish
    from bench_seqfish import MIN_CELLS, SEED, contact_z, markers_loeo
    from bench_gold_accuracy import three_aucs, gaussian_knn8
    from bench_jaccard import interface_metrics
    from common import jx
    from scipy import stats
    expr, genes, meta = load_seqfish(); expr = expr.tocsr()
    types = sorted(meta.celltype_mapped_refined.unique())
    rng = np.random.default_rng(SEED)
    c1, c2, rho_rows, m1, f89 = [], [], [], [], []
    pub_c1 = pd.read_csv(PUB / "gold_c1_seqfish_contactz.csv").query("method=='J1'").set_index("embryo")
    pub_c2 = pd.read_csv(PUB / "gold_c2_seqfish_contactrate.csv").query("method=='J1'")
    for emb in sorted(meta.embryo.unique()):
        sc = f"S_{emb}"
        gu = pd.read_csv(EXP / "seqfish" / sc / "genes_used.csv", keep_default_na=False)
        ids = list(gu.gene_id); col = {g: k for k, g in enumerate(ids)}
        g1, g2 = load_grads(sc, ids); S = st_pair(g1, g2)
        gid_of = lambda idx: np.array([col[f"g{int(k)}"] for k in idx])
        m = (meta.embryo == emb).values; sub = meta[m]
        xy = sub[["x_global_affine", "y_global_affine"]].to_numpy(); lab = sub.celltype_mapped_refined.values
        graph = jx.spatial_graph(xy, neighbors=6)
        present = [t for t in types if (lab == t).sum() >= MIN_CELLS]
        z, _ = contact_z(graph, lab, present, rng)
        mk = markers_loeo(expr, genes, meta, emb, types)
        # ---- C1 (Fig 4 observed seqFISH)
        idx = np.concatenate([mk[t] for t in present]); typ = np.concatenate([[t] * len(mk[t]) for t in present])
        x = expr[m][:, idx].toarray(); keep = x.std(axis=0) > 0
        idx, typ = idx[keep], typ[keep]
        iu, ju = np.triu_indices(len(idx), k=1)
        ti = np.array([present.index(t) for t in typ]); zz = z[ti[iu], ti[ju]]; same = typ[iu] == typ[ju]
        touch, apart = ~same & (zz >= 3), ~same & (zz <= -3)
        sel = gid_of(idx)
        r = three_aucs(S[np.ix_(sel, sel)][iu, ju], touch, apart, same)
        pc = pub_c1.loc[emb]
        assert (int(touch.sum()), int(apart.sum()), int(same.sum())) == (pc.n_touch, pc.n_apart, pc.n_same), "C1 counts differ"
        c1.append(dict(embryo=emb, design="v2_contact_z", method=PAIR, n_touch=int(touch.sum()), n_apart=int(apart.sum()),
                       n_same=int(same.sum()), **r))
        # ---- Fig 8/9 pair files
        for design in ("C1", "C2"):
            _, mr = score_pairfile(next(V5.glob(f"{design}_{emb}_pairs_*.csv.gz")), gu, S, col)
            f89 += mr
        # ---- C2 (contact-rate design), line-for-line from bench_gold_accuracy.c_seqfish
        X = expr[m].toarray().astype(float)
        A8 = gaussian_knn8(xy)
        Z = (X - X.mean(0)) / np.where(X.std(0) > 0, X.std(0), 1.0)
        cts = lab
        uniq = [ct for ct, cnt in pd.Series(cts).value_counts().items() if cnt >= 100]
        ct_markers = {}
        for ct in uniq:
            diff = Z[cts == ct].mean(axis=0) - Z[cts != ct].mean(axis=0)
            top = np.argsort(diff)[::-1][:3]
            ct_markers[ct] = [int(i) for i in top if diff[i] > 1.0]
        coo = A8.tocoo(); cid = {ct: i for i, ct in enumerate(uniq)}
        cidv = np.array([cid.get(c, -1) for c in cts])
        ok = (cidv[coo.row] >= 0) & (cidv[coo.col] >= 0)
        contact = np.zeros((len(uniq), len(uniq)))
        np.add.at(contact, (cidv[coo.row[ok]], cidv[coo.col[ok]]), 1.0)
        nct = np.array([(cts == ct).sum() for ct in uniq], float)
        rate = contact / np.sqrt(np.outer(nct, nct))
        adj_set, sep_set, same_set = set(), set(), set()
        for i in range(len(uniq)):
            gi = ct_markers[uniq[i]]
            for a_i, g1_ in enumerate(gi):
                for g2_ in gi[a_i + 1:]:
                    same_set.add((min(g1_, g2_), max(g1_, g2_)))
            for j in range(i + 1, len(uniq)):
                gj = ct_markers[uniq[j]]
                target = adj_set if rate[i, j] >= 0.15 else sep_set if rate[i, j] <= 0.01 else None
                if target is None:
                    continue
                for g1_ in gi:
                    for g2_ in gj:
                        if g1_ != g2_:
                            target.add((min(g1_, g2_), max(g1_, g2_)))
        sep_set -= adj_set; same_set -= adj_set
        used = sorted({g for pr in adj_set | sep_set | same_set for g in pr} | {g for ct in uniq for g in ct_markers[ct]})
        pos = {g: k for k, g in enumerate(used)}
        Su = S[np.ix_(gid_of(used), gid_of(used))]
        for task, neg in (("touch_vs_apart", sep_set), ("touch_vs_apart_or_same", sep_set | same_set)):
            prs = list(adj_set) + list(neg)
            yt = np.r_[np.ones(len(adj_set)), np.zeros(len(neg))]
            i1 = np.array([pos[p[0]] for p in prs]); i2 = np.array([pos[p[1]] for p in prs])
            v = Su[i1, i2]; okv = np.isfinite(v)
            c2.append(dict(embryo=emb, design="contact_rate", task=task, method=PAIR, n_pos=len(adj_set), n_neg=len(neg),
                           auroc=roc_auc_score(yt[okv], v[okv])))
        rates, means = [], []
        for i in range(len(uniq)):
            for j in range(i + 1, len(uniq)):
                gi, gj = ct_markers[uniq[i]], ct_markers[uniq[j]]
                if not gi or not gj:
                    continue
                rates.append(rate[i, j])
                means.append(float(np.nanmean(Su[np.ix_([pos[g] for g in gi], [pos[g] for g in gj])])))
        rho, p = stats.spearmanr(rates, means)
        rho_rows.append(dict(embryo=emb, method=PAIR, n_type_pairs=len(rates), spearman_rho=rho, p=p))
        pc2 = pub_c2[(pub_c2.embryo == emb)]
        assert (len(adj_set), len(sep_set)) == tuple(pc2[pc2.task == "touch_vs_apart"][["n_pos", "n_neg"]].iloc[0]), "C2 counts differ"
        # ---- Fig 5C seqFISH (M1), line-for-line from bench_jaccard.m1_seqfish
        up = sparse.triu(graph, k=1).tocoo(); ei, ej = up.row, up.col
        xe = expr[m]
        for a in range(len(present)):
            for b in range(a + 1, len(present)):
                if z[a, b] < 3:
                    continue
                ta, tb = present[a], present[b]
                ga, gb = list(mk[ta]), list(mk[tb])
                if not ga or not gb:
                    continue
                idx = np.r_[ga, gb]
                x = xe[:, idx].toarray(); okx = x.std(axis=0) > 0
                pa = [k for k in range(len(ga)) if okx[k]]
                pb = [len(ga) + k for k in range(len(gb)) if okx[len(ga) + k] and idx[len(ga) + k] not in ga]
                if not pa or not pb:
                    continue
                truth = ((lab[ei] == ta) & (lab[ej] == tb)) | ((lab[ei] == tb) & (lab[ej] == ta))
                for p_ in pa:
                    for q_ in pb:
                        for name, v in edge_node_scores(g1, g2, col[f"g{int(idx[p_])}"], col[f"g{int(idx[q_])}"]).items():
                            res = interface_metrics(0.5 * (v[ei] + v[ej]), truth)
                            if res is not None:
                                m1.append(dict(dataset="seqFISH", unit=emb, interface=f"{ta}|{tb}", gene_x=genes[idx[p_]],
                                               gene_y=genes[idx[q_]], method=name, contact_z=z[a, b], **res))
        log("seqfish", emb)
    save(pd.DataFrame(c1), "fig4_c1")
    save(pd.DataFrame(c2), "fig8_c2_gold")
    save(pd.DataFrame(rho_rows), "fig4_c2_rho")
    save(pd.DataFrame(m1), "fig5c_m1_seqfish")
    save(pd.DataFrame(f89), "fig8_9_seqfish_metrics")


# ============================================================================ MERFISH (Fig 5A)
def run_merfish():
    SCEN = ["focal_opposed", "concordant", "unilateral", "staggered", "broad", "independent"]
    rows = []
    scenes = sorted(p.name for p in (EXP / "merfish").iterdir())
    for sc in scenes:
        mt = re.match(r"F_(.+)_(sparse|moderate)_r(\d+)$", sc)
        section, regime, rep = mt.group(1), mt.group(2), int(mt.group(3))
        d = EXP / "merfish" / sc
        genes = pd.read_csv(d / "genes.csv"); edges = pd.read_csv(d / "edges.csv")
        assert list(genes.scenario[::2]) == SCEN
        g1, g2 = load_grads(sc, genes.gene)
        i, j, mask = edges.i.to_numpy(), edges.j.to_numpy(), edges.truth.to_numpy().astype(bool)
        joint_truth = np.concatenate((mask, np.zeros(len(i) * (len(SCEN) - 1), dtype=bool)))
        named_truth = np.r_[True, np.zeros(len(SCEN) - 1, dtype=bool)]
        per = {EDGE_S: [], EDGE_M: []}
        for k in range(len(SCEN)):
            for name, v in edge_node_scores(g1, g2, 2 * k, 2 * k + 1).items():
                per[name].append(0.5 * (v[i] + v[j]))
        for name, scs in per.items():
            full = np.concatenate(scs)
            named = [s_[mask].mean() for s_ in scs]
            fpr, recall, _ = roc_curve(joint_truth, full)
            rows.append(dict(section=section, regime=regime, replicate=rep, diffusion_steps=np.nan, method=name,
                             prevalence=joint_truth.mean(), average_precision=average_precision_score(joint_truth, full),
                             recall_at_1pct_fpr=recall[fpr <= .01].max(),
                             supplied_interface_ap=average_precision_score(named_truth, named)))
        log("merfish", sc)
    save(pd.DataFrame(rows), "fig5a_local")


if __name__ == "__main__":
    {"b2": run_b2, "m2": run_m2, "dlpfc_meas": run_dlpfc_meas, "seqfish": run_seqfish, "merfish": run_merfish}[sys.argv[1]]()
    log("done", sys.argv[1])
```
