## Supplementary Data S1: StarTrail and Jetwork code, settings and summary tables for "The juxtaposition index J maps where spatial expression domains meet, with a spectral test for every gene pair": score_variant.sbatch

```
#!/bin/bash
#SBATCH --job-name=st_scorev
#SBATCH --partition=batch
#SBATCH --ntasks=1
#SBATCH --cpus-per-task=1
#SBATCH --mem=48G
#SBATCH --time=04:00:00
#SBATCH --output=logs/scorev_%j.out
# amendment 3 (single-cell step variant): score seqFISH and MERFISH, then the step diagnostic
W="${WORK:?source config.env first}"
source $W/env_py.sh
export OMP_NUM_THREADS=1 OPENBLAS_NUM_THREADS=1 MKL_NUM_THREADS=1 PYTHONDONTWRITEBYTECODE=1 ST_VARIANT=1
cd $BENCH_COPY/benchmarks/v3
python3.11 $W/score/score_startrail.py seqfish && python3.11 $W/score/score_startrail.py merfish && python3.11 $W/score/diag_step.py startrail_out_variant step_variant
```
