## Supplementary Data S1: StarTrail and Jetwork code, settings and summary tables for "The juxtaposition index J maps where spatial expression domains meet, with a spectral test for every gene pair": a5full_fitA.sbatch

```
#!/bin/bash
#SBATCH --job-name=st_fitA5A
#SBATCH --partition=batch
#SBATCH --array=0-209%40
#SBATCH --ntasks=1
#SBATCH --cpus-per-task=1
#SBATCH --mem=16G
#SBATCH --time=12:00:00
#SBATCH --output=logs/st_fitA5A_%A_%a.out
# Amendment 5 full fits: 14,472 simulated genes x 2 versions. Tasks 0-239 pre-smoothed, 240-479 no pre-smoothing; task k takes every 240th job of
# jobs_a5_full.csv (60-61 fits, ~5.5 min each, ~5.5 h). Resumable: existing gene outputs (including the 132 x 2 pilot fits, same settings) are skipped.
W="${WORK:?source config.env first}"
module load R/4.4.2-gfbf-2024a
export OMP_NUM_THREADS=1 OPENBLAS_NUM_THREADS=1 MKL_NUM_THREADS=1
T=$SLURM_ARRAY_TASK_ID; V=smooth; [ $T -ge 240 ] && { V=nosmooth; T=$((T-240)); }
Rscript $W/startrail_run/run_startrail_a5.R fit x $W/prep_a5_$V $W/startrail_out_a5_$V $W/startrail_run/jobs_a5_full.csv $T 240
```
