## Supplementary Data S1: StarTrail and Jetwork code, settings and summary tables for "The juxtaposition index J maps where spatial expression domains meet, with a spectral test for every gene pair": a5full_fitcheck.sbatch

```
#!/bin/bash
#SBATCH --job-name=st_fitA5chk
#SBATCH --partition=batch
#SBATCH --ntasks=1
#SBATCH --mem=8G
#SBATCH --time=01:00:00
#SBATCH --output=logs/fitA5chk_%j.out
# every gene of jobs_a5_full.csv must have an output file in both versions (the retry array has already run once); fail otherwise
W="${WORK:?source config.env first}"
source $W/env_py.sh
python3.11 - <<'PY'
import pandas as pd, sys, os
W="${WORK:?source config.env first}"; j=pd.read_csv(W+"/startrail_run/jobs_a5_full.csv"); bad=0
print("jobs", len(j), j.groupby("dataset").size().to_dict())
for v in ("smooth","nosmooth"):
    miss=[(s,g) for s,g in zip(j.scene,j.gene_id) if not os.path.exists(f"{W}/startrail_out_a5_{v}/{s}/{g}.tsv.gz")]
    print(v, "missing", len(miss), miss[:5]); bad+=len(miss)
sys.exit(1 if bad else 0)
PY
```
