## Supplementary Data S1: StarTrail and Jetwork code, settings and summary tables for "The juxtaposition index J maps where spatial expression domains meet, with a spectral test for every gene pair": a5full_lib.sbatch

```
#!/bin/bash
#SBATCH --job-name=st_libA5f
#SBATCH --partition=batch
#SBATCH --ntasks=1
#SBATCH --cpus-per-task=1
#SBATCH --mem=48G
#SBATCH --time=04:00:00
#SBATCH --output=logs/libA5f_%j.out
# Amendment 5 full: real library export for all 316 simulated scenes (252 DLPFC A_/B_, 64 MERFISH F_)
W="${WORK:?source config.env first}"
source $W/env_py.sh
export OMP_NUM_THREADS=1 PYTHONDONTWRITEBYTECODE=1
python3.11 $W/startrail_run/export_lib_a5.py $(awk '{print $2}' $W/startrail_run/scenes_sim.txt)
n=$(ls $W/export_a5/*/*/lib_real.csv | wc -l); echo "lib_real.csv written: $n (expect 316)"; [ $n -eq 316 ]
```
