## Supplementary Data S1: StarTrail and Jetwork code, settings and summary tables for "The juxtaposition index J maps where spatial expression domains meet, with a spectral test for every gene pair": a5full_prep.sbatch

```
#!/bin/bash
#SBATCH --job-name=st_prepA5f
#SBATCH --partition=batch
#SBATCH --array=0-31%32
#SBATCH --ntasks=1
#SBATCH --cpus-per-task=1
#SBATCH --mem=32G
#SBATCH --time=02:00:00
#SBATCH --output=logs/prepA5f_%A_%a.out
# Amendment 5 full prep: 316 scenes x 2 versions (tasks 0-15 pre-smoothed, 16-31 no pre-smoothing), scenes strided by 16; DONE scenes are skipped
W="${WORK:?source config.env first}"
module load R/4.4.2-gfbf-2024a
export OMP_NUM_THREADS=1 OPENBLAS_NUM_THREADS=1 MKL_NUM_THREADS=1
T=$SLURM_ARRAY_TASK_ID; V=smooth; [ $T -ge 16 ] && { V=nosmooth; T=$((T-16)); }
awk -v k=$T 'NR%16==k+1' $W/startrail_run/scenes_sim.txt | while read D SC; do
  Rscript $W/startrail_run/run_startrail_a5.R prep $W/export_a5/$D $W/prep_a5_$V $V $SC < /dev/null || echo "PREP FAILED $V $SC"
done
```
