## Supplementary Data S1: StarTrail and Jetwork code, settings and summary tables for "The juxtaposition index J maps where spatial expression domains meet, with a spectral test for every gene pair": a5full_prepchk.sbatch

```
#!/bin/bash
#SBATCH --job-name=st_prepA5fchk
#SBATCH --partition=batch
#SBATCH --ntasks=1
#SBATCH --cpus-per-task=1
#SBATCH --mem=32G
#SBATCH --time=02:00:00
#SBATCH --output=logs/prepA5fchk_%j.out
# the prep array swallows per-scene failures: verify DONE for every scene and version, retry missing once, fail if any remain
W="${WORK:?source config.env first}"
module load R/4.4.2-gfbf-2024a
export OMP_NUM_THREADS=1 OPENBLAS_NUM_THREADS=1 MKL_NUM_THREADS=1
miss=0
for V in smooth nosmooth; do while read D SC; do
  if [ ! -f $W/prep_a5_$V/$SC/DONE ]; then
    echo "retry prep $V $SC"; Rscript $W/startrail_run/run_startrail_a5.R prep $W/export_a5/$D $W/prep_a5_$V $V $SC < /dev/null
    [ -f $W/prep_a5_$V/$SC/DONE ] || { echo "STILL MISSING $V $SC"; miss=$((miss+1)); }
  fi
done < $W/startrail_run/scenes_sim.txt; done
echo "scenes still missing: $miss"; [ $miss -eq 0 ]
```
