## Supplementary Data S1: StarTrail and Jetwork code, settings and summary tables for "The juxtaposition index J maps where spatial expression domains meet, with a spectral test for every gene pair": convert.sbatch

```
#!/bin/bash
#SBATCH --job-name=st_conv
#SBATCH --partition=batch
#SBATCH --ntasks=1
#SBATCH --cpus-per-task=1
#SBATCH --mem=8G
#SBATCH --time=00:20:00
#SBATCH --output=logs/convert_%j.out
module load R/4.4.2-gfbf-2024a
Rscript $WORK/startrail_run/convert_seqfish_counts.R
```
