## Supplementary Data S1: StarTrail and Jetwork code, settings and summary tables for "The juxtaposition index J maps where spatial expression domains meet, with a spectral test for every gene pair": convert_seqfish_counts.R

```
# Convert the public raw seqFISH counts (Lohoff 2022; counts.Rds, metadata.Rds) to MatrixMarket for the Python exporter.
suppressPackageStartupMessages(library(Matrix))
src <- file.path(Sys.getenv("WORK"), "seqfish_counts_src")
cnt <- readRDS(file.path(src, "counts.Rds")); meta <- readRDS(file.path(src, "metadata.Rds"))
cat("counts class", class(cnt), "dim", dim(cnt), "\n")
writeLines(rownames(cnt), file.path(src, "counts_genes.txt")); writeLines(colnames(cnt), file.path(src, "counts_cells.txt"))
cnt <- as(cnt, "TsparseMatrix"); writeMM(cnt, file.path(src, "counts.mtx"))
cat("meta cols:", paste(colnames(meta), collapse=","), " rows", nrow(meta), "\n")
cat("max count", max(cnt@x), " non-integer entries", sum(cnt@x != round(cnt@x)), "\n")
```
