## Supplementary Data S1: StarTrail and Jetwork code, settings and summary tables for "The juxtaposition index J maps where spatial expression domains meet, with a spectral test for every gene pair": export.sbatch

```
#!/bin/bash
#SBATCH --job-name=st_export
#SBATCH --partition=batch
#SBATCH --array=0-27
#SBATCH --ntasks=1
#SBATCH --cpus-per-task=1
#SBATCH --mem=32G
#SBATCH --time=06:00:00
#SBATCH --output=logs/export_%A_%a.out
W="${WORK:?source config.env first}"
source $W/env_py.sh
export OMP_NUM_THREADS=1 OPENBLAS_NUM_THREADS=1 MKL_NUM_THREADS=1
SECS=(151507 151508 151509 151510 151669 151670 151671 151672 151673 151674 151675 151676)
cd $W/startrail_run; mkdir -p $W/export
k=$SLURM_ARRAY_TASK_ID
if   [ $k -lt 12 ]; then python3.11 export_full.py b2 ${SECS[$k]}
elif [ $k -lt 24 ]; then python3.11 export_full.py m2 ${SECS[$((k-12))]}
elif [ $k -eq 24 ]; then python3.11 export_full.py dlpfc_meas
elif [ $k -eq 25 ]; then python3.11 export_full.py seqfish
elif [ $k -eq 26 ]; then python3.11 export_full.py merfish
else echo "spare"; fi
```
