## Supplementary Data S1: StarTrail and Jetwork code, settings and summary tables for "The juxtaposition index J maps where spatial expression domains meet, with a spectral test for every gene pair": export_full.py

```
"""Step 3: export raw counts, coordinates, gene ids and truth labels for StarTrail, using the manuscript's own scene code.

Layout (WORK/export/<dataset>/<scene>/):
  counts.mtx.gz      genes x observations, raw integer counts (all genes of the scene; for measured data the full panel)
  gene_ids.txt       row names of counts (ids contain no '_' because Seurat rewrites '_' to '-')
  genes_requested.txt ids that will be fitted (scoring needs them)
  xy.csv             coordinates (DLPFC: full-resolution pixels; seqFISH: global affine; MERFISH: mm)
  scene_meta.csv     dataset, pre-smoothing radius and its rule, median nearest-neighbour distance
  genes.csv / spots.csv / edges.csv   truth and annotations
Modes: b2 <section> | m2 <section> | dlpfc_meas | seqfish | merfish
"""
import gzip, os, sys, time
from pathlib import Path
import numpy as np, pandas as pd
from scipy import sparse, io as sio
from scipy.spatial import cKDTree

W = Path(os.environ["WORK"])
RES = Path(os.environ["RESULTS"])
BM = Path(os.environ["BENCH_COPY"]); EXP = W / "export"
OLDRES = Path(os.environ["J_BENCH"]) / "results/v3"
GH = Path(os.environ["GH_LARGE"])
R_FACTOR = 3.65
mode = sys.argv[1]
if mode != "merfish":
    sys.path.insert(0, str(BM / "benchmarks/v3"))


def median_nn(xy):
    d, _ = cKDTree(xy).query(xy, k=2)
    return float(np.median(d[:, 1]))


def write_scene(d, counts_gs, gene_ids, xy, requested, meta, extras=None):
    """counts_gs: genes x obs sparse/dense integer matrix."""
    d.mkdir(parents=True, exist_ok=True)
    m = sparse.coo_matrix(counts_gs)
    tmp = d / "counts.mtx"
    sio.mmwrite(str(tmp), m, field="integer")
    with open(tmp, "rb") as f, gzip.open(d / "counts.mtx.gz", "wb", compresslevel=3) as g:
        g.write(f.read())
    tmp.unlink()
    (d / "gene_ids.txt").write_text("\n".join(gene_ids) + "\n")
    (d / "genes_requested.txt").write_text("\n".join(requested) + "\n")
    pd.DataFrame(xy, columns=["x", "y"]).to_csv(d / "xy.csv", index=False)
    pd.DataFrame([meta]).to_csv(d / "scene_meta.csv", index=False)
    for name, df in (extras or {}).items():
        df.to_csv(d / name, index=False)


def dlpfc_xy(meta):
    xy = meta[["pxl_row", "pxl_col"]].to_numpy(float)
    return xy


def dlpfc_meta(scene, dataset, xy):
    return dict(scene=scene, dataset=dataset, radius=500.0, radius_rule="500 full-resolution pixels (StarTrail tutorial)",
                median_nn=median_nn(xy), n_obs=len(xy), units="px")


# ----------------------------------------------------------------------------------- DLPFC simulated
def sim_common(s):
    from datasets import load_dlpfc
    from common import hex_xy, jx
    counts, _, meta = load_dlpfc(s)
    graph = jx.visium_graph(meta.array_row.values, meta.array_col.values)
    return counts, meta, graph, hex_xy(meta.array_row.values, meta.array_col.values), jx


def mode_b2(s):
    """Exact copy of bench_gold_accuracy.b2() (n_rep=5, betas 0.5/1/2, 10 markers per layer), exporting raw Poisson counts."""
    from scipy.linalg import cholesky
    from scipy.spatial.distance import cdist
    from bench_dlpfc import MIN_SPOTS, RANK, SEED
    from bench_gold_accuracy import three_aucs
    from datasets import LAYER_ORDER
    counts, meta, graph, xy_hex, jx = sim_common(s)
    sm = jx.smoother(graph)
    a = np.sqrt(3) * cdist(xy_hex, xy_hex) / 3.0
    lc = cholesky((1 + a) * np.exp(-a) + 1e-6 * np.eye(len(xy_hex)), lower=True, check_finite=False)
    del a
    lib = np.asarray(counts.sum(axis=1)).ravel().astype(float)
    rel = lib / lib.mean()
    present = [l for l in LAYER_ORDER if meta.layer.value_counts().get(l, 0) >= MIN_SPOTS]
    lay_of_gene = np.repeat(present, 10); p = len(lay_of_gene)
    ind = sm @ np.column_stack([(meta.layer.values == l).astype(float) for l in lay_of_gene])
    rng = np.random.default_rng([SEED, int(s)])
    iu, ju = np.triu_indices(p, k=1)
    rk = np.array([RANK[l] for l in lay_of_gene]); dist = np.abs(rk[iu] - rk[ju])
    adj, far, same = dist == 1, dist >= 2, dist == 0
    pub = pd.read_csv(OLDRES / "gold_b2_semisynthetic.csv", dtype={"section": str}).query("method=='J1' and section==@s")
    xy = dlpfc_xy(meta); ver = []
    for beta in (0.5, 1.0, 2.0):
        for rep in range(5):
            bg = 0.3 * (lc @ rng.normal(size=(len(xy_hex), p)))
            lam = rel[:, None] * np.exp(beta * ind + bg)
            lam *= 2.0 / lam.mean(axis=0, keepdims=True)
            y = rng.poisson(lam)
            x = np.log1p(1e4 * y / lib[:, None])
            r = three_aucs(jx.juxtaposition_matrix(x, graph, scale=1)[iu, ju], adj, far, same)
            ref = pub[(pub.beta == beta) & (pub.rep == rep)].iloc[0]
            ver.append(dict(section=s, beta=beta, rep=rep, **{k: abs(v - ref[k]) for k, v in r.items()}))
            ids = [f"g{k:03d}" for k in range(p)]
            scene = f"A_{s}_b{beta:g}_r{rep}"
            write_scene(EXP / "dlpfc_sim" / scene, sparse.csr_matrix(y.T), ids, xy, ids,
                        dlpfc_meta(scene, "DLPFC_sim", xy),
                        {"genes.csv": pd.DataFrame(dict(gene=ids, layer=lay_of_gene))})
    v = pd.DataFrame(ver); v.to_csv(EXP / f"verify_b2_{s}.csv", index=False)
    print("B2", s, "max |J1 AUROC diff vs published| =", v.iloc[:, 3:].to_numpy().max(), flush=True)


def mode_m2(s):
    """Exact copy of bench_jaccard.m2_semisynthetic() (betas 1/2/3, 2 reps, 3 markers per layer), exporting raw counts."""
    from bench_dlpfc import MIN_SPOTS, SEED
    from bench_jaccard import LocalMaps, interface_metrics
    from common import hex_xy
    from datasets import LAYER_ORDER
    from gold import GoldStandards
    counts, meta, graph, xy_hex, jx = sim_common(s)
    gs = GoldStandards(xy_hex, graph)
    lm = LocalMaps(graph, gs.W_liana, gs.W_sdm)
    sm = jx.smoother(graph); lay = meta.layer.values
    lib = np.asarray(counts.sum(axis=1)).ravel().astype(float); rel = lib / lib.mean()
    present = [l for l in LAYER_ORDER if (lay == l).sum() >= MIN_SPOTS]
    rng = np.random.default_rng([SEED, int(s), 7])
    pub = pd.read_csv(GH / "jaccard_m2_semisynthetic.csv.gz", dtype={"unit": str}).query("method=='J_local_s1_ridge1' and unit==@s")
    xy = dlpfc_xy(meta); ver = []
    for beta in (1.0, 2.0, 3.0):
        for rep in range(2):
            ys, gl, truths = [], [], {}
            for a_l, b_l in zip(LAYER_ORDER[:-1], LAYER_ORDER[1:]):
                if a_l not in present or b_l not in present:
                    continue
                ind = sm @ np.column_stack([(lay == a_l).astype(float)] * 3 + [(lay == b_l).astype(float)] * 3)
                lam = rel[:, None] * np.exp(beta * ind)
                lam *= 2.0 / lam.mean(axis=0, keepdims=True)
                y = rng.poisson(lam)
                x = np.log1p(1e4 * y / lib[:, None])
                truth = ((lay[lm.i] == a_l) & (lay[lm.j] == b_l)) | ((lay[lm.i] == b_l) & (lay[lm.j] == a_l))
                iface = f"{a_l}|{b_l}"
                pa_, pb_ = np.repeat(np.arange(3), 3), np.tile(np.arange(3, 6), 3)
                mp = lm.maps(x, pa_, pb_)["J_local_s1_ridge1"]
                for k, (p_, q_) in enumerate(zip(pa_, pb_)):
                    r = interface_metrics(mp[:, k], truth)
                    ref = pub[(pub.beta == beta) & (pub.rep == rep) & (pub.interface == iface) & (pub.gene_x == p_) & (pub.gene_y == q_)].iloc[0]
                    ver.append(dict(section=s, beta=beta, rep=rep, interface=iface, d_ap=abs(r["ap"] - ref.ap), d_iou=abs(r["iou_at_T"] - ref.iou_at_T)))
                ys.append(y)
                gl += [dict(interface=iface, side=side, layer=l, k=k) for side, l in (("a", a_l), ("b", b_l)) for k in range(3)]
                truths[iface] = truth
            y = np.hstack(ys); ids = [f"g{k:03d}" for k in range(y.shape[1])]
            g = pd.DataFrame(gl); g.insert(0, "gene", ids)
            edges = pd.DataFrame(dict(i=lm.i, j=lm.j, w=lm.w, **{f"truth_{k}": v for k, v in truths.items()}))
            scene = f"B_{s}_b{beta:g}_r{rep}"
            write_scene(EXP / "dlpfc_sim" / scene, sparse.csr_matrix(y.T), ids, xy, ids,
                        dlpfc_meta(scene, "DLPFC_sim", xy), {"genes.csv": g, "edges.csv": edges})
    v = pd.DataFrame(ver); v.to_csv(EXP / f"verify_m2_{s}.csv", index=False)
    print("M2", s, "max |J_local_s1_ridge1 diff vs published| ap", v.d_ap.max(), "iou", v.d_iou.max(), flush=True)


# ----------------------------------------------------------------------------------- DLPFC measured
def mode_dlpfc_meas():
    from bench_dlpfc import KS, layer_means, pair_frame, select_markers
    from bench_jaccard import donor_panels
    from datasets import DONOR, LAYER_ORDER, SECTIONS, load_dlpfc
    from common import jx
    t0 = time.time()
    means, genes_m = layer_means()
    panels, genes0 = donor_panels(top=300)
    print("panels done", time.time() - t0, flush=True)
    V5 = Path(os.environ["J_BENCH"]) / "revisions/v5_2026-11-22_104348_EST/results"
    rows = []
    for s in SECTIONS:
        counts, genes, meta = load_dlpfc(s)
        assert (genes == genes0).all() and (genes == genes_m).all()
        mk = select_markers(means, genes, DONOR[s], 10)
        present = [l for l in LAYER_ORDER if (meta.layer.values == l).sum() >= 30]
        idx, lay = pair_frame({l: mk[l] for l in present if len(mk[l])}, genes)
        use = {}
        for g, l in zip(idx, lay):
            use.setdefault(int(g), {})["marker_layer"] = l
        for g in panels[DONOR[s]]:
            use.setdefault(int(g), {})["panel300"] = True
        # Fig 9 B1 genes must be a subset of the K=10 markers
        p9 = pd.read_csv(next(V5.glob(f"B1_{s}_pairs_*.csv.gz")))
        names9 = set(p9.gene_x) | set(p9.gene_y)
        sym_use = {genes[g] for g, v in use.items() if "marker_layer" in v}
        gu = pd.DataFrame([dict(gene_id=f"g{g}", gene_index=g, symbol=genes[g], marker_layer=v.get("marker_layer", ""),
                                panel300=bool(v.get("panel300", False))) for g, v in sorted(use.items())])
        xy = dlpfc_xy(meta)
        ids = [f"g{k}" for k in range(len(genes))]
        sc = f"M_{s}"
        write_scene(EXP / "dlpfc_meas" / sc, counts.T.tocsr(), ids, xy, list(gu.gene_id),
                    dlpfc_meta(sc, "DLPFC_meas", xy),
                    {"genes_used.csv": gu, "spots.csv": meta[["array_row", "array_col", "layer"]].reset_index(drop=True)})
        rows.append(dict(section=s, n_spots=len(meta), n_genes_total=len(genes), n_requested=len(gu),
                         n_marker=int(sum("marker_layer" in v for v in use.values())), n_panel=len(panels[DONOR[s]]),
                         fig9_B1_genes=len(names9), fig9_not_in_markers=len(names9 - sym_use),
                         median_nn_px=median_nn(xy)))
        print("DLPFC", s, rows[-1], f"{time.time() - t0:.0f}s", flush=True)
    pd.DataFrame(rows).to_csv(EXP / "dlpfc_meas_summary.csv", index=False)


# ----------------------------------------------------------------------------------- seqFISH
def mode_seqfish():
    from bench_seqfish import MIN_CELLS, markers_loeo
    from datasets import load_seqfish
    src = W / "seqfish_counts_src"
    expr, genes, meta = load_seqfish(); expr = expr.tocsr()
    cg = [l.strip() for l in open(src / "counts_genes.txt")]
    cc = np.array([l.strip() for l in open(src / "counts_cells.txt")])
    assert list(genes) == cg, "gene order differs between exprs and raw counts"
    raw = sio.mmread(str(src / "counts.mtx")).tocsc()               # genes x all cells
    pos = pd.Series(np.arange(len(cc)), index=cc)
    cols = pos.reindex(meta.uniqueID.values).to_numpy()
    assert not np.isnan(cols).any(), "z2 cells missing from raw counts"
    raw = raw[:, cols.astype(int)].tocsr()                          # genes x z2 cells, same order as exprs/meta
    # the raw counts and the normalised matrix must have identical non-zero patterns
    a = (raw != 0).astype(np.int8); b = (expr.T.tocsr() != 0).astype(np.int8)
    assert (a != b).nnz == 0, "non-zero pattern of raw counts differs from exprs"
    # normalised value should be a monotone function of count within a cell
    c0 = raw[:, 0].toarray().ravel(); e0 = expr[0].toarray().ravel()
    ok = np.isfinite(e0) & (c0 > 0)
    print("alignment OK: nnz identical; corr(count, exprs) cell0 =", np.corrcoef(c0[ok], e0[ok])[0, 1], flush=True)
    types = sorted(meta.celltype_mapped_refined.unique())
    c1pairs = pd.read_csv(OLDRES / "seqfish_c_pairs.csv.gz")
    rows = []
    for emb in sorted(meta.embryo.unique()):
        m = (meta.embryo == emb).values; sub = meta[m]
        xy = sub[["x_global_affine", "y_global_affine"]].to_numpy(); lab = sub.celltype_mapped_refined.values
        present = [t for t in types if (lab == t).sum() >= MIN_CELLS]
        mk = markers_loeo(expr, genes, meta, emb, types)
        use = {}
        for t in present:
            for g in mk[t]:
                use.setdefault(int(g), set()).add("C1_M1_marker")
        X = expr[m].toarray().astype(float)
        Z = (X - X.mean(0)) / np.where(X.std(0) > 0, X.std(0), 1.0)
        for ct, cnt in pd.Series(lab).value_counts().items():
            if cnt >= 100:
                diff = Z[lab == ct].mean(0) - Z[lab != ct].mean(0)
                for i in np.argsort(diff)[::-1][:3]:
                    if diff[i] > 1.0:
                        use.setdefault(int(i), set()).add("C2_marker")
        gi = {g: i for i, g in enumerate(genes)}
        pe = c1pairs[c1pairs.embryo == emb]
        for g in set(pe.gene_x) | set(pe.gene_y):
            use.setdefault(gi[g], set()).add("fig9_C1")
        gu = pd.DataFrame([dict(gene_id=f"g{g}", gene_index=g, symbol=genes[g], usage="|".join(sorted(v))) for g, v in sorted(use.items())])
        ids = [f"g{k}" for k in range(len(genes))]
        r = R_FACTOR * median_nn(xy)
        sc = f"S_{emb}"
        write_scene(EXP / "seqfish" / sc, raw[:, np.where(m)[0]], ids, xy, list(gu.gene_id),
                    dict(scene=sc, dataset="seqFISH", radius=r, radius_rule="3.65 x median nearest-neighbour distance",
                         median_nn=median_nn(xy), n_obs=len(xy), units="global_affine"),
                    {"genes_used.csv": gu, "spots.csv": sub[["uniqueID", "celltype_mapped_refined"]].reset_index(drop=True)})
        rows.append(dict(embryo=emb, n_cells=int(m.sum()), n_genes=len(genes), n_requested=len(gu), radius=r))
        print("seqFISH", emb, rows[-1], flush=True)
    pd.DataFrame(rows).to_csv(EXP / "seqfish_summary.csv", index=False)


# ----------------------------------------------------------------------------------- MERFISH
def mode_merfish():
    F = Path(os.environ["FIG5A_RUN"])
    sys.path.insert(0, str(F)); os.chdir(F)
    import heldout_benchmark as hb
    from graph_j import spatial_graph
    from scipy.stats import poisson
    pts = pd.read_csv(F / "results/heldout/geometry_coordinates.csv.gz")
    maxdiff = 0.0
    for section, table in pts.groupby("section", sort=True):
        xy = table[["x_mm", "y_mm"]].to_numpy()
        adjacency, i, j = spatial_graph(xy)
        r = R_FACTOR * median_nn(xy)
        for regime, base in hb.COUNTS.items():
            for rep in range(hb.REPLICATES):
                seed = 202611220 + rep
                mask, ref = hb.count_scenes(xy, i, j, base, seed)
                counts_all = _count_scene_counts(xy, i, j, base, seed, poisson)
                cols, ids = [], []
                for k, name in enumerate(hb.SCENARIOS):
                    for side in (0, 1):
                        cols.append(counts_all[name][:, side]); ids.append(f"S{k}{'xy'[side]}")
                    expressed = np.log1p(counts_all[name] / counts_all["_exposure"][:, None])
                    z = (expressed - expressed.mean(axis=0)) / expressed.std(axis=0)
                    maxdiff = max(maxdiff, float(np.abs(z - ref[name]).max()))
                Y = np.column_stack(cols)
                scene = f"F_{section}_{regime}_r{rep}"
                write_scene(EXP / "merfish" / scene, sparse.csr_matrix(Y.T.astype(np.int64)), ids, xy, ids,
                            dict(scene=scene, dataset="MERFISH", radius=r, radius_rule="3.65 x median nearest-neighbour distance",
                                 median_nn=median_nn(xy), n_obs=len(xy), units="mm"),
                            {"genes.csv": pd.DataFrame(dict(gene=ids, scenario=[n for n in hb.SCENARIOS for _ in (0, 1)], side=list("xy" * 6))),
                             "edges.csv": pd.DataFrame(dict(i=i, j=j, truth=mask))})
        print("MERFISH", section, "max |regenerated z - heldout_benchmark z| so far", maxdiff, flush=True)
    print("MERFISH counts reproduce heldout_benchmark.count_scenes: max abs diff", maxdiff)


def _count_scene_counts(xy, i, j, count_level, seed, poisson):
    """Line-for-line copy of heldout_benchmark.count_scenes, returning raw counts (and exposure) instead of z-scores."""
    position = (xy - np.median(xy, axis=0)) / np.std(xy, axis=0)
    x, y = position.T
    rng = np.random.default_rng(seed)
    phase = rng.uniform(-np.pi, np.pi); offset = rng.uniform(-.22, .22)
    normal = x - offset - .22 * np.sin(2.7 * y + phase)
    window = np.exp(-0.42 * y**4)
    change = 1.0 * window * np.sign(normal); shifted = 1.0 * window * np.sign(normal - .55)
    broad = .80 * np.tanh(normal / .65)
    pattern_x = .33*np.sin(2.1*y + phase) + .28*np.cos(1.7*x + .5)
    pattern_y = .27*np.cos(1.8*y + phase) + .21*np.sin(2.4*x - .5)
    alternatives = {'focal_opposed': (change, -change), 'concordant': (change, change),
                    'unilateral': (change, 0.35*np.sin(2*y + .7*phase)), 'staggered': (change, -shifted),
                    'broad': (broad, -broad), 'independent': (0.65*np.sin(1.2*x - 3.3*y), 0.65*np.cos(2.9*x + 1.6*y))}
    exposure = np.exp(.30*rng.normal(size=len(x)) + .20*np.sin(1.7*y))
    gamma = rng.gamma(7, 1/7, size=(len(x), 2))
    uniforms = rng.uniform(size=(len(x), 2))
    out = {"_exposure": exposure}
    for name, (sx, sy) in alternatives.items():
        mu = count_level * exposure[:, None] * np.exp(np.column_stack([sx + pattern_x, sy + pattern_y]))
        out[name] = poisson.ppf(uniforms, mu * gamma)
    return out


if __name__ == "__main__":
    {"b2": lambda: mode_b2(sys.argv[2]), "m2": lambda: mode_m2(sys.argv[2]), "dlpfc_meas": mode_dlpfc_meas,
     "seqfish": mode_seqfish, "merfish": mode_merfish}[mode]()
```
