## Supplementary Data S1: StarTrail and Jetwork code, settings and summary tables for "The juxtaposition index J maps where spatial expression domains meet, with a spectral test for every gene pair": export_lib_a5.py

```
"""Amendment 5: real library per observation for simulated scenes -> export_a5/<dataset>/<scene>/ (symlinks to the original export files + lib_real.csv + lib_scale.txt).
usage: python export_lib_a5.py <scene> [<scene> ...]    (A_/B_ scenes: DLPFC real per-spot library; F_ scenes: oracle exposure of heldout_benchmark)"""
import os, re, sys
from pathlib import Path
import numpy as np, pandas as pd
W = Path(os.environ["WORK"]); EXP = W / "export"; OUT = W / "export_a5"
scenes = sys.argv[1:]
src = open(W / "startrail_run/export_full.py").read()
ns = {"np": np}
exec(src[src.index("def _count_scene_counts"):src.index('if __name__ == "__main__"')], ns)
def link(dset, sc):
    d = OUT / dset / sc; d.mkdir(parents=True, exist_ok=True)
    for f in (EXP / dset).joinpath(sc).iterdir():
        t = d / f.name
        if not t.exists(): t.symlink_to(f.resolve())
    return d
dl = [s for s in scenes if s[0] in "AB"]
if dl:
    BM = Path(os.environ["BENCH_COPY"]); sys.path.insert(0, str(BM / "benchmarks/v3"))
    from datasets import load_dlpfc
    cache = {}
    for sc in dl:
        sec = sc.split("_")[1]
        if sec not in cache: cache[sec] = load_dlpfc(sec)
        counts, _, meta = cache[sec]
        lib = np.asarray(counts.sum(axis=1)).ravel().astype(float)
        xy = pd.read_csv(EXP / "dlpfc_sim" / sc / "xy.csv").values
        assert np.allclose(xy, meta[["pxl_row", "pxl_col"]].to_numpy(float)) and (lib > 0).all(), sc
        d = link("dlpfc_sim", sc); pd.DataFrame({"lib": lib}).to_csv(d / "lib_real.csv", index=False); (d / "lib_scale.txt").write_text("10000\n")
        print(sc, len(lib), lib.min(), lib.mean(), flush=True)
fm = [s for s in scenes if s[0] == "F"]
if fm:
    from scipy.stats import poisson
    F = Path(os.environ["FIG5A_RUN"]); sys.path.insert(0, str(F)); os.chdir(F)
    import heldout_benchmark as hb
    from graph_j import spatial_graph
    pts = pd.read_csv(F / "results/heldout/geometry_coordinates.csv.gz")
    for sc in fm:
        sec, regime, rep = re.match(r"F_(.+)_(sparse|moderate)_r(\d+)$", sc).groups()
        xy = pts[pts.section == sec][["x_mm", "y_mm"]].to_numpy()
        assert np.allclose(xy, pd.read_csv(EXP / "merfish" / sc / "xy.csv").values)
        _, i, j = spatial_graph(xy)
        c = ns["_count_scene_counts"](xy, i, j, hb.COUNTS[regime], 202611220 + int(rep), poisson)
        d = link("merfish", sc); pd.DataFrame({"lib": c["_exposure"]}).to_csv(d / "lib_real.csv", index=False); (d / "lib_scale.txt").write_text("1\n")
        print(sc, len(xy), c["_exposure"].min(), c["_exposure"].mean(), flush=True)
```
