## Supplementary Data S1: StarTrail and Jetwork code, settings and summary tables for "The juxtaposition index J maps where spatial expression domains meet, with a spectral test for every gene pair": export_lib_a5_pilot.sbatch

```
#!/bin/bash
#SBATCH --job-name=st_libA5
#SBATCH --partition=batch
#SBATCH --ntasks=1
#SBATCH --cpus-per-task=1
#SBATCH --mem=32G
#SBATCH --time=01:00:00
#SBATCH --output=logs/libA5_%j.out
W="${WORK:?source config.env first}"
source $W/env_py.sh
export OMP_NUM_THREADS=1 PYTHONDONTWRITEBYTECODE=1
python3.11 $W/startrail_run/export_lib_a5.py B_151507_b2_r0 B_151669_b2_r0 B_151673_b2_r0 F_Zhuang-ABCA-3.012_moderate_r0 F_Zhuang-ABCA-4.002_moderate_r0 F_Zhuang-ABCA-3.012_sparse_r0
```
