## Supplementary Data S1: StarTrail and Jetwork code, settings and summary tables for "The juxtaposition index J maps where spatial expression domains meet, with a spectral test for every gene pair": fit_a5_pilot.sbatch

```
#!/bin/bash
#SBATCH --job-name=st_fitA5
#SBATCH --partition=batch
#SBATCH --array=0-263%19
#SBATCH --ntasks=1
#SBATCH --cpus-per-task=1
#SBATCH --mem=16G
#SBATCH --time=04:00:00
#SBATCH --output=logs/fitA5_%A_%a.out
# Amendment 5 pilot fits: 132 genes x 2 versions, one fit per task (tasks 0-131 pre-smoothed, 132-263 no pre-smoothing), resumable
W="${WORK:?source config.env first}"
module load R/4.4.2-gfbf-2024a
export OMP_NUM_THREADS=1 OPENBLAS_NUM_THREADS=1 MKL_NUM_THREADS=1
T=$SLURM_ARRAY_TASK_ID; V=smooth; [ $T -ge 132 ] && { V=nosmooth; T=$((T-132)); }
Rscript $W/startrail_run/run_startrail_a5.R fit x $W/prep_a5_$V $W/startrail_out_a5_$V $W/startrail_run/jobs_a5_pilot.csv $T 132
```
