## Supplementary Data S1: StarTrail and Jetwork code, settings and summary tables for "The juxtaposition index J maps where spatial expression domains meet, with a spectral test for every gene pair": fit_pilot.sbatch

```
#!/bin/bash
#SBATCH --job-name=st_pilot
#SBATCH --partition=batch
#SBATCH --array=0-19
#SBATCH --ntasks=1
#SBATCH --cpus-per-task=1
#SBATCH --mem=16G
#SBATCH --time=04:00:00
#SBATCH --output=logs/pilot_%A_%a.out
W="${WORK:?source config.env first}"
module load R/4.4.2-gfbf-2024a
export OMP_NUM_THREADS=1 OPENBLAS_NUM_THREADS=1 MKL_NUM_THREADS=1
hostname
Rscript $W/startrail_run/run_startrail.R fit x $W/prep_pilot $W/out_pilot $W/startrail_run/jobs_pilot.csv $SLURM_ARRAY_TASK_ID 20
```
