## Supplementary Data S1: StarTrail and Jetwork code, settings and summary tables for "The juxtaposition index J maps where spatial expression domains meet, with a spectral test for every gene pair": fit_variant.sbatch

```
#!/bin/bash
#SBATCH --job-name=st_fitv
#SBATCH --partition=batch
#SBATCH --array=0-193%194
#SBATCH --ntasks=1
#SBATCH --cpus-per-task=1
#SBATCH --mem=16G
#SBATCH --time=06:00:00
#SBATCH --output=logs/fitv_%A_%a.out
# POST HOC VARIANT (amendment 3): MERFISH + seqFISH only, step = 0.8 x median NN distance
W="${WORK:?source config.env first}"
module load R/4.4.2-gfbf-2024a
export OMP_NUM_THREADS=1 OPENBLAS_NUM_THREADS=1 MKL_NUM_THREADS=1
Rscript $W/startrail_run/run_startrail_variant.R fit x $W/prep $W/startrail_out_variant $W/startrail_run/jobs_variant.csv $SLURM_ARRAY_TASK_ID 194
```
