## Supplementary Data S1: StarTrail and Jetwork code, settings and summary tables for "The juxtaposition index J maps where spatial expression domains meet, with a spectral test for every gene pair": fix1.sbatch

```
#!/bin/bash
#SBATCH --job-name=st_fix1
#SBATCH --partition=batch
#SBATCH --ntasks=1
#SBATCH --cpus-per-task=1
#SBATCH --mem=16G
#SBATCH --time=02:00:00
#SBATCH --output=logs/fix1_%j.out
W="${WORK:?source config.env first}"
module load R/4.4.2-gfbf-2024a
export OMP_NUM_THREADS=1 OPENBLAS_NUM_THREADS=1 MKL_NUM_THREADS=1
Rscript $W/startrail_run/run_startrail.R prep $W/export/merfish $W/prep_pilot F_Zhuang-ABCA-3.012_sparse_r0
Rscript $W/startrail_run/run_startrail.R fit x $W/prep_pilot $W/out_pilot_fix $W/startrail_run/jobs_fix1.csv 0 1
```
