## Supplementary Data S1: StarTrail and Jetwork code, settings and summary tables for "The juxtaposition index J maps where spatial expression domains meet, with a spectral test for every gene pair": make_jobs.py

```
import os
import numpy as np, pandas as pd
from pathlib import Path
W = Path(os.environ["WORK"]); EXP = W / "export"
rows = []
for ds in ("dlpfc_sim", "dlpfc_meas", "seqfish", "merfish"):
    for d in sorted((EXP / ds).iterdir()):
        meta = pd.read_csv(d / "scene_meta.csv").iloc[0]
        for g in (d / "genes_requested.txt").read_text().split():
            rows.append(dict(dataset=meta.dataset, scene=d.name, gene_id=g, n_obs=int(meta.n_obs)))
jobs = pd.DataFrame(rows); jobs.to_csv(W / "startrail_run/jobs_all.csv", index=False)
s = jobs.groupby("dataset").agg(scenes=("scene", "nunique"), fits=("gene_id", "size"), n_obs_median=("n_obs", "median"))
print(s.to_string()); print("total fits", len(jobs))
# ---- timing pilot: 5 genes per stratum, fixed seed (chosen before any timing is seen)
rng = np.random.default_rng(20261125)
pick = []
def draw(ds, scenes_rule, n):
    sub = jobs[jobs.dataset == ds]
    sc = scenes_rule(sub)
    for s_ in sc:
        pick.append(rng.choice(sub[sub.scene == s_].index))
sim = jobs[jobs.dataset == "DLPFC_sim"]
for sec in ("151507", "151669", "151673"):
    pass
scs = ["A_151507_b1_r0", "A_151669_b2_r1", "A_151673_b0.5_r2", "B_151507_b2_r0", "B_151673_b1_r1"]
for s_ in scs: pick.append(rng.choice(sim[sim.scene == s_].index))
mea = jobs[jobs.dataset == "DLPFC_meas"]
for s_ in ["M_151673", "M_151673", "M_151673", "M_151507", "M_151669"]: pick.append(rng.choice(mea[mea.scene == s_].index))
sq = jobs[jobs.dataset == "seqFISH"]
for s_ in ["S_embryo1", "S_embryo1", "S_embryo2", "S_embryo3", "S_embryo3"]: pick.append(rng.choice(sq[sq.scene == s_].index))
mf = jobs[jobs.dataset == "MERFISH"]
for s_ in ["F_Zhuang-ABCA-3.012_sparse_r0", "F_Zhuang-ABCA-3.012_moderate_r3", "F_Zhuang-ABCA-4.002_sparse_r7", "F_Zhuang-ABCA-4.002_moderate_r11", "F_Zhuang-ABCA-3.012_moderate_r15"]:
    pick.append(rng.choice(mf[mf.scene == s_].index))
# ensure no duplicate (scene, gene)
pj = jobs.loc[pick].drop_duplicates(["scene", "gene_id"]).reset_index(drop=True)
assert len(pj) == 20, len(pj)
pj.to_csv(W / "startrail_run/jobs_pilot.csv", index=False); print(pj.to_string())
```
