## Supplementary Data S1: StarTrail and Jetwork code, settings and summary tables for "The juxtaposition index J maps where spatial expression domains meet, with a spectral test for every gene pair": prep_a5_pilot.sbatch

```
#!/bin/bash
#SBATCH --job-name=st_prepA5
#SBATCH --partition=batch
#SBATCH --array=0-11%19
#SBATCH --ntasks=1
#SBATCH --cpus-per-task=1
#SBATCH --mem=32G
#SBATCH --time=01:00:00
#SBATCH --output=logs/prepA5_%A_%a.out
# Amendment 5 pilot prep: 6 scenes x 2 versions (tasks 0-5 pre-smoothed, 6-11 no pre-smoothing)
W="${WORK:?source config.env first}"
module load R/4.4.2-gfbf-2024a
export OMP_NUM_THREADS=1 OPENBLAS_NUM_THREADS=1 MKL_NUM_THREADS=1
T=$SLURM_ARRAY_TASK_ID; V=smooth; [ $T -ge 6 ] && { V=nosmooth; T=$((T-6)); }
read D SC < <(sed -n "$((T+1))p" $W/startrail_run/scenes_a5_pilot.txt)
Rscript $W/startrail_run/run_startrail_a5.R prep $W/export_a5/$D $W/prep_a5_$V $V $SC
```
