## Supplementary Data S1: StarTrail and Jetwork code, settings and summary tables for "The juxtaposition index J maps where spatial expression domains meet, with a spectral test for every gene pair": prep_a5_pilot_check.sbatch

```
#!/bin/bash
#SBATCH --job-name=st_prepA5chk
#SBATCH --partition=batch
#SBATCH --ntasks=1
#SBATCH --time=00:10:00
#SBATCH --mem=2G
#SBATCH --output=logs/prepA5chk_%j.out
W="${WORK:?source config.env first}"; bad=0
for V in smooth nosmooth; do while read D SC; do [ -f $W/prep_a5_$V/$SC/DONE ] || { echo MISSING $V $SC; bad=1; }; done < $W/startrail_run/scenes_a5_pilot.txt; done
exit $bad
```
