## Supplementary Data S1: StarTrail and Jetwork code, settings and summary tables for "The juxtaposition index J maps where spatial expression domains meet, with a spectral test for every gene pair": prep_nosmooth_check.sbatch

```
#!/bin/bash
#SBATCH --job-name=st_prepchk
#SBATCH --partition=batch
#SBATCH --ntasks=1
#SBATCH --cpus-per-task=1
#SBATCH --mem=48G
#SBATCH --time=06:00:00
#SBATCH --output=logs/prepchk_%j.out
# safety step: the prep arrays swallow per-scene failures (|| echo), so verify every scene has DONE, retry missing ones once, fail if still missing
W="${WORK:?source config.env first}"
module load R/4.4.2-gfbf-2024a
export OMP_NUM_THREADS=1 OPENBLAS_NUM_THREADS=1 MKL_NUM_THREADS=1
miss=0
while read D SC; do
  if [ ! -f $W/prep_nosmooth/$SC/DONE ]; then
    echo "retry prep $SC"; Rscript $W/startrail_run/run_startrail_nosmooth.R prep $W/export/$D $W/prep_nosmooth $SC < /dev/null
    [ -f $W/prep_nosmooth/$SC/DONE ] || { echo "STILL MISSING $SC"; miss=$((miss+1)); }
  fi
done < <(cat $W/startrail_run/scenes_sim.txt $W/startrail_run/scenes_meas.txt)
echo "scenes still missing: $miss"; [ $miss -eq 0 ]
```
