## Supplementary Data S1: StarTrail and Jetwork code, settings and summary tables for "The juxtaposition index J maps where spatial expression domains meet, with a spectral test for every gene pair": prep_nosmooth_sim.sbatch

```
#!/bin/bash
#SBATCH --job-name=st_prepNS
#SBATCH --partition=batch
#SBATCH --array=0-15%100
#SBATCH --ntasks=1
#SBATCH --cpus-per-task=1
#SBATCH --mem=16G
#SBATCH --time=02:00:00
#SBATCH --output=logs/prepNS_%A_%a.out
W="${WORK:?source config.env first}"
module load R/4.4.2-gfbf-2024a
export OMP_NUM_THREADS=1 OPENBLAS_NUM_THREADS=1 MKL_NUM_THREADS=1
awk -v k=$SLURM_ARRAY_TASK_ID 'NR%16==k+1' $W/startrail_run/scenes_sim.txt | while read D SC; do
  Rscript $W/startrail_run/run_startrail_nosmooth.R prep $W/export/$D $W/prep_nosmooth $SC < /dev/null || echo "PREP FAILED $SC"
done
```
