## Supplementary Data S1: StarTrail and Jetwork code, settings and summary tables for "The juxtaposition index J maps where spatial expression domains meet, with a spectral test for every gene pair": prep_sim_retry.sbatch

```
#!/bin/bash
#SBATCH --job-name=st_prepR
#SBATCH --partition=batch
#SBATCH --ntasks=1
#SBATCH --cpus-per-task=1
#SBATCH --mem=8G
#SBATCH --time=01:00:00
#SBATCH --output=logs/prepR_%j.out
W="${WORK:?source config.env first}"
module load R/4.4.2-gfbf-2024a
export OMP_NUM_THREADS=1 OPENBLAS_NUM_THREADS=1 MKL_NUM_THREADS=1
while read D SC; do Rscript $W/startrail_run/run_startrail.R prep $W/export/$D $W/prep $SC < /dev/null || echo "PREP FAILED $SC"; done < $W/startrail_run/scenes_sim_retry.txt
```
