## Supplementary Data S1: StarTrail and Jetwork code, settings and summary tables for "The juxtaposition index J maps where spatial expression domains meet, with a spectral test for every gene pair": run_startrail_a5.R

```
# AMENDMENT 5 (library definition for simulated scenes; see amendments/amendment_5_*.md). Copy of run_startrail_variant.R with ONLY these changes:
#  - simulated scenes: value = log1p(lib_scale * smoothed count / smoothed lib_real), lib_real from export_a5/<scene>/lib_real.csv (smoothed with the same weights), then per-gene z
#  - smoothing switch (prep ... smooth|nosmooth); step: 0.8 x min_sep (A_/B_ Visium), 0.8 x median NN (F_ MERFISH)
# StarTrail pipeline frozen in startrail_settings.json.
#   Rscript run_startrail.R prep <export_dir> <prep_dir> <scene> [<scene> ...]      scene-level: pre-smoothing + SCTransform
#   Rscript run_startrail.R fit  <export_dir> <prep_dir> <out_dir> <jobs.csv> <task_id> <n_tasks>   gene-level: NNGP + finite difference
# 1. pre-smoothing: unweighted mean of all observations within radius r (binary, row-normalised weights, self included)
# 2. SCTransform(return.only.var.genes = FALSE) on the smoothed counts, use scale.data;
#    simulated scenes (DLPFC_sim, MERFISH) always use the fallback (amendment 2); measured data use SCTransform
#    fallback (whole scene) = log1p(1e4 * count / library) then per-gene z-score, if SCTransform errors or any requested gene is missing
# 3. coordinates min-max scaled with the global min and max; fit_NNGP(coords, y, 10, 1); finite_difference(coords, 0.8*min_sep, model, threads = 1)
suppressPackageStartupMessages({library(Matrix); library(data.table)})
args <- commandArgs(trailingOnly = TRUE)
cmd <- args[1]
Sys.setenv(OMP_NUM_THREADS = "1", OPENBLAS_NUM_THREADS = "1", MKL_NUM_THREADS = "1")
# resource setting only (SCTransform on a full gene panel exports >500 MiB of globals); not a method choice
options(future.globals.maxSize = 32 * 1024^3)

prep_scene <- function(scene, exp_dir, prep_dir, smooth) {
  suppressPackageStartupMessages({library(Seurat); library(RANN)})
  d <- file.path(exp_dir, scene); o <- file.path(prep_dir, scene)
  dir.create(o, recursive = TRUE, showWarnings = FALSE)
  if (file.exists(file.path(o, "DONE"))) { cat("prep", scene, "already done\n"); return(invisible()) }
  t0 <- proc.time()[["elapsed"]]
  meta <- fread(file.path(d, "scene_meta.csv"))
  xy <- as.matrix(fread(file.path(d, "xy.csv")))
  ids <- readLines(file.path(d, "gene_ids.txt")); req <- readLines(file.path(d, "genes_requested.txt"))
  counts <- readMM(gzfile(file.path(d, "counts.mtx.gz"))); counts <- as(counts, "CsparseMatrix")
  rownames(counts) <- ids; colnames(counts) <- paste0("c", seq_len(ncol(counts)))
  n <- nrow(xy); r <- meta$radius
  # --- 1. pre-smoothing (or none)
  libf <- file.path(d, "lib_real.csv"); stopifnot(file.exists(libf))
  lib0 <- fread(libf)$lib; lib_scale <- as.numeric(readLines(file.path(d, "lib_scale.txt"))[1]); stopifnot(length(lib0) == n, all(lib0 > 0))
  if (smooth) {
    kmax <- 400L
    nn <- nn2(xy, xy, k = min(kmax, n), searchtype = "radius", radius = r)
    cnt <- rowSums(nn$nn.idx > 0)
    if (max(cnt) >= min(kmax, n)) stop("radius neighbour list saturated (", max(cnt), ")")
    ii <- rep(seq_len(n), times = ncol(nn$nn.idx)); jj <- as.vector(nn$nn.idx); keep <- jj > 0
    W <- sparseMatrix(i = ii[keep], j = jj[keep], x = 1, dims = c(n, n))
    W <- Diagonal(x = 1 / rowSums(W)) %*% W
    cs <- counts %*% t(W); cs <- as(cs, "CsparseMatrix"); rownames(cs) <- ids; colnames(cs) <- colnames(counts)
    lib <- as.numeric(W %*% lib0)
  } else { cs <- counts; cnt <- rep(1L, n); r <- 0; lib <- lib0 }
  t_smooth <- proc.time()[["elapsed"]] - t0
  # --- 2. SCTransform with fallback
  method <- "SCTransform"; reason <- ""; flavor <- NA_character_; has_gp <- requireNamespace("glmGamPoi", quietly = TRUE); t1 <- proc.time()[["elapsed"]]
  # amendment 2 (2026-11-26): all simulated scenes use the fallback by pre-declared policy (sctransform::vst is unstable with 12-70 genes)
  sim_policy <- TRUE; stopifnot(meta$dataset %in% c("DLPFC_sim", "MERFISH"))  # amendment 5: simulated scenes only
  Y <- if (sim_policy) { method <- "a5_log1p_lib_real_z"; reason <- "amendment 5: real library"; NULL } else tryCatch({
    obj <- CreateSeuratObject(counts = cs, assay = "RNA", min.cells = 0, min.features = 0)
    obj <- SCTransform(obj, return.only.var.genes = FALSE, verbose = FALSE)
    flavor <- tryCatch(as.character(eval(formals(Seurat:::SCTransform.default)$vst.flavor)), error = function(e) NA_character_)
    sdm <- GetAssayData(obj, assay = "SCT", layer = "scale.data")
    miss <- setdiff(req, rownames(sdm))
    if (length(miss)) stop(length(miss), " requested genes missing after SCTransform (e.g. ", paste(head(miss, 3), collapse = ","), ")")
    as.matrix(sdm[req, , drop = FALSE])
  }, error = function(e) { method <<- "fallback_log1p_z"; reason <<- gsub("[\r\n,]", " ", conditionMessage(e)); NULL })
  if (is.null(Y)) {
    # amendment 5: real library (smoothed with the same weights); lib > 0 asserted at load
    L <- log1p(t(t(as.matrix(cs[req, , drop = FALSE])) * (lib_scale / lib)))
    sdv <- apply(L, 1, sd); sdv[sdv == 0] <- 1
    Y <- (L - rowMeans(L)) / sdv
  }
  t_norm <- proc.time()[["elapsed"]] - t1
  if (!all(is.finite(Y))) stop("non-finite values in normalised input for scene ", scene)
  # --- 3. coordinates for the GP
  xs <- xy - min(xy); xs <- xs / max(xs)
  dd <- nn2(xs, xs, k = 2)$nn.dists[, 2]; min_sep <- min(dd[dd > 0]); n_zero <- sum(dd == 0)
  saveRDS(list(Y = Y, xy = xs, min_sep = min_sep), file.path(o, "prep.rds"))
  info <- data.frame(scene = scene, dataset = meta$dataset, n_obs = n, n_genes_total = nrow(counts), n_requested = length(req),
                     radius = r, radius_rule = if (smooth) meta$radius_rule else "no pre-smoothing (amendment 5 version b)", mean_neighbours = mean(cnt), min_neighbours = min(cnt), max_neighbours = max(cnt),
                     normalisation = method, sct_flavor = if (length(flavor) == 1) flavor else NA_character_, glmGamPoi_installed = has_gp, fallback_reason = reason, min_sep = min_sep, n_duplicate_coords = n_zero,
                     smooth_s = round(t_smooth, 1), norm_s = round(t_norm, 1), total_s = round(proc.time()[["elapsed"]] - t0, 1),
                     Seurat = as.character(packageVersion("Seurat")), sctransform = as.character(packageVersion("sctransform")))
  fwrite(info, file.path(o, "prep_info.csv")); file.create(file.path(o, "DONE"))
  cat(sprintf("prep %s: n=%d, r=%.4g, mean neighbours %.1f, %s%s, %.0f s\n", scene, n, r, mean(cnt), method,
              if (nzchar(reason)) paste0(" (", reason, ")") else "", info$total_s))
}

fit_genes <- function(exp_dir, prep_dir, out_dir, jobs_file, task_id, n_tasks) {
  suppressPackageStartupMessages({library(StarTrail); library(spNNGP)})
  jobs <- fread(jobs_file)
  jobs <- jobs[(seq_len(nrow(jobs)) - 1L) %% n_tasks == task_id]
  dir.create(out_dir, showWarnings = FALSE, recursive = TRUE)
  cache <- new.env(); rows <- list()
  for (k in seq_len(nrow(jobs))) {
    sc <- jobs$scene[k]; g <- jobs$gene_id[k]
    f <- file.path(out_dir, sc, paste0(g, ".tsv.gz")); dir.create(file.path(out_dir, sc), showWarnings = FALSE)
    if (file.exists(f)) next
    st <- "load"; fit_s <- fd_s <- NA_real_; n <- NA_integer_
    res <- tryCatch({
      if (!exists(sc, envir = cache)) { rm(list = ls(cache), envir = cache); assign(sc, readRDS(file.path(prep_dir, sc, "prep.rds")), envir = cache) }
      p <- get(sc, envir = cache); y <- as.numeric(p$Y[g, ]); n <- length(y)
      if (is.null(p$step)) { dd <- RANN::nn2(p$xy, p$xy, k = 2)$nn.dists[, 2]; p$step <- if (grepl("^F_", sc)) 0.8 * median(dd) else 0.8 * p$min_sep; assign(sc, p, envir = cache) }  # amendment 5: MERFISH median-NN step (A3/A4), Visium 0.8 x min_sep
      set.seed(sum(utf8ToInt(paste0(sc, g))))
      st <- "fit_NNGP"; t0 <- proc.time()[["elapsed"]]
      m <- fit_NNGP(p$xy, y, 10, 1); t1 <- proc.time()[["elapsed"]]
      st <- "finite_difference"
      gr <- finite_difference(p$xy, p$step, m, threads = 1); t2 <- proc.time()[["elapsed"]]
      fit_s <- t1 - t0; fd_s <- t2 - t1
      st <- "write"
      tmp <- paste0(f, ".tmp"); con <- gzfile(tmp, "w")
      write.table(cbind(data.frame(s1 = p$xy[, 1], s2 = p$xy[, 2], y = y), as.data.frame(gr)), con, sep = "\t", quote = FALSE, row.names = FALSE); close(con)
      file.rename(tmp, f); ""
    }, error = function(e) paste0("[", st, "] ", gsub("[\r\n,]", " ", conditionMessage(e))))
    rows[[length(rows) + 1]] <- data.table(scene = sc, gene_id = g, n_obs = n, ok = !nzchar(res), fit_s = fit_s, finite_diff_s = fd_s, error = res)
    cat(sprintf("%s %s n=%s ok=%s fit=%.1fs fd=%.1fs %s\n", sc, g, n, !nzchar(res), fit_s, fd_s, res))
  }
  if (length(rows)) fwrite(rbindlist(rows), file.path(out_dir, sprintf("timing_log_task%s.csv", task_id)), append = TRUE)
}

if (cmd == "prep") {
  for (sc in args[5:length(args)]) prep_scene(sc, args[2], args[3], args[4] == "smooth")
} else if (cmd == "fit") {
  fit_genes(args[2], args[3], args[4], args[5], as.integer(args[6]), as.integer(args[7]))
}
```
