## Supplementary Data S1: StarTrail and Jetwork code, settings and summary tables for "The juxtaposition index J maps where spatial expression domains meet, with a spectral test for every gene pair": s18_check.sbatch

```
#!/bin/bash
#SBATCH --job-name=st_s18chk
#SBATCH --partition=batch
#SBATCH --ntasks=1
#SBATCH --mem=4G
#SBATCH --time=00:30:00
#SBATCH --output=logs/s18chk_%j.out
# completeness: every (embryo, gene) of both versions has an output; fail otherwise
W="${WORK:?source config.env first}"
source $W/env_py.sh
python3.11 - <<'PY'
import pandas as pd, sys
from pathlib import Path
W=Path("$WORK"); bad=0
for v in ("smooth","nosmooth"):
    j=pd.read_csv(W/f"startrail_run/jobs_s18_{v}.csv")
    miss=[(s,g) for s,g in zip(j.scene,j.gene_id) if not (W/f"startrail_out_s18_{v}/{s}/{g}.tsv.gz").exists()]
    print(v,"jobs",len(j),"missing",len(miss),miss[:10]); bad+=len(miss)
sys.exit(1 if bad else 0)
PY
```
