## Supplementary Data S1: StarTrail and Jetwork code, settings and summary tables for "The juxtaposition index J maps where spatial expression domains meet, with a spectral test for every gene pair": s18_convert.py

```
"""Fits -> <grads>/<embryo>.npz for table_s18_startrail.py. Usage: s18_convert.py <smooth|nosmooth>
sites = uniqueID (str); genes = symbols exactly as seqfish_genes.txt (gene gK -> line K); g1,g2 = d/ds1,d/ds2 (sites x genes) from the fit files;
s1,s2 = fitted (min-max scaled) coordinates; sd = SD (ddof=1) of each gene's GP input y (the 'y' column of the fit file).
Checks (hard asserts): cell ids/order == table_s18 seqfish loader (meta uniqueID of the embryo); xy.csv rescaled == s1,s2; all genes share s1,s2."""
import os
import sys, numpy as np, pandas as pd
from pathlib import Path
v = sys.argv[1]; assert v in ("smooth", "nosmooth")
W = Path(os.environ["WORK"])
D = Path(os.environ["SUPPLEMENT"]) / "seqfish_data"; OUT = Path(os.environ["S18_WORK"]) / f"grads_{v}"; OUT.mkdir(parents=True, exist_ok=True)
genes = np.array([g.strip() for g in open(D / "seqfish_genes.txt") if g.strip()]); assert len(genes) == 351
meta = pd.read_csv(D / "seqfish_z2_meta.csv.gz")
for e in (1, 2, 3):
    sc, emb = f"S_embryo{e}", f"embryo{e}"
    m = meta[meta.embryo == emb]
    ids = m.uniqueID.astype(str).to_numpy()
    spots = pd.read_csv(W / f"export/seqfish/{sc}/spots.csv").uniqueID.astype(str).to_numpy()
    xy = pd.read_csv(W / f"export/seqfish/{sc}/xy.csv").to_numpy(float)
    print(f"{emb}: loader cells {len(ids)}, fit export cells {len(spots)}, ids equal in order: {np.array_equal(ids, spots)}", flush=True)
    assert np.array_equal(ids, spots), "cell mismatch vs table_s18 loader"
    assert np.allclose(xy, m[["x_global_affine", "y_global_affine"]].to_numpy(float)), "xy mismatch vs loader"
    xs = xy - xy.min(); xs = xs / xs.max()
    n = len(ids); G1 = np.empty((n, 351)); G2 = np.empty((n, 351)); sd = np.empty(351); s1 = s2 = None
    for k in range(351):
        f = pd.read_csv(W / f"startrail_out_s18_{v}/{sc}/g{k}.tsv.gz", sep="\t", usecols=["s1", "s2", "y", "g1", "g2"])
        assert len(f) == n
        if s1 is None:
            s1, s2 = f.s1.to_numpy(float), f.s2.to_numpy(float)
            assert np.allclose(np.column_stack([s1, s2]), xs, atol=1e-9), "fit coordinates != rescaled export xy"
        else:
            assert np.array_equal(s1, f.s1.to_numpy(float)) and np.array_equal(s2, f.s2.to_numpy(float))
        G1[:, k], G2[:, k], sd[k] = f.g1.to_numpy(float), f.g2.to_numpy(float), f.y.std(ddof=1)
    assert np.isfinite(G1).all() and np.isfinite(G2).all() and np.isfinite(sd).all()
    np.savez(OUT / f"{emb}.npz", sites=ids.astype(str), genes=genes.astype(str), g1=G1, g2=G2, s1=s1, s2=s2, sd=sd)
    print(f"{emb} {v}: wrote {OUT / (emb + '.npz')} ({n} sites x 351 genes; sd range {sd.min():.3f}-{sd.max():.3f})", flush=True)
```
