## Supplementary Data S1: StarTrail and Jetwork code, settings and summary tables for "The juxtaposition index J maps where spatial expression domains meet, with a spectral test for every gene pair": s18_fit2.sbatch

```
#!/bin/bash
#SBATCH --job-name=st_s18fit
#SBATCH --partition=batch
#SBATCH --array=0-169%20
#SBATCH --ntasks=1
#SBATCH --cpus-per-task=1
#SBATCH --mem=16G
#SBATCH --time=12:00:00
#SBATCH --output=logs/s18fit_%A_%a.out
# Table S18 seqFISH: tasks 0-84 pre-smoothed (s18_run_variant.R, prep/), 85-169 no pre-smoothing (s18_run_nosmooth.R, prep_nosmooth/);
# both use step = 0.8 x median NN distance for S_ scenes. Each task takes every 85th job of its jobs_s18_<v>.csv. Resumable (existing outputs skipped).
W="${WORK:?source config.env first}"
module load R/4.4.2-gfbf-2024a
export OMP_NUM_THREADS=1 OPENBLAS_NUM_THREADS=1 MKL_NUM_THREADS=1
T=$SLURM_ARRAY_TASK_ID
if [ $T -lt 85 ]; then
  Rscript $W/startrail_run/s18_run_variant.R fit x $W/prep_s18 $W/startrail_out_s18_smooth $W/startrail_run/jobs_s18_smooth.csv $T 85
else
  Rscript $W/startrail_run/s18_run_nosmooth.R fit x $W/prep_s18_nosmooth $W/startrail_out_s18_nosmooth $W/startrail_run/jobs_s18_nosmooth.csv $((T-85)) 85
fi
```
