## Supplementary Data S1: StarTrail and Jetwork code, settings and summary tables for "The juxtaposition index J maps where spatial expression domains meet, with a spectral test for every gene pair": s18_make_jobs.py

```
"""Table S18 seqFISH StarTrail fits: job lists (351 genes x 3 embryos) + seed the new output dirs with existing fits of the same gene/embryo/version.
smooth   = amendment 3 settings (prep/, step 0.8 x median NN; existing fits in startrail_out_variant)
nosmooth = amendment 4 settings (prep_nosmooth/, same step; existing fits in startrail_out_nosmooth)"""
import os
import shutil, pandas as pd
from pathlib import Path
W = Path(os.environ["WORK"])
SRC = {"smooth": W / "startrail_out_variant", "nosmooth": W / "startrail_out_nosmooth"}
rows = []
for e in (1, 2, 3):
    n = len(pd.read_csv(W / f"export/seqfish/S_embryo{e}/xy.csv"))
    ids = (W / f"export/seqfish/S_embryo{e}/gene_ids.txt").read_text().split()
    assert len(ids) == 351 and ids == [f"g{i}" for i in range(351)], ids[:3]
    rows += [dict(dataset="seqFISH", scene=f"S_embryo{e}", gene_id=g, n_obs=n) for g in ids]
jobs = pd.DataFrame(rows)
for v in SRC:
    jobs.to_csv(W / f"startrail_run/jobs_s18_{v}.csv", index=False)
    out = W / f"startrail_out_s18_{v}"; copied = 0
    for sc, g in zip(jobs.scene, jobs.gene_id):
        s = SRC[v] / sc / f"{g}.tsv.gz"; d = out / sc / f"{g}.tsv.gz"
        d.parent.mkdir(parents=True, exist_ok=True)
        if s.exists() and not d.exists():
            shutil.copy2(s, d); copied += 1
    miss = sum(not (out / sc / f"{g}.tsv.gz").exists() for sc, g in zip(jobs.scene, jobs.gene_id))
    print(v, "jobs", len(jobs), "reused", copied, "to fit", miss)
```
