## Supplementary Data S1: StarTrail and Jetwork code, settings and summary tables for "The juxtaposition index J maps where spatial expression domains meet, with a spectral test for every gene pair": s18_prep23.sbatch

```
#!/bin/bash
#SBATCH --job-name=st_s18prep
#SBATCH --partition=batch
#SBATCH --ntasks=1
#SBATCH --cpus-per-task=1
#SBATCH --mem=48G
#SBATCH --time=01:00:00
#SBATCH --output=logs/s18prep_%j.out
# S18 prep with ALL 351 genes (S18 copies of the prep scripts: req <- ids). S_embryo1 already prepared in the 11-28 test and copied.
W="${WORK:?source config.env first}"
module load R/4.4.2-gfbf-2024a
export OMP_NUM_THREADS=1 OPENBLAS_NUM_THREADS=1 MKL_NUM_THREADS=1
Rscript $W/startrail_run/s18_run_variant.R prep $W/export/seqfish $W/prep_s18 S_embryo1 S_embryo2 S_embryo3 || exit 1
Rscript $W/startrail_run/s18_run_nosmooth.R prep $W/export/seqfish $W/prep_s18_nosmooth S_embryo1 S_embryo2 S_embryo3 || exit 1
```
