## Supplementary Data S1: StarTrail and Jetwork code, settings and summary tables for "The juxtaposition index J maps where spatial expression domains meet, with a spectral test for every gene pair": s18_readme_check.py

```
import sys, pandas as pd
ref = {("AUROC", "Gradient"): .613, ("AUROC", "+ Pearson"): .714, ("AUROC", "+ Lee's L"): .702, ("AUROC", "+ Hotspot-derived"): .705, ("AUROC", "+ Jetwork"): .729,
       ("AP", "Gradient"): .446, ("AP", "+ Pearson"): .666, ("AP", "+ Lee's L"): .643, ("AP", "+ Hotspot-derived"): .645, ("AP", "+ Jetwork"): .704,
       ("Jaccard", "Gradient"): .122, ("Jaccard", "+ Pearson"): .249, ("Jaccard", "+ Lee's L"): .236, ("Jaccard", "+ Hotspot-derived"): .236, ("Jaccard", "+ Jetwork"): .274}
t = pd.read_csv(sys.argv[1], index_col=0); bad = 0
for (r, c), x in ref.items():
    got = round(float(t.loc[r, c]), 3); ok = abs(got - x) < 5e-4; bad += not ok
    print(f"{r:8s} {c:18s} README {x:.3f} got {got:.3f} {'OK' if ok else 'MISMATCH'}")
print("README CHECK:", "ALL 15 MATCH" if not bad else f"{bad} MISMATCH(ES)")
print(t.round(3).to_string())
```
