## Supplementary Data S1: StarTrail and Jetwork code, settings and summary tables for "The juxtaposition index J maps where spatial expression domains meet, with a spectral test for every gene pair": s18_table.sbatch

```
#!/bin/bash
#SBATCH --job-name=st_s18tab
#SBATCH --partition=batch
#SBATCH --ntasks=1
#SBATCH --cpus-per-task=2
#SBATCH --mem=16G
#SBATCH --time=02:00:00
#SBATCH --output=logs/s18tab_%x_%j.out
# usage: sbatch --job-name=st_s18tab_<v> s18_table.sbatch <smooth|nosmooth>  -- convert + Table S18 (seqFISH) + README Check comparison
V=$1
W="${WORK:?source config.env first}"
source $W/env_py.sh
export S18_DIR="$J_BUNDLE"     # authors' jetwork_table_s18 bundle (table_s18.py, juxtaposed_python), used unchanged
mkdir -p "$S18_WORK/results"
cd "$S18_WORK"
python3.11 $W/startrail_run/s18_convert.py $V || exit 1
python3.11 $W/table_s18_startrail.py --dataset seqfish --data "$SUPPLEMENT/seqfish_data" --grads "$S18_WORK/grads_$V" --out results/table_s18_seqfish_$V || exit 1
python3.11 $W/startrail_run/s18_readme_check.py results/table_s18_seqfish_$V/table_s18_startrail.csv | tee results/table_s18_seqfish_$V/readme_check.txt
```
