## Supplementary Data S1: StarTrail and Jetwork code, settings and summary tables for "The juxtaposition index J maps where spatial expression domains meet, with a spectral test for every gene pair": table_s18_startrail.py

```
"""Table S18 with StarTrail added, using the authors' table_s18.py unchanged.

Adds, per held-out fold and on that fold's gene panel:
  + StarTrail network   opposition layer P- from the StarTrail pair score
                        -2 sum_s gx.gy / sum_s (|gx|^2 + |gy|^2), gradients scaled by each gene's SD;
                        the coexpression layer, 12 links per gene and Q = T P- T are as for Jetwork
  + startrail_l2        mean squared gradient norm over panel genes, averaged over the edge's ends
  + startrail_edge      mean squared change predicted across the edge   (both from jetwork.startrail_edge_scores)

Gradients: one file per section, <grad_dir>/<section>.npz with
  sites (str, n), genes (str, p), g1 and g2 (float, n x p: d/ds1, d/ds2), s1 and s2 (float, n: fitted coordinates),
  sd (float, p: SD of each gene's GP input; gradients are divided by it).
Sites and genes are matched by name to the table_s18 loaders; every site of a section must be present.

Usage: python table_s18_startrail.py --dataset seqfish --data DIR --grads GRAD_DIR --out OUT [--panel 512]
"""
import argparse
import sys
from pathlib import Path

import numpy as np
import pandas as pd

HERE = Path(__file__).resolve().parent
S18 = Path(__import__("os").environ.get("S18_DIR", HERE / "jetwork_table_s18"))
sys.path[:0] = [str(S18 / "juxtaposed_python" / "src"), str(S18)]
import table_s18 as ts  # noqa: E402
import jetwork as jw  # noqa: E402
import loaders  # noqa: E402

ST_NET = "StarTrail network"
GRADS = {}


def load_grads(folder, sections):
    for s in sections:
        z = np.load(Path(folder) / f"{s['section']}.npz", allow_pickle=False)
        sites = pd.Index(z["sites"].astype(str))
        idx = sites.get_indexer(s["sites"])
        if (idx < 0).any():
            raise SystemExit(f"{s['section']}: {int((idx < 0).sum())} sites have no StarTrail gradients")
        sd = np.where(z["sd"] > 0, z["sd"], 1.0)
        GRADS[s["section"]] = dict(genes=pd.Index(z["genes"].astype(str)),
                                   g1=z["g1"][idx] / sd, g2=z["g2"][idx] / sd,
                                   xy=np.column_stack([z["s1"][idx], z["s2"][idx]]))


def panel_grads(s, cols):
    g = GRADS[s["section"]]
    k = g["genes"].get_indexer(s["genes"][cols])
    if (k < 0).any():
        raise SystemExit(f"{s['section']}: no StarTrail gradients for {list(s['genes'][cols][k < 0][:5])}")
    return g["g1"][:, k], g["g2"][:, k], g["xy"]


def startrail_pair(g1, g2):
    c = g1.T @ g1 + g2.T @ g2
    e = np.diag(c)
    den = e[:, None] + e[None, :]
    return np.divide(-2 * c, den, out=np.zeros_like(c), where=den > 0)


_fit = ts.fit_networks
_edges = ts.edge_scores
ORIGINAL = ts.NETWORKS


def fit_networks(training, cols, partners=12):
    ts.NETWORKS = ORIGINAL           # the authors' four networks, computed by their own code
    try:
        nets = _fit(training, cols, partners)
    finally:
        ts.NETWORKS = (*ORIGINAL, ST_NET)
    per = []
    for s in training:
        x = s["X"][:, cols].toarray()
        zu = ts.jx.standardize(jw.smoothed(x, s["graph"]))
        g1, g2, _ = panel_grads(s, cols)
        per.append((s["group"], {"co": jw._scaled(zu.T @ zu / len(zu)), "st": jw._scaled(startrail_pair(g1, g2))}))
    groups = sorted({g for g, _ in per})

    def average(key):
        return np.mean([np.mean([L[key] for g2, L in per if g2 == g], axis=0) for g in groups], axis=0)

    co = jw._walk(average("co"), partners)
    mix = ts.sparse.diags(1 - 0.25 * np.asarray(co.sum(axis=1)).ravel()) + 0.25 * co
    nets[ST_NET] = (mix @ jw._walk(average("st"), partners) @ mix).toarray()
    return nets


def edge_scores(s, cols, nets):
    e = _edges(s, cols, nets)
    g1, g2, xy = panel_grads(s, cols)
    st = jw.startrail_edge_scores(e[["i", "j"]], xy, g1, g2)
    e["startrail_l2"], e["startrail_edge"] = st["startrail_l2"].to_numpy(), st["startrail_edge"].to_numpy()
    return e


ts.fit_networks, ts.edge_scores = fit_networks, edge_scores
ts.NETWORKS = (*ts.NETWORKS, ST_NET)
ts.OWN.add(ST_NET)


def main():
    p = argparse.ArgumentParser()
    p.add_argument("--dataset", choices=["dlpfc", "seqfish", "merfish"], required=True)
    p.add_argument("--data", required=True)
    p.add_argument("--grads", required=True)
    p.add_argument("--out", required=True)
    p.add_argument("--panel", type=int, default=512)
    p.add_argument("--partners", type=int, default=12)
    p.add_argument("--top", type=float, default=0.10)
    a = p.parse_args()
    sections = getattr(loaders, a.dataset)(a.data)
    load_grads(a.grads, sections)
    res, _ = ts.run(sections, a.panel, a.partners, a.top)
    out = Path(a.out)
    out.mkdir(parents=True, exist_ok=True)
    res.to_csv(out / "metrics_by_section.csv", index=False)
    tab = ts.table(res)
    tab.to_csv(out / "table_s18_startrail.csv")
    print(tab.round(3).to_string())


if __name__ == "__main__":
    main()
```
