## Supplementary figures and images for "The juxtaposition index J maps where spatial expression domains meet, with a spectral test for every gene pair"

### fig5b_interface_example.png

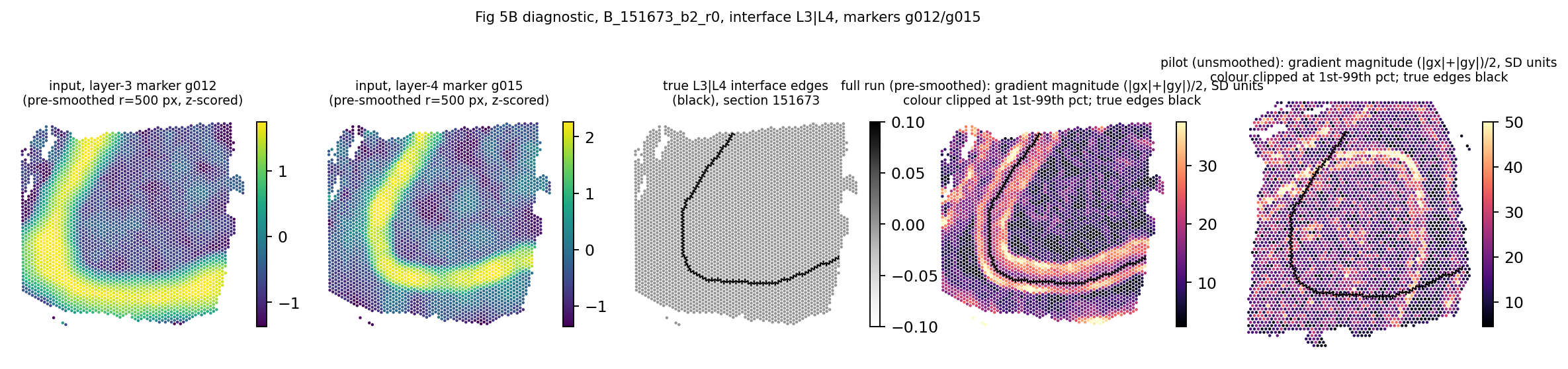

### fig9.pdf

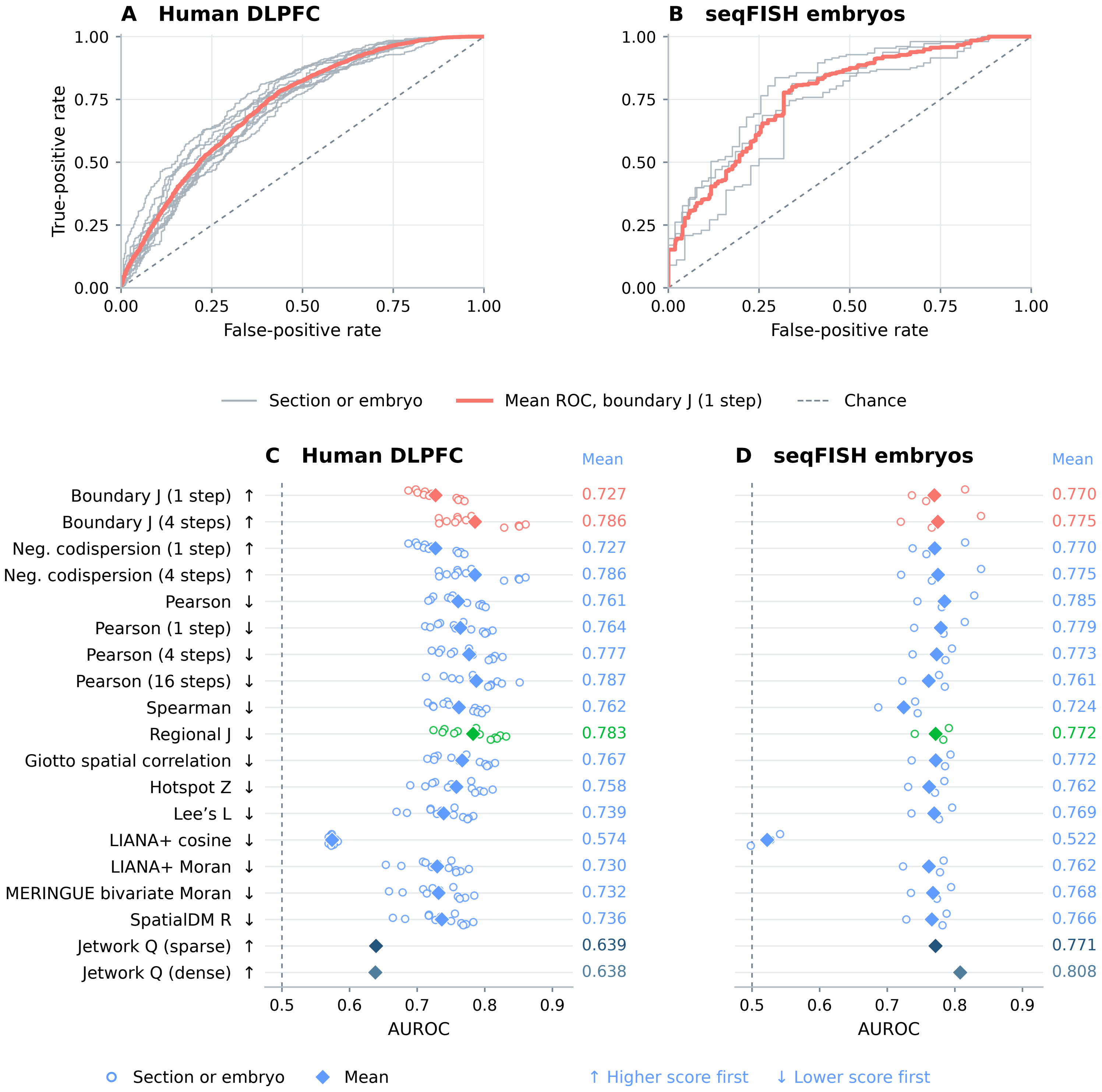

A Human DLPFC
True-positive rate
1.00
0.75
0.50
0.25
0.00
0.00 0.25 0.50 0.75 1.00
False-positive rate
B seqFISH embryos
1.00
0.75
0.50
0.25
0.00
0.00 0.25 0.50 0.75 1.00
False-positive rate
Section or embryo
Mean ROC, boundary J (1 step)
Chance
C Human DLPFC Mean
D seqFISH embryos Mean
Boundary J (1 step) ↑ 0.727 0.770
Boundary J (4 steps) ↑ 0.786 0.775
Neg. codispersion (1 step) ↑ 0.727 0.770
Neg. codispersion (4 steps) ↑ 0.786 0.775
Pearson ↓ 0.761 0.785
Pearson (1 step) ↓ 0.764 0.779
Pearson (4 steps) ↓ 0.777 0.773
Pearson (16 steps) ↓ 0.787 0.761
Spearman ↓ 0.762 0.724
Regional J ↓ 0.783 0.772
Giotto spatial correlation ↓ 0.767 0.772
Hotspot Z ↓ 0.758 0.762
Lee’s L ↓ 0.739 0.769
LIANA+ cosine ↓ 0.574 0.522
LIANA+ Moran ↓ 0.730 0.762
MERINGUE bivariate Moran ↓ 0.732 0.768
SpatialDM R ↓ 0.736 0.766
Jetwork Q (sparse) ↑ 0.639 0.771
Jetwork Q (dense) ↑ 0.638 0.808
0.5 0.6 0.7 0.8 0.9
AUROC
0.5 0.6 0.7 0.8 0.9
AUROC
Section or embryo
Mean
↑ Higher score first
↓ Lower score first

### fig9.png

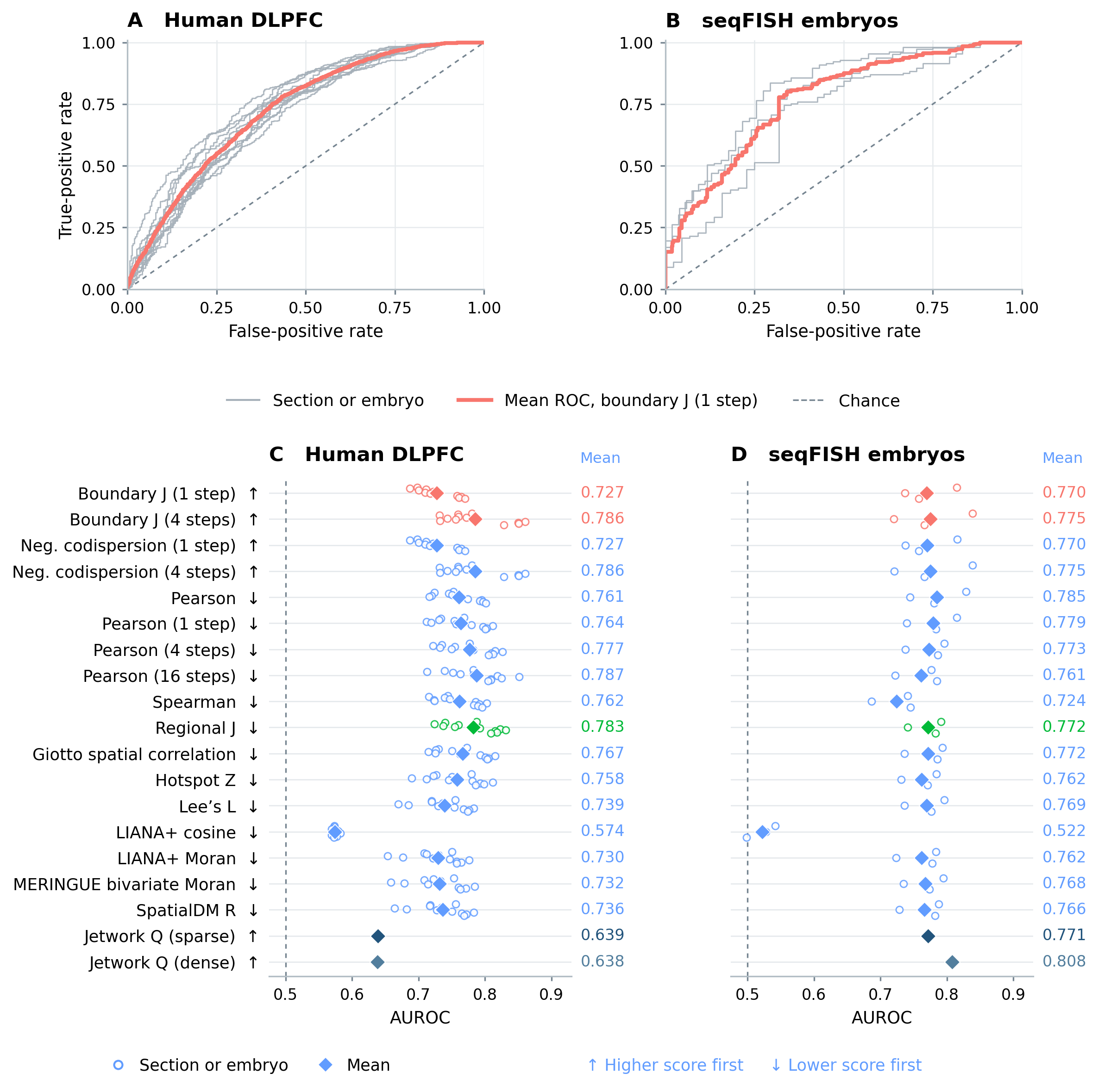
